# Automating model development for scientific investigation

**DOI:** 10.64898/2026.12.23.776578

**Authors:** Peter K. Koo, Koo Lab

## Abstract

Developing computational models has traditionally required specialized expertise and extensive iteration. With the rise of AI coding agents, we asked how researchers might approach a scientific problem if they could delegate much of this work and explore many alternative models in parallel. We developed EvoLoop, a framework that allows researchers to direct these agents as they propose, implement and refine computational models. We applied EvoLoop in 14 modeling campaigns in regulatory genomics. In predicting regulatory activity from DNA sequence, we were struck by how quickly we could outperform established predictors and how many different architectures performed comparably well. We directed subsequent searches toward developing faster, more accurate predictors and improving predictions for sequences underrepresented in the training data. By restricting searches to simple rules for combining chromatin measurements, we could examine which biological assumptions improved our ability to link enhancers to their target genes. In modeling transcription factor binding, we deliberately sought different mechanisms that could account for the same experimental observations comparably well. Differences in the predictions of competing mechanisms suggested experiments that could distinguish among them. As the development of competitive models becomes increasingly routine, greater weight should be given to what we learn from comparing them, the new capabilities they afford and the scientific questions they enable us to address.

## Introduction

Scientists use computational models to infer properties that are difficult to measure directly, make predictions in new settings and decide what to measure next. Developing a model involves searching over a vast number of possible designs, each with its own assumptions and choices about how to fit the model to the available data. Researchers have often pioneered new methods by recognizing connections between problems in different fields. This has traditionally required both quantitative training and the scientific expertise to judge which assumptions carry over. Even experienced model developers are limited in how broadly they can explore connections across fields and how quickly they can translate promising ideas into working models, evaluate them and refine them based on what they learn.

Researchers have long used automated searches to optimize computational models^1–4^. In many of these approaches, the modeler specifies which aspects of the model can vary, the alternatives to consider and how they can be combined. Search algorithms can then use the results of previous evaluations to select promising combinations to try next. Defining a useful search space itself requires considerable expertise. Researchers can now describe a modeling problem in ordinary language to a coding agent, a language model equipped with tools to read, edit and run code. Drawing on knowledge of methods developed across disciplines, the agent can reason through how to adapt and combine different approaches for a given problem and revise them based on the results of previous evaluations^5–8^. Researchers with limited programming experience can use an agent to implement a model they have in mind. Experienced model developers can direct the agent to explore a much wider range of designs and refine several approaches in parallel.

Recent work in AI-assisted mathematics includes a study of the forced Navier–Stokes equations^9^ and a proposed proof of the Riemann hypothesis^10^. For some problems, we can evaluate a solution even when we have little intuition for how to find one. We can then search over programs that generate solutions. FunSearch improved a lower bound on how many points can be arranged in certain finite spaces with no three on a line^11^. AlphaEvolve found an algorithm for multiplying two 4 *×* 4 complex matrices using fewer scalar multiplications than Strassen’s algorithm^12^. In both studies, researchers specified what could change and wrote code to score each proposal. The scores guided subsequent revisions. Similar searches have addressed other problems in mathematics and computational complexity theory^13,14^.

In these searches, finding a better mathematical construction or algorithm was itself the objective of the research, and each proposal could be evaluated computationally. Extending this approach to experimental science presents additional challenges. Researchers have begun working with teams of AI agents as co-scientists to propose hypotheses from the literature^15,16^ and design experiments to test them^17^. When a hypothesis can be tested with existing data, an agent can carry out the analysis^18,19^ and use the results to plan the next computational experiment^20,21^. When new measurements are needed, however, the time and resources required to perform the experiments limit how extensively and rapidly we can investigate alternative hypotheses. Many aspects of a scientific investigation can nevertheless be formulated as searches in which proposals are evaluated computationally. Model development is particularly well suited to this approach. A single experiment can generate measurements against which we can evaluate many different models. Developing even one of these models has often been a research project in its own right. AI coding agents have already developed computational methods for problems as diverse as integrating single-cell measurements across experiments and forecasting hospital admissions^22^. If researchers can delegate much of this work, they could pursue several approaches to the same problem and use what they learn from comparing them to guide further investigations. For instance, models that predict the outcome of an experiment with similar accuracy may differ substantially in how well they generalize to new conditions^23^. When the models embody different assumptions about the underlying system, differences in their predictions can suggest experiments that would help distinguish those assumptions^24^. The scale at which we can conduct such searches depends in large part on the cost of evaluating each proposal. In one FunSearch experiment, approximately two million programs were generated and analyzed^11^. For neural networks, evaluating a single design can require hours of training. In autoresearch, Karpathy limited each training run to five minutes on a single graphics processing unit (GPU), allowing a coding agent to evaluate many designs in succession^25^. Limiting training time or using a subset of the available data allows us to explore more designs within a fixed computational budget. The utility of these strategies depends on how reliably we can identify promising designs under these conditions. For laboratories with limited computational resources, the practical value of conducting a search will also depend on how quickly competitive models emerge.

Here we investigated how researchers could direct coding agents to develop computational models across a range of problems in regulatory genomics. We chose regulatory genomics because of the diversity of modeling problems that arise in studying gene regulation, the extensive work on developing computational methods for these problems^26^ and the availability of complementary experimental measurements. Working within one field allowed us to investigate how solutions developed for one problem generalized to others and to test predictions against measurements from related experiments. We conducted 14 search campaigns with EvoLoop, a general-purpose framework we developed for iterative model search (Fig. 1). We varied how much of the modeling we delegated to the agent. In some searches, we described the problem and allowed the agent to develop the model and the procedure for fitting it. In others, we started from a published model and focused the search on a particular aspect of its development. The campaigns spanned neural network architectures and training procedures^27^, approaches to conditioning predictions on cell state, strategies for improving generalization, interpretable rules for combining chromatin measurements^28,29^ and biophysical models of transcription factor binding^30–32^. We did not set out to compare search methods. We were particularly interested in what we could learn by continuing a search once we had a competitive model. In one campaign on transcription factor binding, the measurements initially appeared to favor a particular mechanism. Long after the best score had stopped improving, we continued to find other mechanisms that accounted for the same measurements nearly as well.

**Figure 1.**
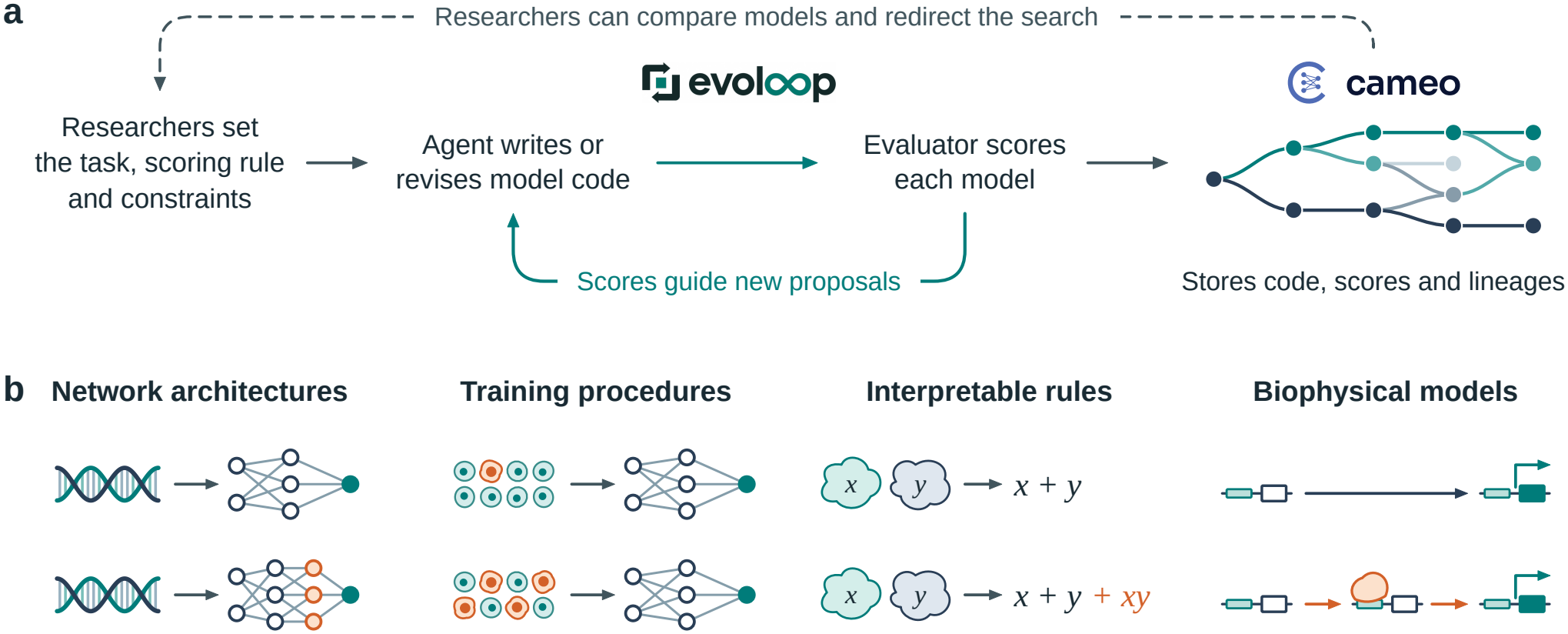
Researcher-directed model development with EvoLoop. a, Researchers specify the task, how to score each model and what the coding agent can change. The agent writes or revises the code for each model. EvoLoop evaluates designs in parallel and uses the scores to guide subsequent proposals (teal arrows). CAMEO links each design (circle) to its code, score and parent designs. Researchers can compare designs and redirect the search (dashed arrow). b, Orange highlights the proposed change in each of four hypothetical searches. In the first example, the agent adds a layer to a network that predicts regulatory activity from DNA. In the second, it keeps the network fixed and samples a rare cell type more often during training. In a rule for gene activity, adding *xy* allows the contribution of one protein to depend on the abundance of the other. In a biophysical model, the agent introduces a protein binding step before gene activation.

## Results

### Directing a search with EvoLoop

We developed EvoLoop, a software framework that combines a genetic algorithm with an AI coding agent to search for computational models (Fig. 1a). EvoLoop builds on the evolutionary approach to program search used in FunSearch and AlphaEvolve^11,12^ and on our earlier work with LLMGEN^33^. The genetic algorithm allows us to pursue several approaches in parallel and preferentially build on those that perform well. An initial model and the variants derived from it form a lineage. With a fixed computational budget, the more lineages we start (exploration), the fewer opportunities we have to refine each one (exploitation). To extend a lineage, EvoLoop selects a parent model, favoring those that scored well in earlier evaluations. The coding agent can start a new lineage, modify the parent’s code (mutation) or combine features of two parents (crossover). In conventional genetic algorithms, researchers typically specify how to modify or combine solutions. Here, the agent can examine the code and previous results to decide which changes to make and how to implement them. EvoLoop evaluates each proposed model using a scoring function specified by the researcher. As each evaluation finishes, its results can guide the next proposal while other models are still being fitted (Supplementary Fig. 1).

Once we had specified how to evaluate a model, we could explore many alternatives with relatively little additional effort on our part. We were interested in how quickly an agentic search could improve on existing approaches across a wide range of problems. We thus divided our time and computational resources among 14 modeling campaigns. We did not set out to find an optimal solution to any one problem.

Our searches spanned neural network architectures, training procedures, interpretable rules and biophysical mechanisms (Fig. 1b). Researchers can describe what they want the model to predict or explain in a chat with a coding agent such as Anthropic’s Claude Code, OpenAI’s Codex or Gemini in Google Antigravity. The agent guides them through each decision, including what to vary, what to hold fixed and how to evaluate each model. It can then write and test the code for the entire search, including the scoring function. Once the search begins, EvoLoop keeps the evaluation code separate from the code the agent can modify. EvoLoop includes predefined search strategies and skills that pair recommended settings with instructions for specific modeling tasks. Researchers can also edit the configuration files directly (Methods).

Researchers set the number of parallel searches, the budget and the number of active lineages per search. They can divide the budget between exploration and refinement or let the agent adjust this balance. They can also request periodic updates and redirect the search. If several promising models make similar errors, for example, a researcher might recognize an assumption they share and ask the agent to explore models that relax it. We often used what we learned from one search to guide the next. We refer to the searches and follow-up analyses addressing a common modeling question as a campaign.

Model developers routinely evaluate many architectures and hyperparameter settings, but few of those comparisons appear in the final paper. We built the Catalog of Architecture Metadata and Experimental Outcomes (CAMEO) to preserve those results alongside the code and settings that produced them (Fig. 1a). CAMEO is an online database that retains intermediate designs, allowing researchers to see the full ledger of models explored during a campaign. Each score is linked to its data split and evaluation metric. Researchers and coding agents can retrieve designs and training settings from EvoLoop and other search frameworks and evaluate them on their own data (Methods). Across campaigns, these comparisons could show which modeling choices have worked consistently on related problems and give researchers a better starting point for their next search.

### How early do competitive predictors emerge?

We chose seven tasks for which other groups had already developed and evaluated neural networks (Fig. 2a). The tasks ranged from estimating the activity of a whole regulatory sequence to locating sites of transcription initiation at individual bases. In massively parallel reporter assays (MPRAs), we predicted how strongly fly enhancers drove expression from each of two core promoters (STARR-seq)^34^, how activity varied among fragments of human promoters (PARM)^35^ and how the arrangement of two transcription factor binding sites affected expression (GRACE)^36^. Other assays allowed us to ask how the same sequence behaved in different cells. We predicted reporter activity in three human cell lines (Gosai)^37^ and chromatin accessibility in 19 cell types from mouse motor cortex using the DeepBICCN2 benchmark^38^. In human K562 cells, we predicted how often transcription initiated within each genomic region and at which positions on each DNA strand (PRO-cap)^39^. We also predicted the overall accessibility of each region and how it varied from base to base (ATAC-seq)^40^.

**Figure 2.**
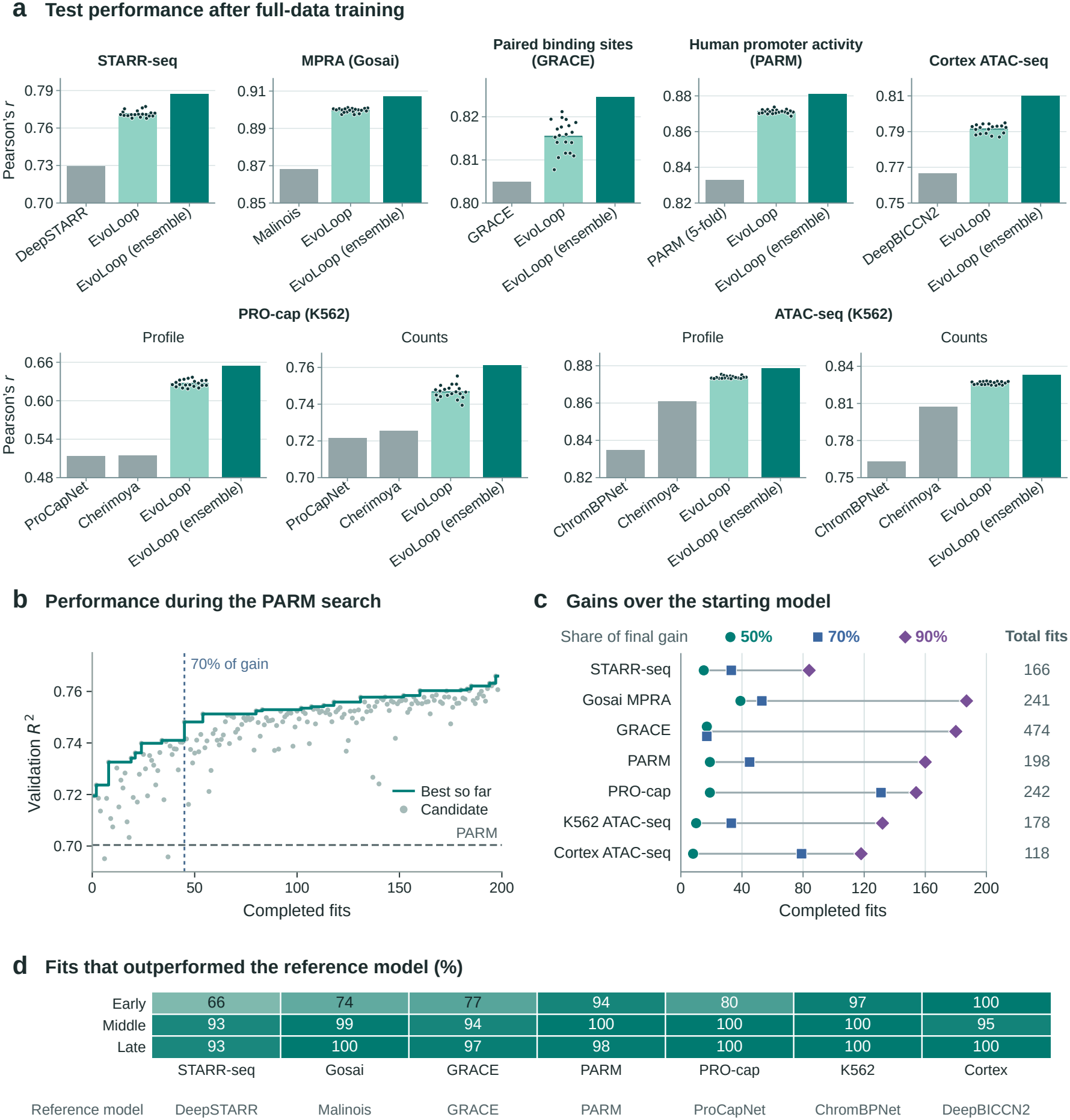
How much of the improvement in prediction accuracy came early in a search? a, Test correlations (Pearson’s *r*) after full-data training. The first gray bar in each plot shows the model from the original study. For K562 PRO-cap and ATAC-seq, the second gray bar shows Cherimoya. Dots show individual EvoLoop finalists. Light teal bars show their mean correlation and dark teal bars show the correlation of their averaged predictions (20 models, 19 for K562 ATAC-seq and 18 for cortex). Vertical axes differ and start above zero. We averaged correlations across two core promoters for STARR-seq^34^, three cell types for Gosai^37^ and 19 cell types for cortex ATAC-seq on cell-type-specific peaks^38^. For K562, profile correlations compare positions within a region and log-count correlations compare totals across regions. ATAC-seq counts include peaks and background regions. We evaluated refitted DeepSTARR and the STARR-seq finalists in both orientations. We used the released Malinois, GRACE, five-fold PARM and DeepBICCN2 models. For PRO-cap, we refitted ProCapNet and Cherimoya for up to 100 epochs. For K562 ATAC-seq, we used our fit of ChromBPNet and refitted Cherimoya with its published training settings. See also Supplementary Fig. 2. b–d, We counted completed fits within each main search and tracked performance on validation data. For Gosai, PARM, PRO-cap and both ATAC-seq datasets, we had conducted preliminary searches or explored training settings before beginning the main search (Supplementary Table 6). b, PARM *R*^2^ for the 198 completed fits in the second search. The horizontal line marks the validation score of PARM trained on the same split. Fit 45 (vertical line) was the first to reach at least 70% of the final gain over PARM. Three fits scored below 0.69. c, Number of fits needed to reach 50%, 70% and 90% of the final gain over the starting model in each search. The medians were 17, 45 and 154 fits, respectively. d, Percentage of fits that outperformed the reference model in each third of the search. In each main search, at least one of the first ten fits outperformed the reference model. We used the released Malinois, GRACE and DeepBICCN2 models, our K562 fit of ChromBPNet and refits of DeepSTARR, PARM and ProCapNet. We refitted PARM holding out fold 0, used to train four released ensemble members. GRACE correlations use the released model’s three-decimal precision.

For each task, we let the agent vary the network architecture and training procedure and selected designs on validation data. Across all seven tasks, many designs outperformed the models from the original studies on held-out test data (Fig. 2a). Other models that these studies had not evaluated proved more competitive (Supplementary Fig. 2). MPRA-LegNet^41,42^ outperformed Malinois^37^ on the Gosai dataset and PARM^35^ on the human promoter dataset, yet ranked below all 20 finalists in each search. The strongest alternative on both datasets was an AlphaGenome encoder pretrained on thousands of genome-wide profiles^43^ and fine-tuned on each assay^44^. In our initial searches, we found models trained on a single dataset that approached this accuracy on the Gosai assay (test *r* = 0.901 versus 0.904) and surpassed the encoder in predicting the activity of individual promoter fragments in PARM (Supplementary Note 4).

For GRACE, PARM and PRO-cap, we used the full training set throughout the main search. For the other four tasks, we could evaluate more designs within our computational budget by training each model on 40–50% of the training sequences (Supplementary Table 1). We reasoned that designs that performed well with fewer examples would remain competitive when trained on all the data. In each of these four searches, we selected 20 designs on validation data and retrained them on the full training set. Although their rankings sometimes changed considerably (Supplementary Fig. 3), screening on a subset was sufficient to identify many competitive designs.

For five of the seven tasks, we had already explored alternative architectures or training procedures before beginning the main search (Supplementary Table 6). Median performance on validation data improved across successive thirds of all seven main searches (Supplementary Fig. 4). The best models tended to improve rapidly at first. In our second PARM search, for example, we had already obtained 73% of the eventual improvement in validation *R*^2^ over our refit of PARM by the 45th of 198 fits (Fig. 2b). We saw a similar pattern across tasks. It took a median of 17 fits to reach half of the eventual improvement over the starting model on validation data, 45 to reach 70% and 154 to reach 90% (Fig. 2c).

Although much of the improvement came within the first few dozen fits, it was difficult to tell when to stop. We could calculate these fractions only in retrospect, and in several searches performance improved again after an apparent plateau. Validation scores could also overstate how quickly the models improved on new sequences. For PARM, the 45th fit accounted for a similar fraction of the improvement on test fragments (70%). For GRACE, the 17th fit accounted for 85% of the improvement on validation inserts and only 32% on test inserts (Supplementary Notes 3 and 4).

As the searches progressed, we found competitive models more consistently. Across tasks, the fraction of fits that outperformed the reference model on validation data ranged from 66% to 100% in the first third of the search and from 93% to 100% in the final third (Fig. 2d). In each main search, at least one of the first ten completed fits outperformed the reference model on validation data. For mouse cortex, we measured improvement from our refit of DeepBICCN2, whereas the reference was the released model fine-tuned on cell-type-specific peaks. Although we generally devoted more of the later proposals to refining promising designs, we continued to introduce new lineages in all seven searches to explore alternatives (Supplementary Fig. 5b). In each of the seven searches, at least three architectural families were represented among the 20 leading designs (Supplementary Fig. 5a). For instance, in predicting transcription initiation, the leading network combined sequence features separately upstream and downstream of each position. We recovered much of the improvement over ProCapNet with a network that shifted groups of features by different distances along the DNA before combining them (Supplementary Note 5). For PARM, the three models that ranked highest on validation data belonged to different architectural families, yet predicted promoter activity on held-out fragments with nearly identical correlations (test *r* = 0.872–0.874, Supplementary Fig. 6). Stopping early could also have led us to overlook promising alternatives. In the Gosai MPRA, 15 of the top 20 distinct models belonged to one architectural family. When we had evaluated half the distinct designs, none of the lineages that gave rise to these models were represented among the leading 20 (Supplementary Figs. 5d and 7b).

Even a model that never ranked first could contribute to a better design. In the fly enhancer search, the agent proposed that the later layers of one such network might work better if they processed fewer positions along the DNA. It kept these layers and borrowed the initial layers of the current leader, reducing the number of positions from 124 to 62. With additional changes to training, the resulting network ranked first on validation data (Supplementary Figs. 8a, 9h and Note 1).

Monitoring a search also helped us recognize shortcomings in how we evaluated models. In an early search for predictors of chromatin accessibility in K562 cells, some of our leading models predicted high accessibility in regions where we measured little signal. We had included these background regions in training but scored models only on accessibility peaks. Of the 112 models we reevaluated from the second search, the one that best predicted log read counts across peaks ranked 105th when we included background regions (Supplementary Note 6). We added this measure to the score during the second search. We then rescored ten designs from the first search and used them along with our reference network to start a third search. The fraction of models explaining less than half the variation in log read counts across peaks and background fell from 29% to 1% on the same validation regions (Supplementary Fig. 10). We changed both the score and the starting designs, so we could not separate their contributions.

We next tested how well the architectures and training procedures selected in K562 generalized to other cell types. For chromatin accessibility, we trained all 19 networks from scratch on ATAC-seq data from GM12878 cells without further tuning. On held-out chromosomes, all 19 predicted accessibility profiles and total read counts more accurately than the released GM12878 models of ChromBPNet and Cherimoya^40,45^ (Supplementary Fig. 11a–c and Note 6). For promoter activity, we trained the 20 networks on measurements from six other cell lines and from K562 cells after heat shock. In every condition, all 20 outperformed PARM trained on the same data (Supplementary Fig. 12a and Note 4). For both assays, we could thus train accurate predictors in other cell types without repeating the search.

Finally, we wondered how readily a coding agent could build on what we had learned in developing models for other assays. We repeated the Gosai search with access to the code and results for 747 designs in CAMEO, excluding all previous searches on the Gosai data (Supplementary Fig. 2b). We also switched from Claude Opus 5.5 to Claude Fable 5.2. With the same 40% of the training data, the median test correlation across the 20 leading models increased from 0.887 to 0.900, matching that of the original models trained on all the data. When we retrained the 20 new models on the full training set, each outperformed both the fine-tuned AlphaGenome encoder and our original ensemble. The new ensemble achieved a test correlation of 0.915, compared with 0.907 for the original (Supplementary Fig. 2c). Even with the same language model and instructions, an agent may pursue quite different ideas from one search to the next. Assessing how much a warm start with CAMEO helped could thus require many independent searches with and without access to the earlier studies. We were encouraged, however, by how readily the agent combined ideas from previous studies (Supplementary Note 2).

### A second search for faster, more accurate predictors

On all seven tasks, averaging the predictions of the 18–20 finalists gave a higher test correlation than any of the finalists alone (Fig. 2a). Ensembles can also generalize better to sequences outside the training distribution and give more consistent estimates of which bases contribute to a prediction^46^. Ensembling can improve variant effect predictions, but evaluating every network on both alleles can be costly^43^. In previous work, we developed DEGU^46^ to distill an ensemble of networks (the teachers) into a single network (the student)^47,48^. By learning the mean and standard deviation of the teachers’ predictions, the student estimates both the activity of a sequence and how much the teachers disagree, a measure of model uncertainty^46^.

We reasoned that a network well suited to learning from measurements might be less efficient at reproducing an ensemble’s predictions. With the finalists as teachers, we asked the agent to search over student architectures and training procedures (Fig. 3a, Supplementary Fig. 13 and Table 2). Since the number of sequences we need to evaluate varies widely across applications, we searched for accurate students across a range of inference speeds, measured in sequences per second.

**Figure 3.**
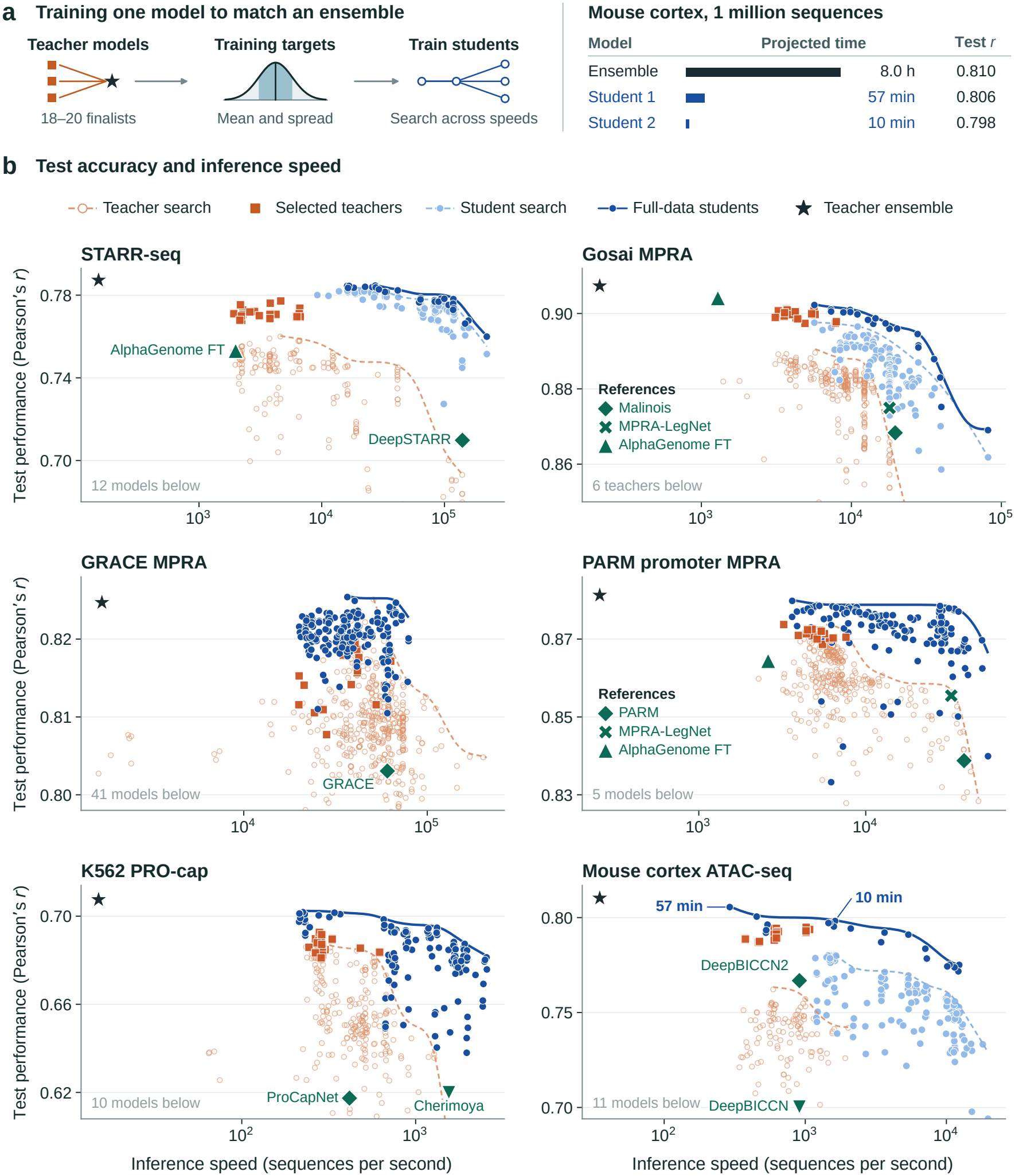
Searching for individual networks that approach ensemble accuracy at different inference speeds. a, We used the 18–20 finalists from each initial search as teachers. For each sequence, students learned to match the mean of the teachers’ predictions (vertical line) and, in most assays, their spread (shading, *±*1 s.d.). A second search varied student architecture and training to find accurate models at different speeds. We projected the time to score one million mouse cortex sequences from the speeds of the ensemble and two students on one V100 GPU (34.9, 291 and 1,627 sequences per second, respectively). b, Test Pearson’s *r* versus inference speed (log scale). We averaged correlations across outputs, including profile and log-count correlations for PRO-cap. The times in the cortex plot identify the two students in a. Curves summarize test performance for the initial searches (dashed) and students trained on all data (solid). Counts at lower left indicate models below the plotted range (teachers only for Gosai). For Gosai we show the searches on 40% of training fragments and 20 students retrained on all fragments. For PARM we show only fits on the full training set, including 40 paired refits of 20 student designs (Supplementary Fig. 14b) and 107 fits from three further student searches. Green symbols identify reference models. Diamonds mark the reference models used in Supplementary Fig. 15a. AlphaGenome FT denotes the fine-tuned encoder. We evaluated DeepSTARR in one orientation here and both in Fig. 2a. We used released Malinois weights and retrained GRACE, PARM, MPRA-LegNet, ProCapNet and Cherimoya. Both DeepBICCN models use released weights for accuracy and share a PyTorch timing measurement. We timed the PARM and cortex ensembles directly and estimated serial throughput for the others. Supplementary Fig. 15 and Supplementary Table 3 cover all seven assays.

We generated additional training examples by asking the teachers to predict activity for perturbed sequences (Supplementary Fig. 14b). Evaluating every teacher on each new sequence can be costly. We developed Stochastic Teacher-sampling for Ensemble Distribution Distillation (STEDD) to estimate the ensemble mean and variance from a random subset of teachers^49^. We also used STEDD-W, which applies Welford’s algorithm^50^ to update these estimates one prediction at a time.

Across tasks, students approached ensemble accuracy at much higher inference speeds (Fig. 3b). To trace the Pareto front, we retrospectively selected the student with the highest test correlation at each minimum speed. In each of the six assays shown, the most accurate student came within 0.006 of the ensemble’s test correlation. Speedups ranged from 8-fold for mouse cortex ATAC-seq to an estimated 180-fold for STARR-seq. In several assays, accuracy changed little over a wide range of speeds before dropping sharply. From the mouse cortex timings (Supplementary Table 3b), we estimated that predicting accessibility for one million sequences would take eight hours with the ensemble (test *r* = 0.810), 57 minutes with the most accurate student (*r* = 0.806) and ten minutes with a faster student (*r* = 0.798, Fig. 3a). Across the seven tasks, the best students at least as fast as the reference model retained 70.9–99.9% of the ensemble’s gain in test correlation over that model (Supplementary Fig. 15a). On every task, at least one student was faster and more accurate than the best individual teacher (Supplementary Fig. 15b).

To test how well the two-stage procedure generalized (Supplementary Table 4), we retrained the teachers and students for the PARM assay on data from six other cell lines and from K562 cells after heat shock. We kept the architectures and training settings selected in K562. In all seven conditions, the top student design on K562 validation data came within 0.003 of the ensemble’s test correlation, with gains over PARM similar to those in K562 (Supplementary Figs. 12a, 16a and Note 4). We also distilled the ensemble of 19 teachers retrained on GM12878 ATAC-seq data without further tuning. All 14 students that completed training outperformed the released ChromBPNet and Cherimoya models in predicting accessibility profiles within peaks and total signal across regions (Supplementary Fig. 11a–c and Note 6). For both assays, we could train fast, accurate models in new cell types without repeating either search.

We next asked how well our score for predicting chromatin accessibility would guide us in selecting a model to prioritize genetic variants. For each of the 14 students, we ranked variants in lymphoblastoid cells by the absolute difference in predicted log read counts between alleles^43,51^. Seven students outperformed Cherimoya in average precision for distinguishing variants associated with changes in chromatin accessibility from controls. Had we selected the four students that scored highest for regional accessibility, we would have missed all seven. On a second panel of variants associated with changes in DNase sensitivity, all 14 scored below Cherimoya (Supplementary Figs. 11d,e and 37 and Supplementary Note 6).

For GRACE, Gosai and PARM^35^, the students and teachers with the highest validation scores predicted variant effects about as accurately as their respective ensembles (Supplementary Figs. 16b, 17a and Table 5). In the original study, Gosai and colleagues used Malinois to design sequences for cell-type-specific expression and assayed them in three cell types^37^. On 93,435 of these designs, the student we trained on the original MPRA approached the ensemble in predicting both activity (*r* = 0.900 versus 0.908) and cell-type specificity (*r* = 0.786 versus 0.808, Supplementary Fig. 17b,c). In mouse cortex, we compared the student and teacher that ranked first on validation data. The student predicted accessibility at cell-type-specific peaks on held-out chromosomes more accurately in all 19 cell types (Supplementary Note 7). To select an enhancer for a particular cell type, however, we also need to know where else it is active. Two students in the same speed range, for instance, predicted accessibility at cell-type-specific peaks equally well (*r* = 0.759 for both). Yet on a panel of 171 enhancers tested in mice^38,52^, one predicted cell-type specificity considerably more accurately than the other (mean average precision of 0.765 versus 0.181, Supplementary Fig. 20d). We thus also used this panel to select students for retraining. Among those we retrained, the two highlighted in Fig. 3b ranked these enhancers about as accurately as the ensemble (Supplementary Fig. 18).

As gains leveled off, our experience with distillation suggested a way to steer the search toward faster predictors. For four of the seven tasks, we completed fewer fits across all student searches combined than in the initial search (Supplementary Table 2). For GRACE, the first student in each of three speed ranges predicted activity on held-out sequences more accurately than the teacher we selected from 474 fits using validation data (Supplementary Note 3). The student in the highest speed range evaluated 2.3 times as many sequences per second as the teacher (test *r* = 0.816 versus 0.811). After further search at similar speeds, the student we selected on validation data approached ensemble accuracy (*r* = 0.824 versus 0.825). We might have found equally fast and accurate models by continuing the initial search. With distillation, we saw gains before the agent refined any of the three designs.

### Focusing a search on one aspect of model development

So far, we had let the agent vary both the architecture and the training procedure. When we have some intuition for why a model falls short, we can narrow the search. In two campaigns, we kept the architecture fixed and searched over training procedures. In one, we wanted to predict unusually high or low activities even when we had few or no training examples at either extreme. In the other, fine-tuning on cell-type-specific peaks improved predictions for these regions at the expense of accuracy across all peaks, most of which were shared across cell types. In a third, we explored how to incorporate cell state into a pretrained network to predict differences in chromatin accessibility across cell types.

#### Training on a biased sample of sequences

In designing sequences, we often seek activities higher than any in the training data^34,37^. Highly active sequences may be rare in the training library yet make up much of the library we design. A model that predicts activity accurately for most sequences in the original library may thus systematically underestimate the activity of the strongest ones. To mimic this distribution shift, we started with a K562 reporter library in which we knew the activity of each fragment^41^. We constructed three training sets by retaining 10%, 2% or none of the fragments in the highest and lowest deciles of activity (Fig. 4a). To isolate the effect of sampling bias from that of training set size, we supplemented each set with fragments of intermediate activity and included a size-matched control sampled at random from the original training set. We evaluated all models on the same test set spanning the full range of activities. We told the agent how we sampled the fragments and asked it to improve predictions at both extremes by changing only how we trained MPRA-LegNet^41,42^. We scored each proposal by averaging the validation scores from separate fits to the three biased samples (Supplementary Table 6).

**Figure 4.**
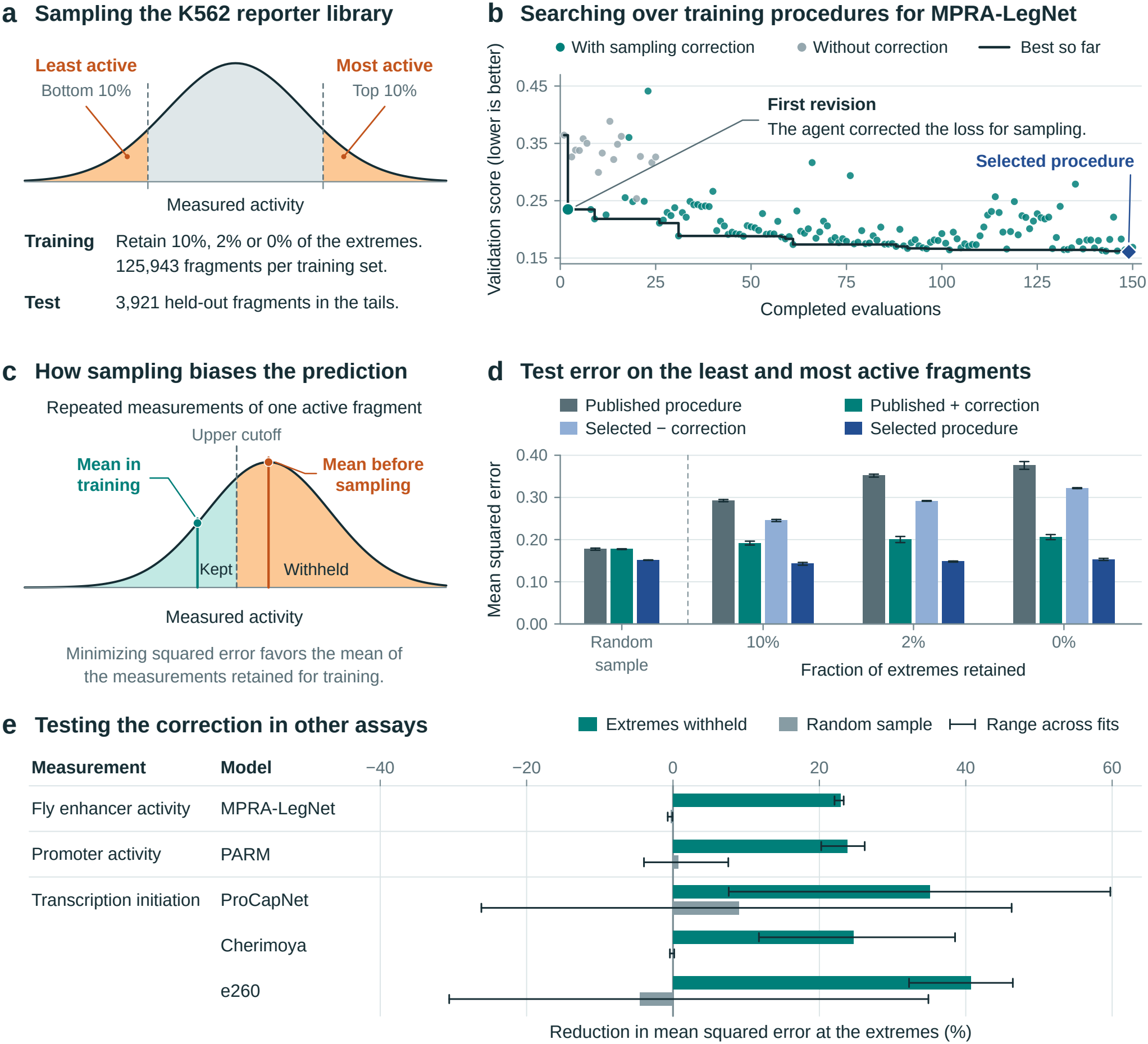
A focused search for a training procedure when extreme activities are rare. a, We drew three samples of the same size from a K562 reporter library^41^. We retained 10%, 2% or none of the fragments in the two tails of the activity distribution and filled the remaining places with fragments of intermediate activity. b, We fixed the MPRA-LegNet architecture and gave the agent the cutoffs and retention fractions. For each evaluation, we trained the network separately on all three samples using the proposed procedure. We averaged the mean squared error (MSE) on the validation tails across samples, with a penalty for increasing error across the full validation set. The first proposal (C2) corrected the loss for sampling. Every subsequent leader retained a version of this correction. c, When we withhold the upper tail, a fragment whose mean activity lies above the cutoff enters training only if its measured activity falls below the cutoff. The curves in a and c are schematic. d, We added the refined correction (C9) to the published procedure^41, 42^. For the biased samples, we also removed the correction from the procedure selected on validation data (C150). Bars show mean test MSE on the same 3,921 fragments across three training runs. Error bars indicate one standard deviation. e, We tested the correction in three other assays, withholding both tails for fly enhancers and the upper tail for promoter activity and transcription initiation. Each comparison included a random sample of the same size. Bars show the percentage reduction in mean test MSE at the extremes relative to the original loss. Whiskers span the reductions in three paired fits. For PARM, we also changed the underlying loss from Poisson to squared error. Of the 20 refitted PRO-cap models, e260 ranked first on validation data (Supplementary Note 14).

The agent’s first proposal was to correct the loss for the way we had sampled the fragments. This change accounted for nearly two-thirds of the eventual improvement in the validation score (Fig. 4b). To isolate the effect of the correction, we used a later proposal that changed only the loss in the published procedure. The loss for each fragment was

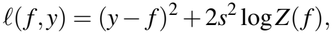

where *y* is the measured activity, *f* is the predicted activity and *s* is the assumed standard deviation of repeated measurements about *f*. Assuming normally distributed measurements, *Z*(*f*) is the probability of retaining a measurement for this fragment relative to one between the two cutoffs. Up to a constant and a scale factor, this loss is the negative log likelihood of the measurement given that we retained the fragment (Supplementary Note 14). Conditioning on which measurements we retain has a precedent in truncated regression^53,54^. Consider a fragment whose mean activity lies just above the upper cutoff (Fig. 4c). If we measured its activity repeatedly, we would preferentially retain measurements below the cutoff. Minimizing squared error alone would favor the mean of the retained measurements and thus underestimate the fragment’s activity. As *f* increases beyond the cutoff, *Z*(*f*) decreases. The second term thus offsets some of the penalty for predicting an activity higher than the one we measured.

Adding the correction to the published procedure improved predictions at the extremes for all three biased training sets. It made little difference in the size-matched control, where we sampled fragments without regard to their activity (Fig. 4d). With further search, the agent gave more weight to fragments whose activities differed most from the median and penalized disagreement between predictions for the two orientations of a sequence. In each biased sample, the procedure we selected on validation data reduced mean squared error at the extremes by about a quarter relative to the correction alone. Removing either change increased the error at the extremes. Removing the sampling correction had the largest effect, yet slightly reduced the error across the full test set because most fragments had intermediate activities (Supplementary Note 14).

Next, we tested whether the loss function we identified in the search generalized to models with different architectures trained on data from other assays (Fig. 4e). The correction improved predictions for fly enhancers when we withheld both extremes from training. In PARM, predictions also improved for the most active promoter fragments, which we had withheld from training and validation. Since we also changed the loss from Poisson to squared error, we could not isolate the contribution of the correction. We similarly withheld the regions with the highest counts in the PRO-cap experiment. Here, the networks jointly predicted how often transcription began in a region (count) and where it began along the DNA (profile). Correcting only the count loss improved predictions of total counts at the most active test regions for all three networks, including ProCapNet and Cherimoya (Supplementary Fig. 19b and Note 14).

#### Fine-tuning on cell-type-specific peaks

To identify enhancers that might drive expression selectively in one cell type, we are particularly interested in regions accessible in only a few cell types. In the CREsted study, Kempynck and colleagues trained DeepBICCN2 in two stages, first on all peaks in mouse motor cortex and then on cell-type-specific peaks^38^. Our initial search focused on predicting accessibility across all peaks. When we fine-tuned one of the resulting networks on cell-type-specific peaks, its accuracy improved on similar peaks but declined across all peaks (Supplementary Fig. 20a). We thus continued the campaign by comparing ways of fine-tuning the same network, scoring predictions on both sets of peaks (Supplementary Fig. 21a). The procedure we selected used replay, a continual learning method in which a network revisits examples from an earlier task as it learns a new one^55^. As the network learned to predict measured accessibility on cell-type-specific peaks, we also asked it to reproduce the predictions of a frozen copy of the original network on a broader sample of peaks^56,57^. With replay and an additional correlation term in the loss, the network matched ordinary fine-tuning on cell-type-specific peaks (both *r* = 0.783) and retained more accuracy across all peaks on held-out chromosomes (*r* = 0.796 versus 0.772, Supplementary Fig. 20b and Note 7).

#### Incorporating cell state into a sequence model

A DNA sequence can be accessible in one cell type and inaccessible in another. One way to build a context-aware sequence-to-function model is to condition its predictions on measurements of cell state^58^. Where and how to use this information is less clear. In scooby, cell state determines how the output layer combines sequence features^59^. Corgi and AlphaGenome 2 use feature-wise linear modulation (FiLM) to scale and shift features within the network^60–62^. Bolero adjusts the weights of individual layers through low-rank adaptation (LoRA)^63,64^. Since these models also differ in architecture and training data, we compared ways of conditioning the same pretrained network.

In developing Bolero, Liu and colleagues adapted Flashzoi, an accelerated variant of the pretrained sequence model Borzoi^65,66^, to predict accessibility using measurements from more than ten million cells across six mammalian species^63^. We focused on one of these datasets, in which Wang and colleagues measured accessibility and gene expression in the same nuclei from developing human cortex^67^. Liu and colleagues grouped nuclei in similar states and provided a numerical representation of each state^63^. We started each fit with the same pretrained Flashzoi weights and cell-state representations. We asked the agent to explore how and where to incorporate cell state into the network and how to train it.

At the most variable peaks in held-out genomic regions, the mean correlation between predicted and measured accessibility across 100 cell states was 0.636 for Bolero’s human model (WholeHuman) and 0.657 for its multispecies model (Borzoi10M). Two models developed in the search improved on both, one with cell-state-dependent attention (*r* = 0.672) and the other with cell-state-dependent spatial filtering (*r* = 0.673, Supplementary Fig. 20c). In the first model, the agent extended Bolero’s low-rank adaptation to the attention layers, allowing cell state to influence which positions along the DNA exchanged information.

In the second, the agent added spatial filters that allowed the network to emphasize local changes in sequence features in one cell state and broader patterns along the DNA in another. To assess how much these additions helped, we applied the training procedures suggested by the search to Bolero with its original conditioning alone. We obtained nearly the same accuracy (*r* = 0.671). We fitted each design once and resumed training the spatial-filter model after inspecting test scores (Supplementary Fig. 22).

Bolero was first trained to predict ATAC-seq profiles and then fine-tuned with a new output head to predict gene expression^63^. On the same held-out peaks, the mean correlation for chromatin accessibility fell from 0.636 to 0.581 for WholeHuman and from 0.657 to 0.598 for Borzoi10M. When we began fine-tuning five models from our search to predict gene expression in the same cells, we observed a similar decline in all five. When we repeated the second stage of training, we first trained the new layers alone. Drawing on our experience with continual learning in the CREsted campaign, we then fine-tuned the network with replay, reducing the learning rate for the shared weights tenfold (Supplementary Figs. 20e and 23). On the held-out peaks, the mean correlation for accessibility dropped only slightly, from 0.672 to 0.651 for the attention model and from 0.673 to 0.655 for the spatial-filter model. We then averaged the predictions of all five models, each fine-tuned on the developing human cortex dataset alone. Our ensemble approached the accuracy of Borzoi10M-Gene in predicting gene expression (*r* = 0.562 versus 0.583) and predicted accessibility more accurately (*r* = 0.668 versus 0.598, Supplementary Note 9). For chromatin accessibility in developing human cortex, we appeared to gain more by changing how we trained Bolero than by changing how we incorporated cell state.

### Searching for interpretable rules

In searching for faster predictors, we limited the time a network could take to make a prediction. For interpretability, we can constrain how a model combines its inputs. In linking an enhancer to a gene, for instance, we would like to know which measurements favor that gene over others nearby. We thus searched for simple rules that combined chromatin measurements to link enhancers to genes or predict contacts between regions of DNA.

#### Linking enhancers to their target genes

An enhancer can regulate a gene hundreds of thousands of bases away, often with several other genes in between. One way to distinguish among these genes is to consider how often the enhancer contacts each promoter. The Activity-by-Contact (ABC) model^28^ multiplies an estimate of enhancer activity by the frequency of contact with the promoter and divides by the sum of these products over candidate enhancers for the gene. ENCODE-rE2G^29^ uses DNase accessibility alone to estimate activity in its ABC score and combines this score with seven other features in a logistic regression.

We first searched over regressions, reasoning that the most informative features might suggest a simpler rule. We used the K562 screens assembled by Gschwind and colleagues^29^, in which perturbing a candidate regulatory element with CRISPR significantly reduced expression of the proposed target gene in 471 of 10,356 tested pairs. When we refitted our leading regression without Hi-C, average precision fell from 0.751 to 0.354. Since we lack Hi-C maps for many cell types, we repeated the search, giving equal weight to predictions with and without Hi-C. The resulting regression performed about as well without Hi-C as the previous one had with it (Supplementary Fig. 38). One feature of this new regression combined activity and contact much like ABC. When we averaged the scores with and without Hi-C, a regression with this feature alone performed about as well as our refit of ENCODE-rE2G (average precision 0.630 versus 0.625, Supplementary Fig. 24). We thus gave the agent examples from the regression search and asked it to develop rules without fitting coefficients to the perturbation data. After 500 evaluations, we directed the search toward simplifying two of the most promising rules. The resulting contact share rule (C28) used just five terms and retained about 95% of the gain in average precision we obtained with our best rule over ABC (Supplementary Note 8).

Given how well C28 performed, we wondered what other simple rules we might have overlooked by starting with the features of a regression. We thus started again from ABC and searched directly for rules without fitted coefficients. When we placed no limit on the number of inputs, the highest-scoring rule (C608) had 46 terms. To simplify the rules, we repeated the search, first allowing up to eight inputs and then six.

To compare the rules with published models, we adopted the scoring procedure of Pritchard and colleagues^68^ for these three searches and rescored ABC and C28 in the same way (Methods). We scored each proposal by its mean area under the precision–recall curve (AUPRC) in K562 with and without Hi-C (Supplementary Table 7a). Within 75 evaluations, each search yielded a rule that improved on C28 in both settings. With Hi-C, C608 improved the AUPRC from 0.717 for C28 to 0.757 (Fig. 5a). The leading rule in the search limited to eight inputs (C316) performed nearly as well (0.755). The advantage of C608 was more apparent when we withheld Hi-C.

**Figure 5.**
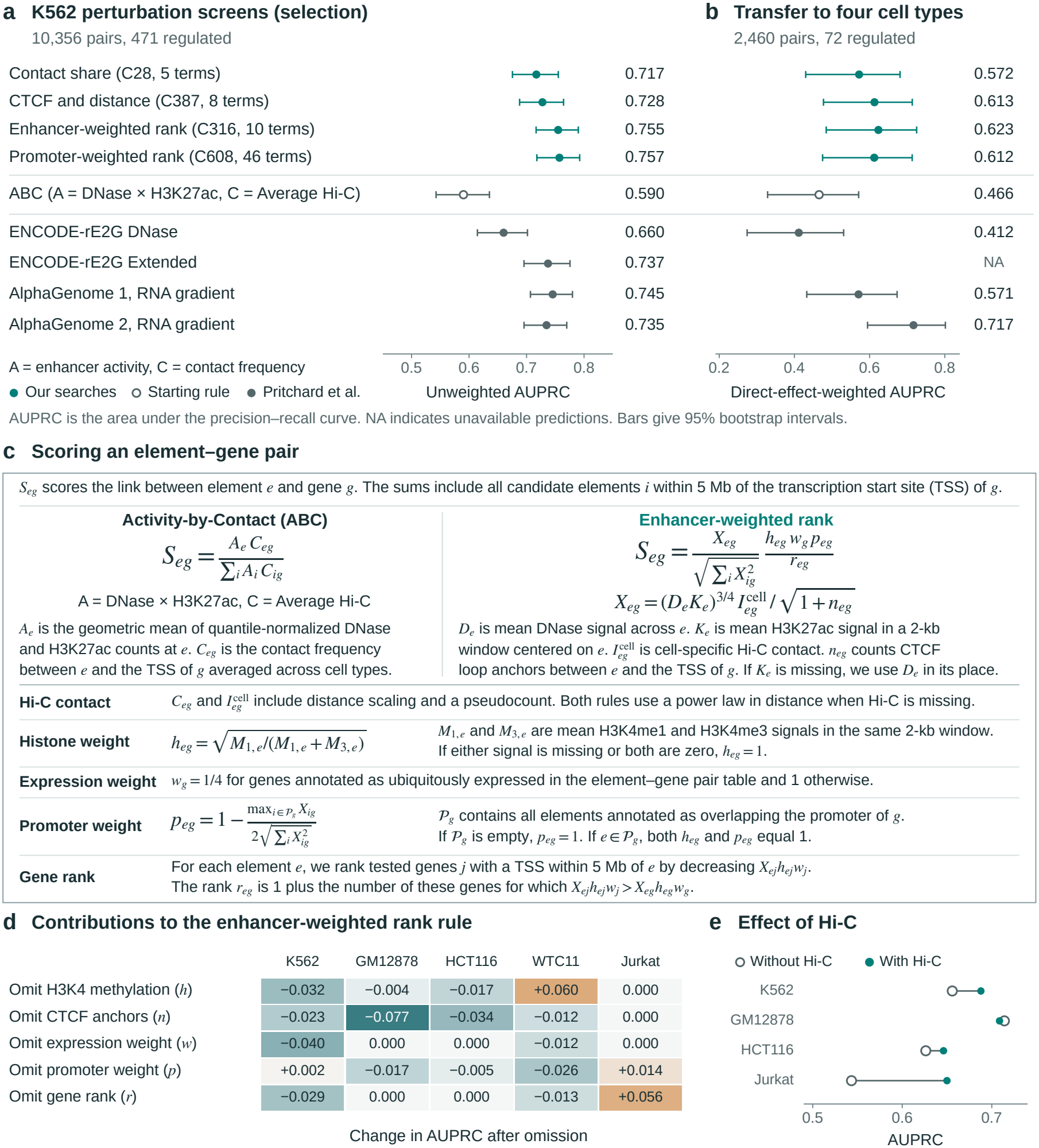
Linking enhancers to their target genes. a,b, We evaluated four rules on CRISPR perturbation data from Pritchard et al.^68^ (Tables S4 and S5). For regulated pairs, perturbing the element significantly reduced gene expression. Parentheses give the candidate identifier and the number of terms in the code, counting distinct input columns and occurrences of numerical constants other than 0, 1 and numerical safeguards. Supplementary Table 8c,d gives the equations and compares our starting rule with both ABC variants from Pritchard et al. For ABC and our rules, we summed scores across elements overlapping each perturbed region. Bars give pointwise 95% intervals from 10,000 paired bootstrap samples stratified by genomic distance. a, We selected C608, C316 and C387 by their mean K562 AUPRC with and without Hi-C. Points show AUPRC with all available inputs. b, We pooled GM12878, HCT116, WTC11 and Jurkat using the direct-effect weights of Pritchard et al. We inspected some transfer scores during the searches. In Jurkat, we rescored C28 and C387 using DNase at the element in place of missing H3K27ac. c, Both rules assign zero if the normalization denominator is zero. In Jurkat, ABC uses normalized DNase counts alone. d,e, We evaluated C316 on 1,918 additional K562 pairs (118 regulated) and in each transfer screen. d, Change in unweighted AUPRC after omitting each component, including its use in the gene rank. Teal indicates a decrease and orange an increase. In GM12878 and HCT116, each element had only one tested gene within 5 Mb. e, Both versions retained the CTCF adjustment. WTC11 lacked cell-specific Hi-C.

When we pooled measurements from four other cell types, the three new rules had similar AUPRCs. All three ranked above ABC and C28 and below AlphaGenome 2 (Fig. 5b). For each comparison with C28, however, the paired 95% bootstrap interval for the difference in AUPRC included zero (Supplementary Table 8b). When we omitted WTC11, which accounted for nearly 80% of the tested pairs, C28 performed best among the four rules (Supplementary Table 8a).

ABC compares candidate enhancers for the same gene. All four rules also compare candidate genes for the same enhancer, as Hecker and colleagues proposed in their adaptation of ABC^69^. Consider two equally active enhancers that contact a gene’s promoter equally often. ABC gives them the same score. If one also contacts several other promoters, C28 gives it less weight because a smaller fraction of its contacts is with this gene. The other three rules rank the genes for each enhancer. In the promoter-weighted rule (C608), a gene can rank ahead of another with more frequent contacts if its promoter is sufficiently active. With six inputs, the agent developed a rule (C387) that ranks genes separately by genomic distance and by the number of intervening CTCF loop anchors. The enhancer-weighted rule (C316) uses the number of intervening anchors to adjust the contact frequency itself and divides the score for each gene by its rank (Fig. 5c). Even a small difference in contact frequency can thus determine which of two genes receives the full score and which has its score halved. In K562, we compared the genes that C316 and C608 ranked first with Hi-C. After excluding ties and regions with only one gene tested, the two rules favored different genes for 204 of 1,873 regions (Supplementary Note 8).

We focused on C316 since it used only ten terms and, with Hi-C, predicted enhancer targets in K562 nearly as well as C608. We removed each component in turn to assess its contribution in each cell type. For instance, an accessible region near a gene could itself be the promoter of another gene. C316 uses two histone marks to distinguish enhancers from promoters^70^. The higher the level of H3K4me3 relative to H3K4me1, the more C316 discounts the activity of the element, except at the target gene’s own promoter. Removing this term reduced AUPRC by 0.032 on additional K562 screens but improved it by 0.060 in WTC11 (Fig. 5d). In GM12878, removing the adjustment for intervening CTCF loop anchors reduced AUPRC by 0.077, whereas replacing the measured contact frequencies with estimates from genomic distance had little effect (Fig. 5d,e). In the search limited to eight inputs, 32 other candidate rules came within 0.005 of C316 in mean K562 AUPRC. In WTC11, their AUPRCs ranged from 0.404 to 0.485, although only 15 of the 1,921 pairs were regulated (Supplementary Note 8). A more extensive search would likely improve predictions in K562. Had we scored each proposal across all five cell types, however, we might have pursued quite different rules that generalize better. To test this possibility, we would need to screen more enhancer–gene pairs and collect matched epigenomic profiles in additional cell types.

#### Predicting chromatin contacts and domain boundaries

Since we lack Hi-C maps for many cell types, we next asked how well a simple rule could predict the contact map itself from other chromatin measurements. Akita and Orca predict contacts from DNA sequence^71,72^. C.Origami also uses chromatin accessibility and CTCF binding^73^. Epiphany uses these chromatin measurements and histone modifications^74^. We focused on the insulation profile, which measures how often contacts span each position along a chromosome. Dips in this profile mark boundaries between chromatin domains^75^.

We began with two searches to predict the K562 map, one over regressions and the other over rules with no fitted coefficients. Many domain boundaries are shared between K562 and GM12878^76^. A rule could thus locate these boundaries in both cell lines without distinguishing between them. For the four rules we carried forward, the mean of the contact and insulation correlations was 0.52–0.58 in K562 and only about 0.18 for differences between the maps (Supplementary Note 10). In a third search, we gave equal weight to predicting the K562 map and the differences between the two maps. The leading rule predicted these differences with a mean correlation of 0.32. We then extended the search to three cell lines, scoring how well each rule predicted deviations from the mean map of K562, GM12878 and IMR-90. We combined the leading rule for predicting these differences with the original K562 rule and searched for a simpler equation that retained accuracy on both tasks.

We developed the rules on six chromosomes and evaluated them on eight others in HepG2 and HCT116. We saw these results when choosing which rules to report. The revised rule predicted insulation more accurately in both cell lines than our regression, C.Origami or Epiphany (Supplementary Note 10). Both networks performed better with the authors’ inputs in control cell lines. Averaging the three reference maps gave even higher correlations with measured insulation, yet predicted identical boundaries in both cell lines (Supplementary Table 9). We thus asked how well the rules predicted changes in contacts across boundaries absent from the reference maps. In both HepG2 and HCT116, the revised rule correctly predicted a decrease in contacts more often than the original rule (Supplementary Fig. 25c). Swapping the two cell lines’ measurements reduced accuracy only in HCT116 (Supplementary Note 10). For lost boundaries, the original rule more often predicted the increase in contacts (Supplementary Fig. 25e). Locating boundaries remained difficult. Both rules recovered about half in each cell line (Supplementary Fig. 25d).

We next searched for rules within a physical model of loop extrusion. As cohesin enlarges a DNA loop, bound CTCF can impede it more strongly from one direction^77^. The differentiable loop extrusion model (dLEM) predicts contacts from the rates of movement in each direction^78^. Subic and colleagues fitted these rates to Hi-C maps or predicted them from genomic features using regression or a neural network (deep dLEM). We kept dLEM’s equations for loop growth fixed and asked the agent to relate chromatin measurements to cohesin loading, directional barriers and compartment state. We scored each rule on the reference Hi-C maps without fitting coefficients. The extrusion model predicted insulation less accurately than the direct rule in both cell lines (Supplementary Fig. 26a). Ignoring CTCF motif orientation while retaining total binding reduced its mean insulation correlation from 0.56 to 0.41 (Supplementary Fig. 26b and Note 10). Both models provide simple, interpretable baselines for predicting contacts in a new cell type without fitting to its Hi-C map.

### Searching for mechanisms of transcription factor binding

In searching for accurate predictors, we often had a choice among models that performed about equally well. In biophysics, finding such alternatives can be the purpose of the search. We often start with some intuition for how a biological process works, translate our assumptions into equations and fit the model to the available measurements. We can then design an experiment to test its predictions. Yet several mechanisms may account for the measurements equally well^24,79^. An experiment that confirms a prediction they all share does little to distinguish them. We developed DISCERN (Fig. 6) to make it practical to explore many alternative mechanisms before deciding what to measure next. We specify how the biological process gives rise to the measured signal and use EvoLoop to search over models based on different physical assumptions. The agent translates each proposed mechanism into equations and implements the model. Among models that fit comparably well, we look for conditions under which their predictions differ^24,80^. We tested DISCERN using three published studies of transcription factor binding. In the first two, existing measurements helped us narrow the alternatives. In all three, the remaining disagreements suggested further experiments.

**Figure 6.**
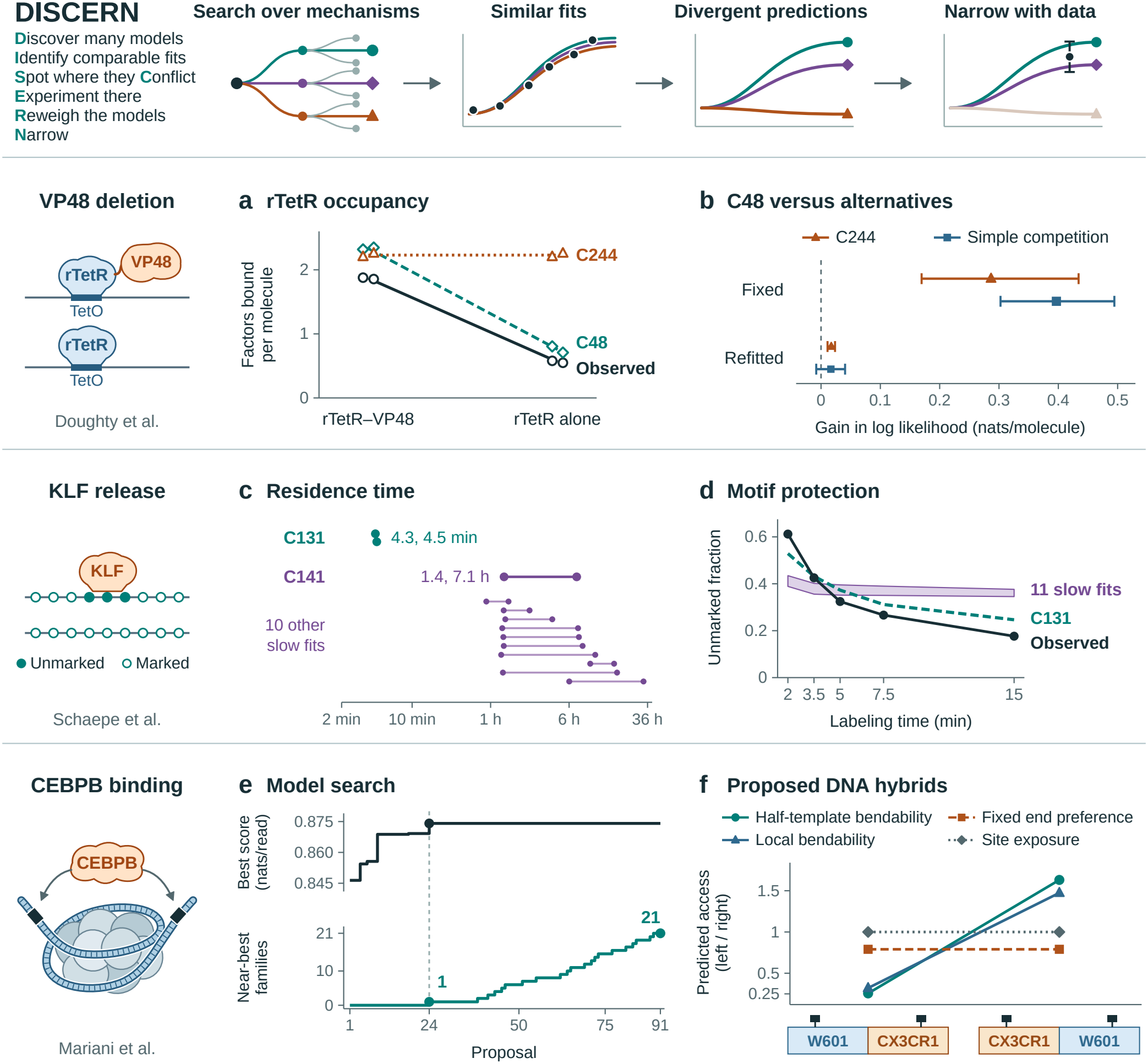
Using DISCERN to compare alternative mechanisms of transcription factor binding. In the schematic, three mechanisms fit the same observations. A further measurement (black point with error bar) favors two of them. a,b, Can models fitted with the activation domain present predict binding after its removal? a, Mean rTetR occupancy across 26 TetO-positive reporters per replicate after 24 h at 1,000 ng/ml doxycycline^32^. Lines connect means. b, Gain in log likelihood for the model with a dose- and time-dependent VP48 contribution (C48) over each alternative across 29 reporters. We selected C48 and the model predicting little change (C244) on the same deletion reads used for scoring with energies fixed. We then refitted energies on each replicate and scored the other. Bars show paired 95% bootstrap intervals over reporters. c,d, Could the labeling time course distinguish minutes from hours of binding? c, Each pair of points gives the KLF residence times we inferred from two replicate experiments by Schaepe et al.^31^. The leading faster (C131) and slower (C141) models fitted whole molecules comparably well. d, Fraction of unmarked GpCs at KLF motifs, averaged across two seven-site training arrays and two replicates. Shading spans the 11 slower models. e,f, Which additional mechanisms emerged after the best score stopped improving? e, Best validation score (log-likelihood gain over input abundance) for CEBPB binding in PIONEAR-seq^30^ and number of families assigned by the agent within 0.004 nats per selected read of the final best score. f, Predicted access at matched sites 25 bp from either end of two proposed Widom 601 (W601) and CX3CR1 hybrids. Of the four models shown, only the two bendability models predict a reversal in end preference. We developed both after the search.

#### Predicting the effect of removing an activation domain

In the synthetic transcription factor rTetR–VP48, rTetR binds DNA and VP48 activates transcription. Doughty, Hinks, Schaepe and colleagues found that removing VP48 reduced binding even though the DNA-binding domain remained intact^32^. Inhibiting BAF, a complex that remodels chromatin, also reduced binding of the intact activator and had little effect on rTetR alone. The authors proposed that VP48 promotes binding by destabilizing nucleosomes. We asked how much of the decrease in binding we could anticipate from measurements with the intact activator (Fig. 6a and Supplementary Table 10). The authors used an enzyme to mark accessible DNA, leaving footprints where bound proteins protected the DNA. We asked the agent to model how binding depended on the arrangement of sites, the dose of doxycycline and the time after induction. We fitted 249 equations to the footprints of the intact activator, separately in each replicate. Based on how well the models predicted footprints at doses and times withheld from fitting, we retained 138 equations in a nominal 90% model confidence set^81^ (Supplementary Note 13).

We predicted binding of rTetR alone by removing any contribution specific to VP48 and keeping all other parameters fixed. Although we had directed the agent to explore mechanisms that would make different predictions after deletion, 94 of the 138 equations predicted almost no change in factor or nucleosome occupancy. Another 39 predicted a substantial change and five an intermediate one (Supplementary Note 13). One equation illustrates why fitting the intact activator could tell us so little about binding of rTetR alone. If rTetR and VP48 each contribute a constant to the binding energy, we can increase one contribution and decrease the other by the same amount without changing a single prediction for the intact activator. Yet the amount of binding we predict after deletion depends on how we divide the energy between the two domains.

We compared the predictions with two rTetR-only samples we had set aside from assay calibration. We retained nine models whose fits we could not distinguish from the best in their respective groups (Supplementary Note 13). Seven predicted little change, one an intermediate change and one a substantial decrease in binding. The model predicting a substantial decrease gave the best fit across both replicates. In this model, the contribution of VP48 varied with dose and time, helping distinguish it from a constant contribution of rTetR. It captured the relative drop in binding in both replicates, although it overestimated binding with and without VP48 (Fig. 6a). When we selected on one replicate and scored the other, which group performed better depended on the replicate used for selection (Supplementary Note 13).

Doughty and colleagues^32^ had accounted for binding of rTetR alone by fitting a model of simple competition between rTetR and nucleosomes directly to the deletion data. With the binding energies fixed at the values we had fitted with VP48 present, our selected model improved the log likelihood of the deletion footprints over simple competition by 0.397 nats per molecule (Fig. 6b). Once we refitted the energies on one deletion replicate and scored the other, simple competition performed almost as well. The gain fell to 0.017 nats per molecule (95% bootstrap interval *−*0.008 to 0.041). The measurements at 24 hours still left open how quickly rTetR bound. Our selected model predicted that binding of rTetR alone would level off within ten minutes of induction, whereas binding of the intact activator would continue to increase for hours (Supplementary Note 13). The leading model in the group predicting little change predicted nearly identical time courses for the two proteins. Measuring binding of rTetR alone over the first minutes and hours after induction could distinguish these predictions.

#### Inferring how long KLF remains bound to DNA

While KLF is bound, it protects its site from labeling. Once it leaves, an enzyme can mark the exposed DNA. From the time course of labeling, Schaepe and colleagues inferred a residence time of 1.8 minutes in nuclei, close to the 1.4 minutes they measured for the purified KLF1 DNA-binding domain^31^. We recovered their estimate using their model of footprint detection (Supplementary Note 12). Since a nucleosome can also protect a KLF site, we asked how sensitive this estimate was to assumptions about how KLF and nucleosomes occupy an enhancer. We ran four searches totaling 1,219 evaluations (Supplementary Table 6). In the first two, many models accounted for average nucleosome occupancy as the authors varied the number and spacing of KLF sites (Supplementary Table 11). Quite different arrangements of proteins on individual molecules could give the same average. In the third search, we thus asked the agent to model the pattern of marks on each molecule at five labeling times. Some fits gave residence times of minutes and others of hours (Supplementary Fig. 27a). Both groups overestimated protection on enhancers with many KLF sites. We had assumed that the same fraction of molecules remained protected throughout labeling on every enhancer. In a fourth search, we allowed this fraction to vary among enhancers and pursued both ranges of residence times (Supplementary Note 12).

Of the 189 equations scored in the fourth search, we retained 180 after comparing their predictions on enhancers with KLF sites 25 bp apart (Supplementary Fig. 27b and Note 12). At 40-bp spacing, comparing each fit with the best in its group left one model with faster release and eleven with slower release (Supplementary Fig. 28a and Table 12). The leaders of the two groups gave similar negative log likelihoods for whole molecules (18.710 and 18.670 nats per molecule, respectively, Fig. 6c and Supplementary Table 12). Most positions we scored, however, lay outside KLF sites. If KLF remained bound for hours, few KLF molecules would dissociate during 15 minutes of labeling. We thus examined the KLF sites directly on two training enhancers with seven sites each. Between 2 and 15 minutes, the fraction of unmarked sites fell by 44 percentage points on average. The faster model predicted a drop of 28 points and the eleven slower models only 4–6 points (Fig. 6d and Supplementary Fig. 29a,b). The faster model penalized short nucleosome footprints near bound KLF. None of the arrangements allowed on either enhancer brought KLF close enough to incur this additional penalty (Supplementary Note 12).

Even at a KLF site, a delay in labeling could arise because KLF dissociates slowly or because the enzyme is slow to mark the DNA once KLF leaves. In fitting whole molecules, we had allowed the labeling rate to vary with the surrounding sequence. We instead fixed this rate at the value Schaepe and colleagues measured on accessible DNA flanking CTCF sites^31^ and refitted only the KLF release rate to the time course at KLF sites. The estimates now ranged from 1.3 to 8.4 minutes (Supplementary Note 12). With an independent estimate of the labeling rate, all twelve models thus supported the authors’ conclusion that KLF remains bound for minutes.

The KLF models still differed in what determined the fraction of molecules that remained protected across the entire enhancer (Supplementary Table 13 and Note 12). In one model, this fraction decreased with the number of KLF sites. In another, it decreased as more triplets of sites were occupied at the same time. In a third, a long stretch of DNA free of nucleosomes made persistent protection less likely. Adding sites can also increase the number of bound factors. Varying the concentration of KLF1 would allow us to change how many factors bind while keeping the number of sites fixed. Before examining the labeling time course at KLF sites, we had asked which of 324 possible measurements would best distinguish faster from slower release. For this comparison, we used the rates inferred from whole molecules. Increasing KLF1 on an enhancer with seven sites gave the greatest separation between the faster fit and its closest alternative (Supplementary Fig. 28c,d). Extending the simulated labeling time from 7.5 to 15 minutes, we held the persistently protected fraction fixed. The faster fit predicted less protection at the higher dose and all eleven slower fits predicted more. We repeated this calculation with the release rates we had estimated from the time course at KLF sites. All twelve models now predicted less protection (Supplementary Note 12). Once we accounted for the time course, the direction of the change could no longer distinguish these models of the surrounding chromatin. This dose comparison remains untested.

#### Distinguishing mechanisms of access to nucleosomal DNA

In the third campaign, we searched for biophysical models of how a transcription factor gains access to its binding site when DNA is wrapped around a histone core. In the site-exposure model of Polach and Widom^82^, DNA transiently unwraps from either end of the nucleosome. For a factor to bind near the middle, much of the DNA on one side would have to unwrap. If the histone core slid along the DNA, the same site could end up closer to the edge, leaving less DNA to unwrap. We used the PIONEAR-seq measurements of Mariani and colleagues^30^ to investigate how well we could distinguish these and other mechanisms. The authors randomized a 20-bp stretch of DNA at different positions along each of four nucleosome templates. By sequencing the library before and after selection for binding by CEBPB, they found that CEBPB favored internal sites on Widom 601 and opposite ends on CX3CR1 and NRCAM. On ALBN1, it showed no clear preference.

A sequence could be enriched after selection because CEBPB bound it with high affinity or because the nucleosome frequently exposed the site. To separate these contributions, we estimated the sequence preferences of CEBPB from the authors’ measurements on free DNA and held them fixed. Starting with unwrapping and sliding, we asked the agent to explore alternative mechanisms and express each as an equation for the probability that a given site was accessible. For sliding, for example, the agent had to specify how likely the histone core was to occupy each position and how much DNA would have to unwrap to expose the site. We fitted each model on two templates and scored how well it predicted which sequences were enriched on the third, rotating through Widom 601, CX3CR1 and ALBN1. On the third template, we recalibrated only how strongly differences in binding affected enrichment (Supplementary Note 11).

We scored 80 of the 91 proposed equations (Supplementary Note 11). By proposal 24, we had already found the model that would rank first at the end of the search (Fig. 6e). In this model, the histone core could slide more readily in one direction than the other. At that point, sliding was the only family within 0.004 nats per selected read of the best score. By the end of the search, 22 equations fell within this range. The agent assigned them to 21 families (Supplementary Fig. 30a). In one model, for example, CEBPB bound DNA that had already lost its histone core. In another, binding of CEBPB could displace the core. Despite reversing the order of events, these two models made nearly identical predictions as we moved a CEBPB site along each template in silico (Supplementary Fig. 30b). To see how much support the data gave to sliding itself, we fitted a curve that depended only on distance from the nearer end. The curve scored about as well as the sliding model without specifying how the site became accessible (0.8758 versus 0.8741 nats per selected read, Supplementary Fig. 31a).

To see how well these models generalized to a fourth template, we compared their predictions with the measurements on NRCAM. We had excluded the NRCAM nucleosome selections from the search objective, although the agent had seen results for controls on this template. We again recalibrated only the strength of selection. The leading model in each of the 21 families outperformed simple unwrapping from the nearer end on all three search templates (Supplementary Fig. 32a). On NRCAM, all 21 performed worse. An equation in which DNA unwraps as successive contacts with the histone core break rose from 63rd of 80 to first (Supplementary Note 11). We thus returned to the full set of equations to see which could account for binding across transcription factors. Of the 77 alternatives we could compare across ten factors, only one improved on simple unwrapping on average (Supplementary Table 14). Omitting OCT4 from the average erased this advantage (Supplementary Note 11).

Simple unwrapping from the nearer end performed well across factors, yet it predicts equal access at sites equally far from either end. It thus could not explain why CEBPB favored opposite ends on CX3CR1 and NRCAM. Mariani and colleagues^30^ found that the DNA at the preferred end of each template was predicted to bend less readily. They proposed that the greater cost of bending this DNA around the histone core favors unwrapping. In a separate binding assay, they placed the same CEBPB motif near either end of NRCAM and found stronger binding at the end predicted to be more rigid. After the search, we followed up on their proposal by writing two equations relating the cost of unwrapping to predicted DNA bendability. We fitted each equation on six transcription factors and predicted enrichment for the seventh. Averaged over the seven choices of factor, neither equation improved on simple unwrapping (Supplementary Fig. 32b and Note 11).

Comparing the predictions of these equations with those of the simpler models suggested an experiment (Fig. 6f). We considered exchanging halves of Widom 601 and CX3CR1 and compared predicted access at sites 25 bp from either end of the two reciprocal hybrids. Simple unwrapping predicts equal access. A fixed difference in the cost of unwrapping the two ends favors the same side in both hybrids. For each bendability equation, six of seven fits favored the end contributed by CX3CR1, whichever side it occupied (Supplementary Fig. 32d). We have yet to measure binding on these hybrids. After verifying nucleosome occupancy and position, we could test whether the preferred end switches with the DNA. A reversal would implicate the sequence, although isolating the contribution of bendability would take a further experiment. Had we kept only the models that best predicted enrichment, we would have had little reason to pursue this comparison.

## Discussion

Developing a computational model can be framed as a search problem. With recent advances in AI, coding agents can propose and implement models and use the results of previous evaluations to decide which approaches to pursue. We developed EvoLoop to investigate how researchers could direct these searches and applied it in 14 modeling campaigns in regulatory genomics. We were struck by how quickly agentic search identified models that outperformed published models on validation data and how many different architectures performed comparably well. Restricting the search to simple rules for linking enhancers to genes allowed us to examine which biological assumptions improved predictions. In our studies of transcription factor binding, we deliberately sought biophysical models that assumed different mechanisms yet fit the same observations comparably well. We then identified conditions under which their predictions differed so that subsequent measurements could narrow the range of plausible mechanisms. Our aim was to illustrate the range of modeling problems we could address with agentic search and how quickly we could obtain promising results. For many of these problems, more extensive searches and further refinement of the most promising models would likely yield better solutions.

In many of our searches, the agent proposed and implemented several competitive models with relatively little input from us. This led us to reconsider how much weight we give to the development of a new model when assessing the scientific contribution of a study. We could have written several papers from a single search. In each, we could have provided a rationale for a new architecture, compared its performance with published models^83–85^ and conducted ablation studies to assess the contributions of individual components. The gains in accuracy could all have been supported. In one of these studies, for instance, we might have found that removing a particular component substantially reduced prediction accuracy. Yet several other architectures evaluated in the same search might have achieved similar gains without that component.

Researchers who have already begun to delegate model development to coding agents^7,22^ have a considerable competitive advantage over those who have yet to adopt these approaches. The extent of this advantage may be difficult to appreciate from a paper describing only the final model, particularly when the authors provide little information about how the model was developed. We would like to democratize agentic search to balance the competitive landscape. We made EvoLoop freely available so that researchers across disciplines can direct their own searches wherever models can be evaluated computationally. Researchers with little programming experience can describe their modeling problem to a coding agent such as Claude Code and ask it to walk them through setting up a search with EvoLoop. Given access to a server or computing cluster, the agent can install the software, write and test the code and determine how to submit jobs. Although training hundreds of models can be computationally expensive, the estimated cost of using a coding agent was often modest. Across the search stages reported in Supplementary Table 6, the median cost was US$53 for neural networks and US$226 for regressions, rule-based models and biophysical models, with a total of approximately US$6,600. When individual networks took several hours to train, our use of the coding agent was spread over several days. For models we could evaluate quickly, we could reach the usage limits of a subscription much sooner.

As we evaluated the models the agent proposed, we drew on our own experience to decide which approaches to pursue further. For instance, our previous work on knowledge distillation^46,49^ led us to direct a second search toward developing faster networks that could reproduce the average predictions of our most accurate models. In predicting chromatin accessibility in mouse cortex, we found that fine-tuning a network on cell-type-specific peaks improved predictions for these regions at the expense of accuracy across all peaks. Drawing on ideas from continual learning, we suggested that the agent explore training with replay^55–57^, in which the network periodically learns to reproduce its earlier predictions on a broader set of peaks during fine-tuning. Given a sufficiently large computational budget, an agent might have arrived at equally effective solutions on its own. In both cases, we suspect that our guidance helped us achieve the performance we observed with fewer model evaluations.

Researchers can also direct searches toward developing solutions to modeling problems that arise across many applications. As in our study of sampling bias (Fig. 4), we can design computational experiments in which we control the composition of the training data. For instance, we could withhold entire clades of homologous sequences from training and search for architectures and training procedures that improve generalization to evolutionarily distant sequences and enable models to adapt to new clades given only a few examples. In datasets where most enhancer activity is shared across cell types, we could search for training procedures that improve predictions for the relatively few cell-type-specific enhancers. By testing the most promising approaches across datasets and architectures, we may begin to identify general principles for learning from underrepresented examples. As this knowledge accumulates in the scientific literature, coding agents can in turn draw on it to guide future searches for solutions to related modeling problems, both within genomics and in other fields.

Many of the architectures our agents proposed appear to be new to regulatory genomics, although the individual layers and the principles underlying their design were already well established in machine learning. As we explore more of the ways in which these methods can be adapted and combined, improvements in performance may eventually plateau. Advances in fundamental machine learning research could have considerable impact in this setting. The development of even a single new type of layer, for instance, could give rise to a large number of architectures for agents to explore across disciplines. With a modest computational budget, a broad search over architectures is unlikely to yield such a layer. It could, however, quickly bring us close to the frontier of what we can achieve with existing methods. To push this frontier further, we will need to be creative in how we direct subsequent searches.

Agentic search may also change how we approach problems for which several explanations are consistent with the available measurements^86,87^. With DISCERN, for instance, we can sample broadly across classes of mechanistic models^88–90^ and use differences in their predictions to guide subsequent experiments^24,79,91,92^. We could extend this approach to causal inference by directing an agent to search for an ensemble of causal models that account equally well for the observed associations among variables. We could then identify interventions that would help distinguish among the proposed causal relationships. As the results of these interventions narrow the space of plausible causal models, we could repeat the search with the additional constraints.

The space of possible models is vast, and even an extensive search can sample only a small fraction of it. The genetic algorithm we used in EvoLoop is one of many approaches to exploring this space and tends to favor variations on models that have already performed well. We did not establish how much of the improvement over existing models we could have achieved by devoting comparable computational resources to optimizing them. For instance, we could give a Bayesian optimizer and a coding agent the same computational budget and the same choices of network architecture and training procedure and compare how accurately the models they identify predict independent measurements. To assess how much the agent benefits from the results of previous evaluations, we could repeat the search asking it to propose each design independently. The effectiveness of a given search algorithm may also depend on the capabilities of the language model and the constraints imposed by the software directing the search (the harness)^5,6,8^. A growing number of harnesses are available, and researchers can readily develop their own with the help of a coding agent. Given the variability from one search to the next and the cost of repeating these comparisons across problems and computational budgets, it is difficult to establish whether any one search procedure or harness consistently outperforms the others.

The choice of evaluation metric influences which approaches an agent pursues. For instance, in our initial search for predictors of chromatin accessibility in K562 cells, we included both peaks and background regions in training but evaluated models only on peaks. Some of our leading models predicted high accessibility in regions where we measured little signal. We revised the score to include the background regions (Supplementary Note 6). When researchers across a field direct their searches toward improving the same benchmark, we may see rapid gains on that benchmark with little improvement in the capabilities we would like our models to have^23,26^.

Having access to a large collection of competitive models provides an opportunity to evaluate the benchmarks themselves. In GM12878, for instance, our score for predicting chromatin accessibility across genomic regions would have led us to overlook several of our most accurate models for prioritizing genetic variants (Supplementary Fig. 37). Given a limited experimental budget, we could go further and ask how many functional variants each model would have identified for a fixed number of variants tested. Similarly, we could develop measures of how well these models support other applications, such as the design of cell-type-specific enhancers. Evaluating multiple capabilities as part of a multi-objective benchmark would allow us to investigate the extent to which improvements in one come at the expense of others and direct searches accordingly. Once we incorporate these measures into our searches, we will need independent experimental data to assess further progress. As model development accelerates, generating the data needed to evaluate these capabilities may increasingly become the limiting step. We would like to see sharing the results of a search become as common as sharing the code for a published model^93,94^.

Although a single investigation can now involve thousands of computational experiments, much of this information can be recorded automatically and made available through resources such as CAMEO, including approaches that were ultimately unsuccessful. Researchers and their coding agents can retrieve the code and training procedures for models explored throughout a campaign and use them as starting points for subsequent searches. As results accumulate across studies, we could investigate which modeling approaches generalize across problems and under what conditions. In the paper itself, we could devote more attention to the ideas that motivated the investigation, how the results of one experiment guided the next and what we learned from comparing different approaches.

As we democratize agentic search, we will also need to reconsider what we reward as scientific advances. Continuing to reward incremental improvements on established benchmarks could encourage researchers to publish at a rate that would easily overwhelm an already strained peer review system. Of greater concern to us is how these incentives influence the problems that young scientists choose to pursue. Given the pace at which AI is advancing, what we consider a difficult modeling problem today may become routine within a few months. In assessing the significance of a scientific contribution, we should give greater weight to the new capabilities it affords and the scientific questions it enables us to address.

## Methods

### Overview of EvoLoop

We developed EvoLoop to direct evolutionary searches over computer programs written by AI coding agents (Fig. 1). We specify what the agent can change and how we will evaluate each proposal. For example, to improve predictions from a biased training sample, we kept the network architecture fixed and let the agent change the training procedure. In searching for mechanisms of transcription factor binding, we let the agent change the equations describing how proteins interact with DNA and kept the fitting procedure fixed within each search.

A Python program, the controller, coordinates the search (Supplementary Fig. 1). The agent can start a new lineage, modify a previous design or combine features of two designs. For each proposal the controller provides the agent with the task, relevant code and results of earlier evaluations. The agent explains its proposal and implements it. The controller checks the edits and sends the program to a separate evaluator that fits the model, if needed, and returns a score. The controller records the code, its parentage, the score and any errors. Each result can inform the next proposal while other models are still being fitted. Researchers can review this history and redirect the search.

We refer to a set of related searches and follow-up analyses as a campaign. What we carry forward between searches depends on the question. For sequence prediction we used several accurate networks as teachers in a second search for faster predictors. For transcription factor binding we retained alternative explanations for the same observations and compared their predictions under conditions that could distinguish them.

### Setting up and directing a search

We started with a working program or specified the inputs and outputs of a function for the agent to implement. We identified which parts of the code the agent could change, how to score each proposal and which measurements to return to the agent. We kept the evaluator and the data used for scoring outside the editable code. We specified the resources available for each fit, the number of fits to run in parallel and the budgets for evaluations and agent calls. When we started from an existing model, we either evaluated it at the outset or supplied its score from an earlier fit under the same conditions.

Researchers can set up a search through the coding agent’s chat interface or edit the configuration files directly. The agent can prepare the starting program and evaluator, test them together and walk the researcher through the proposed settings. We supplied instructions and default settings, called skills, for several types of searches. For example, we used separate skills to vary both a network and its training procedure, to change only the training procedure, to fit regressions and to develop rules without fitted coefficients. Researchers can revise these settings for each search. We continued to refine the controller throughout the study.

We used Claude Code with Opus 5.5 for most campaigns (Supplementary Table 6). In some searches, a safety classifier blocked requests for new proposals. We were able to resume these searches only after switching to Sonnet 5.5. None of the searches we ran with Codex or Google Antigravity were flagged, although we did not systematically compare the three coding agents.

#### Allocation of evaluations

We specified how often to start a new lineage, revise a design within a lineage (mutation) or combine features of two designs (crossover). As each slot opened, the default scheduler chose the feasible move furthest below its assigned fraction, counting proposals already in progress. To give a new idea time to develop, we could allocate several evaluations to a new lineage before it competed with established lineages for further refinement. The controller then favored lineages with better scores and fewer refinements. We could limit the number of attempts per lineage and retire a lineage when its score failed to improve by a specified amount over a set number of refinements.

For a mutation, the controller could draw a parent from designs within a specified tolerance of the best score in the chosen lineage. For a crossover, it drew the second parent from a different lineage, favoring designs that made different errors when predictions were available. When we wanted to retain alternatives that differed in a particular property, we could group designs by that property and keep the leading design in each group as a potential parent.

#### Proposing and evaluating a design

The agent responsible for implementation (the writer) received the task, requested move, recent scores, errors and a summary of designs in progress. For a mutation the writer saw the parent’s code and score. For crossover it could use both parents’ code. Even in starting a new lineage it could see the leading design or, in its absence, the starting program. The controller could also sample training settings or exchange blocks of code directly.

The controller rejected changes outside the designated blocks and checked for duplicate combinations of code and training settings, allowing deliberate repeats. When the writer returned several admissible proposals for one slot, the controller multiplied the writer’s estimates of the size and probability of an improvement and added a configurable bonus for differences from recent code. It submitted the highest-ranked proposal locally or through Slurm. The evaluator returned the score, whether the evaluation succeeded and any diagnostic measurements we requested. The controller checked that the score was finite and that the fit met the specified limits. It ranked a design by the mean of its completed scores under comparable conditions. A design with only a provisional score from an interrupted fit could not serve as a parent.

#### Steering and stopping a search

In *harnessed* mode the controller chose the move and parents according to the settings we supplied. In *guided* mode a second agent, the strategist, could revise the allocation within limits we set. In *agentic* mode a coordinator could also choose the next move from those available, with the controller supplying the parents. An analyst could summarize results across lineages for the writer. In some campaigns an auditor also reviewed the proposals for redundancy and suggested further comparisons.

We reviewed results as the search progressed. We could ask the writer to pursue an idea, change how often it tried a new approach or allocate more evaluations to a promising lineage. These instructions applied to subsequent proposals while other fits were still in progress. When we changed the scoring function, we could evaluate earlier designs under the new criterion. For example, when we increased the weight on cell-type-specific peaks in the mouse cortex campaign, we rescored the earlier fits. When we added background regions to the score for K562 accessibility, we used rescored designs to start a new search. The controller stopped proposing designs when the search reached a budget limit or met a stopping criterion. We could also extend a search or stop it early, for example, if the proposals began to repeat earlier designs. Supplementary Table 6 lists the evaluation budgets, limits on concurrent jobs and recorded costs by stage, along with our decisions to stop or redirect searches. We summed CPU- and GPU-hours across parallel jobs and distinguished time allocated from time used where possible.

#### Search records and reuse

CAMEO links each fit to the model, the procedure used to train it, the data partitions and the evaluation criteria. For example, changing the loss gives a new training procedure for the same network. Repeating that procedure with a different random seed gives another fit. We used the parentage of each design, the agent’s prompts and responses and, where available, the record of our instructions to follow how a proposal arose and which results were available at the time.

To start a search from earlier work, EvoLoop ranks designs with available code by their best completed score in the original search. If the editable blocks match, the new evaluator can score the imported code directly. Otherwise the writer can adapt the code to the new task before evaluation. We distinguish reusing a design in this way from initializing a network with previously trained weights or using an earlier model’s predictions to train a new one.

### Comparing sequence predictors across seven assays

For each assay we used the data partitions from the original study or its accompanying data release (Supplementary Table 1). When the authors provided several cross-validation folds, we chose one split for the search. Within each assay we compared the proposed architectures and training procedures on the same validation sequences. In four assays we screened designs on a fixed subset of the training sequences to evaluate more proposals within the available budget. We selected 20 designs per assay on validation data. After training on the full training sets, we used the resulting networks as teachers in a second round of searches. Depending on the assay, we selected students by how well they reproduced the teachers’ predictions, how accurately they predicted the measurements or both (Supplementary Table 2). We calculated the coefficient of determination (*R*^2^) relative to the mean of the measurements in the validation or test set being scored.

#### Search progress

We followed the fits in order of completion within each main search (Fig. 2b–d). We counted repeat fits separately and included fits that ended under their own early stopping rules. We excluded the starting fit, attempts without scores and fits interrupted by the controller, even when a provisional score was available. To compare progress across assays, we measured the improvement in the score used to guide each search, from the starting model to the best model we found. For each search we recorded how many fits it took to reach 50%, 70% and 90% of this improvement (Fig. 2c), counting the first fit to reach or exceed each threshold. For STARR-seq, improvement corresponded to a decrease in mean squared error (MSE).

For Fig. 2d we compared each fit with a published predictor on the same validation data. This reference could differ from the model we used to start the search. We used the released weights or a refit on the full training set, even when we screened designs on a subset. We divided the completed fits into thirds, assigning any extra fits to the earlier groups, and calculated the fraction in each third that strictly outperformed the reference.

#### Selection and ancestry

We refitted the designs screened on subsets using all training sequences. For designs already trained on the full training set we retained the selected checkpoints, except for PRO-cap, where we extended training in separate refits. The completed fits supplied 19 teachers for K562 ATAC-seq, 18 for mouse cortex and 20 for each remaining assay (Fig. 2a). To assess how well the rankings held up after refitting, we calculated Spearman correlations between the ranks of the same designs before and after refitting. For students we compared ranks both within and across groups of similar inference speed. We used validation scores except for a retrospective comparison of the Gosai teachers using mean test correlation across cell types. For PARM and mouse cortex students, the use of sequence augmentation also changed at refitting (Supplementary Fig. 3).

We distinguished a design’s ancestry from its architecture. We assigned architectural families from the operations in the code, so two independent lineages could arrive at the same family. In five searches we identified the most common family among the final 20 designs and tracked the representation of lineages assigned to that family (Supplementary Fig. 5). To follow changes in the leading 20 designs, we ranked distinct model identifiers by their best validation score to date, starting when 20 designs had been scored (Supplementary Fig. 7). We traced each design to its recorded parent and any other model from which the agent borrowed features (Supplementary Fig. 8). For the STARR-seq architecture comparison we counted networks trained with different schedules only once (Supplementary Fig. 9). We classified a proposal without a parent as exploration, a revision within a lineage as exploitation and a recorded combination as crossover. We excluded initialization when counting moves.

#### Distillation

We averaged the predictions of the teachers with equal weights^47^. In most searches we trained students to predict both the ensemble mean and the variation across teachers, expressed as a variance, log variance or standard deviation^46,48^. We could store the teachers’ predictions for the original sequences and reuse them across epochs. When we augmented the training data with EvoAug^95^, we used the teachers to generate new targets for the altered sequences. We implemented translocation by moving bases from one end of a sequence to the other and inversion by reverse complementing a segment in place. The transformations and how often we applied them varied across assays. When we let the agent vary the augmentation, we report the starting procedure for the search. We generated targets in advance or evaluated teachers during training. With STEDD-W we updated the mean and sum of squared deviations one teacher prediction at a time using Welford’s algorithm^49,50^.

For K562 PRO-cap and ATAC-seq, each teacher predicted a profile and a total count. To compare the ensemble with measurements, we averaged the predicted probabilities at each position and the predicted log counts across teachers. For distillation we took the mean and sample standard deviation of the log probabilities at each position and of the log counts. We stored these four targets for the original sequences. For perturbed sequences the starting procedure estimated them from three randomly sampled teachers.

#### Accuracy and inference speed

We searched for students across a range of inference speeds^96^. We counted completed student fits across speed groups, including pilots and starting designs and excluding subsequent refits of the finalists (Supplementary Table 2). We generally fitted each design once per condition, so we could not separate differences between designs from variation across training seeds. We measured test accuracy by Pearson correlation with the experimental measurements, averaging across outputs within each assay. We report profile and count correlations separately in Fig. 2a. For PRO-cap we averaged these two correlations in Fig. 3b. For K562 ATAC-seq we averaged three correlations in Supplementary Fig. 15, one for profiles within peaks and two for log counts, across peaks alone and across peaks and background together.

Our timings included both orientations when models averaged predictions for a sequence and its reverse complement. We timed the PARM and mouse cortex ensembles directly. For the others we estimated the time per sequence by summing the individual prediction times, assuming the teachers ran in succession. We took the reciprocal to obtain sequences per second (Supplementary Table 3b).

A model lay on the observed Pareto front if no other model was at least as accurate and as fast and strictly better on one measure. To identify successive fronts on validation data we removed each front before calculating the next^97^. We constructed the fronts in Fig. 3b retrospectively from test correlations and measured or estimated inference speeds. The students on these fronts can differ from those selected on validation data (Supplementary Table 3a). For Supplementary Fig. 15 we counted full-data students that exceeded both the accuracy and throughput of the ensemble member with the highest test correlation. We also took the highest test correlation among students at least as fast as the reference and divided its gain over that reference by the ensemble’s gain. Both comparisons were retrospective. Supplementary Table 4 identifies the downstream measurements used in selection.

### Sequence data and training procedures

#### Fly enhancer activity (STARR-seq)

##### Data and training subset

We used the DeepSTARR measurements of developmental and housekeeping enhancer activity for 249-bp fragments in Drosophila S2 cells^34^ and retained the published split distributed with EvoAug^95^. The first half of chromosome arm 2R supplied the validation fragments and the second half the test fragments. For the search we sampled half of the 201,139 training fragments at random (seed 0), keeping both orientations together.

##### Architecture search

We started from a PyTorch implementation of DeepSTARR trained with Adam (learning rate 0.002, ε = 10*^−^*^7^, batch size 128) for up to 100 epochs, stopping after ten epochs without improvement. We allowed the agent to change the network and its training procedure, with a two-hour limit per fit on one RTX 2080 Ti. We ranked single networks by validation mean squared error, weighting the two promoters equally. We allocated 40% of proposals to new families, 30% to structural revisions, 5% to combinations of lineages and 25% to training settings.

##### Full-data refits

We first refitted the 20 validation leaders and the starting model with their original schedules to compare ranks at both training set sizes. After inspecting convergence, we extended training to at most 300 epochs with two warm-up epochs. We reduced the learning rate fivefold after five epochs without improvement and stopped after 15 epochs without improvement. For the eight designs with an initial learning rate of 0.008, we also repeated training at 0.004. For each of the 20 finalists we used the full-data fit with the lowest validation error to generate new student targets. We refitted the starting model for comparison only. For the AlphaGenome comparison, we evaluated the fine-tuned weights released by Murphy and colleagues^44^.

##### Student searches

Students predicted mean activity and log variance across teachers for each promoter. In the first search we sampled teachers to score altered fragments. We limited students to one million parameters and required them to make at least 15% as many predictions per second as DeepSTARR. After ten scored designs we removed the parameter limit for the second search, retained the speed requirement and let the agent change the loss, augmentation and training loop. We stopped the third round to revise the teacher ensemble. In the fourth round we ran three searches on half the training fragments and lowered the minimum throughput to 5% of DeepSTARR’s. All three started from a procedure developed in the second round (C203) that scored each altered fragment with all 20 teachers and stored the predictions for reuse. For half of each batch the starting procedure drew two distinct EvoAug transformations from deletion of up to 30 bp, insertion or translocation of up to 20 bp, randomization of 5% of positions, reverse complementation with probability 0.5 and addition of Gaussian noise (s.d. 0.3) to the encoded sequence.

To select students in this round, we correlated the predicted standard deviation with the standard deviation across teachers and separately with absolute activity error. We averaged each correlation over promoters and added to validation MSE twice any shortfall below 0.85 for the first correlation or 0.130 for the second. The latter threshold came from correlating ensemble spread with absolute error for the revised teachers. To vary the emphasis on speed, we added *w* log_2_ max(0.25*, v*_ref_*/v*), where *v*_ref_ and *v* are DeepSTARR and student throughputs and *w* was 0.005, 0.02 or 0.05. After excluding the starting student in each search, we selected 31 designs from the first two Pareto fronts for validation activity error and inference speed and retrained them on all fragments.

##### Calibration of prediction intervals

We split validation fragments at random into halves (seed 0). For each promoter we fitted four models of error variance on one half, using a constant, rescaled ensemble variance, an affine function of that variance or a log variance model incorporating predicted activity. On the other half we selected the model by Gaussian negative log likelihood and scaled intervals using quantiles of the absolute standardized residuals. We assessed empirical coverage on the test fragments (Supplementary Note 1).

#### Human enhancer activity (Gosai MPRA)

##### Data and chromosome split

For the Gosai MPRA^37^ we predicted the log_2_ RNA-to-DNA ratio from a 200-bp insert and flanking plasmid sequence. We followed the chromosome split used to train Malinois, reserving chromosomes 19, 21 and X for validation and chromosomes 7 and 13 for testing.

##### Architecture search and restart

We sampled 40% of the 668,946 training sequences without replacement (seed 0) and maximized mean validation *R*^2^ across K562, HepG2 and SK-N-SH. We specified five architectural families for the initial exploration. We allowed changes to the architecture, input processing, augmentation and optimization. We limited each fit to six hours or 200 epochs and stopped training after ten epochs without improvement.

When agents combined parallel networks within a candidate, we excluded these designs and their descendants. We restarted from MPRA-LegNet^41,42^ and its settings sweep with an automated check for single networks. We permitted separate outputs for each cell type and allowed a single network to score both orientations. In Fig. 2c,d we counted the five completed trials imported from the sweep of MPRA-LegNet training settings as alternatives to the starting fit.

##### Full-data refits

For the restart and the repeat with CAMEO, we selected the 20 designs with the highest validation *R*^2^ in each search. We refitted each once on all training sequences (seed 0). In the repeat, we averaged predictions over both orientations of each sequence and then across the 20 networks. We compared the finalists with the released Malinois model and with the starting MPRA-LegNet configuration refitted on all training sequences. We fine-tuned the AlphaGenome encoder^43^ without its transformer or decoder, using a new reporter head and 384-bp inputs including plasmid sequence.

##### Student searches

In the first student search we allowed up to 1,129,950 parameters and 1.05 times the inference time of MPRA-LegNet. We used its leading student (d1/C83) to start three searches allowing 1.5, 2.5 and 4 times the reference time. The first search started with a procedure that augmented half of each batch by drawing two distinct EvoAug transformations per example from the set used for STARR-seq, excluding Gaussian noise. We applied insertions, deletions, translocations and base replacements to the 200-bp insert. Reverse complementation applied to the insert and plasmid flanks together. We used stored predictions from the 20 original teachers on unperturbed fragments and sampled two or three teachers per batch for perturbed fragments.

We averaged two validation correlations per cell type, one for mean activity against measurements and the other for predicted standard deviation against teacher spread. We averaged these scores across cell types. We selected 20 students from successive Pareto fronts for validation score and speed. A previously scheduled fit of d1/C83 brought the total to 21. We compared 20 on accuracy and speed (Fig. 3b) and evaluated all 21 on variants and designed sequences. We used the rounded estimate of 210 sequences per second for the ensemble (Supplementary Table 3b).

##### Designed sequences and variants

For downstream comparisons we selected the teacher with the highest mean validation *R*^2^ (C290) and the student with the highest validation score across speed groups (t40/C28). We withheld the measurements on sequences designed with Malinois^37^ and on CAGI5 substitutions^98^ from training and selection. For the designed sequences we used the OL46 library assayed by Gosai and colleagues. We excluded controls and required finite activity estimates and standard errors in all three cell types. We correlated predictions and measurements across the 93,435 remaining designs separately for each cell type and averaged the three correlations. To assess specificity, we subtracted mean activity in the two other cell types from activity in the intended cell type. We correlated measured and predicted differences within each intended cell type and averaged the three correlations.

For the 28,120 single-base substitutions in the original test set we subtracted reference from alternate activity for both predictions and measurements and averaged correlations across cell types. For CAGI5 we centered a 200-bp window on each substitution, placed both alleles in the plasmid context and averaged the four within-element correlations of allelic effects with equal weights. Seven of the 5,056 variants overlapped Gosai training fragments. AlphaGenome pretraining included functional data at all four loci (Supplementary Note 2).

#### Paired binding sites (GRACE MPRA)

##### Data and reference model

We kept the training, validation and test assignments in the table released by Fan and colleagues for 30-bp inserts assayed in GM12878^36^. For a separate comparison we excluded test inserts whose 30-bp sequence also occurred in training or validation. We also compared the authors’ motif annotations across partitions (Supplementary Note 3). For evaluation we added the 10-bp adapter at each end and averaged predictions for the resulting 50-bp sequence and its reverse complement. We standardized the log_2_ RNA-to-DNA fold change using the training mean and standard deviation and restored the original scale before computing *R*^2^. We verified that our implementation reproduced the released checkpoint’s predictions, then refitted GRACE using the authors’ training procedure. We measured improvement in validation *R*^2^ relative to this refit (Fig. 2c). For comparison with the released model we rounded validation correlations to three decimal places to match the reported precision (*r* = 0.826, Fig. 2d).

##### Architecture search

We used guided mode for both the teacher and student searches. In the teacher search the agent could change the architecture, loss, optimizer, schedule and construction of training batches. The agent received neither test nor variant scores. After the initial trials in a lineage, the controller sampled parents for mutation uniformly from designs within 0.005 of the best validation *R*^2^ in that lineage. We trained each network from random weights on all training inserts for up to 300 epochs or three hours on one V100. At epoch 40 the controller requested a stop for new designs more than 0.005 below the median validation *R*^2^ of at least four earlier fits at that epoch. After 57 evaluations we increased the budget from 300 to 500 evaluations. The search ended when we reached the spending limit for agent calls. We counted 474 completed fits, excluding the refit and 29 fits stopped by the controller. We retained the 20 networks with the highest validation *R*^2^, counting scores identical to nine decimal places once. We reloaded each checkpoint and verified that its validation *R*^2^ agreed with the recorded value to within 0.003.

##### Training sequences for distillation

For distillation we generated 20 copies of each training insert (seed 20261203). We applied one or two EvoAug transformations^95^ with equal probability, sampling uniformly without replacement from substitution, insertion, deletion, inversion, translocation and reverse complementation. For substitutions we changed each base with probability 0.1, changing at least one base per insert. We inserted or deleted 1–5 bp, trimming the ends or adding random bases to restore the 30-bp length. We inverted segments of 4–15 bp and translocated 1–8 bp in either direction. All 20 teachers scored each original and altered insert. Students predicted the mean and population standard deviation of these scores. In each starting procedure we replaced an insert with a randomly chosen altered copy with probability 0.5. The agent could vary this probability. For a paired control we repeated each starting procedure using only the original inserts.

##### Student searches

We timed each student before training and required a throughput of 20,000–31,700, 31,700–50,400 or 50,400–80,000 sequences per second, depending on the search. In all three searches we selected students by *R*^2^ against measured validation activity. We checked the training loss in each of the 227 fits. Twenty-five used measured activity in the loss, including three proposed after we had restricted training to teacher predictions. For Supplementary Fig. 15 we included the 202 fits trained on teacher predictions alone. We stopped requesting new designs when validation performance plateaued across the three speed ranges and let the remaining fits finish.

##### Allelic effects

We tested predicted allelic effects on a separate B-cell assay^99^. Following Fan and colleagues^36^, we excluded variants with absolute log_2_ allelic skew of at least 0.1 and a false discovery rate of at least 0.05. We also required a single substitution at position 75 (zero-based), excluding six additional oligo pairs. We scored both alleles in a 50-bp window centered on the variant and correlated alternate minus reference predictions with measured allelic skew across 1,713 variants (Supplementary Note 3).

#### Human promoter activity (PARM)

##### Promoter folds and reference models

We used the promoter-level folds released with the PARM library (v2_MH4)^35^. The authors rotated the validation fold to train a five-model ensemble. For our search we fixed fold 0 for validation, trained on folds 1–4 and reserved the separate test fold for evaluation. Four members of the released five-fold PARM ensemble had trained on fold 0. We thus refitted PARM on folds 1–4 for validation comparisons and evaluated the released ensemble on the separate test fold. For comparison with AlphaGenome^43^, we centered fragments in a 640-bp window padded with Ns and fine-tuned the encoder with a new reporter head, omitting the transformer and decoder.

##### Architecture searches in K562

We started from a refit of PARM that took a 600-bp input with the fragment aligned to the left. The agent could change the placement of the fragment, use of adapters and strand information, network architecture and training settings. Both architecture searches maximized fragment-level validation *R*^2^ on log_2_ reads per million. Both used written guidance from an earlier MPRA search. From the first search we carried over our refit of PARM and five fits of the same architecture with different training settings. Figure 2b–d counts only the new fits in the second search. At one-quarter and one-half of the planned training duration, we stopped fits trailing the PARM validation curve by more than 0.05 in *R*^2^. Once three previous fits were available, we used the higher of the PARM curve and the median of earlier fits at the same point. After reviewing early stops we raised the time allowance per fit from four to 6.5 GPU-hours. We stopped the second search after 198 completed alternatives to reassign the GPUs to PRO-cap. Four refits with a revised learning-rate schedule scored lower on validation, so we retained the original checkpoints.

##### Student searches

After five pilot fits on the full training set, we screened students on a fixed random half of the training fragments in three bands spanning 0.080–0.234, 0.234–0.684 and 0.684–2 times the throughput of PARM. The starting procedure sampled three of the 20 stored teacher predictions each time a fragment appeared in a batch and used squared errors on the mean and log variance. We scored agreement with the teachers by averaging the validation correlations for the ensemble mean and standard deviation. Within each band we selected students on the Pareto front for agreement and throughput, taking seven from the slowest band, seven from the middle band and six from the fastest. When more designs qualified, we spaced our choices on a logarithmic speed scale.

##### Paired refits with and without EvoAug

To isolate the contribution of EvoAug^95^, we refitted each student on all training fragments with and without augmentation, keeping its architecture, training settings and teachers fixed. We generated four copies of each training fragment, drawing two distinct transformations uniformly per copy (seeds 20261116–20261119). We randomized bases with probability 0.05 per position, translocated or inserted up to 20 bp, deleted or inverted up to 30 bp, or reverse complemented the fragment. We limited fragment lengths to 50–600 bp and padded shorter sequences with Ns. All 20 teachers scored each copy. In the augmented fit we replaced each fragment with a randomly chosen copy with probability 0.5. We used the original fragments for validation and testing in both fits. We included both fits of all 20 designs in Supplementary Fig. 15. We also ran a new search on the full training set in each speed band. We carried over the findings and lessons from the corresponding screen without importing any designs. In the starting procedure, we replaced half of each batch with EvoAug copies and a further quarter with copies in which we rearranged motifs. Fig. 3b includes the 107 completed fits from these searches and the 40 paired refits.

##### Transfer to other cellular contexts

We kept the same fragments and fold assignments for HepG2, HEK293, HCT116, LNCaP, MCF7, U2OS and K562 after heat shock. We first applied the K562 ensemble without changing its weights. We then retrained the teachers from scratch on each dataset and distilled the resulting ensemble into students, keeping the architectures and training settings selected in K562. For each student we selected the checkpoint that best reproduced the new ensemble on validation fragments. To compare designs, we ranked them by validation *R*^2^ against measured activity. We compared the design selected in K562 with the one selected in each new condition, scoring both on the same held-out fragments after retraining in that condition.

##### Saturation mutagenesis

We withheld saturation-mutagenesis measurements from training and model selection. We scored the 232-bp inserts in both orientations and subtracted the wild-type prediction from the mutant prediction. We averaged barcode measurements over replicates and then over barcodes before taking the same difference. We calculated Pearson correlations separately for each of ten promoters and averaged them with equal weights (Supplementary Note 4).

#### Transcription initiation (K562 PRO-cap)

##### Data and reference model

We used fold 1 of the seven chromosome splits released with ProCapNet for K562 PRO-cap^39^. Chromosomes 2, 13 and 16 supplied the validation regions and chromosomes 1 and 4 the test regions. The training set comprised 22,501 initiation peaks and 59,699 accessible regions without detectable initiation. From 2,114 bp of sequence we predicted the distribution of 5*^′^* read ends jointly over both strands and the central 1,000 positions, and the logarithm of one plus their total count. The ProCapNet loss combined the negative log likelihood of the multinomial profile with 100 times the mean squared error of log counts. For the reference fit we used Adam at a learning rate of 0.0005 and batches of 32. In each epoch we drew one background region per seven peaks. We shifted inputs by up to 200 bp, reverse complemented them at random and excluded positions of low mappability from the profile loss.

##### Pilot and full-data architecture searches

The agent could change the architecture, loss and training procedure. We excluded ensembles and test-time averaging. We screened designs on half the training loci and refitted four lineages on all training loci to start the main search. We allocated 75% of proposals to new families and 25% to refinement in the first half of the search and reversed these proportions in the second half. We increased the allowance from 200 to 250 evaluations. Of 242 scored alternatives including the four refits, 234 had budgets of 25 epochs, five of 15 and three of 40. We selected checkpoints by averaging the mean within-peak profile Pearson correlation and the *R*^2^ of log counts across validation peaks. At one-quarter and one-half of the planned training duration we stopped fits if their best mean profile and count correlation trailed the reference by more than 0.06 and 0.03, respectively. At halfway we also stopped fits whose validation score fell more than 0.015 below the median halfway score of the five leading completed fits. Otherwise we stopped after ten epochs without improvement or at the planned limit.

##### Teacher and reference refits

We refitted the 20 leading designs for distillation for up to 100 epochs with one warm-up epoch followed by cosine decay to 1% of the initial learning rate. We selected checkpoints by the mean of the profile and count Pearson correlations (Supplementary Note 5). We refitted ProCapNet for 25 epochs for Fig. 2d. For Fig. 2a we refitted ProCapNet and Cherimoya^45^ for up to 100 epochs using Adam with a constant learning rate of 0.0005 for both networks.

##### Student searches

We trained the 18 pilot students using predictions from the 25-epoch checkpoints and the subsequent 132 students using predictions from the longer refits. In the second round we searched three speed bands spanning 1.53–2.44, 2.44–3.82 and 3.82–7.63 times the throughput of ProCapNet. In the starting procedure for these three bands we augmented half of each batch. We shifted each selected window by up to 500 bp and reverse complemented it with probability 0.5. We then drew two distinct EvoAug transformations per window, choosing among base randomization (probability 0.05 per base), insertion, deletion, inversion or translocation of up to 200 bp, and Gaussian noise (s.d. 0.2).

For each of the four targets we correlated the student’s predictions with the corresponding teacher estimates on validation peaks. For the mean and standard deviation of the log probabilities we computed each correlation jointly across positions and strands within a peak and averaged over peaks. For the mean and standard deviation of the log counts we computed the correlations across peaks. We ranked students within each speed band by the mean of the four correlations. In the second round, students in the fastest band reproduced the teachers more closely than those in the two slower bands. We used four lineages from the fastest band to restart the two slower searches without upper speed limits in the third round. We also opened a fourth band at 0.45–1.53 times ProCapNet throughput, starting from a refitted teacher (e221) with additional outputs for the standard deviations.

#### Chromatin accessibility (K562 and GM12878 ATAC-seq)

##### Data and chromosome split

For K562 (ENCSR868FGK) and GM12878 (ENCSR637XSC) we used fold 0 from the ChromBPNet release^40^. We trained the K562 reference model using the ChromBPNet pipeline. We reserved chromosomes 8 and 20 for validation and chromosomes 1, 3 and 6 for testing. From 2,114 bp we predicted the unstranded Tn5 insertion profile over the central 1,000 bp and the logarithm of one plus the total count.

##### Architecture searches in K562

We started with the CAPY Y-net, in which a shared encoder feeds a count predictor and a decoder for the insertion profile. We kept this arrangement fixed and allowed the agent to revise the components and training procedure. For the K562 search we sampled half the training peaks and half the GC-matched background windows once (seed 20261031), yielding 92,805 peaks and 92,746 background windows. The starting loss combined the negative log likelihood of the multinomial profile with squared error on log counts.

In the first search we scored validation peaks by averaging Pearson correlations for profiles within peaks and log counts across peaks. During the second search we replaced count correlation with *R*^2^. To penalize predictions of high accessibility in background regions, we added a third term, count *R*^2^ across peaks and background together. We rescored earlier designs in the second search and continued with the revised score. To start the third search we rescored designs from the first search and selected ten to include alongside the calibrated reference. After several fits diverged, we asked the agents using Muon to cap the learning rate at 0.015 and to warm up for at least three epochs. We selected checkpoints for the 178 new fits by the mean of the three terms. For the retrospective comparison we had saved checkpoints for 112 fits from the second search and 165 of the 178 new fits from the third (Supplementary Note 6). We also ran a separate search without the Y-net constraint and stopped it after 36 completed fits to free the GPUs for distillation.

##### Teacher refits and initial student searches

We refitted the 20 validation leaders from the third search on all K562 training regions. One fit diverged, leaving 19 teachers for distillation. In the first three student rounds we ranked students by the mean of the four correlations with the ensemble, as for PRO-cap. We used speed bands spanning 1.5–2.5, 2.5–4 and 4–8 times the throughput of the ChromBPNet trunk. We started the first round from scratch, the second from Y-nets in the third architecture search and the third from the original CAPY model trained on half the data. In the first round the starting procedure augmented a quarter of each batch by shifting windows up to 500 bp and reverse complementing them with probability 0.5. The loss penalized squared errors in the means and log variances. In later searches the agent could also use EvoAug and rearrange segments of the sequence.

##### Student selection by measured accessibility

In the fourth round of student searches we ranked students by how well they predicted measured accessibility. We gave the agents summary validation and test scores for the ensemble and the leading teacher. They had no access to the test regions. The starting loss weighted profile divergence by counts. We weighted each variance estimate in the Gamma likelihood by its degrees of freedom (18 for the original windows and two for altered windows). The agent could revise this loss. Five of the 15 selected procedures used measured accessibility on the original training windows in addition to teacher predictions.

We ranked students within three speed bands spanning 0.5–1.15, 1.15–4 and 4–16 times the throughput of the ChromBPNet trunk. We added 0.003 to the three-term accessibility score on validation data for each doubling of throughput above the minimum for the band. We also correlated the student’s estimates of the standard deviation across teachers with the observed standard deviations for profiles and log counts. If the mean of these two correlations fell below 0.79, we subtracted 0.1 from the score at that epoch. We excluded fits whose selected checkpoint still fell below 0.79. We carried 15 designs from the validation Pareto front forward to full-data training. We retained each student’s initialization and training procedure, removed the speed bonus and stopped after ten epochs without improvement (Supplementary Note 6). We converted H100 timings to the V100 scale using the measured ratio of speeds on the two devices (Supplementary Table 3b).

##### Transfer to GM12878 and evaluation on variants

We processed GM12878 ATAC-seq data (peaks ENCFF748UZH) with the same pipeline. We retrained the 19 teachers from scratch on all GM12878 training regions and distilled their predictions using the student designs selected in K562. We kept the K562 training settings at both stages. Fourteen of 15 students completed training. We reserved DART-Eval^84^ variants for evaluation. We averaged allelic log-count differences over both orientations and ranked variants by the absolute difference to calculate average precision for accessibility and DNase-sensitivity QTLs separately. We evaluated the correlation of signed effects only among significant variants after checking allele orientation.

#### Mouse cortex accessibility (CREsted)

##### Data and evaluation on two sets of peaks

We followed the chromosome split used in CREsted^38^ for both the full set of peaks and the subset specific to individual cell types. Chromosomes 8 and 10 supplied validation peaks and chromosomes 9 and 18 supplied test peaks. We predicted Tn5 insertion counts in the central 1,000 bp of each 2,114-bp input for 19 mouse motor cortex cell types. We averaged predictions over both orientations, clipped negative values to zero and transformed predicted and measured counts as log(1 + *x*). We calculated Pearson correlation across peaks for each cell type and averaged over types, separately on all peaks and on those meeting CREsted’s Gini criterion for specificity. We evaluated released DeepBICCN and DeepBICCN2 weights on the same cut sites. We compared the models on cell-type-specific test peaks (Fig. 2a and Supplementary Fig. 2).

##### Architecture search on all peak types

We searched separately over pretraining on all peak types and fine-tuning on specific peaks. After a pilot in which proposals continued to refine DeepBICCN2, we restarted from a minimal network. We chose representatives of five architectural families from the pilots to start the main search. The agent could change the architecture and pretraining procedure. We trained each network on the same 176,397 peaks (40% of training peaks, seed 0) for up to 100 epochs, stopping after ten epochs without improvement in the correlation across all validation peaks. For Fig. 2c we measured improvement over DeepBICCN2 trained on this 40% subset. For Fig. 2d we compared each fit with the released DeepBICCN2 model on all validation peaks. We ranked the 118 fits by their best validation correlation. We selected the top 20 after 117 fits, before the last fit (R126) took the lead.

##### Search for a fine-tuning procedure

To compare fine-tuning procedures, we started each fit from the same pretrained network (R125). In one control we trained on specific peaks alone. In the other we replaced a quarter of each batch with peaks drawn from the full set. In both cases we used measured counts as targets and selected checkpoints by the correlation on specific validation peaks. We then asked the agent to vary the fine-tuning procedure and evaluated 29 procedures in 40 fits. To account for any loss of accuracy on the broader set, we used a weighted mean of the correlations on specific peaks and on all peaks. After five fits we increased the relative weight on specific peaks from 2:1 to 4:1 and rescored the earlier fits. Of four procedures within 0.0001 of the highest score, we chose the one with the highest correlation across all peaks (R36).

##### Full-data refits with replay

We pretrained each of the 20 selected architectures on the full training set and fine-tuned it with R36 at a learning rate of 0.0001. For 64 specific peaks per batch we added a Pearson correlation loss for each cell type to CREsted’s cosine and squared log-count losses. For 32 peaks drawn from the broader set, the targets were the predictions of a frozen copy of that network before fine-tuning. We decreased the weight of this replay loss by 0.3 per epoch from 1 to a minimum of 0.1. Eighteen networks completed both stages. On two peaks for which one teacher gave nonfinite predictions we averaged the other 17 predictions.

##### Student searches and the enhancer screen

In a pilot, generating teacher predictions for augmented sequences took up most of each epoch. We thus restricted the search to the 40% subset with stored ensemble predictions and allowed students to use measured counts as well. We used the same 4:1 weighting of validation correlations to compare students within each of four speed bands. The bands spanned 0.416–1.232, 1.232–3.65, 3.65–10.8 and 10.8–32 times the throughput of DeepBICCN2 on the same device. To evaluate enhancer targeting, we ranked 171 enhancer vectors by each cell type’s share of predicted accessibility across all 19 types. We averaged the resulting average precisions over the 17 types with at least one annotated target. After scoring 174 students, including two fits stopped early, we required a mean average precision of at least 0.60 to advance a design. We chose the five highest-scoring eligible students in the first band. In each of the other bands we chose five at different speeds within 0.01 of the best validation score. We reserved EvoAug for the full-data refits.

##### Student refits with EvoAug

For each training peak we generated 20 copies with one to three distinct EvoAug transformations sampled uniformly without replacement (seeds 20261202 for pretraining and 20261203 for fine-tuning). We randomized bases with probability 0.05 per position, inserted or deleted 1–20 bp, translocated up to 200 bp in either direction or inverted 10–30 bp. We trimmed or added random bases at the right end to maintain the 2,114-bp input length. All 18 teachers scored the altered sequences. We retrained each student from scratch, drawing half of each batch from the augmented pool. For fine-tuning, each batch comprised 32 original and 32 altered cell-type-specific peaks and 32 peaks from the full set for replay, with the ensemble supplying the replay targets. We evaluated the refitted students on the same 171 enhancers used for selection (Supplementary Note 7).

#### Selection loss for predicting extreme regulatory activities

##### Sampling the K562 reporter library

We used the published folds of the K562 lentiMPRA^41^, assigning folds 2–9 to training, fold 1 to validation and fold 10 to testing. We used the 157,328 training fragments to define the 10th and 90th percentiles of the log_2_ RNA-to-DNA ratio. Of the 31,385 fragments outside these cutoffs, we retained 3,138 (10%), 628 (2%) or none. We filled each training set to 125,943 fragments by sampling from between the cutoffs. We used the same random ordering of extreme fragments (seed 1) and of intermediate fragments (seed 3) to draw the three samples and kept these samples fixed throughout the search. For the matched control we drew 125,943 fragments without replacement from the full training pool, irrespective of activity (seed 2). We applied the training cutoffs to the complete validation and test folds to identify the extremes in each.

##### One search across three sampling conditions

We fixed the architecture of MPRA-LegNet^41,42^ and gave the agent the cutoffs and the fraction of extreme fragments retained in each sample. The agent could change the loss, optimization, training loop and sequence augmentation. We started with squared error and trained for 20 epochs using AdamW with a one-cycle schedule, a peak learning rate of 0.01, weight decay of 0.1 and batches of 1,024. We randomly shifted fragments into the flanking plasmid sequence and randomly reverse complemented the inputs. Each evaluation comprised three fits. We trained MPRA-LegNet separately on each sample using the proposed procedure and the same seed. We measured MSE across the two validation tails at the final epoch. If whole-fold MSE exceeded the three-seed mean for the starting procedure in that condition, we added twice the excess. We returned the validation scores to the agent and minimized their mean across the three conditions. We set the noise margin for comparing proposals to 0.005, the rounded standard deviation of the starting score across three seeds. We recorded test scores separately for retrospective analysis. The 150 evaluations comprised 144 distinct procedures and six repeat evaluations (Supplementary Table 6).

##### Matched refits and loss ablations

We refitted the five validation finalists with the same three seeds (0, 1 and 2) under each sampling condition and on the random control. To isolate the effect of the sampling correction we replaced only the squared-error loss in the published procedure with the corrected loss from C9 (Supplementary Note 14, Pseudocode 14.1). We used a residual standard deviation *s* = 0.33 in log_2_ units. To estimate relative retention outside the cutoffs, we divided the odds of an extreme activity in the sample by the corresponding odds in the population (0.20/0.80) and bounded the ratio between 0.003 and 1. We then started from the 40-epoch procedure selected on validation data (C150). In separate fits we removed the sampling correction, gave all fragments equal weight or removed the penalty for disagreement between predictions for the two orientations of a fragment. We held all other settings fixed.

##### Transfer to fly enhancers

To test whether the correction generalized to other assays, we compared losses on the same training subsets without repeating the search. For each assay we used three matched seeds per model, a size-matched random control and a complete test fold. We kept the published DeepSTARR split^34^ and defined the tails for each of the two promoters using the full training set. We drew 35% of the training sequences at random and classified a sequence as extreme if its activity fell in either tail for either promoter. We retained 10%, 2% or none of the extreme sequences, keeping 46,477 sequences per sample and the full validation set. We trained MPRA-LegNet for 35 epochs with and without the correction, using the same EvoAug procedure^95^ in both fits. We independently applied each of six transformations with probability 0.3, inverting or deleting up to 30 bp, inserting or translocating up to 20 bp, randomizing bases with probability 0.05 per position or adding Gaussian noise (s.d. 0.3). We then shifted the input by up to 3 bp and reverse complemented it with probability 0.5. We applied the correction separately to each output, an approximation to the joint sampling rule, with *s* set to 0.627 times that output’s standard deviation in the full training set. For each promoter we measured final-epoch test MSE on its own tails and averaged the two MSEs.

##### Transfer to promoter activity and transcription initiation

For the K562 promoter MPRA^35^ and PRO-cap^39^ we started from the same folds as in the architecture searches. To assess the correction when highly active sequences were also missing from validation, we removed the upper decile of training activities and excluded validation examples above the training cutoff. For the controls we sampled the training and validation sets at random, matching the size of each depleted set. In both conditions we kept the full test set. We used a population tail fraction of 0.10 and set *s* to 0.6 times the standard deviation of the retained training labels. For PARM we compared the original Poisson loss with corrected squared error, so this comparison also changed the underlying loss. We selected the PARM checkpoint with the highest validation *R*^2^ over ten epochs.

For PRO-cap we defined the cutoff and scale using peaks and retained all training background regions. In ProCapNet, Cherimoya^45^ and the refitted teacher with the highest mean validation correlation (e260, C237) we estimated the correction from the original peak windows and applied it to the count loss on all examples, including shifted and background windows. We held the profile loss and the weight on the count loss fixed. We selected checkpoints by the mean of the profile and count correlations on validation peaks. On high-count test peaks we measured MSE, mean signed error and Pearson correlation of predicted and observed log counts.

#### Cell-state conditioning in Bolero

##### Data and cell states

We used the HumanBrainDev release of Bolero^63^, in which Liu and colleagues grouped 241,035 nuclei from the study by Wang et al.^67^ into 535 pseudobulks. We retained the authors’ fold-0 split of the 524,288-bp windows, with 39,803 for training, 695 for validation and 649 for testing. We drew 100 pseudobulks at random (seed 0) and used the same panel for all evaluations.

##### Search for conditioning mechanisms

We started each accessibility fit with the same pretrained Flashzoi network and the authors’ 30-dimensional embeddings of the cell states. Agents could change how state modulated sequence features and subsequently revise the loss, optimization and augmentation. We scored each design by correlating predicted and measured accessibility across states at each peak. We averaged Pearson correlations over the 60% of peaks with the greatest variation in measured accessibility. We evaluated each model twice, with and without the measured accessibility of the same sequence in a reference cell state as an additional input, and averaged the two scores. We required each of three additional scores to fall no more than 0.005 below its value for the calibrated Bolero reference. We used correlation across peaks and correlation across states on all peaks, each averaged over the two input conditions, and *R*^2^ across states with the reference track present.

##### Stopping and restarting fits

Every 20,000 training windows we scored 64 fixed validation windows to select checkpoints and decide whether to continue training. We initially stopped a fit after three checks without a gain of 0.005. For a fit trailing the leader, the controller could also recommend stopping after three successive declines or if the recent rate of improvement implied that catching up would take more than ten further checks. A reviewer could override this recommendation. We subsequently allowed five checks without a gain of 0.001 and extended the projection to 20 checks. We increased the budget from 150 to 180 evaluations and directed most of the additional proposals toward averaging over orientations, conditioning the attention layers and using different learning rates for the pretrained network and the adapters. We evaluated selected models on the full validation fold. After inspecting test scores we resumed eight of the 113 fits stopped early in the first search. Six finished. For a second search we returned to the original Bolero conditioning and switched the agent writing the code from Claude Opus 5.5 to Sonnet 5.5. We stopped this search to reassign the GPUs before any alternative converged for comparison.

##### Comparison with the original conditioning

We evaluated the released WholeHuman and Borzoi10M checkpoints and refitted Bolero on HumanBrainDev. For the longer refits and continuations we allowed ten checks without a gain of 0.001 and made no comparison with the leader. To compare conditioning mechanisms, we also trained Bolero with its original conditioning (C104), using a learning rate of 0.00015 for the adapters and one tenth as much for the pretrained network, a 2,000-step warm-up and exponential weight averaging. We used similar training procedures for two other designs. In C132 cell state specified rank-eight updates to the query, key, value and output projections in attention layers. In C131 it specified the weights on 12 spatial frequency bands for each of 16 groups of feature channels. We resumed C131 from its saved weights with a fresh optimizer and a 500-step warm-up. We had one fit per design.

##### Training for gene expression with and without replay

After inspecting test scores, we chose five accessibility models (C131, C132, C154, C134 and C150) for a separate comparison of training procedures for gene expression. We added a gene-position mask and a head predicting log(1 + *x*), where *x* is the pseudobulk count per million. We oriented 9,937 gene-centered training windows in the direction of transcription, shifted them by up to 3 bp and withheld the reference track in 20% of batches. We added 0.1 times the expression loss to the accessibility loss. We specified three training procedures for this comparison. We trained the network jointly on both tasks with and without replay. After observing a loss of accuracy on accessibility, we also tested a staged procedure with replay. For replay, one batch in three consisted of accessibility windows with targets supplied by a frozen copy of the model saved before expression training. We weighted replay by 1, 0.7 and 0.4 for the first three intervals between validation checks and by 0.1 thereafter. In the staged procedure we initially trained only the expression head and mask input. We stopped at the first check without a gain of 0.005 in expression correlation or after five checks and restored the best head weights. We then trained the shared parameters at one tenth of their original learning rates with a 500-step warm-up. We stopped the two joint training controls early. We compared all three procedures after equal numbers of joint updates, excluding head-only training. With replay, one third fewer of these updates used expression measurements (Supplementary Note 9).

##### Checkpoint selection and evaluation of expression

Every 20,000 training windows we evaluated 64 gene windows and 64 accessibility windows using a moving average of the trainable weights. We selected checkpoints by weighting expression twice as highly as accessibility with replay and by expression alone without replay. We averaged expression correlations across cell states over the most variable 60% of the 1,911 test genes, scoring predictions with and without the reference track separately as for accessibility. All five models completed staged training. For the ensemble we reloaded the unaveraged weights saved at each model’s best validation check. We used the original C131 fit and averaged the five models’ predictions in counts per million before applying the log transformation.

#### Predicting enhancer targets from chromatin measurements

##### Perturbation data and starting rule

We used the K562 perturbation data assembled for ENCODE-rE2G^29^ (471 regulated pairs of 10,356 tested). For each gene we considered candidate elements within 5 Mb of its transcription start site. In ABC^28^, we estimated activity from the geometric mean of normalized DNase and H3K27ac counts and contact from an average Hi-C map with distance scaling and a pseudocount. We used a power law in genomic distance for missing contacts (Fig. 5c).

##### Measurements available to the agent

We supplied DNase and ATAC-seq signals and six histone marks available in K562, GM12878, HCT116 and WTC11 (H3K27ac, H3K4me1, H3K4me3, H3K27me3, H3K36me3 and H3K9me3). We averaged each signal over the element itself and over 2-kb windows centered on the element and on the transcription start site. K562 also had measurements of H2A.Z, H3K4me2, H3K79me2, H3K9ac, H3K9me1 and H4K20me1, along with CAGE and PRO-cap. For tracks missing in other cell types, we asked the agent to specify how to score pairs in their absence.

For each pair we supplied genomic distance and contact estimates from distance alone, from the average Hi-C map and, where available, from the cell’s own map. For CTCF and RNA polymerase II ChIA-PET we used the largest read count for a loop linking the element and promoter, allowing 2.5 kb on either side of each anchor. We counted intervening elements, transcription start sites and CTCF loop anchors. For 1-kb bins strictly between the element and the transcription start site, we averaged the DNase signal and each of the six shared histone marks except H3K4me3. In the regression searches the agent could also use gene-body measurements, total and polyadenylated RNA abundance and indicators of gene expression.

##### Scoring the original searches

In the two regression searches and the first two searches for rules without fitted coefficients (Supplementary Figs. 24, 38 and 39), we used average precision on the 10,356 K562 pairs. We considered candidate elements for the genes tested in the screen. For each perturbed region and gene, we took the highest score among overlapping elements for that gene, assigning zero if none overlapped. To calculate average precision we weighted the precision at each distinct score threshold by the increase in recall.

##### Regression searches

For fitting, we labeled an element–gene pair positive if any overlapping perturbation significantly reduced expression of that gene. We withheld one chromosome at a time, fitted the regression on the others and pooled predictions for the withheld chromosomes. After 248 evaluations with Hi-C, we carried 20 designs into a search of 552 evaluations. We fitted each proposal twice. In one fit we masked all Hi-C measurements and the ABC scores derived from them, retaining genomic distance and ChIA-PET loops. We considered the mean average precision with and without Hi-C and the number of fitted parameters when selecting parents. For Supplementary Fig. 24 we refitted the eight-feature ENCODE-rE2G logistic regression without regularization on the same chromosome splits. We set missing values to zero and transformed each feature *x* to log(*|x|* + 0.01). For C452 we replaced nonfinite values with zero, standardized features on the training pairs for each fit and clipped new values to the training range. We maximized the summed Bernoulli log likelihood minus half the sum of squared coefficients, excluding the intercept from the penalty. We chose false-positive and false-negative rates from {0, 0.005, 0.02} and {0, 0.10, 0.20, 0.35}, respectively, by the same penalized likelihood. We removed one feature at a time from C452 and C526 and refitted the remaining coefficients on the same splits.

##### Rules without fitted coefficients

We allowed the agent to change the estimates of activity and contact and the normalization over genes and elements. We initially excluded gene-body signals, RNA abundance and expression flags. We restricted numerical constants to integers from 0 to 10, powers of ten, multiples of 500 bp up to 5 Mb, the fractions 1*/*4, 1*/*3, 1*/*2, 2*/*3 and 3*/*4, and numerical safeguards below 10*^−^*^5^. We averaged the scores with and without Hi-C to rank the rules. After 500 evaluations we started a further 100 evaluations from C437 and C468 to simplify the equations. For Supplementary Fig. 39 we varied one component of C28 at a time. In rule F we omitted the adjustment for promoter activity and varied the contact map or the weight assigned to nearby genes (Supplementary Note 8).

##### Follow-up searches

We started three searches from ABC, allowing the agent to use all available measurements, including gene expression flags. We retained the restrictions on the values of numerical constants and prohibited fitting coefficients to the perturbations. We initially placed no limit on the number of inputs or constants. We then allowed up to eight and finally six input columns, each time with at most four distinct constants other than 0, 1 and numerical safeguards. We obtained 626, 500 and 500 scores, respectively, including repeats. We used completion times to identify the first 75 evaluations in each search. We had inspected results on other screens and told the agent how well some earlier approaches transferred.

For the four rules in Fig. 5 we counted distinct input columns named in the code and occurrences of numerical constants other than 0, 1 and values below 10*^−^*^5^. The compact searches counted repeated constants once. None recurred in the two selected compact rules. Alternative measurements counted separately. The target promoter flag counted toward the limit only in the six-input search, where the selected rule did not use it (Supplementary Table 8c,d).

##### Scoring the follow-up searches and comparisons with published models

We adopted the evaluation of Pritchard et al.^68^ (Tables S4 and S5) for all three follow-up searches, Fig. 5 and Supplementary Tables 7 and 8. We matched pairs by cell type, genomic coordinates of the perturbation and target gene and verified the regulation labels. For our starting ABC model (C1), C28 and the three new rules, we summed the scores of all elements overlapping the perturbed region for the gene tested, assigning zero if none overlapped. For the published models we used the released pair-level predictions. To calculate the area under the precision–recall curve (AUPRC), we grouped tied scores, calculated precision and recall at each distinct threshold in descending order, omitted the lowest threshold and integrated by the trapezoid rule.

We considered the genes tested in each screen. We computed ranks and percentiles separately by chromosome for the K562 selection panel and across chromosomes within each additional screen. For C316 we used the ubiquitous expression annotation in the element–gene pair table. In Jurkat, where we lacked H3K27ac measurements, we used DNase at the element in place of H3K27ac for C28 and C387, as in C316. C1 and C608 used normalized DNase alone for the ABC activity estimate in Jurkat.

##### Selection in K562 and evaluation on additional screens

For each rule we calculated AUPRC on the same 10,356 equally weighted K562 pairs twice, first with all inputs and then with Hi-C measurements and the corresponding ABC scores masked. We selected the rule with the highest mean of these two K562 AUPRCs in each search (Supplementary Table 7a). Fig. 5a shows AUPRC with all available inputs. For Fig. 5b we pooled 2,460 pairs (72 regulated) from GM12878, HCT116, WTC11 and Jurkat, applying the released direct-effect weights to both regulated and unregulated pairs before calculating precision and recall. For Supplementary Table 8a we omitted each cell type in turn, retaining the predictions and weights of the remaining pairs.

For Fig. 5d,e and Supplementary Table 7b we calculated unweighted AUPRC within each cell type, including 1,918 additional K562 pairs (118 regulated). We excluded these additional K562 pairs from both the search score and the four-cell pool. We omitted each component of C316 in turn, including its contribution to the gene rank. To assess the contribution of Hi-C we substituted the distance estimate and retained the adjustment for intervening CTCF loop anchors.

To describe the range of rules with similar scores, we counted the candidates within 0.005 of the highest mean K562 AUPRC in each search, counting each identifier once. To compare the targets favored by C316 and C608, we grouped the K562 pairs by chromosome and the start and end coordinates of the perturbation. We ranked the genes tested for each region by their final scores with Hi-C and excluded regions with only one gene tested or a tie for first place under either rule.

##### Uncertainty in AUPRC

For Fig. 5a,b and Supplementary Table 8b,c we drew 10,000 bootstrap samples of tested pairs with replacement within three genomic distance ranges (below 20 kb, 20 to less than 100 kb and at least 100 kb). We kept the predictions and weights fixed and used the same resampled pairs for all predictors within a panel. We report the 2.5^th^ and 97.5th percentiles of the AUPRCs or of the paired differences calculated within each sample. These pointwise intervals condition on the rules and screens we evaluated.

#### Predicting chromatin contacts and domain boundaries

##### Hi-C maps and prediction target

We used ENCODE Hi-C data aligned to GRCh38 with a mapping quality of at least 30. We divided the SCALE-normalized contact matrix for each chromosome and library by the sum of its entries at separations of 20 kb to 2 Mb in 10-kb bins. For K562 we averaged the three rescaled matrices, requiring coverage in all three libraries. For each contact we predicted log(*r* + 0.05), where *r* is its ratio to the mean at that separation on the same chromosome. We chose the chromosome splits for this campaign. Across six searches we evaluated 3,917 designs and repeated 189 evaluations.

##### Chromatin measurements and sequence features

For the first five searches the agent could combine information at either end of a contact with measurements in the intervening bins and in windows around each end. We supplied 20 tracks per 10-kb bin. We took the mean signal for DNase, CTCF, RAD21, RNA polymerase II, H2A.Z, H3K27ac, H3K4me1, H3K4me3, H3K36me3, H3K79me2, H3K27me3, H3K9me3 and H4K20me1 and for RNA on each strand. We also supplied GC content, the maximum CTCF and RAD21 signals and two tracks giving the contribution of each motif orientation to the CTCF signal. We scanned both strands with JASPAR motif MA0139.1, retaining scores at least 80% of the way from the minimum to the maximum possible score. We weighted each site by the local CTCF signal times 2*^s−s^*^max^, where *s* is its score in bits and *s*_max_ is the maximum possible score. We divided the maximum CTCF signal in each bin between strands in proportion to their summed weights, or equally if both weights were zero. We mapped the quantiles of each measured track to its K562 distribution, preserving the strand fractions.

##### Scoring a contact map

On each chromosome we calculated a Pearson correlation between predicted and measured contacts separately at each separation. We averaged correlations within three ranges (20 to less than 100 kb, 100 to less than 500 kb and 500 kb to 2 Mb) and gave the three ranges equal weight. For each bin we measured insulation as the log of the mean observed-to-expected ratio for contacts crossing the bin with both ends within 150 kb. We required at least half of these contacts to be valid. We averaged the contact score and the Pearson correlation between insulation profiles, then averaged across chromosomes.

##### Search 1. Regression on K562 contacts

The agent proposed features and we fitted ridge regressions with up to 40 terms on K562 chromosomes 1–8 and 10–13 and selected designs on chromosomes 14–17. We reserved chromosomes 18–21 for evaluation of the regression models. For each fitting chromosome we sampled up to 50,000 contacts without replacement from each of the three distance ranges. We standardized the terms and used a ridge penalty of 10*^−^*^4^ on the MSE scale. For designs with adjustable constants, we optimized up to three constants on one third of a separate sample of approximately 400,000 fitting contacts. We made two passes of coordinate search over seven values per constant.

##### Searches 2 and 3. Rules for K562 contacts and differences between cell types

For searches 2–6 we used chromosomes 2, 4, 6, 8, 11 and 13 for development. In search 2 we asked the agent to write rules for combining chromatin measurements without fitting regression coefficients. We matched the mean and standard deviation of predicted log contacts at each separation to those measured on the K562 development chromosomes and scored the K562 map alone. Since a rule could predict shared boundaries without distinguishing between cell types, we used four rules from search 2 (C241, C135, C101 and C67) to start search 3. We gave equal weight to the K562 score and to the agreement between predicted and measured changes from K562 to GM12878. We scored the changes in log contacts and insulation as for a single map.

##### Searches 4 and 5. Cell-specific deviations and rule simplification

In search 4 we predicted how each of three maps (K562, GM12878 and IMR-90) differed from their mean. The agent could use the measurements for each cell type, their mean across the three cell types and the difference from this mean. We first correlated predicted and measured deviations averaged over the contacts crossing each 10-kb bin. We then correlated deviations for individual bin pairs at each distance after pooling 4 *×* 4 blocks to 40-kb resolution. We averaged the two correlations across chromosomes and cell lines. To start search 5 we added 0.2 times the deviation predicted by C475 from search 4 to the map predicted by C935 from search 2. We scaled the map term using the K562 distributions and the deviation term using the standard deviation of measured deviations at each separation in the three cell types. We counted operations, function calls, indexing, comparisons and constants in each proposal. We rewarded shorter equations if neither the map score nor the deviation score fell by more than 0.01 relative to the starting rule.

##### Search 6. Rules for loop extrusion

We fixed the dLEM loop-extrusion recursion^78^ and asked the agent to write rules for how genomic features specified left and right barriers, loading and compartment state. The agent could also set constants for unloading and for the strength and distance dependence of the compartment contribution. We also supplied ATAC-seq, strand-specific motif counts and strengths, CpG content, gene starts and gene-body coverage. We used the measured maps to score the predicted contacts and boundaries. We did not fit extrusion rates to each new map when applying the rule. For each of the three reference cell types we averaged insulation correlation, boundary recall, contact correlation at 40-kb resolution and 2(*p −* 0.5), where *p* is the fraction of cell-specific boundaries at which the rule predicted the correct direction of change relative to the other two cell types. We averaged across cell types. To assess the contribution of CTCF orientation, we divided the CTCF signal equally between directions without refitting. As a separate comparison, we fitted dLEM directly to each target map.

##### Evaluation in HepG2 and HCT116

To assess transfer to cell types outside the search objective, we used chromosomes 14–21 of HepG2 and HCT116. The brief for search 6 included aggregate scores for three models on data outside the development set. We inspected target-cell scores when choosing representatives and comparisons to report. For C.Origami^73^ and Epiphany^74^ we rescaled ENCODE tracks to each network’s input scale and used the released weights. To assess the effect of preprocessing, we also evaluated both networks on GM12878 and C.Origami on IMR-90 with our inputs and with those provided by the authors. We averaged Pearson correlations between insulation profiles across nonoverlapping 2-Mb windows with at least 100 evaluable bins. We called measured boundaries at insulation minima at least 100 kb apart with prominence of at least 0.1. On each chromosome we ranked predicted minima by prominence, retaining up to the number of measured boundaries with finite predictions. A prediction within 20 kb of a measured boundary counted toward recall. We averaged recall across chromosomes. To score whole maps we applied a 5 *×* 5-bin mean filter and combined distance-specific correlations using HiCRep weights.

##### Gains and losses of boundaries

We called a gain when no reference cell had a boundary within 50 kb of a measured target boundary. We called a loss at a K562 boundary if GM12878 and IMR-90 each had a boundary within 20 kb and the target had none within 50 kb. We scored a prediction as correct if insulation in the target fell below the mean prediction for the reference cells at a gain or rose above it at a loss (Supplementary Note 10). As a control we exchanged the HepG2 and HCT116 input tracks while keeping the rule and measured boundary positions fixed.

#### Comparing biophysical models of binding (DISCERN)

In DISCERN we specified how the physical process gave rise to the measurements^24,80^. In the footprinting assays, for example, we specified how the proteins bound to a molecule affected the probability of observing each pattern of marks. The agent proposed equations for the energies of the different binding configurations. In the nucleosome selections it proposed equations for the accessibility of a site. We used gradient-based methods to fit parameters in some of these searches. To identify measurements that could distinguish between models, we held the fitted parameters fixed and compared predictions across a set of experimental conditions chosen for each assay. For KLF we ranked these conditions by how well they separated the predicted footprints. For rTetR and nucleosomal DNA we compared the predicted time courses and binding preferences directly.

##### Activation-domain removal (rTetR–VP48)

###### Footprints and binding configurations

We scored individual enhancer footprints from 29 reporters assayed by Doughty et al.^32^. We used positions 240–630 on the reverse complement of the amplicon. For each reporter and sample we required at least 50 molecules with complete calls at the assayed GpCs and drew up to 150 without replacement (seed 20261129). We enumerated nonoverlapping configurations of factors bound to TetO sites and nucleosomes spanning 110–140 bp. Each equation assigned an energy to each configuration as a function of doxycycline dose, induction time and presence of VP48. We calculated the likelihood of the observed methylation pattern by summing over configurations with their Boltzmann probabilities and over three classes of enzyme access.

###### Enzyme calibration and data partitions

We estimated the methylation rate, nucleosome protection probability and enzyme accessibility by maximum likelihood using samples without doxycycline and six rTetR-only samples labeled for 3.25, 15 or 30 min. For our search we divided the published measurements by dose and induction time. Across both replicates we assigned 43 rTetR–VP48 samples to training and 14 at withheld doses and induction times to validation. We withheld measurements at 24 h with 16 or 250 ng/ml doxycycline and at 30 min or 8 h with 1,000 ng/ml. We withheld scores for two rTetR-only samples labeled for 7.5 min and for all inhibitor samples.

###### Search for binding energies

We asked the agent to propose energy functions and suggested competition for binding, remodeling dependent on the activation domain, delayed opening and alternative responses to dose as possible mechanisms. Holding the calibration fixed, we fitted up to 14 energy parameters and a factor dissociation rate separately for each replicate. Within a replicate we fitted one set of parameters across doses, induction times and sequence backgrounds. We ran L-BFGS-B for up to 150 iterations from each of two starting points, one proposed by the agent and one chosen at random. We averaged the validation negative log likelihood per molecule over the two replicate fits. The agent received this score and the predicted occupancies after VP48 removal. To retain alternatives as possible parents, we grouped equations by mechanism, number of parameters and predicted occupancy and kept the leading equation in each group. After 96 evaluations we asked the agent to devote about half the remaining proposals to mechanisms that differed in their predictions and half to simplifying the leading equations.

###### Model selection and predictions after VP48 removal

Before inspecting the deletion and inhibitor scores, we specified a procedure for forming a nominal 90% model confidence set^81^. We averaged per-molecule validation losses within each construct–sample pair and weighted pairs equally. At each step we standardized the difference between each model’s loss and the mean over the remaining models and applied a maximum-statistic elimination test with 2,000 bootstrap resamples of constructs (seed 0). We scored the reference separately. For each surviving equation we averaged predictions across replicates at 24 h and 1,000 ng/ml doxycycline. We grouped equations by the largest absolute change across five reporters (two, five or nine sites at 18-bp spacing and four or eight sites at 21-bp spacing) in the predicted mean number of bound factors or nucleosomes after VP48 removal. We classified changes below 0.001 per reporter as negligible, those of at least 0.05 as substantial and the rest as intermediate.

With parameters fixed, we selected the leader in each group by mean log likelihood per molecule on the deletion samples. On these same samples we obtained paired 95% intervals by resampling the 29 constructs 4,000 times (seed 20261206), keeping replicates together and group leaders fixed. We retained equations whose intervals against their leader included zero and compared them on transcription inhibitor samples. For the inhibitor samples we used the corresponding dose and induction time without introducing a parameter for drug treatment.

###### Occupancy estimates and replicate comparisons

For Fig. 6a we used the 26 reporters with at least one TetO site. Within each replicate we averaged the two rTetR–VP48 endpoint samples at 24 h and 1,000 ng/ml for each reporter and weighted reporters equally. We calculated the fractional decrease as one minus the ratio of mean occupancy without VP48 to that with VP48, separately for the published occupancy calls and for model predictions before conditioning on individual reads. We implemented simple competition by setting the nucleosome destabilization energy in the reference model (C1) to zero. For the two group leaders (C48 and C244) and the simple competition model we refitted factor binding and nucleosome energies on one deletion replicate and scored the other in both directions. We kept all other parameters at the values fitted to the fusion in the corresponding replicate.

###### Predictions across times and doses

For the proposed experiments we returned to the fits with VP48 present. We predicted factor and nucleosome occupancy with and without VP48 at ten induction times from 1 min to 48 h at 1,000 ng/ml doxycycline and at seven doses from 1 to 4,000 ng/ml after 24 h. For each replicate we compared the mean over the 26 TetO-positive reporters (Supplementary Note 13).

##### KLF binding and release during enhancer footprinting

###### Footprints and partition by motif spacing

We used single-molecule measurements from Schaepe et al.^31^ (BioProject PRJNA1197470) after 2, 3.5, 5, 7.5 and 15 min of labeling in each of two biological replicates. We scored an unmethylated GpC as protected. A protein could have blocked the enzyme, or the enzyme could have failed to label an accessible site. To test whether models fitted at one motif spacing could account for binding at another, we divided the published constructs by spacing. We fitted models on 16 enhancers spanning zero to seven KLF motifs on two sequence backgrounds, with sites 15 bp apart. We validated on six constructs with 25-bp spacing and assessed transfer on four with 40-bp spacing. Thirteen arrays with disrupted motifs served as controls. In the first two searches we compared models on nucleosome occupancy profiles. In the last two we compared the probabilities they assigned to individual footprints. The four searches yielded 406, 439, 185 and 189 scored evaluations, respectively (Supplementary Table 6).

###### Searches 1 and 2. Nucleosome occupancy

We fitted up to 12 energy parameters separately for each replicate and labeling time by Nelder–Mead optimization from four starting points. In search 1 we minimized mean squared error in nucleosome occupancy over 190 bases. We defined a tolerance for this error by adding half the mean squared difference between replicate profiles to the validation error of the destabilization model. In search 2 we weighted errors in 19 bins of 10 bp by the inverse covariance estimated from replicate differences across constructs, including the 40-bp arrays.

###### Search 3. Likelihood of individual footprints

We sampled up to 250 complete reads per construct and sample. We enumerated nucleosome positions and subsets of bound motifs. We allowed up to 12 energy parameters and fixed assay parameters for each replicate at the values estimated with the background model (C153). For each configuration we multiplied the probabilities of the observed GpC marks. We averaged the products over configurations with weights proportional to exp[*−E/*(*k*_B_*T*)], where *E* is the configuration energy. A separate mixture component assigned every site the protection probability of nucleosomal DNA. The model allowed KLF release during labeling and excluded rebinding. Within each replicate we fitted energies and release jointly across times using L-BFGS-B from two starting points with up to 150 iterations each. We ranked equations by mean validation negative log likelihood per molecule across replicates.

###### Dose comparison on a separate enhancer library

To compare the responses of the models to a change in KLF1 concentration, we used measurements after 2 min of labeling under KLF1 overexpression and in a GFP control on the 200 variable-flank enhancers in Table S2 of Schaepe et al.^31^. To account for the flanking sequences we fitted a ridge regression of log *K_D_* on the ten bases on either side of the motif using 6,614 single-site titrations. We adjusted each site’s energy by the predicted change in log *K_D_* relative to the constant flanks. We kept the GFP control at zero change in chemical potential and fitted the shift for overexpression in steps of 0.5 *k*_B_*T* from 0 to 2 *k*_B_*T*. In a separate analysis we excluded the 38 constructs flagged for binding by other factors and fitted the chemical potential in each sample using 17 equations from the third search on the remaining 162 constructs.

###### Search 4. Persistent protection

Based on the dose comparison, we allowed the fraction of persistently protected molecules to vary among constructs and fitted up to 13 parameters in addition to the release rate. To account for variation in labeling with the bases flanking a GpC, we fixed rate multipliers for 12 sequence contexts within each replicate. We refitted four equations from the third search to each replicate. Only one refit (C94) succeeded for the first replicate, so we used its multipliers. For the second, we averaged the multipliers from all four refits (C94, C83, C109 and C110). We set the multiplier to one for two unobserved contexts.

###### Selection within each release regime

We classified release as faster if both replicate rates were 0.15–0.60 min*^−^*^1^ and slower if both were below 0.10 min*^−^*^1^. Two equations met neither criterion. We scored each replicate’s validation reads at 25-bp spacing with parameters fitted to the other replicate. Within each group we screened models at a nominal 90% confidence level using 2,000 bootstrap resamples of the six validation constructs. We divided each model’s loss relative to the group mean by the bootstrap standard deviation of its own loss. Supplementary Note 12 examines the effect of using the standard deviation of the paired difference instead.

###### Transfer to 40-bp spacing

We had seen preliminary scores on subsamples of the 40-bp arrays. We excluded those scores from agent feedback and selection on the 25-bp arrays. We fixed the parameters and decision rules before scoring all 88,375 complete reads on the four 40-bp arrays, now using each replicate’s own fit. We retained equations whose pointwise 95% interval for the log-likelihood difference from their group leader included zero, using 4,000 paired bootstrap draws over 40 construct-by-sample units. We chose group leaders and calculated intervals on the same 40-bp data.

###### Ranking measurements by disagreement between models

With the parameters fitted to individual footprints held fixed, we ranked 324 candidate measurements. We varied motif arrangement and labeling time at endogenous KLF1 (260 conditions) and considered 64 dose perturbations at 7.5 min of labeling. We sought conditions that distinguished C131 from all eleven slower-release models. We scored each condition by its separation from the closest alternative,

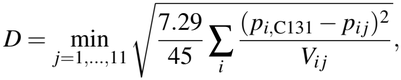

where *p_i j_* is the fraction of molecules that model *j* predicts will remain unmarked at GpC *i*, averaged over replicate fits. We summed the binomial sampling variance, the squared half-difference between replicate predictions for each of the two models and a residual variance estimated from training data (0.01334) to obtain *V_i j_*. We estimated sampling variance from mean protection across all twelve models. To account for correlated sites, we used the ratio of the estimated effective number of independent GpCs (7.29) to the mean number measured (45). We ranked conditions from largest to smallest *D* at depths of 250, 1,000 and 5,000 molecules and in the limit of negligible sampling variance.

For the highest-ranked dose change we extended labeling to 15 min in the calculation. We compared mean protection across all 43 GpCs on the seven-motif array at endogenous KLF1 and after increasing its chemical potential by 2 *k*_B_*T*, holding the persistently protected fraction fixed. For each slower-release model we also varied this fraction from zero to one at the higher dose, held protection within each state fixed and averaged the minimum predicted protection across replicates.

###### Estimating release from the labeling time course

To check the inferred release rates, we compared the predictions of all twelve equations with the time course of the unmarked fraction at 14 motif GpCs on each of the two seven-site training arrays. We required base quality of at least 20 and conversion of at least 85% outside GpC and CpG contexts. Within each replicate we refitted only the release rate by least squares across both arrays. We held initial state probabilities fixed and used the authors’ labeling rate of 0.55 min*^−^*^1^ on accessible CTCF flanks^31^. We repeated the dose comparison with the revised release rates (Supplementary Note 12).

##### Access to nucleosomal DNA (PIONEAR-seq)

###### Sequence libraries and read processing

We used PIONEAR-seq reads from Mariani et al.^30^ (GEO GSE293487). Each 147-bp template contained a variable 20-bp window. After removing the six-base prefix from read 1, we aligned the next 140 bases to the template. We chose the earliest window start that minimized mismatches outside the window, allowing at most three. We counted reads by window start and sequence. For CEBPB we used replicate 1, thinning large samples by binomial sampling to an expected 60,000 reads per selection and 30,000 per input library part.

###### Search for models of site accessibility

We fitted a 10-position matrix for CEBPB to four rounds of free-DNA selection on each of four templates. We held this matrix fixed and asked the agent to vary site accessibility in the model of round-4 nucleosome selection. We suggested mechanisms including unwrapping from the ends, rotational positioning and sliding of the nucleosome along the DNA. The agent could also propose other mechanisms. Its equation for log accessibility could use the site center, sequence, window position and template identity. We assigned each sequence *s* a weight

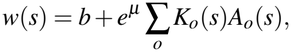

where *o* indexes motif positions and orientations, *K_o_*(*s*) is the relative affinity given by the matrix and *A_o_*(*s*) is the accessibility given by the proposed equation. We fitted the affinity offset µ, nonspecific background *b* and up to ten physical parameters. The probability of recovering a sequence was proportional to its input abundance times *w*(*s*)^ρ^, with selection strength ρ specific to each template. Multiplying all weights by the same factor leaves these probabilities unchanged. Of the two parameters µ and *b*, only the combination *e*^µ^ */b* was thus identifiable.

###### Selection across sequence backgrounds

To assess transfer across sequence backgrounds, we fitted each equation on two of the three templates (ALBN1, CX3CR1 and Widom 601). On the third template we recalibrated only ρ, using the reads being scored. We bounded the physical parameters by a logistic transformation and ran L-BFGS from two starting points for up to 150 iterations each, allowing up to 60 iterations to refit ρ. The log-likelihood gain per selected read relative to sampling in proportion to input abundance was

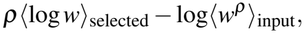

where we weighted each sequence by its read count in the indicated library. We rotated the templates and averaged the three scores. We compared sequence affinity alone, site exposure and flexible depth curves. In the site-exposure model we set log *A* = *−*α min(*d, d*_max_), where *d* is the distance to the nearer end and α and *d*_max_ are fitted parameters. We grouped equations by the mechanism specified by the agent. We retained the leader of each family if its mean score was within 0.004 nats per read of the overall best.

###### Transfer to NRCAM

We fitted all 80 scored equations on the three templates together and reported the 21 family representatives separately. On NRCAM we recalibrated only ρ using the same reads we scored. We excluded the NRCAM nucleosome selections from the search score. We had examined them in feasibility tests and told the agent after 31 evaluations that a positional control transferred poorly.

###### Transfer across transcription factors

For the comparison across transcription factors we pooled round-4 nucleosome selections for each factor and template. We fitted a 12-position matrix to the free-DNA selections for each factor and excluded KLF4 when its fit diverged. Leaving out one of the ten remaining factors at a time, we fitted shared accessibility parameters on the other nine across all four templates. For each factor and template we used up to 15,000 input and 15,000 selected reads, sampling with replacement above that limit with the same seeds across equations. For the omitted factor we held the accessibility parameters fixed and calibrated µ, *b* and the selection strengths on its nucleosome selections. We weighted factors equally and obtained paired 95% intervals for gains over site exposure from 10,000 bootstrap resamples of factors.

###### Predictions for hybrid templates

In a separate analysis after the search we fitted two bendability equations to the seven factors with nucleosome-specific enrichment, leaving out each in turn. We predicted cyclizability in 50-bp windows on both strands with DNAcycP, averaged over strands and standardized across the four templates. We constructed all twelve ordered hybrids by joining the first 74 bp of one template to the last 73 bp of another. We recomputed cyclizability across the junction using the original scaling. For each equation we used the median parameters across the seven fits to calculate the ratio of predicted access 25 bp from the left end to that 25 bp from the right end. We compared reciprocal hybrids to determine whether the preferred end followed the sequence when we exchanged the two halves (Supplementary Note 11).

## Code availability

The EvoLoop source code is available on GitHub (github.com/cameo-db/evoloop). Instructions for setting up and directing a search are available on Read the Docs (evoloop.readthedocs.io). Given the storage required, we do not distribute the weights of the thousands of neural networks we trained. On the CAMEO website (cameo-db.github.io), researchers can browse the searches we have deposited, compare models and download the code and training settings to retrain them.

## Data availability

We downloaded and processed all experimental datasets from publicly available sources. The Zenodo archive for all 14 modeling campaigns (10.5281/zenodo.25330029) contains the available code, manifests and results. For each campaign we describe the data sources, preprocessing, training and evaluation procedures. We identify which results can be checked from the deposited records and which require additional files or retraining.

## Acknowledgements

We thank Claude (Anthropic) for assistance throughout this work and the Anthropic AI for Science program for providing credits. We received no grant funding for personnel on this project. We anticipate, however, that maintaining and further developing EvoLoop and CAMEO will require such support.

## Author contributions

Peter K. Koo developed EvoLoop and CAMEO, processed the data and ran all 14 campaigns, with assistance from Claude throughout. He wrote the manuscript with assistance from Claude and ChatGPT. Kaeli Rizzo’s work on STEDD enabled us to distill ensembles by sampling a subset of the teachers during training. We based our ATAC-seq searches on the Y-net architecture that Yijie Kang and Masayuki Nagai have been developing. Alan Murphy and Masayuki Nagai helped develop continual learning methods for sequence models. Drawing on their work, we directed the agents to explore replay in the CREsted campaign and adapted this approach in the Bolero campaign to retain accuracy on the original task during fine-tuning. Yue Wu shared insights from early experiments with cell-state conditioning and helped us explore different ways of incorporating cell state into a pretrained network. Pablo Mantilla Puccetti, Trevor Christensen, Da-wei Lin, Seongjun Yang and Yash Mundewadi ran agentic searches in their own research. Our discussions of what worked well and where their searches fell short helped us develop EvoLoop. Alan Murphy, Anirban Sarkar, Alex Kiedrowski, Evan Yang and Alvaro Bustos Gutierrez tested EvoLoop. Chandana Rajesh and Ziqi (Amber) Tang implemented our lab’s first agentic search loop, combining a genetic algorithm with a large language model to evolve computer programs in our earlier work on LLMGEN. Discussions with all members of the Koo Lab helped shape the questions we pursued and how we interpreted the results.

## Koo Lab members

Kaeli Rizzo^1^, Yijie Kang^1^, Masayuki Nagai^1^, Alan Murphy^1^, Pablo Mantilla Puccetti^1^, Trevor Christensen^1^, Da-wei Lin^1^, Yue Wu^1^, Seongjun Yang^1^, Anirban Sarkar^1^, Yash Mundewadi^1^, Alex Kiedrowski^1^, Evan Yang^1^, Alvaro Bustos Gutierrez^2^, Chandana Rajesh^3^ and Ziqi (Amber) Tang^4^

^1^ *Simons Center for Quantitative Biology, Cold Spring Harbor Laboratory, Cold Spring Harbor, NY 11724, USA*

^2^ *Technical University of Denmark, Copenhagen, DK*

^3^ *InstaDeep, London, UK*

^4^ *Bios Life, Addison, TX, USA*

