## Supplemental Information for "Automating model development for scientific investigation"




| **A Supplementary tables** | | **Page** |
|---|---|---|
| Tables 1–2 | Sequence data, training targets and model selection | 2–3 |
| Table 3 | Accuracy, prediction speed and timing protocols | 4 |
| Tables 4–5 | Transfer to new data and applications | 5–6 |
| Table 6 | Search budgets and investigator decisions | 7 |
| Tables 7–8 | Enhancer–gene prediction across cell types | 10–13 |
| Table 9 | Chromatin boundary prediction | 14 |
| Table 10 | Removing the activation domain of a transcription factor | 15 |
| Tables 11–13 | KLF residence times and models of protection | 16–18 |
| Table 14 | Nucleosome accessibility across transcription factors | 19 |

| **B Supplementary figures** | | **Page** |
|---|---|---|
| Figure 1 | The EvoLoop search cycle | 20 |
| Figures 2–5 | Test performance, model selection and search progress | 21–24 |
| Figures 6–9 | Architectures, lineages and parent models | 25–28 |
| Figures 10–12 | Scoring accessibility and transfer to new cell types | 29–31 |
| Figures 13–15 | Student searches, distillation and prediction speed | 32–34 |
| Figures 16–18 | Promoter activity, variant effects and enhancer targeting | 35–37 |
| Figures 19–23 | Focused searches over training and cell-state conditioning | 38–42 |
| Figures 24–26 | Enhancer targets, chromatin contacts and boundaries | 43–45 |
| Figures 27–32 | KLF residence times and nucleosome accessibility | 46–51 |
| Figures 33–48 | Additional figures within the supplementary notes | 54–102 |

| **C Supplementary notes** | | **Page** |
|---|---|---|
| Note 1 | STARR-seq campaign | 52 |
| Note 2 | Gosai MPRA campaign | 55 |
| Note 3 | GRACE MPRA campaign | 57 |
| Note 4 | PARM campaign | 59 |
| Note 5 | PRO-cap campaign | 62 |
| Note 6 | K562 ATAC-seq campaign | 65 |
| Note 7 | CREsted campaign | 69 |
| Note 8 | Enhancer–gene mapping campaign | 72 |
| Note 9 | Bolero campaign | 77 |
| Note 10 | Hi-C campaign | 80 |
| Note 11 | PIONEAR-seq campaign | 84 |
| Note 12 | KLF1 campaign | 88 |
| Note 13 | rTetR–VP48 campaign | 96 |
| Note 14 | Selection loss campaign | 100 |
| **Supplementary references** | | **105** |

### Supplementary Table 1.

#### Training data, finalists and test measurements for the seven sequence prediction tasks.

| Assay and system | Input sequence and prediction target | Training and validation data | Training fraction | Finalists | Test data and correlations in Fig. 2a |
| --- | --- | --- | --- | --- | --- |
| **STARR-seq**<br>Drosophila S2 cells | 249 bp. $Log_2$ enrichment for developmental and housekeeping core promoters. | 201,139 training fragments in two orientations and 40,570 validation sequences. | 50% | 20 | 41,186 test sequences. Mean activity correlation across the two core promoters. |
| **Gosai MPRA**<br>Three human cell lines | 200-bp insert in a 400-bp plasmid context. $Log_2$ RNA/DNA. | 668,946 training rows. Chromosomes 19, 21 and X for validation. | 40% | 20 | 66,712 rows on chromosomes 7 and 13. Mean activity correlation across the three cell types. |
| **GRACE**<br>Paired-motif reporter, GM12878 | 30-bp element with two 10-bp adapters. Normalized $log_2$ RNA/DNA. | 49,310 training and 3,630 validation rows from the reporter library. | 100% | 20 | 3,993 test rows. Activity correlation. We also checked for exact sequence overlap. |
| **PARM**<br>Promoter MPRA, K562 | 93–600-bp promoter fragments in a 600-bp window. $Log_2$ reads per million. | Folds 1–4 for training and fold 0 for validation. | 100% | 20 | 771,323 fragments in the released promoter-level test fold. Fragment activity correlation. |
| **PRO-cap**<br>K562 | 2,114 bp. Strand-specific initiation profile and total counts in the central 1,000 bp. | 22,501 training peaks and 59,699 accessible negatives. Chromosomes 2, 13 and 16 for validation. | 100% | 20 | 4,334 peaks on chromosomes 1 and 4. Profile and log-count correlations. |
| **ATAC-seq**<br>K562 | 2,114 bp. Unstranded insertion profile and total counts in the central 1,000 bp. | ChromBPNet fold 0. Chromosomes 8 and 20 for validation. | 50% | 19 | Peaks and GC-matched non-peaks on chromosomes 1, 3 and 6. Profile correlation in peaks and log-count correlation across peaks and background. |
| **ATAC-seq**<br>Mouse cortex | 2,114 bp. Cut-site counts in the central 1,000 bp for 19 cell types. | 440,993 training peaks. Chromosomes 8 and 10 for validation. | 40% | 18 | 49,936 peaks on chromosomes 9 and 18. Mean correlation across 19 cell types on the 8,198 specific peaks. |

To evaluate more designs, we screened some models on a fraction of the training sequences. Partition sizes refer to the released data before subsampling. The training fraction gives the share of the training set used during the search. We fitted all finalists on the full training set and used them as teachers. For STARR-seq, both core promoters were assayed with the same fragments. For mouse cortex, we used a Gini-based filter to identify peaks with activity concentrated in a subset of cell types. In Fig. 2a, we calculated Pearson’s $r$ between predictions and measurements on the test set. Where we report a mean, we calculated the correlation separately for each output before averaging. In Fig. 2b–d, we tracked progress using each campaign’s validation scores. For all six assays in Fig. 3b, we averaged test correlations across outputs. The STARR-seq measurements [S1] were distributed with EvoAug (Zenodo 7265991) [S2]. The other reporter datasets are available from Zenodo 10698014 (Gosai) [S3], the GRACE GM12878 release [S4] and PARM v2_MH4 (GSE301246) [S5]. The K562 PRO-cap data came from ENCSR261KBX [S6] and the K562 ATAC-seq data from ENCSR868FGK [S7]. The mouse cortex benchmark in CREsted [S8] uses the accessibility measurements of Zemke and colleagues [S9].

### Supplementary Table 2.

#### Training targets and selection criteria for sequence models.

The teacher score selected an architecture and training procedure on validation data. The student could receive training targets for ensemble agreement while being selected for a different quantity. The targets and scores below identify the reported stages. Figures 2a and 3b use correlation with experimental test measurements for comparison across tasks.

| Task | Teacher selection | Student targets | Student selection within speed constraints |
| --- | --- | --- | --- |
| Fly enhancers | Minimize mean squared error in activity across two core promoters. | Mean activity and spread of teacher predictions. | Composite validation loss including activity, spread and slowdown. |
| Gosai reporters | Maximize mean activity $R^2$ across three cell types. | Activity and ensemble spread by cell type. | Average correlation with measured activity and correlation with ensemble standard deviation. |
| GRACE | Maximize $R^2$ for reporter activity. | Ensemble mean and standard deviation. Separate analyses identify fits that also used measured labels. | Measured validation activity $R^2$ in each speed band. |
| Human promoters | Maximize $R^2$ for fragment activity. | Ensemble mean and variance, estimated from three teachers per fragment in the starting recipe. | Mean of correlations with ensemble mean and standard deviation. |
| Mouse cortex | Mean validation accessibility correlation over cell types. | Cached accessibility and log-scale moments. Predicting log variance was optional. | Weighted validation accessibility. The separate enhancer screen informed advancement to full-data refits. |
| K562 accessibility | Profile correlation and log-count $R^2$, with background added in the revised score. | Mean and standard deviation of log profile probabilities and log counts. Five of 15 students also used measured signal. | Initially agreement with ensemble moments. Final bands used measured accessibility, speed and a minimum spread fidelity. |
| K562 initiation | Profile correlation and log-count $R^2$. | Mean and standard deviation of log positional probabilities and log counts. | Mean of the four validation correlations with these ensemble targets. |

#### Number of fits in the initial and student searches

| Search | STARR-seq | Gosai | GRACE | PARM | Mouse cortex | K562 ATAC-seq | K562 PRO-cap |
| --- | ---: | ---: | ---: | ---: | ---: | ---: | ---: |
| Initial | 166 | 241 | 474 | 198 | 118 | 178 | 242 |
| Student | 322 | 159 | 227 | 253 | 187 | 103 | 150 |

The first row counts the alternatives in the main searches in Fig. 2b–d, excluding the starting reference. The second counts completed student fits across speed groups, including starting models, pilots and earlier rounds through the searches reported here. We counted repeated fits separately and excluded fits stopped by the controller and subsequent refits of selected designs. For STARR-seq we included rounds 1–4. For PARM we included the pilot and searches on half and all of the training data. For mouse cortex we counted the architecture search in the first row and included the recovered student fit in the second. Training time per fit varied across searches. For example, the four Gosai student searches together used 772 GPU-hours compared with 539 for the main initial search. For GRACE the corresponding training times were 37.7 and 61.5 V100-hours. These comparisons exclude the separate cost of generating teacher predictions. See Supplementary Table 6 for the scope of the resource estimates.

### Supplementary Table 3.

#### Accuracy and inference speed of teachers, ensembles and students.

##### a, Predictions on the original assays

| | Test Pearson's $r$ | | | Inference speed | |
|---|---|---|---|---|---|
| Assay | Teachers | Ensemble | Student | Student / ensemble | Speedup |
| STARR-seq | 0.768–0.777 | 0.787 (20) | w005/C3, 0.784 | 16,703 / 152 | 110× |
| Gosai MPRA (original) | 0.897–0.901 | 0.907 (20) | t40/C28, 0.902 | 5,667 / ≈210 | ≈ 27× |
| Gosai MPRA (repeat) | 0.909–0.911 | 0.915 (20) | – | – | – |
| GRACE | 0.808–0.821 | 0.825 (20) | fast/C69, 0.824 | 65,077 / 1,687 | 39× |
| PARM | 0.869–0.874 | 0.881 (20) | A_e26, 0.880 | 3,623 / 255 | 14.2× |
| K562 PRO-cap | 0.681–0.693 | 0.708 (20) | band 0/e24, 0.701 | 215 / 15 | 14.3× |
| K562 ATAC-seq | 0.823–0.827 | 0.831 (19) | S-C13, 0.829 | 309 / 27 | 11.5× |
| Mouse cortex | 0.787–0.795 | 0.810 (18) | E1 R23, 0.806 | 291 / 35 | 8.3× |

We give the range of teacher correlations and the number of teachers in parentheses. In all seven assays the student shown outperformed every teacher in its ensemble. For Gosai we distilled only the original ensemble. Its student exceeded the best teacher by 0.001. We selected students on validation data for STARR-seq, Gosai (across all four speed groups), GRACE, PARM and mouse cortex. The PRO-cap student, initialized from teacher e221, led its speed group in validation agreement with the ensemble. For K562 ATAC-seq we show one member of the validation-selected cohort retrained on all data. These choices can differ from the students with the highest test correlations in Fig. 3b. For reporter assays we averaged activity correlations across outputs. PRO-cap averages profile and log-count correlations. K562 ATAC-seq averages correlations for peak profiles, peak counts and counts across peaks and background. For mouse cortex we averaged correlations at specific peaks across 19 cell types. We calculated speedups from unrounded sequences per second.

##### b, How we timed predictions within each assay

| Campaign | Batch | Device or reference | Scoring conditions |
|---|---|---|---|
| STARR-seq | 1,024 | Interleaved DeepSTARR network | Search-time ratios scaled by the reference median, 139,549 sequences/s. Final speeds include the model's scoring path. |
| Gosai (original) | 1,024 | RTX A4000 | Model-specific crops, bfloat16, same-device reference. All 21 refitted students used 240 bp. Two (d1/C31 and t25/C31) used one orientation. |
| GRACE | 2,048 | V100 | 50-bp inputs, both strands, model precision, best of three passes after one warm-up batch. |
| PARM | 1,024 | V100 | Model-specific test-time views, cuDNN autotuning and half precision. We scaled speeds relative to PARM on a common V100 for 40 paired refits and 107 further fits. Panel a gives the speed measured directly for A_e26. |
| PRO-cap | 64 | V100, ProCapNet | One pass per locus. Ratios to the interleaved reference are scaled by 416.08 sequences/s. |
| K562 ATAC-seq | 256 | V100-scale ChromBPNet trunk | Timing includes both orientations for student S-C13. For searches timed on H100, we used the campaign's measured conversion factor. |
| Mouse cortex | 1,024 | Common V100 for finalists | Both strands on a fixed, resident validation batch. Finalists and teachers timed on V100. Teacher R130 used full precision and the others used half precision. |

Prediction speed depends on how we group sequences for evaluation and whether we average predictions for a sequence and its reverse complement. Batch denotes sequences per inference batch. For PARM and mouse cortex, we timed the assembled teacher ensemble directly. For STARR-seq, GRACE, PRO-cap and K562 ATAC-seq, we summed the measured time per sequence for each teacher and took the reciprocal to estimate serial ensemble throughput. The Gosai source-assay comparison used the reported estimate of approximately 210 sequences/s. Cortex speed bands used the GPU assigned to each search, including H100 for the slowest band. Finalists were timed on a common V100. Throughput comparisons are within campaign.

### Supplementary Table 4.

#### How target measurements entered the transfer and application tests.

| Comparison | What carried over | Use of target measurements |
| --- | --- | --- |
| Activity of promoter fragments in another cell line | Fitted K562 weights, predictions and test fragments | Target measurements scored the existing predictions. |
| Promoter or accessibility model fitted to a new condition | Architectures and training recipes selected in K562 | We fitted teachers on target measurements and used target validation scores to select checkpoints. Students learned from the refitted ensemble. |
| Allelic effects in reporter assays or accessibility QTLs | Predictor selected using sequence activity or accessibility | We evaluated signed allelic differences against measured effects. We also used the absolute differences to distinguish significant accessibility QTLs from controls. |
| Target specificity of OL46 reporter designs | Three-cell-type reporter models | For each design, we compared predicted and measured activity in the intended cell type minus mean activity in the other two. |
| Enhancer specificity in mouse cortex | Accessibility models from the student searches | Scores on the 171 assayed enhancers informed which students advanced. Subsequent scores on these enhancers include that selection. |
| Selection loss across assays | Loss with a prespecified scale rule for each assay. Three matched seeds. | Drosophila used the final epoch for the paired loss comparison. PARM and PRO-cap used target validation sets with the training sampling rule to select checkpoints. All test sets retained the full activity range. |

For the K562 accessibility architectures refitted in GM12878, accessibility measurements supplied the training targets. Lymphoblastoid variant measurements were reserved for evaluation.

### Supplementary Table 5.

#### Gosai models on reporter sequences, variants and designed sequences.

We ranked the 20 teachers from the original search by mean validation $R^2$ for reporter activity. We ranked all 21 student finalists across the four speed groups by how well they predicted both measured activity and the spread of teacher predictions on validation data. We used the leading student and teacher for every comparison below. All entries except throughput are Pearson correlations between predictions and measurements.

##### a Reporter activity, effects of substitutions and cell-type specificity

| | Original library | Variant effects | | Designed sequences | |
| --- | --- | --- | --- | --- | --- |
| **Model** | **Activity** | **Gosai** | **CAGI5** | **Activity** | **Specificity** |
| Student t40/C28 | .902 | .412 | .688 | .900 | .786 |
| Teacher C290 | .901 | .408 | .680 | .897 | .777 |
| 20-teacher ensemble | .907 | .419 | .692 | .908 | .808 |
| Fine-tuned AlphaGenome | .904 | .416 | .716 | .909 | .803 |
| Malinois | .868 | .369 | .616 | .848 | .587 |
| MPRA-LegNet | .875 | .372 | .598 | .834 | .614 |

We evaluated activity on the held-out chromosomes of the original Gosai library and, separately, on 93,435 designed oligos from the OL46 library [S3]. For Gosai variant effects, we compared the two alleles in all 28,120 matched pairs on the held-out chromosomes, irrespective of the magnitude of the measured effect. For each of these comparisons we calculated a correlation in each cell line and averaged over K562, HepG2 and SK-N-SH. For specificity we subtracted the mean activity in the other two cell types from activity in the intended cell type. We calculated a correlation within each group of designs with the same intended cell type and averaged the three correlations. Panel b gives the four correlations averaged for CAGI5.

##### b Effects of 5,056 single-base substitutions in four CAGI5 regulatory elements

| Model | PKLR | LDLR | F9 | SORT1 | Mean $r$ | Seq/s |
| --- | --- | --- | --- | --- | --- | --- |
| Student t40/C28 | .793 | .585 | .719 | .656 | .688 | 5,670 |
| Teacher C290 | .797 | .530 | .722 | .672 | .680 | 3,690 |
| 20-teacher ensemble | .805 | .572 | .719 | .674 | .692 | 213 |
| Fine-tuned AlphaGenome | .831 | .678 | .702 | .656 | .716 | 1,290 |
| Malinois | .747 | .546 | .674 | .497 | .616 | 19,600 |
| MPRA-LegNet | .625 | .604 | .660 | .503 | .598 | 17,970 |

Comparing substitutions within each element avoids crediting a model for differences in average activity between elements. Each element contributes equally to the mean. We measured throughput on an RTX A4000 and estimated serial ensemble throughput by summing the per-sequence inference times of its 20 members and taking the reciprocal (Supplementary Note 2, Gosai MPRA campaign).

### Supplementary Table 6.

#### Search resources and investigator decisions. Reporter assays.

Budgets may include interrupted or unsuccessful fits and imported scores. Parallel jobs are limits on simultaneous fits. We give budgets and limits per search and hours and agent costs per group. We calculated medians across rows from the estimated agent costs recorded by the controller, excluding CPU and GPU costs. Headings give the default language model. NR indicates an unavailable record.

| Search stage | Evaluation budget | Completed fits | Parallel jobs | GPU-hours | Agent (US$) | Decisions and scope |
| --- | --- | --- | --- | --- | --- | --- |
| **Fly enhancer activity (STARR-seq). RTX 2080 Ti** | | | | | | **Claude Opus 5.5** |
| Architecture | 200 | 167 | 5 to 8 | 223.0 | 62.68 | Includes the reference. Of 208 records, 34 were invalid, five interrupted and two queued. |
| Students, round 1 | 200 | 10 | 8 | 19.6 | 4.28 | Limited models to one million parameters. |
| Students, round 2 | 200 | 192 | 7 | 337.6 | 128.33 | Removed the parameter limit and retained the speed requirement. |
| Students, round 3 | 200, then 70 each | 34 | 7, then 2, 3, 2 | 84.9 | 22.21 | Interrupted this round to refit the teachers for longer. |
| Students, round 4 | 30 each | 27, 30, 29 | 3, 4, 3 | 245.3 | 45.69 | Used the revised teachers and three weights on inference speed. |
| **Human enhancer activity (Gosai MPRA). GPU model unrecorded** | | | | | | **Claude Opus 5.5** |
| Initial architecture search | NR | 128 | NR | 169.9 | 61.80 | Five additional early stops had scores. Excluded ensembles and their descendants. |
| Single-network restart | 300 | 242 | 5 | 538.9 | 147.76 | Of 318 records, 55 stopped early with scores. Six of seven imports had scores. |
| First student search | 300 | 65 | 6 | 282.7 | 37.80 | Allowed 1.05 times the inference time of MPRA-LegNet. |
| Three further student searches | 70 each | 32, 30, 32 | 2 each | 489.1 | 52.72 | Started from d1/C83 and relaxed the limit to 1.5, 2.5 and 4 times the reference time. |
| **Paired binding sites (GRACE MPRA). V100 training hours** | | | | | | **Claude Opus 5.5** |
| Architecture | 300 to 500 | 475 | 8 | 61.5 | 200.30 | Includes the refit. Another 29 fits stopped early with scores. Agent spending ended the search. |
| Students | 150 each | 80, 87, 60 | 5, 4, 3 | 37.7 | 140.33 | Stopped new proposals when scores leveled off in all three speed bands. |
| **Human promoter activity (PARM). V100** | | | | | | **Claude Opus 5.5** |
| First architecture search | 300 | 141 | 10 | 362.3 | 15.38 | Sonnet 5.5. Provided the reference and five trials for search 2. |
| Second architecture search | 300 | 198 | 10 | 716.1 | 69.81 | Excludes imports. Of 276 records, 37 stopped early with scores. Raised the allowance per fit from 4 to 6.5 h. |
| Student pilot | 50, 75, 75 | 5 | 2 each | 8.4 | 4.24 | Used all training fragments. |
| Half-data students | 51, 78, 79 | 26, 45, 70 | 3 each | 222.6 | 79.04 | Stopped to refit 20 designs with and without EvoAug. |
| Full-data students | 52, 81, 89 | 25, 36, 46 | 3 each | 357.8 | 72.37 | Used lessons from the half-data searches. Both rounds allowed extra trials for designs rejected on speed. |

**Counting fits.** Supplementary Table 2 excludes the starting reference. The initial Gosai search and restart overlap. The restart included the calibration and five scored training trials counted in Fig. 2. We excluded the repeat with Claude Fable 5.2 and CAMEO (Supplementary Note 2). Student counts include pilots and starting designs and exclude later refits. **Compute.** STARR-seq searches and fixed refits through round 4 used 1,325 GPU-hours and an estimated US$263.19 in agent costs. The second PARM search used 716.1 hours. Its allocation of 938 hours also covered preemptions and reruns. We rounded costs after summation.

### Supplementary Table 6 (continued).

#### Transcription initiation, chromatin accessibility and selection loss.

V and H indicate V100 and H100 hours. For ATAC-seq we pooled recorded time across devices. Unless indicated, budgets and parallel job limits apply to each band, hours and estimated costs cover all bands, and costs exclude subsequent refits.

| Search stage | Evaluation budget | Completed fits | Parallel jobs | GPU-hours | Agent (US$) | Decisions and scope |
| --- | --- | --- | --- | --- | --- | --- |
| **K562 transcription initiation (PRO-cap)** | | | | | | **Claude Opus 5.5** |
| Half-data pilot | 100 | 99 | 10 | 65.6 V | 24.44 | Selected four lineages for refitting on all training loci. |
| Full-data search | 200 to 250 | 243 | 10 | 553.9 V | 68.33 | 242 alternatives, including four pilot refits, plus the reference. |
| Student pilot | 36 each | 18 | 3 each | 88.1 V | 9.54 | Used 25-epoch teacher checkpoints. |
| Students with refitted teachers | 36 each | 81 | 3, 2, 2, 2 | 631.1 V, 52.5 H | 50.45 | Added a fourth band initialized from a teacher. |
| Student restarts | 36 each | 30, 21 | 3, 2 | 455.4 V | 34.91 | Seeded both from the fastest band and lifted the upper speed limits. |
| **K562 chromatin accessibility (ATAC-seq)** | | | | | | **Claude Opus 5.5** |
| Y-net search 1 | 200 | 27 | 12 | 68.5 | 22.87 | Scored peaks alone. |
| Y-net search 2 | 200 | 122 | 12 to 10 | 677.5 | 66.36 | Switched all roles to Sonnet 5.5. Added background to the score and reevaluated 112 saved models. |
| Y-net search 3 | 200 | 189 | 10 | 1,196.7 | 110.89 | Reference, ten rescored designs from search 1 and 178 new fits. We reevaluated 165 of the 178. |
| Open architecture | 200 to 201 | 36 | 10 to 6 | 177.3 | 32.04 | Allowed one extra evaluation for a divergent fit. Stopped to free GPUs for distillation. |
| Students, rounds 1–3 | 50, 75, 75 | 33, 10, 16 | 3, 4, 3 | 909.9 | 40.28 | Fits by round. Selected for agreement with teachers. |
| Students, round 4 | 50 each | 44 | 18 total | 880.5 | 107.76 | Reassigned 18 slots across three bands. Scored predictions against measured accessibility. |
| **Mouse cortex accessibility (CREsted)** | | | | | | **Claude Opus 5.5** |
| Two pilots | 200 each | 25, 12 | 10 each | 370.5 V, 32.4 H | 23.54 | Restarted from a minimal network. |
| Architecture | 200 | 118 | 10 to 6 to 8 | 554.5 V, 191.1 H | 69.70 | Started from five families. Two of 20 models did not complete full-data fine-tuning. |
| Fine-tuning | 40 | 40 | 8 | 96.7 V | 13.24 | 29 procedures from R125. Changed the score after five fits. |
| Student pilots | 50 each | 15 | 3–4 | 175.5 V, 39.2 H | 19.67 | Scored altered inputs during training. Two more fits stopped early with scores. |
| Students with stored targets | 50 each | 172 | 3–9 | 349.2 V, 178.0 H | 65.11 | One recovered fit. Used the enhancer screen for selection after 174 scores, including two early stops. |
| **Selection loss (K562 lentiMPRA). RTX 2080 Ti** | | | | | | **Claude Opus 5.5** |
| Training procedure | 150 | 450 | 10 | 72.2 | 88.55 | Three fits per evaluation, 144 distinct procedures and six repeats. |

**ATAC-seq.** Teacher counts include the reference. The four searches recorded 2,120 GPU-hours and US$232.17, and the student searches recorded 1,790 GPU-hours and US$148.05. Times were missing for 124 records in the third Y-net search and 77 in the student searches. **Other costs.** The mouse cortex campaign, including later stages, used 1,726.1 V100-hours and 714.5 H100-hours. Estimated agent costs totaled US$191.26. The selection-loss search took 8 h 14 min on ten GPUs. Its training times include validation each epoch and exclude setup, queueing and the matched refits.

### Supplementary Table 6 (continued).

#### Cell-state conditioning, interpretable rules and biophysical models.

We report H100 GPU-hours and training starts for Bolero. For other campaigns we report CPU core-hours and scored evaluations, including references, imported designs and repeats. For parallel jobs we give the upper limit. NR indicates an unavailable record.

| Search stage | Evaluation budget | Recorded count | Parallel jobs | Hours | Agent (US$) | Decisions and scope |
| --- | --- | --- | --- | --- | --- | --- |
| **Cell-state conditioning (Bolero)** | | | | | | **Claude Opus 5.5** |
| Accessibility | 150 to 180 | 257 starts | 10–14 | About 2,853 | 129.32 | 180 counted evaluations. We stopped 113 fits early and resumed eight after reviewing test scores. Six finished. |
| Second search | 96 | 5 starts | 4 | NR | 1.69 | Sonnet 5.5 wrote the models. Returned to the original conditioning. Four fits were running when we reassigned the GPUs. |
| **Enhancer–gene mapping. Two CPU cores per job** | | | | | | **Claude Opus 5.5** |
| Regression with Hi-C | 800 initially | 248 | 4 | 25.25 | About 155 | Redirected the remaining evaluations to predictions with and without Hi-C. |
| Regression with and without Hi-C | 552 | 552 | 4 | 162.25 | About 545 | Carried forward 20 designs and weighted the two settings equally. |
| Fixed rules | 500 | 500 | 4 | 11.09 | About 294 | Used examples from five regression designs. Kept both contact settings. |
| Simplification | 100 | 100 | 4 | 2.43 | About 45 | Started from rules C437 and C468. |
| From ABC, all inputs | 800 | 626 | 10 | NR | $\geq 298$ | We stopped the unrestricted search. |
| Up to eight inputs | 500 | 500 | 10 | NR | 225.62 | Allowed four distinct constants. |
| Up to six inputs | 500 | 500 | 10 | NR | 230.32 | Kept the same limit on constants. |
| **Chromatin contacts and domain boundaries. Two CPU cores per job** | | | | | | **Claude Opus 5.5** |
| 1. Regression | 1,000 | 871 | 20 | 44.30 | 301.10 | Raised the budget from 300 to 500 and then 1,000. Reached the spending limit. |
| 2. K562 map | 1,000 | 994 | 20 | 100.00 | 400.90 | Reached the agent spending limit. |
| 3. Map and change | 1,000 | 541 | 20 | 57.87 | 204.22 | Imported four rules. Eight jobs finished after we requested a stop at 533. |
| 4. Deviations from the mean | 500 to 700 | 700 | 20 | 92.16 | 242.49 | Added IMR-90 to K562 and GM12878. |
| 5. Simplification | 500 | 500 | 20 | 99.30 | 208.53 | Combined the map and deviation rules. |
| 6. Loop extrusion | 500 | 500 | 20 | 13.86 | 150.72 | Kept the dLEM recursion fixed. |
| **Biophysical models of transcription factor binding. Allocated CPU core-hours** | | | | | | **Claude Opus 5.5** |
| rTetR–VP48 | 300 | 250 | 20 to 80 | 21,562 | 77.32 | Switched to Sonnet 5.5 after 13 successful Opus calls. The agent saw deletion predictions but no outcomes. We scored 249 proposals and the reference. |
| KLF 1. Occupancy | 500 | 406 | 10 | 129.4 | 301.67 | Compared mean squared errors. |
| KLF 2. Binned profiles | 500 | 439 | 10 | 307.4 | 401.22 | Stopped to score individual molecules. |
| KLF 3. Footprints | 300 | 185 | 20 | 2,374.6 | 133.36 | Used a separate dose comparison to guide search 4. |
| KLF 4. Persistent protection | 200 | 189 | 20 to 40 | 3,461.3 | 159.03 | Selected within release groups. We had seen preliminary 40-bp scores. |
| PIONEAR-seq | 300 | 80 | 10 | 97.8 | 70.43 | 80 of 91 equations scored, including the reference. Positional controls and NRCAM informed later proposals. |

**Bolero.** We recorded 650 H100-hours for 17 of 19 refits and 231 for expression models. Timings exclude two refits, eight continuations and final scoring. **CPU time.** Original enhancer timings include failed jobs. The three searches from ABC include repeat scores. Costs for the interrupted search are a lower bound. Hi-C timing covers 4,106 evaluations including 189 rechecks (407.5 core-hours and about US$1,508). KLF used 6,273 allocated core-hours and US$995.28. KLF and PIONEAR-seq include their controllers. For rTetR–VP48 we included interrupted jobs (17,396 hours for final segments alone).

### Supplementary Table 7.

#### Predicting enhancer targets in K562 and four other cell types.

##### a, AUPRC on the two panels of Pritchard et al. [S37] used in Fig. 5a,b

| | K562, 10,356 pairs | | | Four other cell types |
|---|---|---|---|---|
| Predictor | All inputs | Without Hi-C | Mean | 2,460 pairs, weighted |
| ABC (C1), DNase × H3K27ac and average Hi-C | 0.590 | 0.590 | 0.590 | 0.466 |
| Contact share (C28, 5 terms) | 0.717 | 0.679 | 0.698 | 0.572 |
| CTCF and distance (C387, 8 terms) | 0.728 | 0.706 | 0.717 | 0.613 |
| Enhancer-weighted rank (C316, 10 terms) | 0.755 | 0.724 | 0.740 | 0.623 |
| Promoter-weighted rank (C608, 46 terms) | 0.757 | 0.743 | 0.750 | 0.612 |
| ABC, DNase and average Hi-C | 0.566 | NA | NA | 0.376 |
| ABC, DNase × H3K27ac and ENCODE Hi-C | 0.614 | NA | NA | NA |
| ENCODE-rE2G DNase | 0.660 | NA | NA | 0.412 |
| ENCODE-rE2G Extended | 0.737 | NA | NA | NA |
| AlphaGenome 1, RNA gradient | 0.745 | NA | NA | 0.571 |
| AlphaGenome 2, RNA gradient | 0.735 | NA | NA | 0.717 |

We selected rules by their mean area under the precision–recall curve (AUPRC) with and without Hi-C in K562. The first column gives the scores in Fig. 5a and those of two additional ABC models. For Fig. 5b we pooled the pairs in GM12878, HCT116, WTC11 and Jurkat and used the published direct-effect weights. K562 contributed 471 regulated pairs and the other four cell types contributed 72. We used the predictions released by Pritchard et al. for the six predictors below the horizontal line. NA indicates an unavailable comparison. We did not withhold Hi-C from the published models.

##### b, AUPRC within each cell type using all available inputs

| | Additional | Cell types pooled in Fig. 5b | | | |
|---|---|---|---|---|---|
| Predictor | K562 | GM12878 | HCT116 | WTC11 | Jurkat |
| Pairs tested | 1,918 | 68 | 396 | 1,921 | 75 |
| Regulated pairs | 118 | 16 | 34 | 15 | 7 |
| ABC (C1) | 0.548 | 0.615 | 0.537 | 0.414 | 0.668 |
| C28 | 0.651 | 0.702 | 0.640 | 0.424 | 0.598 |
| C387 | 0.663 | 0.683 | 0.651 | 0.517 | 0.664 |
| C316 | 0.688 | 0.709 | 0.646 | 0.469 | 0.650 |
| C608 | 0.695 | 0.709 | 0.610 | 0.519 | 0.683 |
| ABC, DNase and average Hi-C | NA | 0.602 | 0.451 | 0.258 | 0.615 |
| ENCODE-rE2G DNase | NA | 0.498 | 0.524 | 0.291 | 0.631 |
| AlphaGenome 1, RNA gradient | NA | 0.729 | 0.335 | 0.508 | 0.812 |
| AlphaGenome 2, RNA gradient | NA | 0.789 | 0.697 | 0.494 | 0.775 |

The additional K562 screens used in Fig. 5d,e are separate from the screens used to select rules in **a**. We gave each tested pair equal weight within each cell type. The pooled AUPRC in **a** also depends on how the scores of pairs in one cell type compare with those in another. It cannot be obtained by averaging the four AUPRCs in **b**. For our starting ABC model (C1) and all four rules, we considered the genes tested in each screen and summed scores over elements overlapping each perturbed region for the gene tested. In Jurkat, C28 and C387 use DNase at the element in place of missing H3K27ac, as in C316. Supplementary Table 8c,d defines the rules and the three versions of ABC. The two AlphaGenome predictors use gradients of RNA predictions (Supplementary Note 8, Enhancer–gene mapping campaign).

### Supplementary Table 8.

#### Enhancer–gene rules and their transfer across cell types.

##### a, How much did each cell type contribute to the comparison in Fig. 5b?

| | Pairs retained | | Weighted AUPRC on the remaining pairs | | | | |
|---|---|---|---|---|---|---|---|
| Cell type omitted | Tested | Regulated | ABC (C1) | C28 | C387 | C316 | C608 |
| None | 2,460 | 72 | 0.466 | 0.572 | 0.613 | 0.623 | 0.612 |
| GM12878 | 2,392 | 56 | 0.454 | 0.526 | 0.612 | 0.610 | 0.614 |
| HCT116 | 2,064 | 38 | 0.472 | 0.577 | 0.600 | 0.599 | 0.586 |
| WTC11 | 539 | 57 | 0.642 | 0.697 | 0.661 | 0.652 | 0.613 |
| Jurkat | 2,385 | 65 | 0.428 | 0.547 | 0.596 | 0.627 | 0.635 |

We retained all four cell types in the first row. We then omitted one cell type at a time and pooled the remaining pairs with the same predictions and direct-effect weights as in Fig. 5b. Of the 2,460 pairs tested, 1,921 came from WTC11. These accounted for 15 of the 72 regulated pairs. With WTC11 included, all three rules from the follow-up searches ranked pairs more accurately than C28. When we omitted WTC11, C28 ranked first among the four rules.

##### b, Paired differences in AUPRC using all available inputs

| | K562 (Fig. 5a) | | Four other cell types (Fig. 5b) | |
|---|---|---|---|---|
| Comparison | Difference | 95% interval | Difference | 95% interval |
| C28 − C1 | +0.127 | [0.100, 0.154] | +0.106 | [0.025, 0.190] |
| C387 − C28 | +0.011 | [−0.005, 0.027] | +0.041 | [−0.024, 0.104] |
| C316 − C28 | +0.038 | [0.023, 0.054] | +0.051 | [−0.013, 0.117] |
| C608 − C28 | +0.040 | [0.022, 0.058] | +0.040 | [−0.033, 0.115] |
| C316 − C387 | +0.027 | [0.015, 0.040] | +0.010 | [−0.041, 0.062] |
| C608 − C387 | +0.030 | [0.014, 0.046] | −0.001 | [−0.059, 0.056] |
| C608 − C316 | +0.002 | [−0.007, 0.012] | −0.011 | [−0.060, 0.035] |

For each comparison we subtracted the AUPRC of the second rule from that of the first before rounding. We resampled tested pairs within three genomic distance ranges (less than 20 kb, 20 to less than 100 kb and at least 100 kb). In each of 10,000 bootstrap samples we used the same pairs for both rules and retained the weights in Fig. 5a,b. The intervals give the 2.5th and 97.5th percentiles of the paired differences. They are pointwise intervals conditional on the selected rules and screens. We used the K562 scores to select the rules and inspected some of the results in other cell types during the searches. See Supplementary Table 7 (scores for individual predictors) and Supplementary Note 8 (enhancer–gene mapping campaign).

### Supplementary Table 8 (continued).

#### c, Activity-by-Contact and the three compact rules in Fig. 5.

| Equation or symbol | Definition |
| --- | --- |
| **Shared notation** | |
| $S_{eg}, \quad d_{eg}, \quad \mathscr{P}_g$ | $S_{eg}$ scores the link between element $e$ and gene $g$. $d_{eg}$ is the distance in kilobases (kb) from the midpoint of $e$ to the transcription start site (TSS) of $g$. $\mathscr{P}_g$ contains the elements flagged as overlapping the promoter of $g$ (`isSelfPromoter`). |
| $i, \quad j, \quad \text{rank}, \quad Q$ | $i$ indexes elements within 5 Mb of the TSS of $g$. $j$ indexes tested genes with a TSS within 5 Mb of $e$. Ranks start at 1. Ties share the best rank unless specified. $Q$ divides ascending ranks by the sample size, using mean ranks for ties. |
| $D_e, \quad K_e, \quad M_{1,e}, \quad M_{3,e}$ | $D_e$ is mean DNase signal at $e$. $K_e$, $M_{1,e}$ and $M_{3,e}$ are mean H3K27ac, H3K4me1 and H3K4me3 signals within 1 kb of its midpoint. C28, C316 and C387 use $K_e = D_e$ in Jurkat. |
| $I_{eg}^{\text{cell}}, \quad I_{eg}^{\text{avg}}, \quad P_{eg}, \quad n_{eg}$ | Cell-specific ($I_{eg}^{\text{cell}}$) and average ($I_{eg}^{\text{avg}}$) Hi-C contacts include distance scaling and a pseudocount. $P_{eg}$ is the supplied power-law estimate of contact at distance $d_{eg}$. $n_{eg}$ counts CTCF loop anchors between $e$ and the TSS of $g$. |

**Activity-by-Contact (ABC). AUPRC and 95% bootstrap intervals**

| Source | Activity ($A$) | Contact ($C$) | K562 | Four cell types, pooled |
| --- | --- | --- | --- | --- |
| Starting rule (C1) | DNase × H3K27ac | Average Hi-C | 0.590 (0.543–0.635) | 0.466 (0.329–0.571) |
| Pritchard et al. | DNase | Average Hi-C | 0.566 (0.518–0.610) | 0.376 (0.241–0.486) |
| Pritchard et al. | DNase × H3K27ac | ENCODE Hi-C | 0.614 (0.567–0.659) | Unavailable |

| | |
| --- | --- |
| $S_{eg}^{\text{ABC}} = \dfrac{A_e C_{eg}}{\sum_i A_i C_{ig}}$<br>C1 $\quad A_e = \sqrt{\bar{D}_e \bar{H}_e}, \quad C_{eg} = I_{eg}^{\text{avg}}$ | DNase × H3K27ac denotes the geometric mean of the quantile-normalized counts $\bar{D}_e$ and $\bar{H}_e$. Average Hi-C combines cell types. ENCODE Hi-C uses the K562 map. C1 uses $\bar{D}_e$ in Jurkat and $P_{eg}$ for missing $I_{eg}^{\text{avg}}$. As in Fig. 5, we used all inputs, equal weights in K562 and direct-effect weights in the four-cell pool. |
| **Enhancer-weighted rank (C316, 10 terms). Eight input columns and two constants** | |
| $S_{eg}^{\text{C316}} = \dfrac{X_{eg}}{\sqrt{\sum_i X_{ig}^2}} \dfrac{h_{eg} w_g p_{eg}}{r_{eg}}$ | $X_{eg} = (D_e K_e)^{3/4} I_{eg}^{\text{cell}} / \sqrt{1 + n_{eg}}$. C316 substitutes $P_{eg}$ for missing $I_{eg}^{\text{cell}}$. The weight $w_g$ is 1/4 if the pair table flags $g$ as ubiquitously expressed (`ubiquitousExpressedGene`) and 1 otherwise. |
| $h_{eg} = \sqrt{\dfrac{M_{1,e}}{M_{1,e} + M_{3,e}}}$ | If either mark is missing or both are zero, $h_{eg} = 1$. For an element at the target promoter ($e \in \mathscr{P}_g$), $h_{eg} = p_{eg} = 1$. |
| $p_{eg} = 1 - \dfrac{\max_{i \in \mathscr{P}_g} X_{ig}}{2\sqrt{\sum_i X_{ig}^2}}$ | Only the maximum is restricted to promoter elements. The sum includes all elements for $g$. If $\mathscr{P}_g$ is empty, $p_{eg} = 1$. |
| $r_{eg} = 1 + \#\{j \mid X_{ej} h_{ej} w_j > X_{eg} h_{eg} w_g\}$ | For each element, # counts genes with a higher $X_{ej} h_{ej} w_j$. The gene rank excludes the promoter weight $p_{eg}$. |
| **Contact share (C28, 5 terms). Five input columns** | |
| $S_{eg} = \dfrac{X_{eg}}{\sqrt{\sum_i X_{ig}^2}} \sqrt{\dfrac{C_{eg}}{\sum_j C_{ej}}}$ | $X_{eg} = \sqrt{D_e K_e (1 - q_{eg})} C_{eg}$. Here $q_{eg} = Q(M_{3,e})$ across elements. We set $q_{eg} = 0$ if $e \in \mathscr{P}_g$ or if $M_{3,e}$ is missing. |
| $C_{eg} = \sqrt{I_{eg}^{\text{cell}} R_{eg}}$<br>$R_{eg} = B_g (P_{eg}/B_g)^{1/(1+\sqrt{\pi_g})}$ | If $I_{eg}^{\text{cell}}$ is missing, $C_{eg} = R_{eg}$. Here $B_g = \max_i P_{ig}$. To obtain $\pi_g$, we apply $Q$ across genes to the largest $\sqrt{D_i K_i}$ in $\mathscr{P}_g$, using zero if $\mathscr{P}_g$ is empty. |
| **CTCF and distance (C387, 8 terms). Six input columns and two constants** | |
| $S_{eg} = \dfrac{X_{eg}}{\sqrt{\sum_i X_{ig}^2}} \dfrac{w_{eg}}{\sqrt{r_a r_d}}$ | $X_{eg} = (D_e K_e)^{3/4} I_{eg}^{\text{cell}} / \sqrt{1 + n_{eg}}$. C387 uses $5/(d_{eg} + 5)$ for missing $I_{eg}^{\text{cell}}$. For $d_{eg} > 5$ kb, $w_{eg} = w_g$ as defined for C316. Otherwise $w_{eg} = 1$. |
| $r_a, \quad r_d$ | $r_a$ ranks genes by increasing $n_{eg}$, breaking ties by decreasing $X_{eg}$ and then by input order. $r_d$ ranks genes from nearest to farthest. |
| **C392, C285 and C297. Alternative normalizations in the search limited to six input columns** | |
| $S_{eg} = \dfrac{X_{eg} w_{eg}}{N_g \sqrt{r_X r_d}}$ | These rules use $X_{eg}$, $w_{eg}$ and $r_d$ from C387. For each element, $r_X$ ranks genes by decreasing $X_{eg}$. The rules differ only in which elements enter $N_g$. |

$$N_g = \sqrt{\sum_{i \in T_g} X_{ig}^2}$$

| Rule | Elements in $T_g$ | Mean K562 AUPRC |
| --- | --- | --- |
| C392 | Largest $X_{ig}$ | 0.71664 |
| C285 | Three largest $X_{ig}$ | 0.71646 |
| C297 | All elements | 0.71620 |

We summed $S_{eg}$ over elements overlapping each perturbed region. Scores are zero for empty sums or zero normalization denominators. Mean K562 AUPRC is the average area under the precision–recall curve with and without Hi-C.

### Supplementary Table 8 (continued).

#### d, Promoter-weighted rank (C608, 46 terms).

| Equation or symbol | Definition |
| --- | --- |
| **Score for element $e$ and gene $g$** | |
| $S_{eg} = \dfrac{X_{eg}}{\sqrt{\sum_i X_{ig}^2}} \, w_g \sqrt{\dfrac{u_{eg} v_{eg}}{r_{eg}}}$ | The sum includes all candidate elements $i$ within 5 Mb of the transcription start site of $g$. The weight $w_g$ is $1/4$ for ubiquitously expressed genes and 1 otherwise. $r_{eg}$ ranks genes for $e$. The weights $u_{eg}$ and $v_{eg}$ depend on the promoter of $g$. |
| $X_{eg} = A_{eg} C_{eg} \max(F_{eg}, 10^{-6})^{-q_e/4}$ | $A_{eg}$ estimates element activity and $C_{eg}$ estimates contact. $F_{eg} = P_{eg}/\max_{i,j} P_{ij}$ scales power-law contact by the largest value across pairs scored together (one chromosome in Fig. 5a and one cell type in Fig. 5b). |
| $q_e = Q\left(\max\limits_j A_{ej} \min\left(1, \dfrac{K_e}{K_e^{\mathrm{core}}}\right)\right)$ | $Q$ ranks elements. The superscript core denotes signal at the element itself. $K_e$ measures H3K27ac in the surrounding 2-kb window. The ratio defaults to 1 if it cannot be calculated. |
| **Element activity** | |
| $A_{eg} = s\sqrt{D_e K_e f b}$ | C608 uses ATAC-seq if DNase is unavailable and core signals if a 2-kb track is unavailable. If either accessibility or H3K27ac is missing, C608 replaces $\sqrt{D_e K_e f b}$ with the activity used by C1 (normalized DNase alone in Jurkat). |
| $f = \dfrac{M_1}{M_1 + M_3 + M_{36}}$ | $M_1$, $M_3$ and $M_{36}$ denote H3K4me1, H3K4me3 and H3K36me3 in the 2-kb window. Without H3K4me1, $f = K_e/(K_e + M_{36})$. At the target promoter, $f = 1$. |
| $b = \dfrac{\widetilde{K}_e}{\widetilde{K}_e + \widetilde{R}_e}$ | $R_e$ denotes H3K27me3 in the same window. A tilde indicates division by the median signal for that mark across elements. |
| $s = \dfrac{1 + Q(M_1/M_1^{\mathrm{core}})}{2}$ | $Q$ ranks elements by the ratio of H3K4me1 in the 2-kb window to H3K4me1 at the element. At the target promoter, $s = 1$. |
| **Contact between the element and the promoter** | |
| $C_{eg} = \dfrac{I_{eg}^{*} \, \ell \, m \, a}{(1 + n_{eg})^{1/2} (1 + t_{eg})^{1/4}}$ | $n_{eg}$ and $t_{eg}$ count CTCF loop anchors and transcription start sites between $e$ and the start site of $g$, respectively. The factors $\ell$, $m$ and $a$ are 1 outside the conditions given below. |
| $I_{eg}^{*} = \sqrt{\dfrac{F_{eg}}{1 + t_{eg}}}$ without Hi-C | When Hi-C is available for any pair, $I_{eg}^{*}$ is the first available value for that pair in the order $I_{eg}^{\mathrm{cell}}$, $I_{eg}^{\mathrm{avg}}$, $P_{eg}$. The equation at left applies when the entire set lacks Hi-C. |
| $\ell = 1 + Q(N_{eg})$ | For $d_{eg} \geq 100$ kb with no measured Hi-C contact and a positive RNA polymerase II ChIA-PET loop count, $N_{eg}$ is the largest read count linking the pair. $Q$ ranks all positive counts. |
| $m = \sqrt{(1 + \rho_{eg})/2}$ | For $10 \leq d_{eg} < 100$ kb, $\rho_{eg}$ is the correlation between element and promoter profiles across at least three shared tracks among accessibility, H3K27ac, H3K27me3, H3K36me3 and H3K9me3. Each track uses $\log(1 + \mathrm{signal}/\mathrm{median})$ with separate medians for elements and promoters. |
| $a = (1 + Q(B_{eg}))/2$ | For $d_{eg} \geq 10$ kb, $Q$ ranks pairs by $B_{eg}$, the mean H3K4me1 signal in intervening 1-kb bins. C608 uses H3K27ac if H3K4me1 is unavailable. |
| **Gene rank and promoter weights** | |
| $r_{eg} = 1 + \#\{j \mid C_{ej} T_j > C_{eg} T_g\}$ | $T_j$ is the supplied percentile of promoter activity for gene $j$. The rank is one plus the number of tested genes with a larger product of contact and promoter activity percentile than $g$. |
| $u_{eg} = \dfrac{\widetilde{M}_3^{\mathrm{prom}}}{\widetilde{M}_3^{\mathrm{prom}} + \widetilde{R}^{\mathrm{prom}}}$ | For $d_{eg} \geq 100$ kb, the two signals are H3K4me3 and H3K27me3 within 1 kb of the start site of $g$, each divided by its median across promoters. For shorter distances, $u_{eg} = 1$. |
| $v_{eg} = \dfrac{\sum_{i \notin \mathscr{P}_g} X_{ig}}{\sum_i X_{ig}}$ | For elements outside the target promoter, $v_{eg}$ is the fraction of the total $X_{ig}$ contributed by those elements. At the target promoter, $v_{eg} = 1$. |

For readability, we omit the element subscript $e$ on $M_1$, $M_3$ and $M_{36}$. Missing optional weights default to 1. C608 has 28 named input columns and 18 occurrences of seven numerical constants. We used the term counts recorded by the search software. For these four rules, each named input counts once and each constant counts each time it appears in the code, excluding 1 and values below $10^{-5}$. The software counts alternative inputs separately, excludes the target promoter flag and can miss column names constructed at run time.

### Supplementary Table 9.

#### Boundary prediction depends on the observations available to each model.

| Model | Information at prediction | Insulation r | Direction at known gains |
| --- | --- | ---: | ---: |
| C724 regression | Target chromatin tracks | 0.464 / 0.612 | 42% / 43% |
| C935 map-only formula | Target chromatin tracks | 0.556 / 0.649 | 49% / 59% |
| C478 fixed formula | Target and panel tracks | 0.573 / 0.626 | 61% / 69% |
| C462 extrusion rules | Target chromatin tracks | 0.531 / 0.591 | 60% / 67% |
| Panel consensus | Measured maps of three other lines | 0.776 / 0.837 | No cell-specific prediction |
| dLEM fitted barriers | Measured target map | 0.848 / 0.909 | 79% / 81% |

Identifying where domains begin and end is a different prediction problem from asking whether insulation changes at an experimentally identified boundary. Values are given for HepG2 / HCT116 on chromosomes 14–21. Insulation r is the mean correlation of insulation profiles within 2-Mb windows. The last column gives the fraction of known target gains (149 in HepG2 and 90 in HCT116) where predicted insulation was lower in the target cell than the mean across the three reference cell lines. The panel consensus supplies the same prediction for each target. Fitting dLEM directly to a target map measures how well the model can describe that map (Supplementary Note 10, Hi-C campaign).

### Supplementary Table 10.

#### Predicting how removal of VP48 affects transcription factor binding.

##### a, How we used the published footprint samples

| Use | Samples | Number |
| --- | --- | ---: |
| Fit the equations | VP48 dose and induction-time series. | 43 |
| Rank during search | Two other doses and two other times in the VP48 series. | 14 |
| Calibrate the assay | rTetR alone at three labeling durations, plus no-doxycycline samples from the training set. | 6 additional |
| Primary comparison | rTetR alone at the standard labeling duration. | 2 |
| Cofactor comparisons | BRM014 with the fusion or rTetR alone, and A-485 with the fusion. | 28 |
| Final scoring | Flavopiridol or $\alpha$-amanitin with the fusion. | 12 |

We wanted to know how much binding a model fitted to the intact activator would predict after deletion of VP48. Some rTetR-only samples informed the calibration of labeling, so we distinguished these samples from the two used to compare the deletion predictions. The 29 reporters span three sequence backgrounds and zero to nine TetO sites. A scoring unit is one construct in one sample. We sampled up to 150 molecules with complete enhancer calls per unit. The primary comparison had 58 units, one sample per replicate.

##### b, Mean number of bound factors per enhancer molecule before and after removal of VP48

| Source and replicate | With VP48 | rTetR alone | Decrease |
| --- | ---: | ---: | ---: |
| C48 prediction, replicate 1 | 2.318 | 0.805 | 65% |
| Doughty et al., replicate 1 | 1.878 | 0.579 | 69% |
| C48 prediction, replicate 2 | 2.348 | 0.708 | 70% |
| Doughty et al., replicate 2 | 1.856 | 0.548 | 70% |

A model can predict the relative decrease in binding after deletion and still overestimate occupancy in both conditions. We show both the mean number of bound factors and the relative decrease. We gave the 26 reporters with TetO sites equal weight at 24 h and 1,000 ng/ml doxycycline. Each decrease is one minus the ratio of the rTetR-only mean to the mean with VP48 in that replicate. C48 predictions average over configuration probabilities without conditioning on the marks of individual molecules. For Doughty et al. we averaged `avg_tf_bound` from their Supplementary Table 3 within each reporter and replicate before averaging across reporters (Supplementary Note 13, rTetR–VP48 campaign).

### Supplementary Table 11.

#### KLF1 experimental partitions.

| Dataset | Constructs | Use in the campaign |
| --- | --- | --- |
| Constant flanks | 16 at 0 motifs or 15-bp spacing | Fit model parameters on two backgrounds across the 0–7 motif series. |
| Constant flanks | 6 at 25-bp spacing | Rank equations on a new spacing throughout the searches. |
| Constant flanks | 4 at 40-bp spacing | We saw scores on a subset of molecules, then rescored all molecules with the equations fixed. |
| Motif controls | 13 arrays with disrupted motifs | Check predictions on altered motifs. |
| Variable flanks | 200 four-motif enhancers, 162 unflagged | Compare control and KLF1 overexpression at 2 min. Results for the original 200 guided search 4. |
| In vitro titrations | 6,614 single-motif sequences | Estimate how flanking bases change KLF1 affinity for the 200-enhancer test. |

The 200 variable-flank constructs are listed in Table S2 of Schaepe and colleagues [S10]. Increasing the distance between KLF sites changes which arrangements of bound factors and nucleosomes can fit on an enhancer. By fitting the models at one spacing and comparing their predictions at two others, we could ask which explanations of the measured footprints carried over to new arrangements of sites (Supplementary Note 12, KLF1 campaign).

### Supplementary Table 12.

#### Equations retained within each turnover regime.

| Design | Physical rule | Parameters | Validation loss | 40-bp loss | Retained |
|---|---|---:|---:|---:|---|
| C131 | Short-footprint penalty with KLF release | 14 | 18.554 | 18.710 | Yes |
| C4 (r3 C109) | Short-footprint penalty | 12 | 18.619 | 18.782 | No |
| C3 (r3 C94) | Positioned nucleosomes | 13 | 18.624 | 18.793 | No |
| C141 | Triplet binding suppresses silencing | 14 | 18.464 | 18.670 | Yes |
| C29 | Pair binding suppresses silencing | 14 | 18.461 | 18.670 | Yes |
| C147 | Spacing-dependent co-binding | 14 | 18.461 | 18.670 | Yes |
| C33 | Occupancy-dependent escape | 14 | 18.476 | 18.671 | Yes |
| C31 | KLF-free array compaction | 14 | 18.463 | 18.671 | Yes |
| C34 | Independent escape per exposed site | 14 | 18.459 | 18.671 | Yes |
| C115 | Nucleosome abundance | 14 | 18.464 | 18.672 | Yes |
| C39 | Motif-count threshold | 14 | 18.459 | 18.672 | Yes |
| C27 | Nucleosome-free boundary | 14 | 18.463 | 18.673 | Yes |
| C194 | Motif burial depth | 14 | 18.455 | 18.674 | Yes |
| C106 | Multiple KLF in a free segment | 14 | 18.469 | 18.676 | Yes |
| C1 (reference) | KLF-dependent destabilization | 3 | 19.290 | 19.293 | Reference |

We compared equations within each range of release rates so that we could retain alternative accounts of the same footprints and examine where their predictions differed. Validation loss and 40-bp test loss are negative log-likelihood in nats per molecule. Each model is listed under its search 4 identifier. C3 and C4 are imported search 3 equations and their earlier identifiers are given in parentheses. “Yes” identifies an equation whose individual 95% paired interval against the leading equation in its regime included zero on the 40-bp arrays. Included comparators are marked “No”. C1 implements KLF-dependent destabilization within the campaign evaluator. It adds a fitted KLF release rate to the two energy parameters of the original mean-occupancy model (Supplementary Note 12, KLF1 campaign).

### Supplementary Table 13.

#### Four explanations of whole-molecule protection.

| What controls protection? | Surviving equations and their physical interpretation |
| --- | --- |
| KLF1 molecules binding together | C29 and C141 reduce the odds of silencing as the expected number of co-bound pairs or triplets increases. Both scored 18.670 on the final test to three decimals. C147 weights pairs by helical phase on fully specified arrays. On the two- and four-motif test arrays its implementation reduces to a scaled pair count. |
| How many sites KLF1 can occupy | C33 suppresses silencing as mean KLF1 occupancy increases, with a cubic dependence. Transcription was its proposed interpretation. The equation uses KLF1 occupancy alone. C34 instead gives every exposed motif an independent chance to escape silencing. |
| How nucleosomes occupy the array | C31 favors compaction of KLF1-free, nucleosome-rich configurations. C115 makes silencing rise steeply with nucleosome occupancy. In C27, a sufficiently long nucleosome-free stretch acts as a boundary that suppresses silencing. |
| The number of motifs in the sequence | C39, C106 and C194 use the same steep decline in silencing with motif count. Their open configurations differ. C39 charges once for each free segment occupied by KLF1. C106 favors multiple bound KLF1 in the same segment. C194 changes the cost of burying a motif according to its depth in a nucleosome on fully specified arrays. |

In the eleven slower-release fits, some molecules remained protected across the whole enhancer throughout labeling. The four groups differ in what determines the fraction of such molecules. Increasing the number of motifs can also increase the number of bound factors. Changing the concentration of KLF1 at a fixed number of motifs could help distinguish these explanations (Supplementary Note 12, KLF1 campaign).

### Supplementary Table 14.

#### Cross-factor fits of nucleosome accessibility models.

| Design | Accessibility model | Mean gain (nats/read) | 95% interval |
| --- | --- | ---: | ---: |
| C21 | Inter-gyre occlusion | +0.006 | [−0.006, +0.021] |
| C43 | Open-lifetime-gated capture | −0.001 | [−0.007, +0.003] |
| C58 | Positioning-signal delocalization | −0.003 | [−0.008, +0.001] |
| C35 | Heterogeneous unwrapping ensemble | −0.005 | [−0.025, +0.011] |
| C28 | Diffusive unwrapping kinetics | −0.007 | [−0.028, +0.012] |
| C40 | End-launched sliding search | −0.008 | [−0.016, −0.001] |
| C26 | Contact zipper lattice | −0.008 | [−0.040, +0.024] |
| C31 | Rewrapping-driven dissociation | −0.009 | [−0.019, −0.002] |
| C27 | Partial nucleosomes | −0.011 | [−0.049, +0.017] |
| C32 | Nucleosome sliding ensemble | −0.012 | [−0.038, +0.006] |
| C54 | Partial nucleosome | −0.013 | [−0.036, +0.005] |
| C18 | Nucleosome sliding ensemble | −0.013 | [−0.042, +0.002] |
| C1 | Site exposure | 0 | Reference |

An equation that described access for CEBPB might have captured a property of that factor or one shared by several factors binding nucleosomal DNA. To distinguish these possibilities, we ranked the 77 alternative equations by their mean log-likelihood difference from site exposure across ten factors. The table shows the leading twelve. For each held-out factor, we fitted the accessibility parameters on the other nine and calibrated the assay on selections from the held-out factor. The 95% intervals resample paired score differences across factors and are unadjusted across equations. C21 had a positive mean gain and exceeded site exposure on five of the ten factors.

### Supplementary Figure 1.

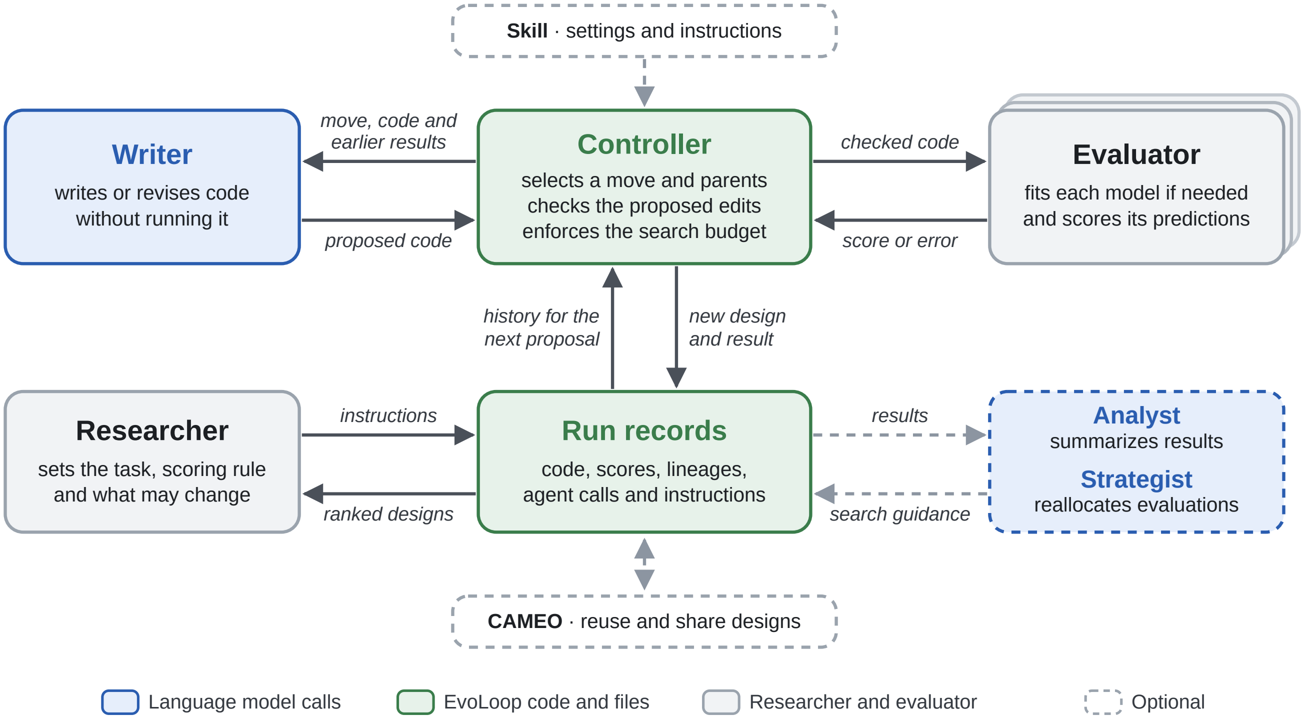


**The EvoLoop search cycle.** In the guided mode shown here, a Python program (the controller) chooses whether to start a new lineage, revise a model (mutation) or combine features of two models (crossover). For a crossover, the controller sends the code and scores of both parents to a language model (the writer). The writer decides which features to combine and returns the revised code. The controller checks that the writer changed only the parts of the program specified by the researcher. A separate script (the evaluator) scores each design. Evaluations can run in parallel (stacked boxes), so each result can guide the next proposal while other models are still being fitted. Researchers can review the results and direct the writer to pursue a particular idea. Dashed lines indicate optional components. For example, the strategist can shift evaluations from refining models to exploring new lineages within limits set by the researcher.

### Supplementary Figure 2.

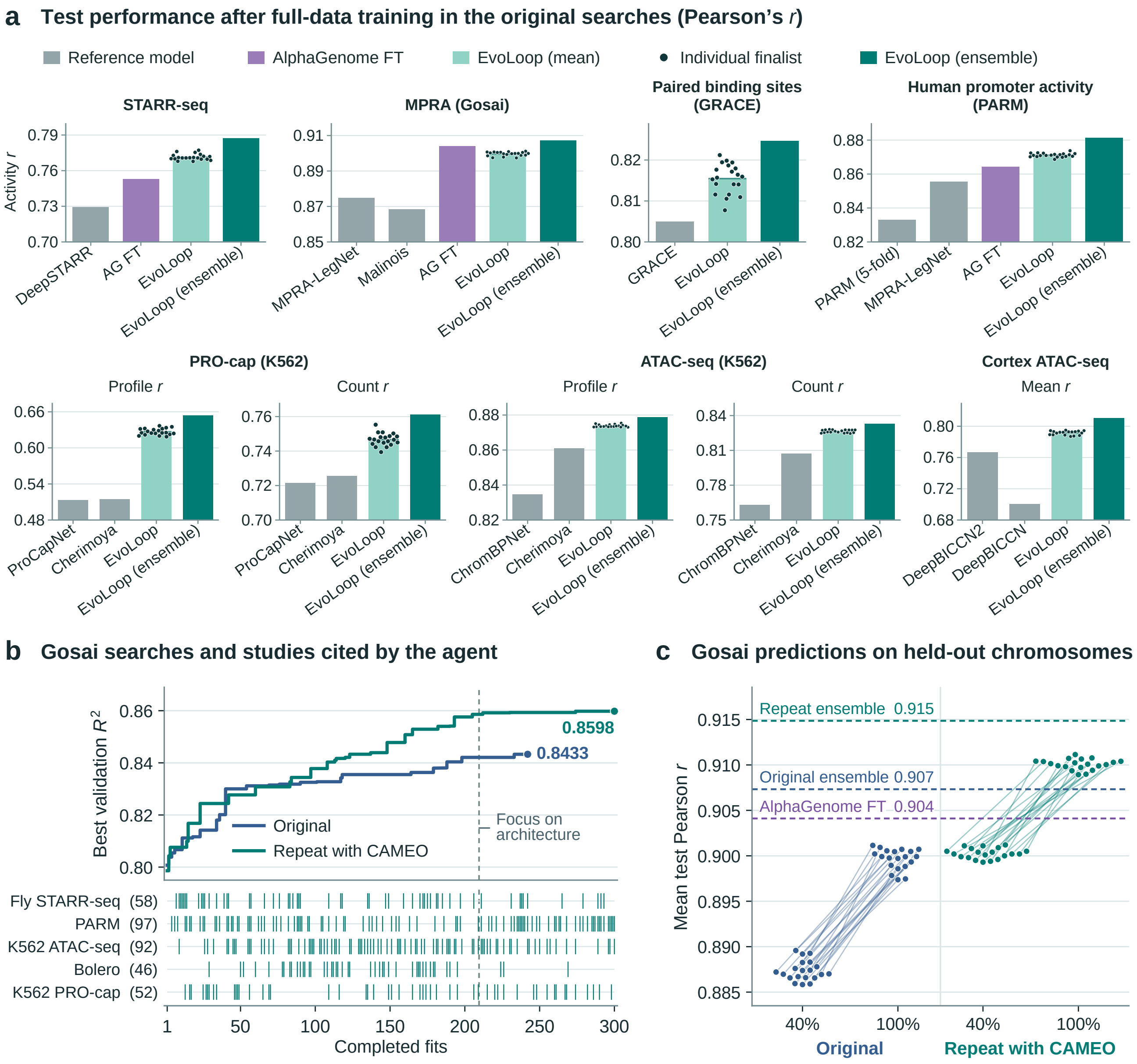



**Test performance across assays and the repeat Gosai search.** **a**, We used the models and evaluation procedures in Fig. 2a. Dots give individual test correlations. Light teal bars give their mean and dark teal bars the correlation of the averaged predictions (20 networks, 19 for K562 ATAC-seq and 18 for cortex). We averaged correlations over two promoters for STARR-seq, three cell lines for Gosai and 19 cell types for cortex. For K562, profiles compare positions within regions and log counts compare totals across regions. We included peaks and background for K562 ATAC-seq and cell-type-specific peaks for cortex. Vertical axes start above zero. We also evaluated the released DeepBICCN model, MPRA-LegNet refitted on Gosai and PARM and the fine-tuned AlphaGenome encoder (AG FT) [S11, S12]. For STARR-seq we used released AlphaGenome weights and report MPRA-LegNet trained on 23% of the fragments separately (Supplementary Note 1). We fine-tuned AlphaGenome on Gosai and PARM. Approximately 66% and 71% of their respective test loci overlapped pretraining regions (Supplementary Notes 2 and 4). **b**, Best mean validation $R^2$ after each completed fit, including the starting model. We repeated the Gosai search on the same 40% of training sequences. Ticks mark fits citing a design from each study in CAMEO (counts in parentheses). A fit can appear in several rows. We grouped two ATAC-seq studies. After fit 209 (dashed line), we asked the agent to focus on architecture. **c**, We selected the top 20 designs on validation data after 242 fits in the original search and 300 in the repeat. Lines connect the mean test correlations of each design trained on 40% and 100% of the training sequences. Dashed lines give the correlations for the two ensembles of 20 refitted models and the fine-tuned AlphaGenome encoder on the same 66,712 test sequences. The language model, software and guidance also differed between searches (Supplementary Note 2).

### Supplementary Figure 3.

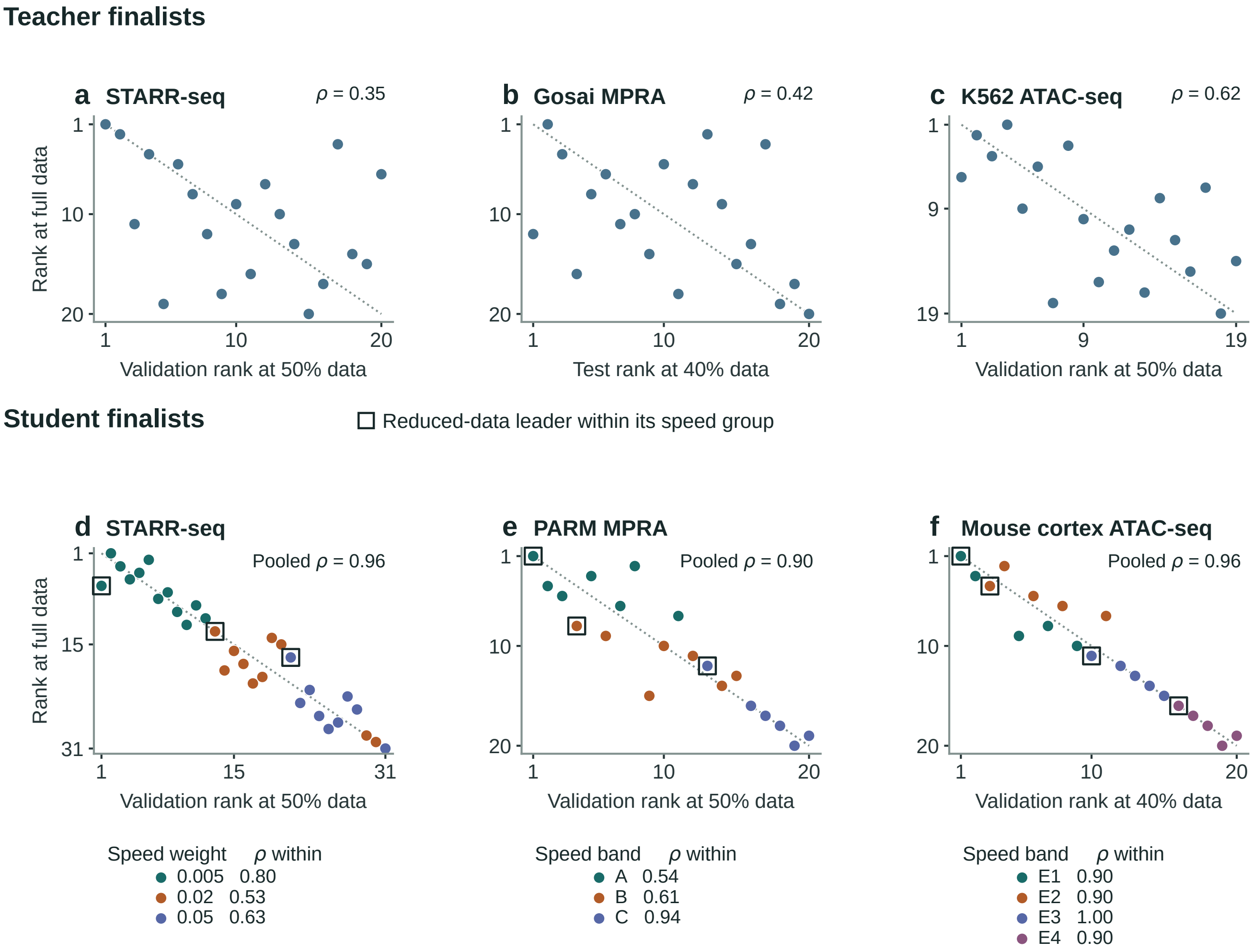



**How the rankings of selected designs changed with full-data training.** **a–c**, Ranks of the same teacher designs after training on a subset of sequences and on the full training set. Both ranks use validation scores in a and c. In STARR-seq the top two designs kept their ranks, but the seventeenth rose to third. In b, we ranked the Gosai models retrospectively on the test set after selecting them on validation data. **d–f**, Validation ranks of student designs at the two training budgets. Open squares mark the reduced-data leader within each speed group among the students refitted. Eight of the ten leaders remained first within their group at full data. The STARR-seq leader at speed weight 0.005 fell to sixth of twelve, and the cortex E2 leader fell to second of five. Rank 1 is best. The dotted diagonal marks unchanged ranks. We calculated Spearman correlations among the refitted designs. Teacher ranks use STARR-seq validation activity MSE under the original schedules (20 fits), Gosai mean test correlation across three cell types (20), and native K562 ATAC-seq validation score (19). Student ranks use STARR-seq validation activity MSE (31), PARM validation fidelity before and after augmented full-data training (20), and cortex validation accessibility before and after augmented full-data training, prior to final fine-tuning (20). In each student panel, colors identify the search group. The axes give ranks among all refitted students in that campaign. The legend gives the rank correlation within each group. STARR-seq groups used speed penalties of 0.005, 0.02 and 0.05 (12, 10 and 9 students). Ranking by activity MSE at both budgets gave a pooled correlation of 0.956. Using each band’s full search objective for the half-data ranks gave 0.933. PARM groups A, B and C had 7, 7 and 6 students. The four cortex groups each had 5. The pooled correlations also reflect differences between speed bands. The PARM and cortex refits changed augmentation as well as training-set size.

### Supplementary Figure 4.

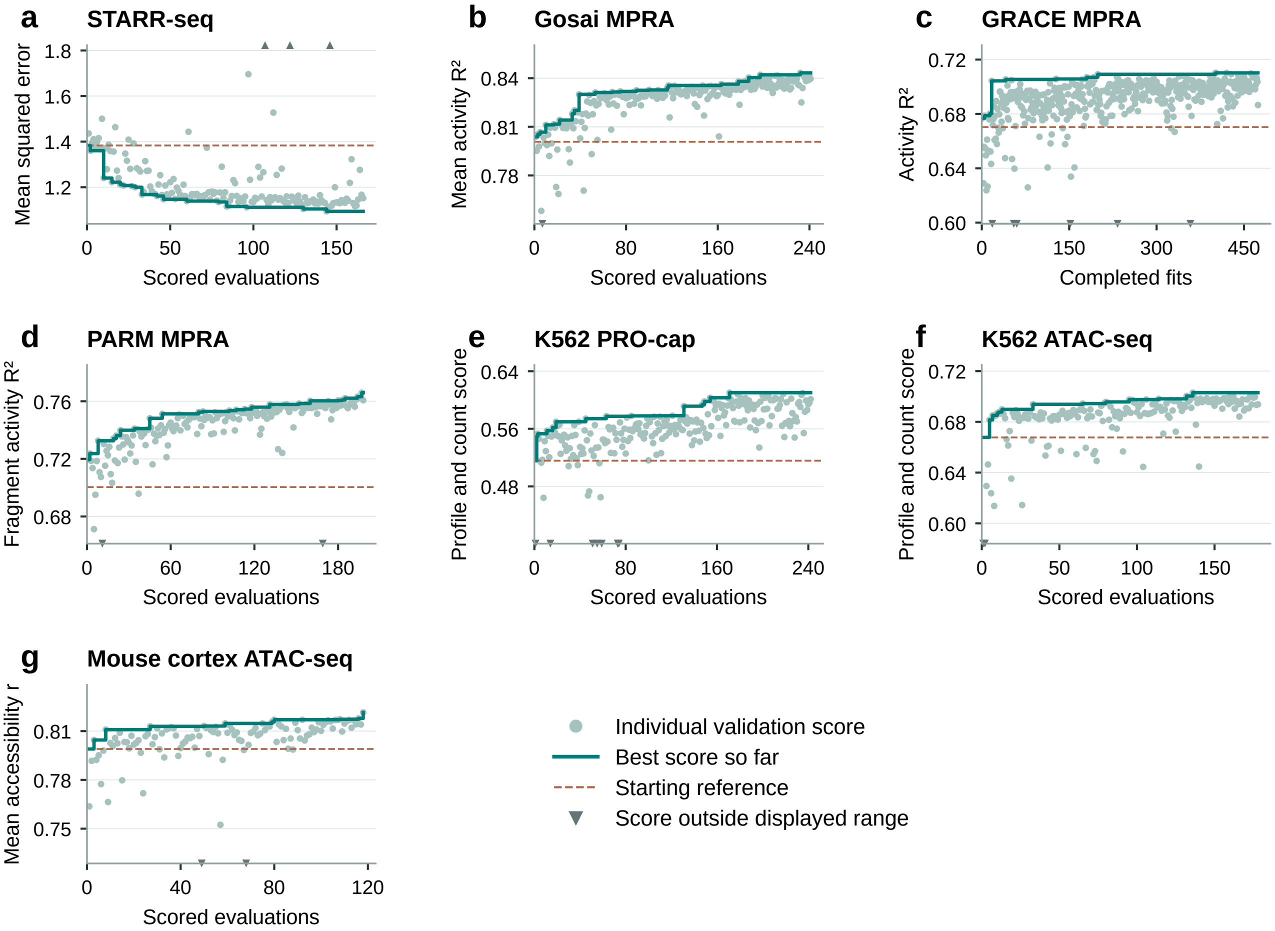


**Validation scores during the seven searches for sequence predictors. a–g**, Each dot represents one scored fit in the initial search for predictors. The solid line follows the best validation score available after each evaluation, including the starting reference. Panel c shows the 474 completed nonbaseline GRACE fits. Panel g includes five newly trained cortex pilot designs. The dashed line marks the starting score used to calculate the validation gain in Fig. 2c. Fig. 2d uses the reference predictors named in that panel. For example, we measured progress in GRACE relative to our refit but used released GRACE to ask when a design first surpassed the published predictor. All seven searches reached half their eventual validation gain within 40 fits. Triangles identify scores beyond the displayed range. Lower mean squared error indicates better predictions in a. Higher scores are better in b–g. Gosai, GRACE and PARM maximize activity $R^2$. PRO-cap combines profile correlation and count $R^2$. The K562 ATAC-seq objective also includes count $R^2$ over peaks and background windows. The cortex objective is mean correlation across 19 cell types on all validation peaks. The fractions of training data used in panels a–g were 50%, 40%, 100%, 100%, 100%, 50% and 40%, respectively.

### Supplementary Figure 5.

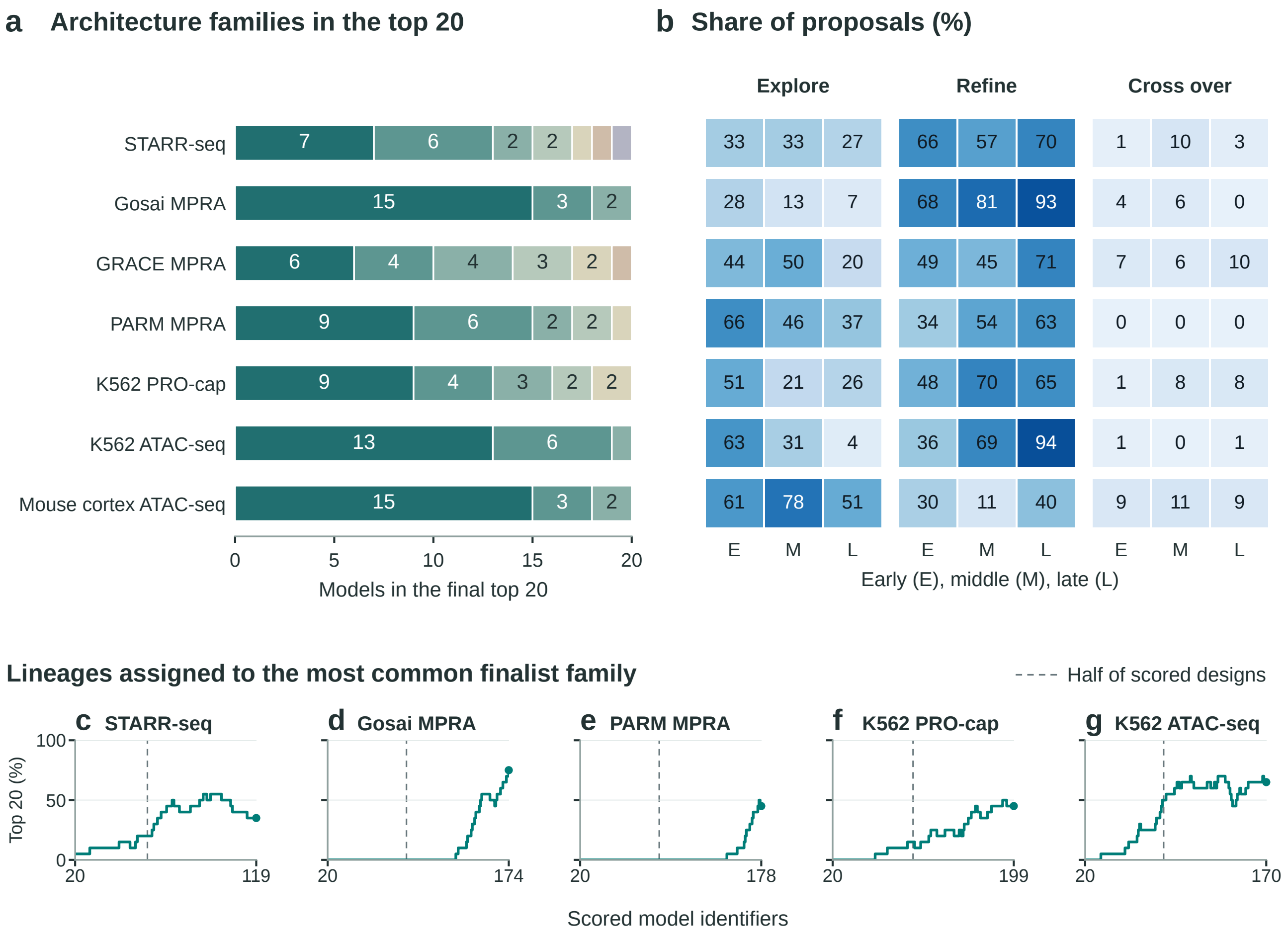


**Architectural composition and proposal strategy across seven searches.** **a**, Each bar shows 20 designs selected on validation, with one primary architecture family assigned to each design. A model can contain operations associated with several families. Segments order the assigned families by frequency. Shading denotes frequency rank within each task. Different tasks can have different families in the same position. The most common groups were gated state-space multilayer perceptrons in STARR-seq (7), multiscale networks with feature modulation in Gosai (15), spacing-based readouts in GRACE (6), reverse-complement Res2Net pyramids in PARM (9), paired directional towers in PRO-cap (9), multiscale Y-nets in K562 ATAC-seq (13) and selective-kernel convolutions in cortex (15). We counted each model identifier once. In Gosai, the 20 configurations refitted on the full dataset included 17 distinct models. **b**, Each cell gives the percentage of classified proposals allocated to a move within the early, middle or late third of the search. All cells use the same colour scale from 0 to 100%. Exploration introduces a new lineage, exploitation refines an existing one and crossover combines designs. For GRACE and cortex, the recorded new or novel, local and cross proposal modes define the categories. Each third has its own denominator. The source data include proposal classifications, exclusions, family assignments and the model identifiers in each running pool. Percentages describe the proposals made during each search, which could differ from the requested proportions. **c–g**, For each of five campaigns, we identified the most common architectural family among its final 20 models. At each earlier point we counted the leading models from lineages assigned to that family. An individual design could change architecture within a lineage. The curves begin when 20 distinct model identifiers have scores. Dashed lines mark half the final number of distinct scored designs. In Gosai and PARM these lineages first entered the top 20 after that point. In K562 ATAC-seq they already accounted for half the top 20.

### Supplementary Figure 6.

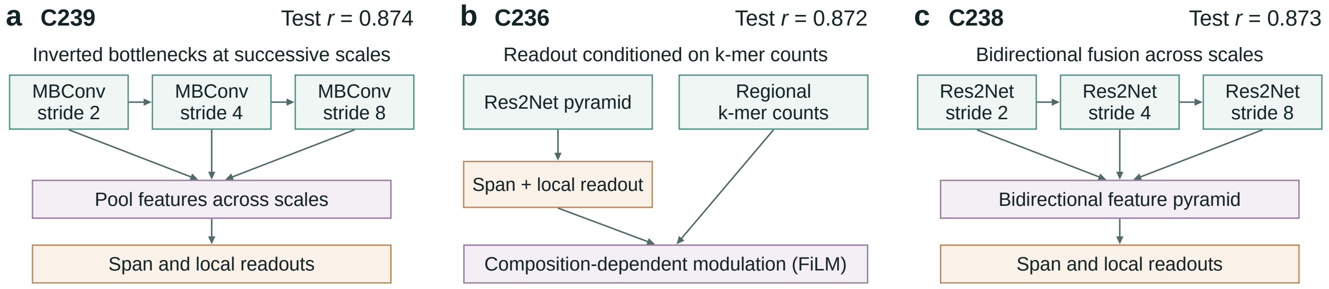


**Three promoter models with similar test correlations.** The top three models appear in order of validation $R^2$ (0.7660, 0.7632 and 0.7631). Each panel reports Pearson’s $r$ between predicted and measured activity of held-out K562 promoter fragments. **a**, C239 used depthwise convolutions at successive resolutions. **b**, C236 used regional $k$-mer counts to modulate the output of a dilated residual network. **c**, C238 combined features in both directions across resolutions (Supplementary Note 4, PARM campaign).

### Supplementary Figure 7.

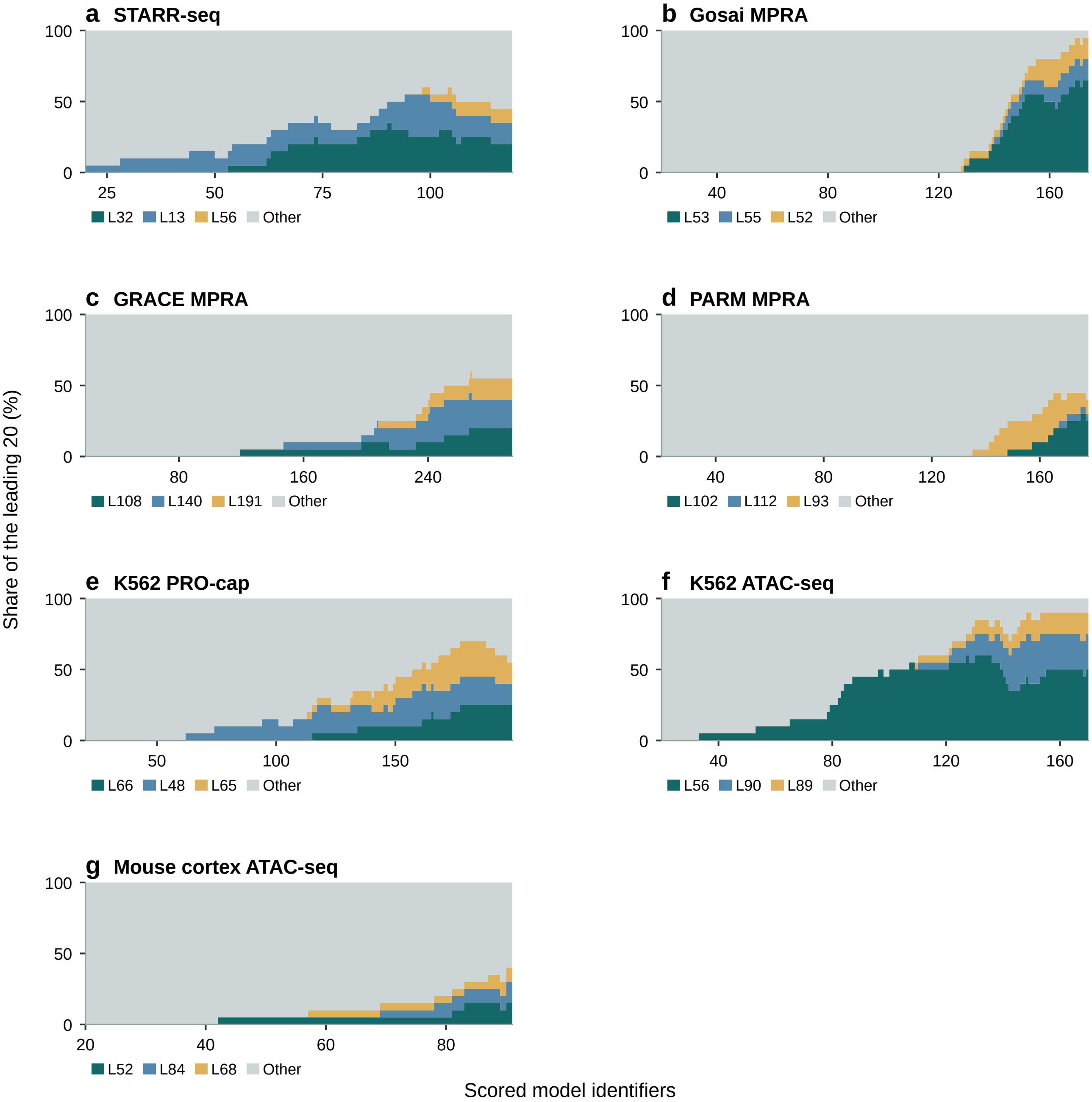



**Representation of lineages among the 20 leading designs during each search. a–g**, As each search progressed, we updated the list of 20 distinct model identifiers with the highest validation ranks. We identified the three most frequent lineages in the final top 20 and traced their representation back through the search. In both Gosai and PARM, none of these three lineages had a design in the top 20 when half the distinct designs had been scored. Colors give their final frequency rank within each campaign. Gray includes all other lineages, including some that led earlier in the search. A lineage records descent and can include more than one architecture. The horizontal axes count distinct scored designs, starting at 20. For repeated fits, each model contributes its best score to date. For GRACE and mouse cortex we included scored search proposals with recorded model identifiers and lineages, ordered by finish time. The GRACE pool includes 29 early-stopped fits with scores. The other panels use the archived running pools. At each count of distinct model identifiers the last available ranking is shown. Ties use the lineage order in the source table.

### Supplementary Figure 8.

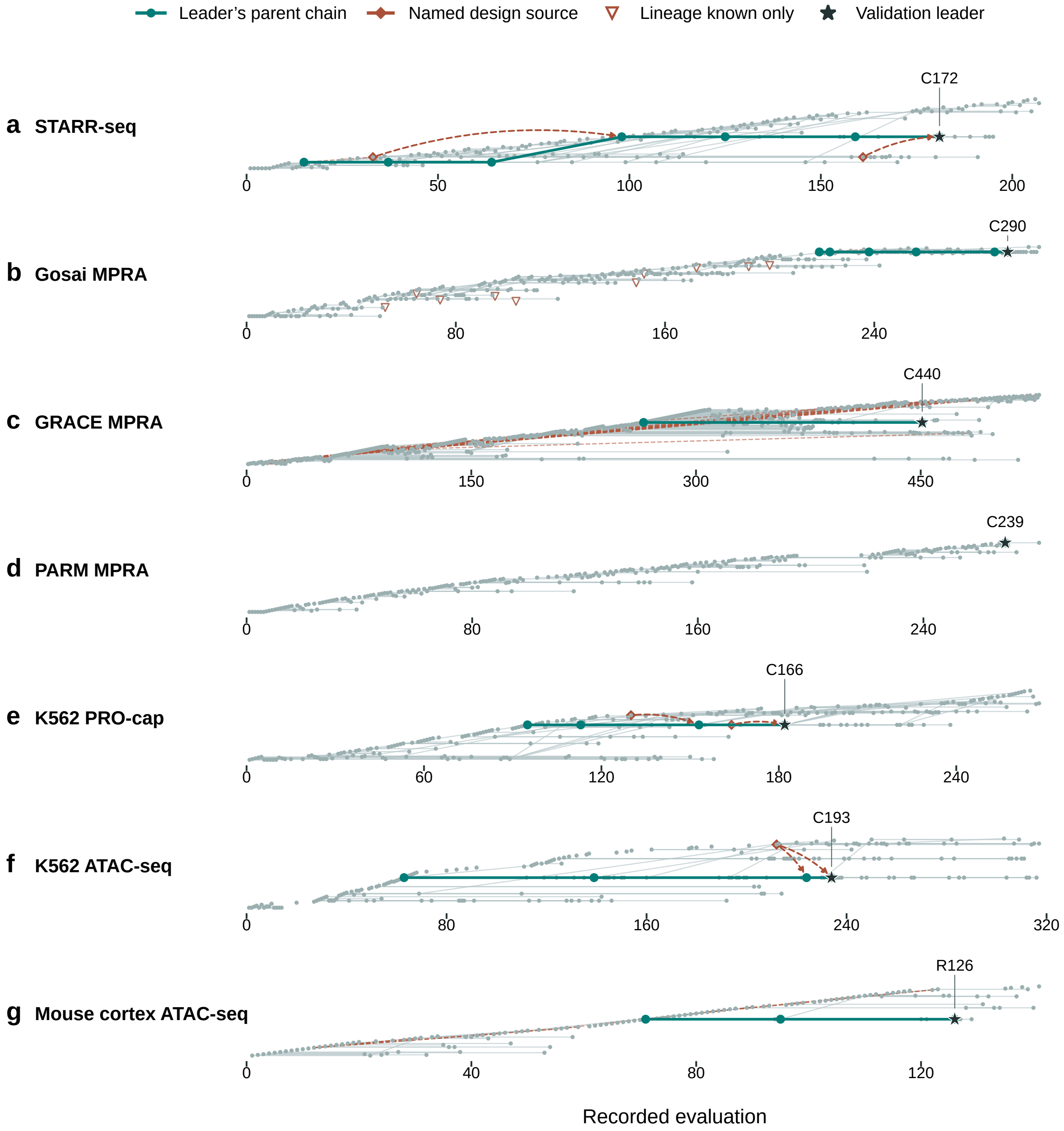


**Ancestry of the leading validation model in each search. a–g**, Each strip follows a search in order of recorded evaluation, including attempts without a score. Vertical position identifies lineages in order of first appearance. Scores are shown in Supplementary Fig. 4. Grey points and links show candidate evaluations and recorded parents. Teal circles trace successive recorded primary parents of the starred validation leader. Dashed links show recorded secondary contributions. In STARR-seq, C172 inherited six gated blocks from C150, which had never led the search, and the input layers and pooling from the previous leader, C152. Additional transfers identified in the original proposals include C121 to C144 and C154 to C166 in PRO-cap, and C173 to C183 and C193 in K562 ATAC-seq. Open triangles mark the receiving evaluation when only the source lineage is recorded. Traces stop at the earliest recorded parent. No primary-parent path is shown for the PARM leader C239. The GRACE panel follows C440, the representative selected from two tied designs. R126 led the mouse cortex subset search. Full-data fitting and fine-tuning could change the final selection.

### Supplementary Figure 9.

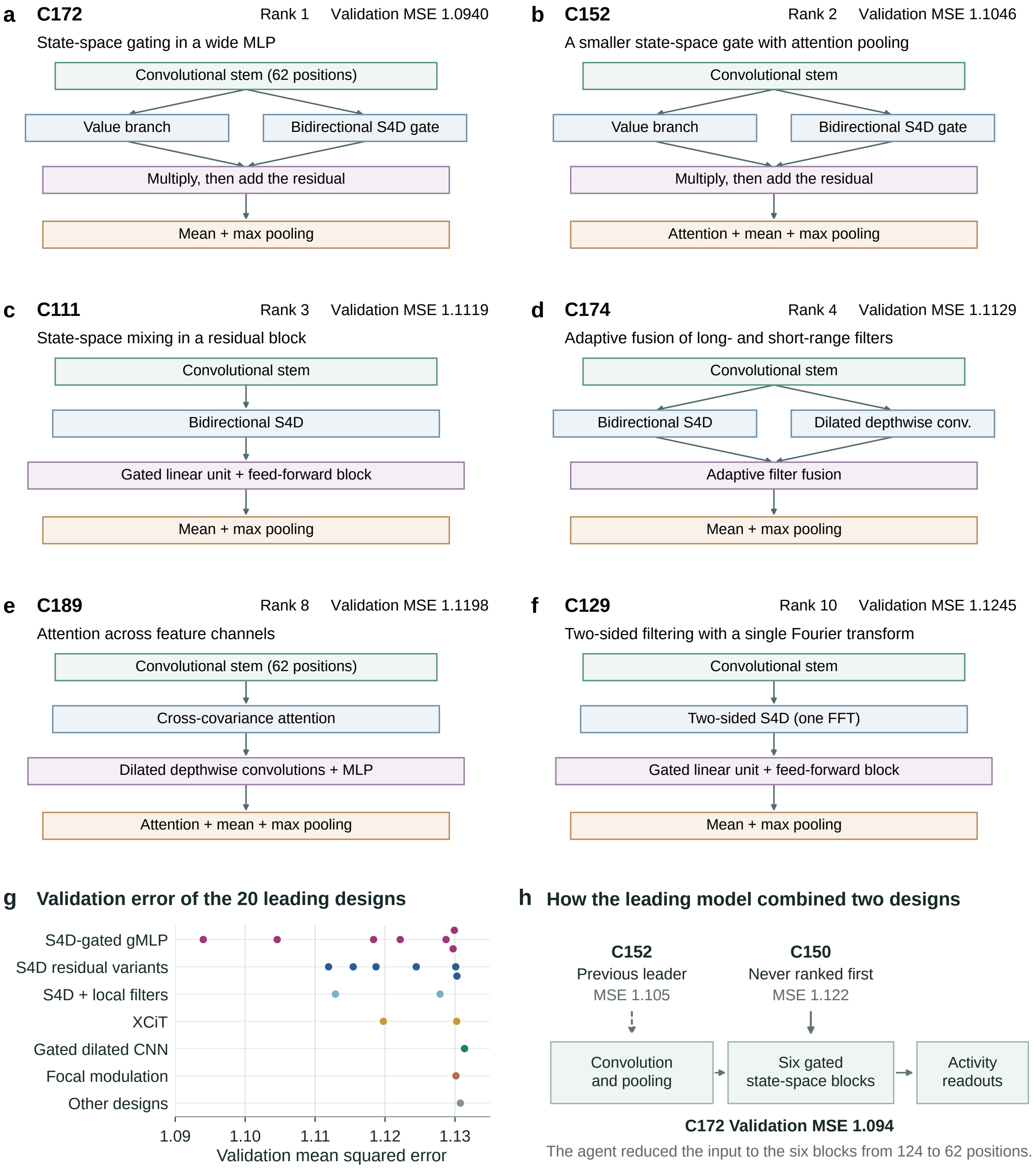



**Architecture and validation error in the STARR-seq search. a–f**, Six of the ten leading networks illustrate how the models processed sequence features after the initial convolutions. The diagrams show the main operations within a block. We ranked distinct networks by mean squared error (MSE) on the developmental and housekeeping validation measurements after training on half the training sequences. Ranks use unrounded scores. S4D denotes a diagonal state-space layer, MLP a multilayer perceptron and FFT a fast Fourier transform. **g**, Each point gives the best validation score for one of the 20 leading networks. C174 and C192 used the same network with different training schedules and count once here. Fifteen networks used S4D layers. Even the gated dilated convolutional network C159, which ranked twentieth (MSE 1.131), recovered most of the improvement of C172 (1.094) over DeepSTARR (1.383). **h**, In revising C150, the agent kept its six gated state-space blocks and borrowed the initial convolutions and pooling from C152, the current leader. Both designs belonged to the same architectural family. The agent also adopted C152’s input noise and training schedule. The resulting network, C172, had the lowest validation error.

### Supplementary Figure 10.

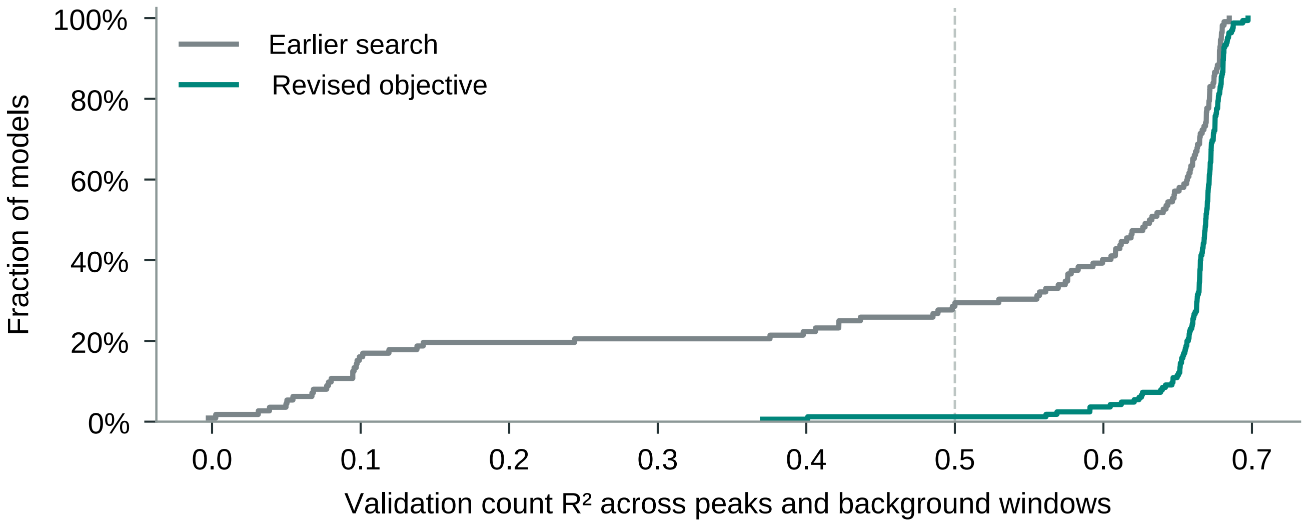


**What changed when we scored accessibility outside K562 peaks?** We rescored all available checkpoints from the second and third searches on the same validation regions. We pooled peaks and background windows. Each curve gives the fraction of checkpoints with count $R^2$ at or below the value on the horizontal axis. We added the pooled term during the second search and used it throughout the third. The fraction below $R^2 = 0.5$ (vertical line) fell from 32 of 112 checkpoints to two of 165 (Supplementary Note 6, K562 ATAC-seq campaign).

### Supplementary Figure 11.

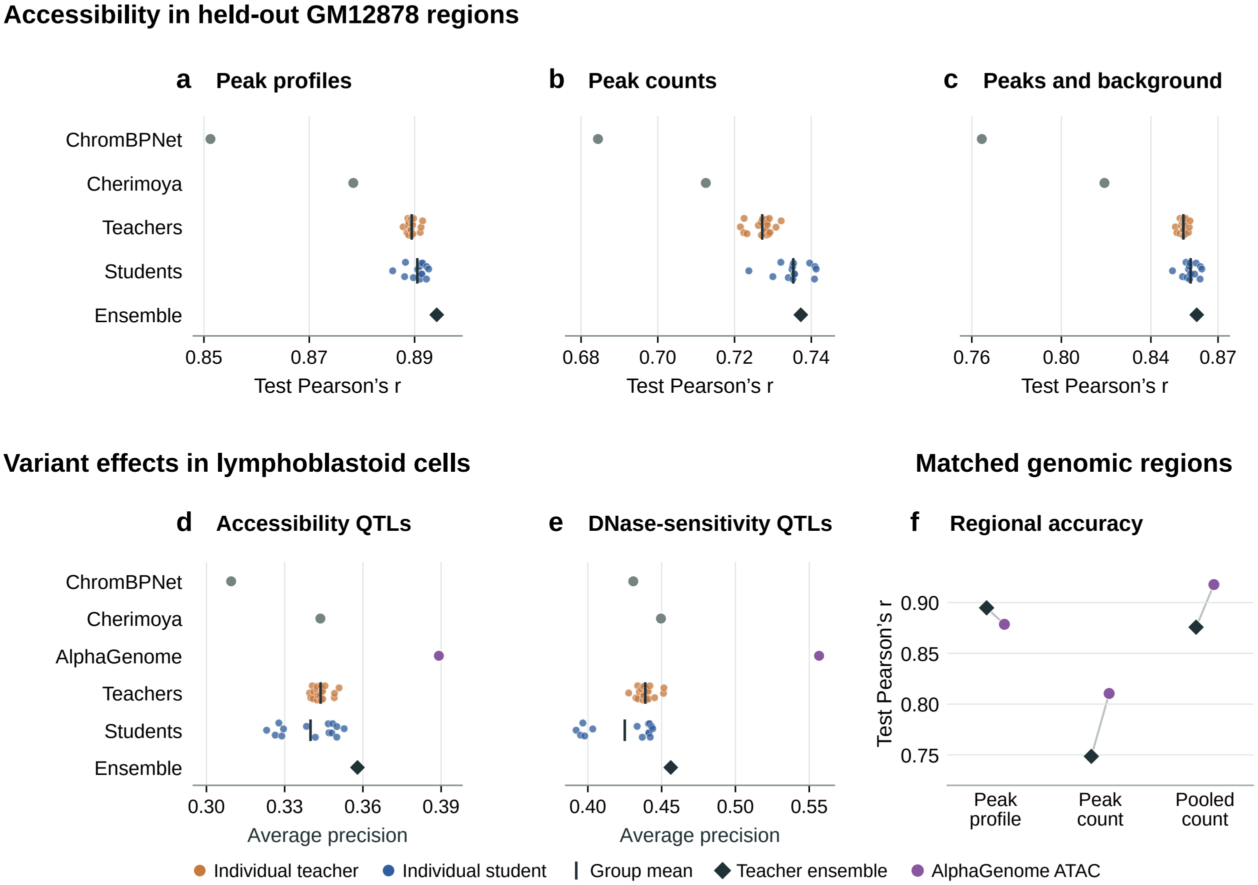



**Accessibility in GM12878 and variant effects in lymphoblastoid cells.** **a,b**, Mean within-peak profile correlation and across-peak log-count correlation on 62,929 held-out GM12878 peaks. **c**, Log-count correlation across the same peaks pooled with 62,929 non-peaks. The 19 teacher designs were trained from scratch on GM12878 measurements. Fourteen students were distilled on the resulting ensemble using the initialization and training recipe from their K562 searches. **d,e**, Average precision on the DART-Eval panels for distinguishing variants associated with chromatin accessibility (11,068 variants and 197,804 controls) or DNase sensitivity (560 variants and 26,813 controls) in lymphoblastoid cells [S13, S14, S15]. Models were applied without fitting to variant labels. Dots denote individual models. Vertical ticks give the mean for each group of teacher or student fits. Dark diamonds denote the 19-teacher ensemble. Grey points mark ChromBPNet and Cherimoya. All 14 students surpassed Cherimoya on the three regional correlations. Seven surpassed it for accessibility variants and none for DNase-sensitivity variants. **f**, Regional correlations for the ensemble and AlphaGenome on the same GM12878 windows. We restricted both evaluations to central intervals also held out during pretraining of an available AlphaGenome fold. Profile and peak-count correlations use 42,355 peaks. The pooled count correlation also includes 44,847 non-peaks. The ensemble gave a higher correlation for the distribution of ATAC-seq signal within peaks. AlphaGenome gave higher correlations for differences in abundance across regions on both sets of windows.

### Supplementary Figure 12.

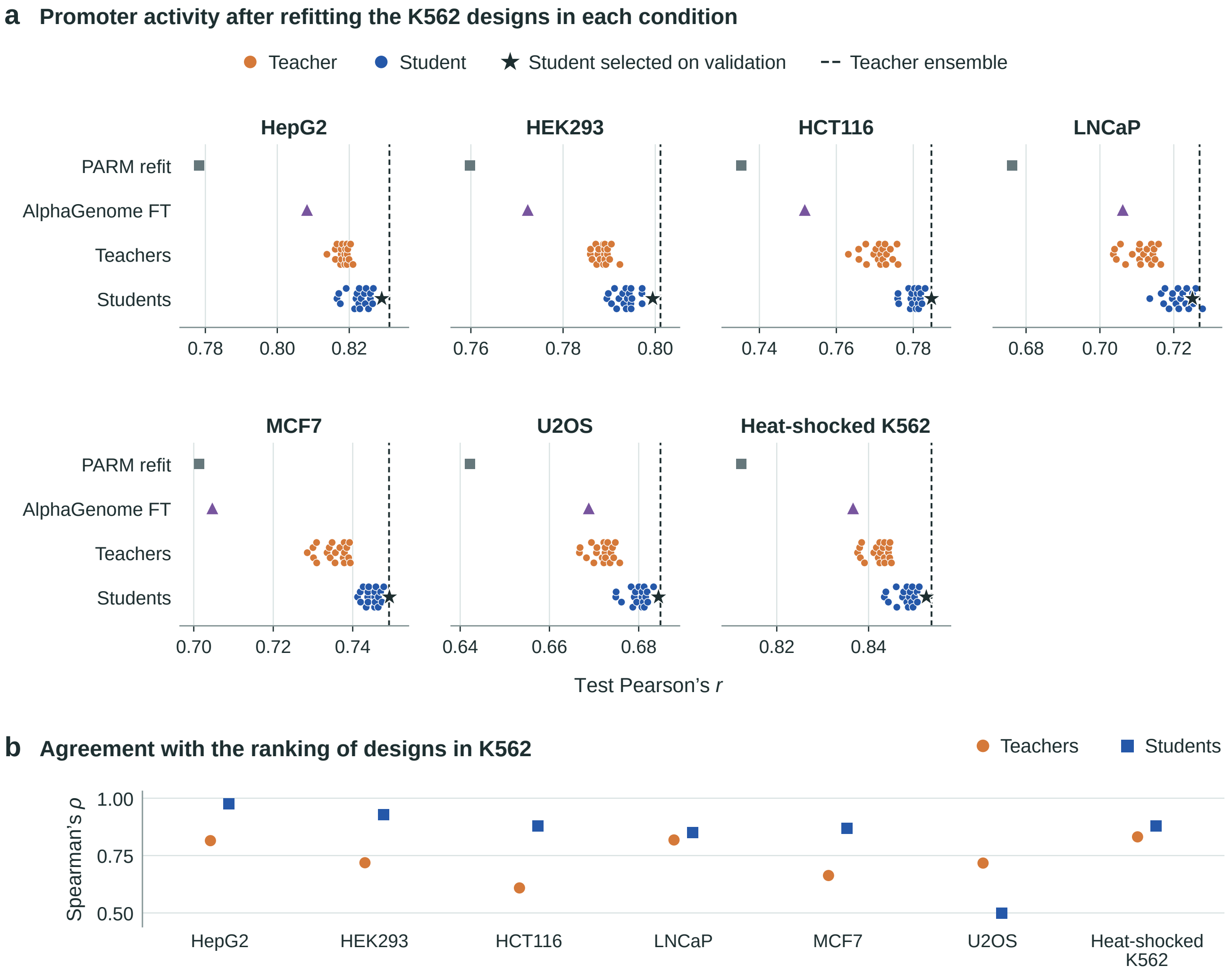


**Transfer of promoter architectures and training procedures to new conditions.** **a**, We refitted the 20 teacher designs selected in K562 on promoter measurements from six other cell lines and from K562 after heat shock. In each condition we trained the same 20 student designs to predict the outputs of the refitted ensemble. We kept the architectures and hyperparameters fixed and ran no further searches. Each dot represents one fit. A star marks the student selected on validation data in that condition. Dashed lines show the test correlation of the ensemble. In all seven conditions the selected student came within 0.003 of its ensemble. Squares and triangles show PARM and the AlphaGenome encoder, respectively, after fitting to the target condition. Axis limits vary by condition. **b**, We ranked the same designs by test correlation in K562 and in each target condition and calculated Spearman correlations separately for teachers and students. The student ranks agreed most closely with those in K562 for HepG2 and least closely for U2OS. Supplementary Fig. 17d evaluates the original K562 ensemble in HepG2 with its weights fixed.

### Supplementary Figure 13.

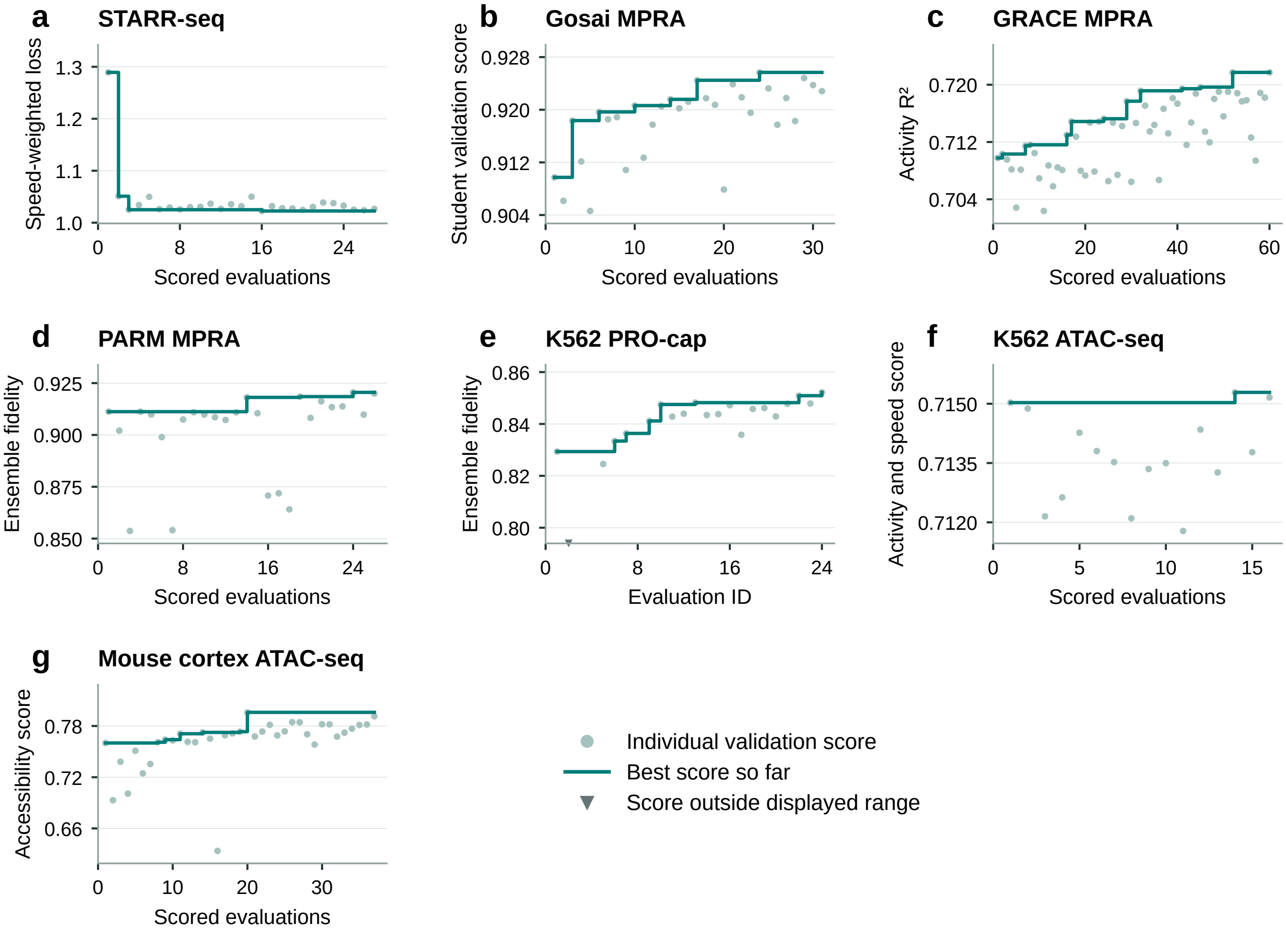



**Validation scores during the search for students in one speed group per task. a–g**, Each panel follows one speed group. For Gosai we show the 2.5-fold group here and the validation leader across all four groups in Supplementary Table 3. Dots give validation scores and lines track the best score in each group. Even when we trained students to reproduce the ensemble, we could select them by how well they predicted the measurements. Lower scores are better in a and higher scores are better in b–g. Triangles mark off-scale observations. **a**, STARR-seq minimizes a speed-weighted validation loss. **b**, The Gosai tier allowed 2.5 times the inference time of MPRA-LegNet and scored activity accuracy and fidelity to teacher spread. **c**, The fast GRACE band used measured activity $R^2$. **d**, The PARM half-data band scored agreement with the mean and spread of the ensemble predictions. **e**, The teacher-speed PRO-cap band scored agreement on mean and spread for profiles and counts. Recorded evaluation IDs retain gaps. **f**, The slow K562 ATAC-seq band used activity and speed subject to a minimum fidelity to teacher spread. **g**, The first revised cortex band scored a weighted average of accessibility on specific and all peaks. Its history includes the score recovered for R23. The horizontal axes follow the order of evaluations within each group.

### Supplementary Figure 14.

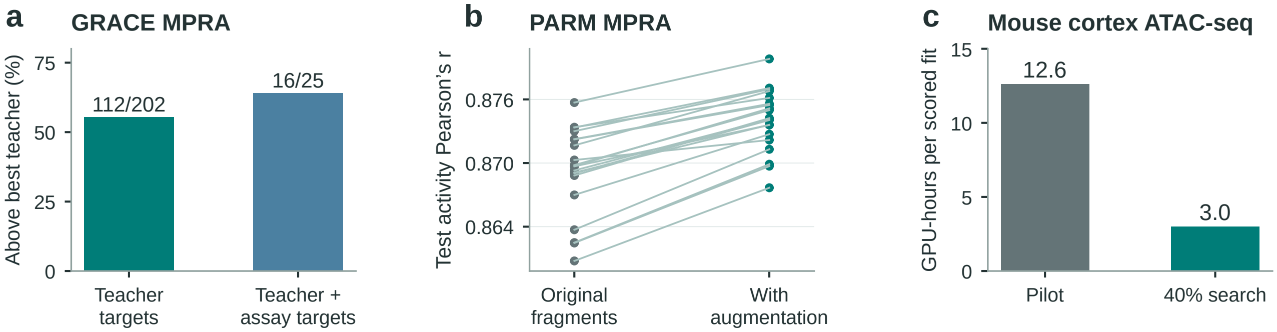


**Student supervision, augmentation and training cost in three campaigns.** **a**, Of 202 GRACE students trained on teacher predictions alone, 112 exceeded the best test $R^2$ among the 20 validation-selected teachers. Of 25 students that also used measured activity, 16 did so. We grouped the fits retrospectively by their training loss. The groups contain different designs. Three of the 25 mixed-label fits still used measured activity after the investigator restricted the loss to ensemble targets. **b**, Paired full-data fits of 20 PARM student architectures, supervised by the same teacher ensemble. Adding four perturbed sequences per fragment with targets supplied by the ensemble improved test correlation for all 20 designs (median gain 0.0049). **c**, Allocated GPU-hours per scored mouse cortex student fell from 12.6 in the pilot to 3.0 in the 40% search. The latter used cached ensemble labels during search and reserved teacher-labelled augmentation for the finalists. These totals exclude offline target generation and finalist refits. The two stages also differed in hardware and training time per fit. Only panel b compares the same designs under both training procedures.

### Supplementary Figure 15.

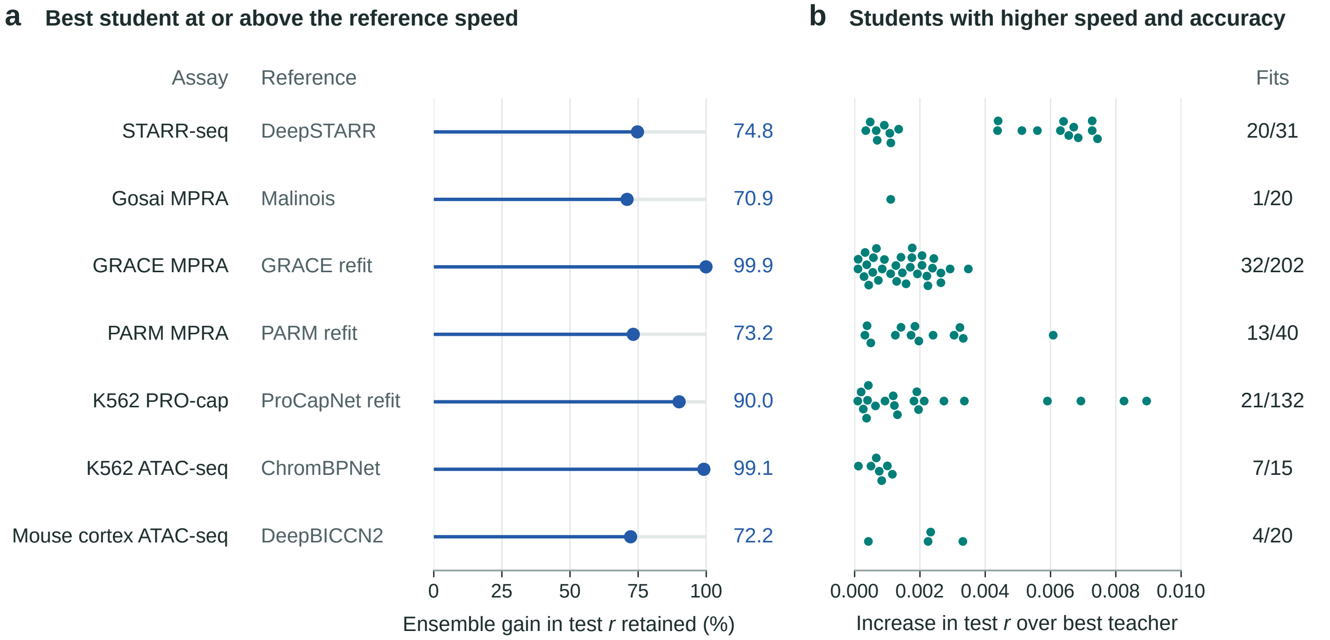



**Student accuracy at the inference speeds of reference predictors and individual teachers.** **a**, For each task we considered students that could make at least as many predictions per second as the reference predictor. We took the highest test correlation among these students and calculated the percentage of the ensemble's gain over the reference that it retained, $100(r_{\text{student}} - r_{\text{ref}})/(r_{\text{ensemble}} - r_{\text{ref}})$. The fraction retained ranged from 70.9% in Gosai to 99.9% in GRACE. **b**, We compared each student with the member of its teacher ensemble that had the highest test correlation. Each dot shows a student that exceeded this teacher in both test correlation and inference speed. Vertical offsets separate overlapping observations. Counts give the number of qualifying fits out of all full-data student fits included for that assay. At least one student met both criteria in every assay. In GRACE, 32 of 202 students surpassed the best ensemble member (C376, $r = 0.8212$) on both measures. None surpassed the most accurate model in the full search (C467, $r = 0.8251$) on both. Both comparisons use test results retrospectively. The students in a and b can differ from the examples in Supplementary Table 3. We excluded GRACE fits trained on a mixture of measured and ensemble targets. For PARM we included only the 40 paired refits of 20 designs trained with and without augmentation. DeepSTARR used one sequence orientation. Supplementary Table 3 defines the correlations and gives the timing protocols.

### Supplementary Figure 16.

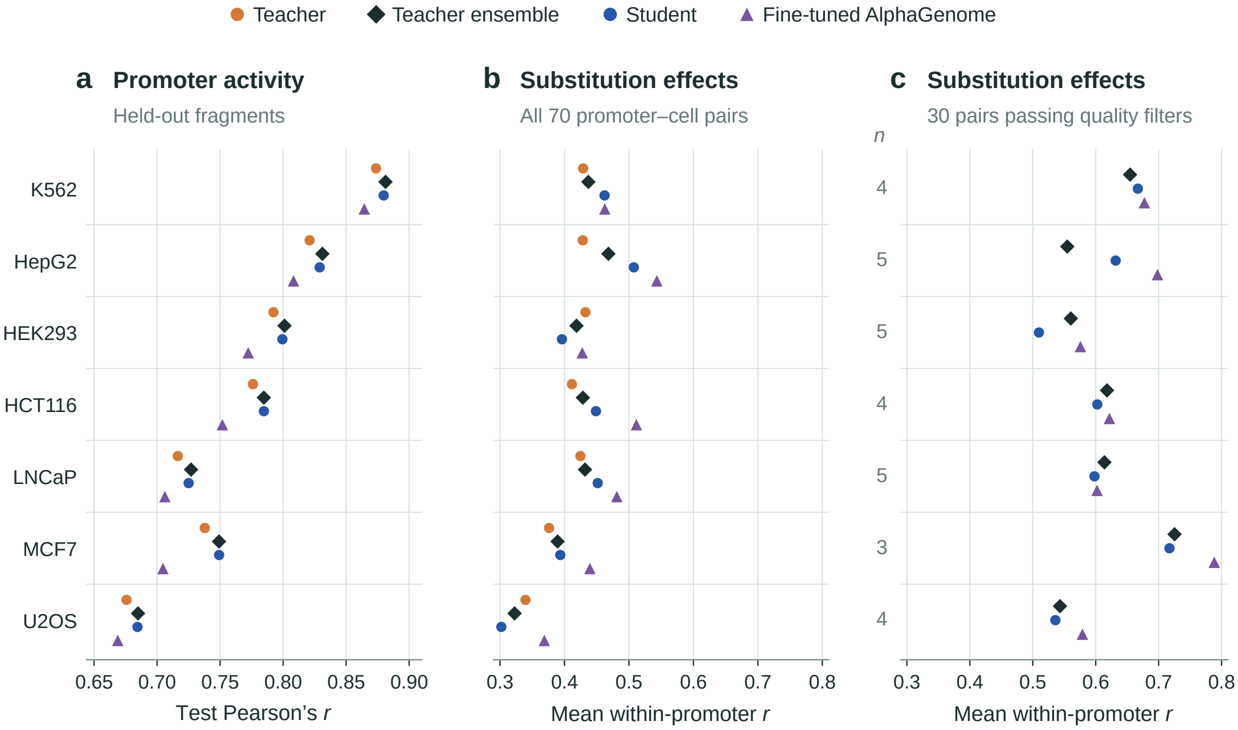


**Promoter activity and substitution effects across seven cell lines.** **a**, Test correlations for promoter fragments. We carried the teacher and student architectures and training settings selected in K562 into six other cell lines. We refitted the models using fragment measurements in each cell line and selected individual teachers and students on validation data without another search. We fine-tuned the AlphaGenome encoder on the same task. The ensemble predicted fragment activity more accurately than the encoder in all seven cell lines. **b**, We evaluated the same models on the 5,847 distinct substitutions measured in ten promoters by Barbadilla-Martínez and colleagues [S5]. We calculated the Pearson correlation between predicted and measured effects within each promoter and averaged the ten correlations in each cell line. **c**, The same calculation restricted to the 30 promoter–cell pairs that passed the original study’s quality filters. The number of retained promoters ($n$) varies by cell line. Paired scores were available for the ensemble, student and fine-tuned encoder. On these pairs the order reversed in six cell lines. Only in LNCaP did the ensemble retain the higher correlation. We withheld substitution effects from training and model selection. Some promoters overlap loci in the fragment library (Supplementary Note 4).

### Supplementary Figure 17.

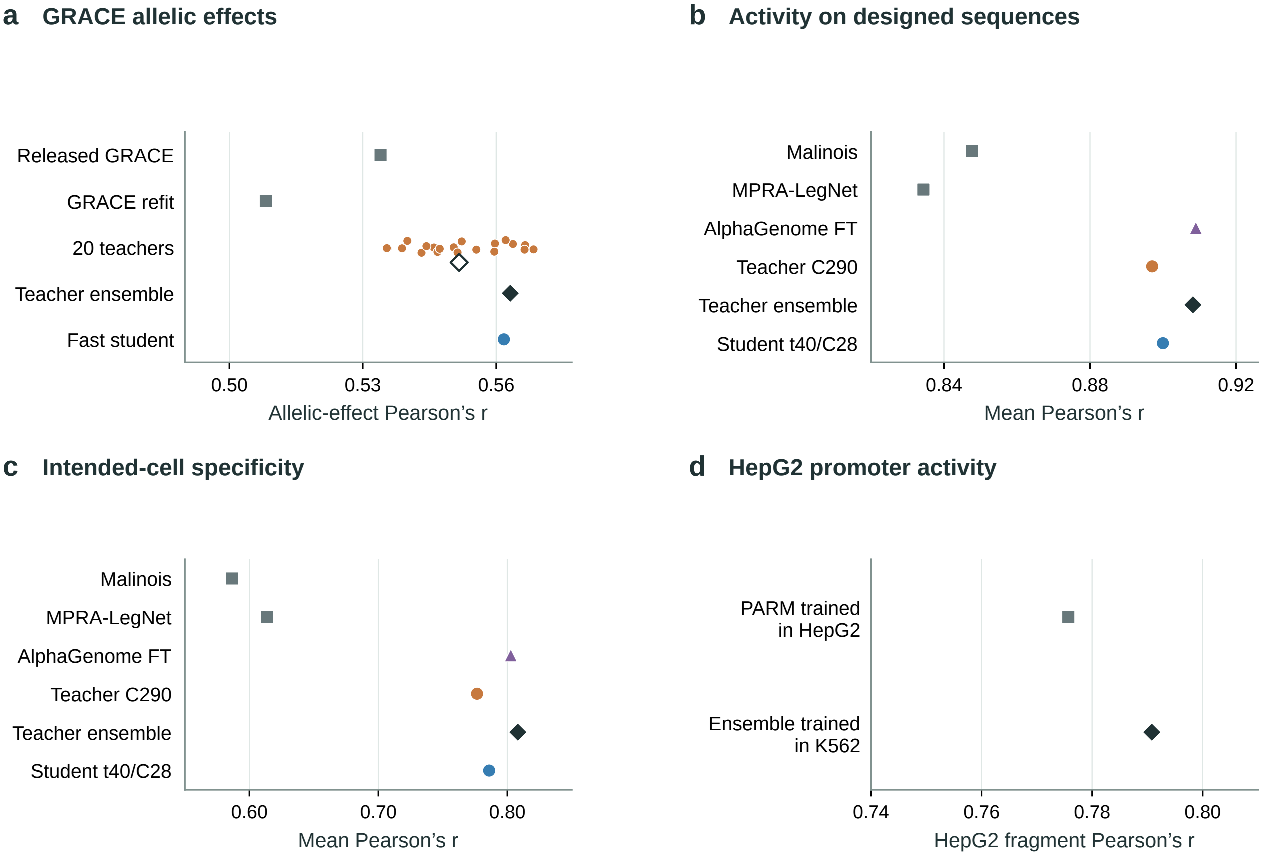


**Evaluation on new measurements with frozen model weights.** **a**, Correlation with measured allelic effects across all 1,713 retained biallelic variants in the B-cell reporter assay of Fu and colleagues [S16]. Released GRACE and its matched refit are shown separately. The leading student (C69) and teacher (C440) on GRACE validation data reached $r = 0.562$ and 0.567, respectively, compared with 0.563 for the ensemble. Orange dots show the 20 individual teachers and the open diamond marks their mean correlation. **b,c**, Gosai and colleagues assayed sequences designed with Malinois in three cell types [S3]. We evaluated activity and target-cell specificity on 93,435 designed oligos from their OL46 library. Selection with Malinois can favor sequences for which it overestimates activity in the intended cell type. Comparing the models as design tools would require assaying sequences chosen by each. Panel b averages activity correlations across cell types, using all designs for each cell type. In c, specificity is activity in the intended cell type minus mean activity in the other two. We averaged the correlations calculated within each intended cell type. We used the same validation leaders, teacher C290 and student t40/C28, as in the variant comparisons (Supplementary Table 5). **d**, The frozen K562 ensemble predicted HepG2 fragment activity more accurately than the released PARM ensemble trained in HepG2 ($r = 0.791$ and 0.776, respectively). Activities in the two cell lines themselves correlated at 0.83. For the K562 designs refitted on HepG2 data, see Supplementary Fig. 12a.

### Supplementary Figure 18.

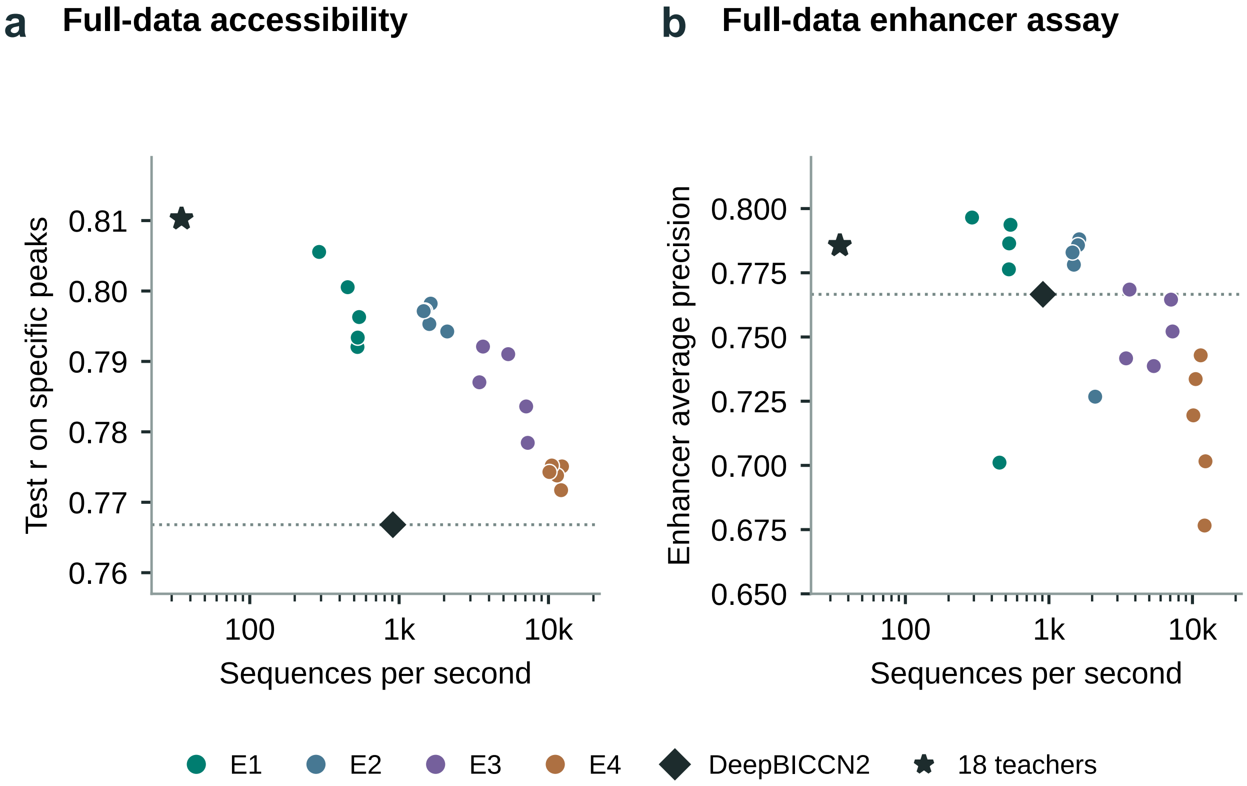



**Could the fastest students match DeepBICCN2 on both genomic accessibility and enhancer targeting?** We evaluated the same 20 students after full-data training and specialization. **a**, Mean correlation across 19 cell types on specific test peaks. All 20 students surpassed DeepBICCN2. **b**, Mean average precision on the enhancer panel used in student selection. Nine students surpassed DeepBICCN2. The five fastest all fell short. Colors denote the original speed bands. The star marks the 18-teacher ensemble. The diamond combines accuracy of released DeepBICCN2 with throughput of its PyTorch implementation. Dotted lines mark its scores. We timed all models on a V100 (Supplementary Note 7, CREsted campaign).

### Supplementary Figure 19.

#### a How the selection loss uses the sampling rule

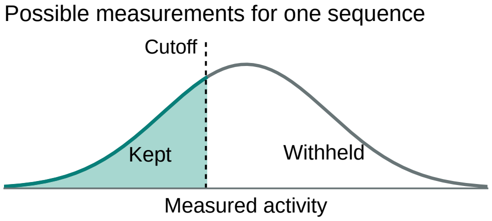


The loss scores a retained measurement against the part of the predicted distribution that could enter training.

$$\text{Loss} = -\log\left[\frac{p(y \mid x)\, P(\text{kept} \mid y)}{P(\text{kept} \mid x)}\right]$$

$x$, sequence  $y$, measured activity

With complete tail removal, the shaded area gives $P(\text{kept} \mid x)$.

#### b Prediction error on extreme test sequences

Lower mean squared error is better within each row. Dots show three training runs per bar.

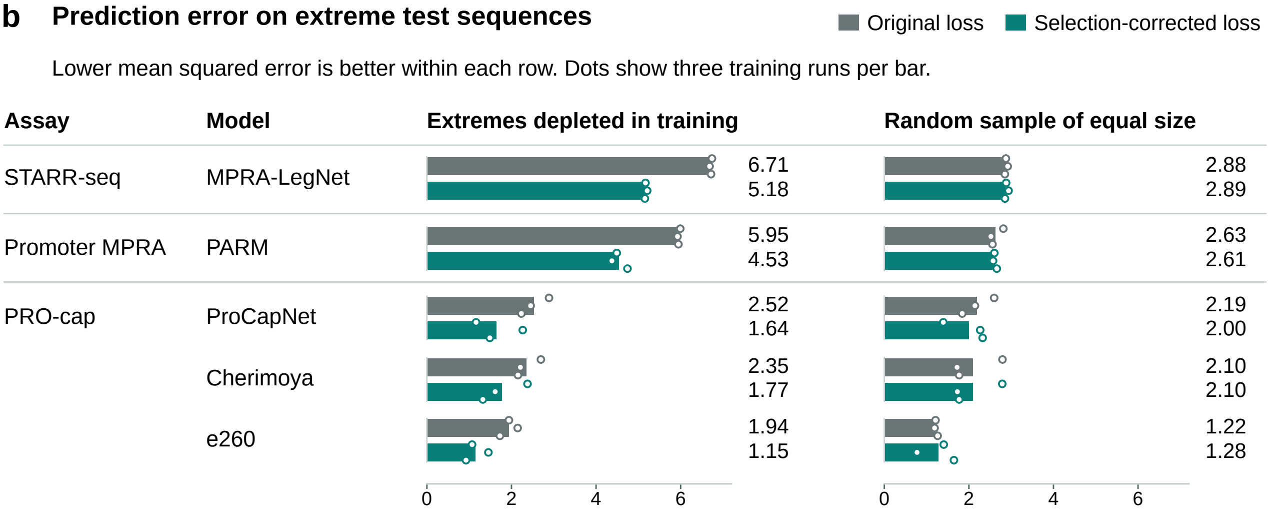


**How well did the selection correction transfer to other assays?** a, Shading gives the probability of inclusion after upper-tail removal. We fitted the conditional likelihood with a small positive floor on relative retention. b, Test MSE after removing both tails in STARR-seq or the top decile in promoter MPRA and PRO-cap, with size-matched random controls. Bars show means over three seeds (dots) on matched test sets. The corrected fits lowered error in every paired comparison after depletion. On random samples the differences were small or varied in direction. For PARM we replaced Poisson loss with corrected squared error. Without plain squared error, we could not isolate the effect of the correction. For PRO-cap only the count loss changed. Teacher e260 (C237) led on validation after refitting (Supplementary Note 14, Selection loss campaign).

### Supplementary Figure 20.

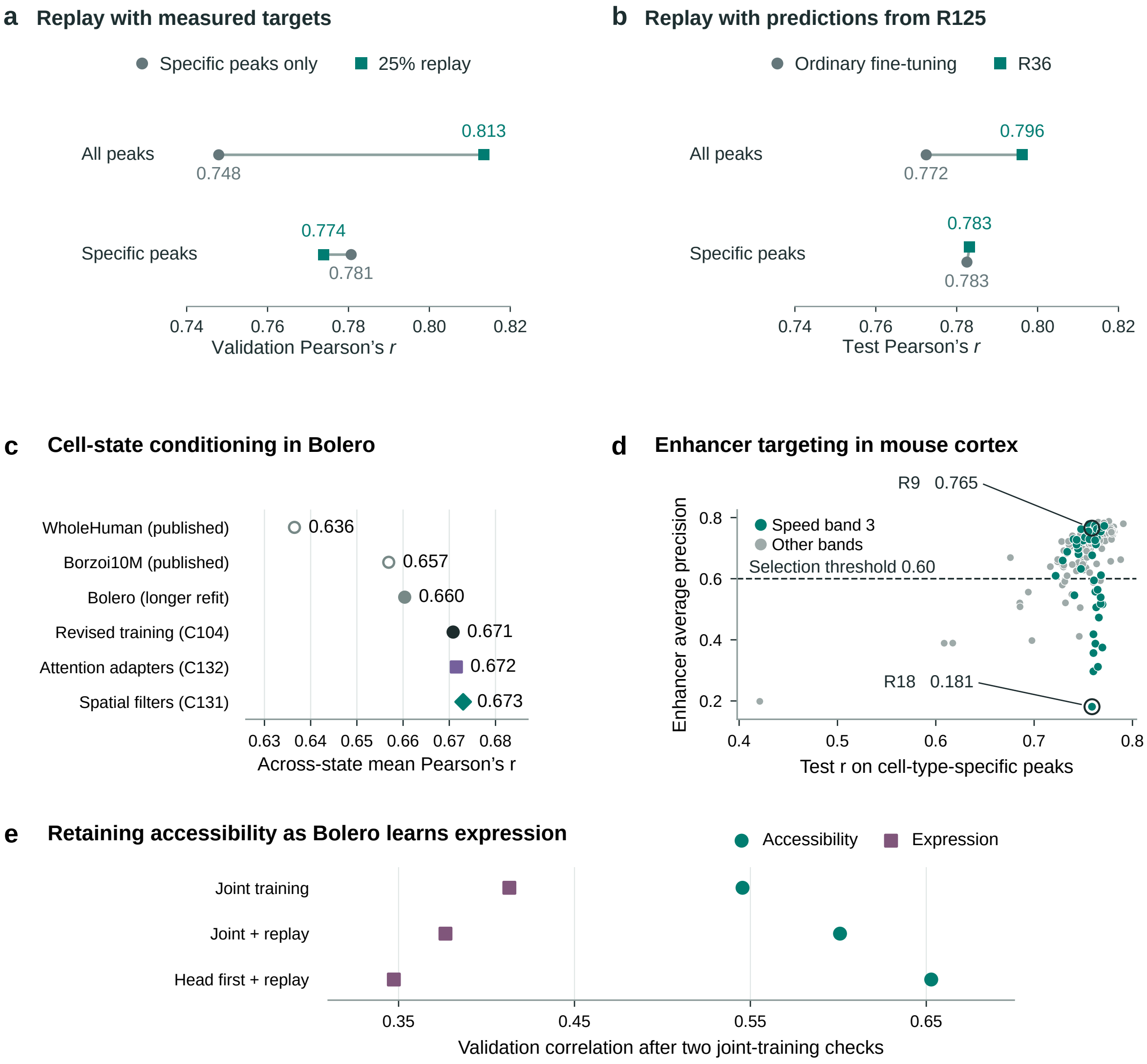



**Retaining accessibility predictions during fine-tuning and assessing cell specificity.** **a**, We fine-tuned the mouse cortex model R125 on cell-type-specific peaks, either alone or with 25% broadly sampled peaks and their measured labels. We selected both checkpoints on specific validation peaks. Including the broader sample improved validation correlation across all peaks and slightly reduced it on specific peaks. **b**, In a subsequent search from the same R125 checkpoint, we selected a training procedure (R36) that used a frozen copy of R125 to supply targets on broadly sampled peaks (Supplementary Fig. 21a). On test chromosomes R36 improved the all-peak correlation over ordinary fine-tuning. Both scored 0.783 on specific peaks to three decimal places. **c**, Bolero accessibility predictions on the 60% most variable HumanBrainDev test peaks. We averaged correlations across cell states with and without the reference track. Open circles mark the published WholeHuman and Borzoi10M models. We trained the other four models on HumanBrainDev alone. We obtained similar correlations with cell-state-dependent attention (C132), spatial filtering (C131) and Bolero’s original conditioning with revised training (C104). Extending the initial refit alone raised its correlation from 0.638 to 0.660. Training settings differed across these single fits, and test scores informed our decision to resume C131 (Supplementary Note 9). **d**, We ranked 171 enhancer vectors by predicted specificity for each of 17 cortical cell types and calculated average precision against in vivo annotations [S8, S17]. Each point represents one of 174 students. The vertical axis shows mean average precision across cell types. R9 and R18 in speed band E3 both reached an accessibility correlation of 0.759. On the enhancer panel R9 scored 0.765 and R18 scored 0.181. After inspecting the enhancer results, we required a mean average precision of at least 0.60 to advance students. **e**, Bolero accessibility and expression correlations after two joint-training checks on 64 validation windows and 64 validation genes, respectively. For replay, the starting accessibility model supplied targets. Training the new layers first and then updating shared weights more slowly with replay preserved more of the accuracy on accessibility at this early check. Expression predictions improved with further training (Supplementary Fig. 23).

### Supplementary Figure 21.

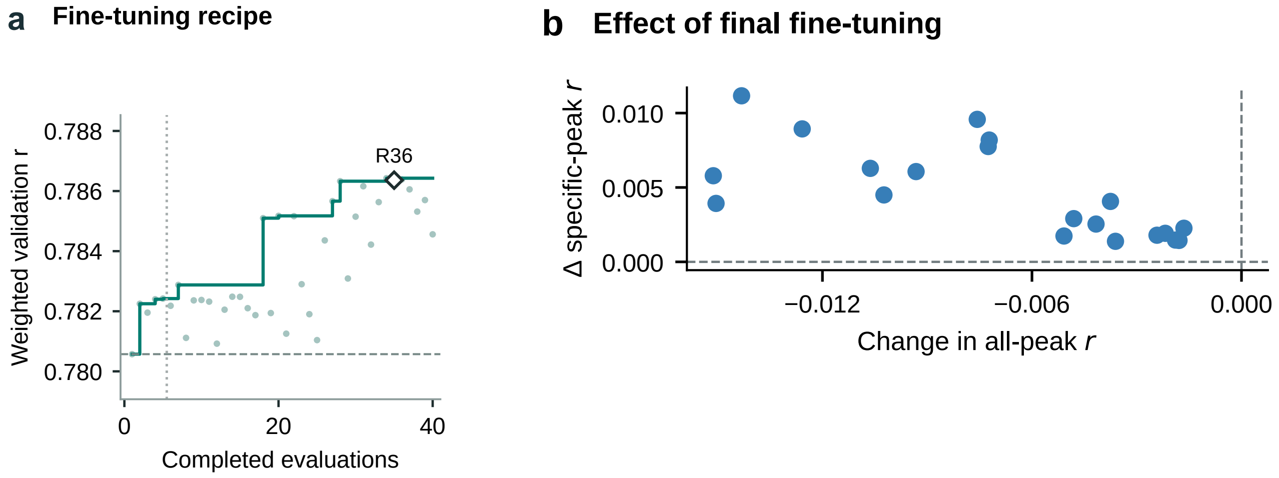



**Specializing cortex models on cell-type-specific peaks.** **a**, Validation scores for 40 fits starting from the same pretrained network. We rescored all fits with the final weighting of four parts specific-peak correlation to one part all-peak correlation. The dotted line marks the change in weighting. The solid line follows the best score to date, the dashed line marks ordinary fine-tuning and the diamond identifies R36. Of four nearly tied procedures, R36 retained the highest correlation across all peaks. **b**, After full-data distillation, specialization raised test correlation on specific peaks and lowered it across all peaks for every one of the 20 students (Supplementary Note 7, CREsted campaign).

### Supplementary Figure 22.

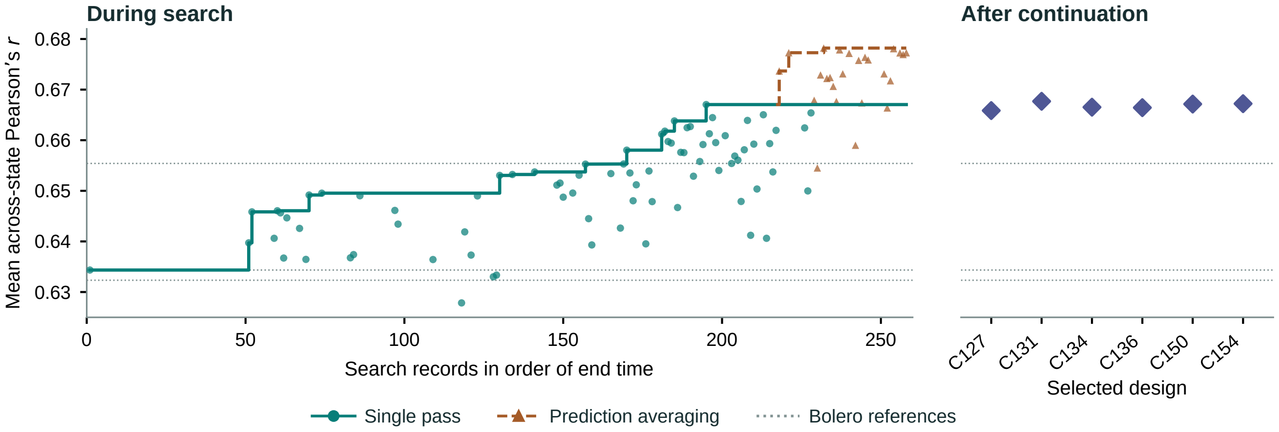


**How well did models stopped early predict accessibility across cell states?** Left, 106 fits produced scores on all 695 validation windows, including 56 stopped early. The 258 records with an end time include the starting reference. Circles denote single predictions and triangles denote averages of several predictions. The solid line tracks the best single-pass score. The dashed line tracks the best score with averaging once it exceeded the single-pass best. Right, validation scores for six designs that completed further training. C131 reached its best validation score at check 33, nine checks after we had stopped it. Dotted lines mark the released Bolero WholeHuman model (0.632), the initial HumanBrainDev refit (0.634) and the longer refit (0.655) (Supplementary Note 9, Bolero campaign).

### Supplementary Figure 23.

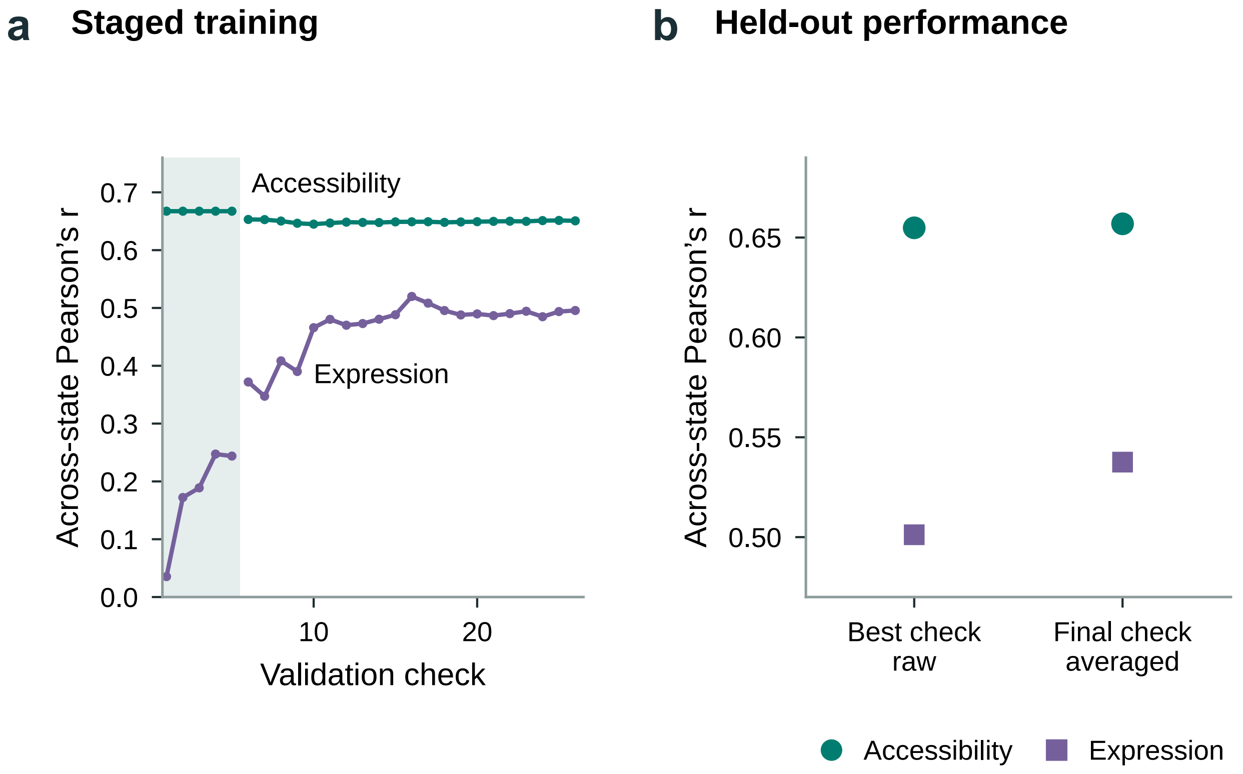


**Could C131 learn to predict expression while retaining its accuracy on accessibility?** **a**, Correlations across cell states on 64 fixed validation windows for accessibility and 64 fixed genes for expression. Shading marks the five checks with only the new expression head and mask input trained. Joint training began from the best of these checkpoints. **b**, Test correlations averaged over the 60% most variable peaks or genes. Between joint checks 11 and 21 (checks 16 and 26 in a), expression correlation rose from 0.501 to 0.538 while accessibility correlation changed little. We tested raw weights at check 11 and a moving average at check 21, so we could not separate averaging from longer training (Supplementary Note 9, Bolero campaign).

### Supplementary Figure 24.

**a** **Change in K562 average precision after removing one feature and refitting**

| | Chromatin-feature regression (C452) | | | Seven-feature regression (C526) | | |
|---|---|---|---|---|---|---|
| | With Hi-C | No Hi-C | Mean | With Hi-C | No Hi-C | Mean |
| **Full regression** | **0.767** | **0.757** | **0.762** | **0.733** | **0.719** | **0.726** |
| Link score | −0.015 | −0.009 | −0.012 | −0.032 | −0.022 | −0.027 |
| Element identity | −0.011 | −0.011 | −0.011 | −0.016 | −0.017 | −0.016 |
| Promoter activity | −0.006 | −0.010 | −0.008 | −0.022 | −0.034 | −0.028 |
| Contact share | −0.009 | −0.011 | −0.010 | −0.009 | −0.014 | −0.012 |
| CTCF anchors | −0.009 | −0.012 | −0.010 | Absent | Absent | Absent |
| Ubiquitous expression | −0.009 | −0.010 | −0.010 | Absent | Absent | Absent |
| Gene-body H3K36me3 | −0.008 | −0.009 | −0.008 | Absent | Absent | Absent |
| Enhancer density | −0.002 | −0.001 | −0.002 | Absent | Absent | Absent |
| Element activity | 0.000 | −0.006 | −0.003 | +0.001 | −0.005 | −0.002 |
| Intervening TSSs | −0.001 | −0.002 | −0.001 | −0.001 | −0.002 | −0.001 |
| Distance | −0.002 | +0.001 | −0.001 | +0.002 | −0.004 | −0.001 |

**b** **Comparison with the ENCODE-rE2G refit in the original K562 search**

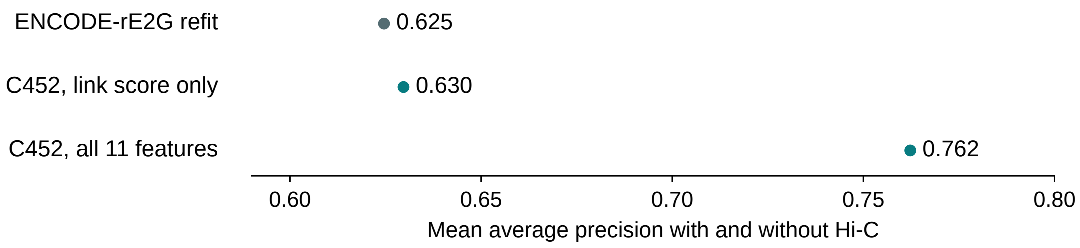


**Feature contributions to enhancer–gene regression.** **a**, We used the 10,356 K562 pairs and the average precision criterion of the original searches (Supplementary Fig. 38). We fitted each regression with and without Hi-C, holding out one chromosome at a time. Below the scores for the full regressions we show the change in average precision after removing one feature and refitting the others. Teal indicates a decrease and orange an increase. Gray cells denote features absent from the regression. The link score combines activity and contact. Element identity compares H3K4me1 and H3K4me3 ranks. TSS, transcription start site. **b**, We compared our eight-feature ENCODE-rE2G refit with two fits of C452, one with the link score alone and one with all 11 features. We averaged the scores with and without Hi-C. In Fig. 5 we used the predictions released by Pritchard et al. [S37] for ENCODE-rE2G and evaluated all predictors by area under the precision–recall curve (AUPRC).

### Supplementary Figure 25.

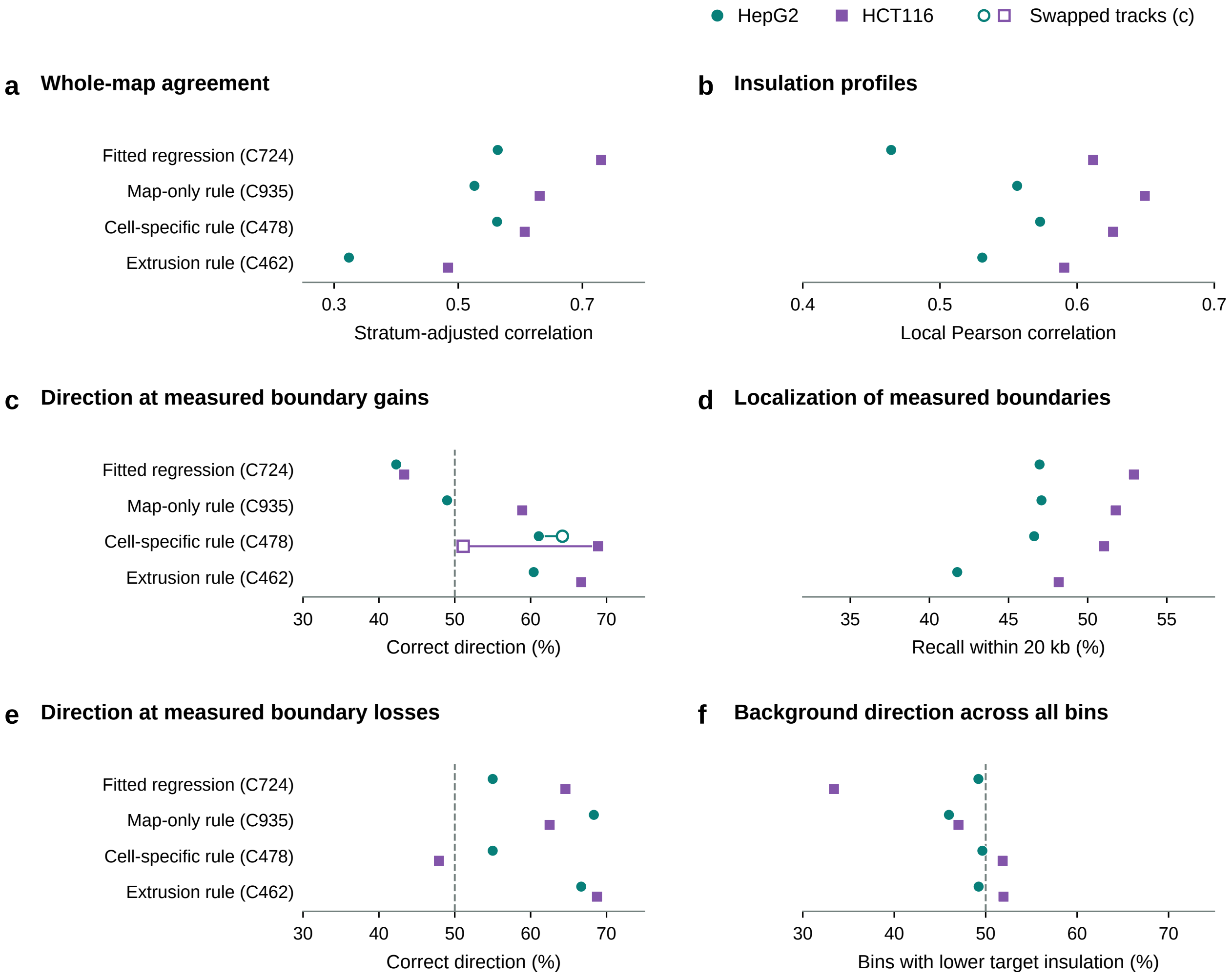



**Contact-map accuracy and cell-specific boundary prediction.** **a,b**, Whole-map stratum-adjusted correlation and local insulation-profile Pearson correlation in HepG2 and HCT116. **c**, At boundaries present in the target cell and absent from K562, GM12878 and IMR-90, we counted lower predicted insulation in the target than in the three-cell mean as correct. C935 assigned the correct direction at 73/149 HepG2 sites and 53/90 HCT116 sites. C478 gave 91/149 and 62/90 on those same sites. Open symbols show C478 after exchanging HepG2 and HCT116 chromatin tracks (95/148 and 46/90). Filled symbols use matched tracks. Matching the tracks to the target cell improved the prediction at known gains only in HCT116. **d**, Recall of all measured boundaries within 20 kb at a matched number of predictions per chromosome. Although C478 more often predicted the correct direction at known gains, C935 had slightly higher recall in both cell lines. **e**, At 60 HepG2 and 48 HCT116 sites with a boundary in all three panel cells and none in the target, higher predicted insulation in the target counts as correct. **f**, Fraction of all evaluable bins where the model predicts lower insulation in the target than in the panel mean, providing the background frequency of the direction scored as correct in c. Dashed lines mark 50%. All panels use chromosomes 14–21 and the same four designs. Parameters were fixed. Later briefs included selected target-cell results, and investigators saw transfer scores when choosing representatives.

### Supplementary Figure 26.

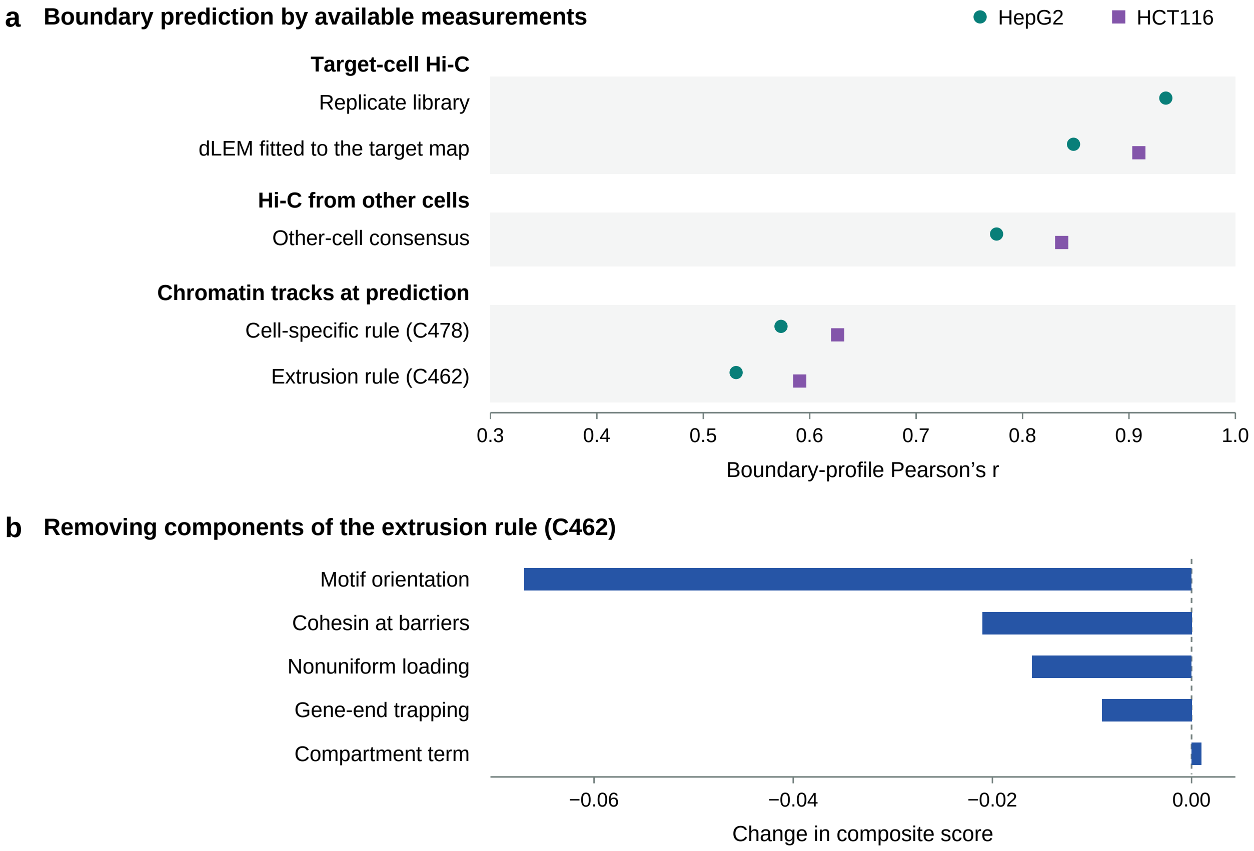


**Predicting chromatin boundaries with and without a target Hi-C map.** **a**, Mean Pearson correlation of insulation profiles within 2-Mb windows in HepG2 and HCT116. We compared the HepG2 map with a second library from the same cell line and fitted the directional barriers of dLEM [S19] directly to each target map. These fits measure how closely dLEM can reconstruct the observations. The consensus of the K562, GM12878 and IMR-90 maps reached correlations of 0.776 in HepG2 and 0.837 in HCT116 despite giving the same prediction for both targets. C478 and C462 use chromatin tracks to predict contacts without fitting the target map. **b**, Change in the composite score after removing one component of C462 without refitting. The full rule scored 0.410 across HepG2 and HCT116. The score averages insulation correlation, boundary recall within 20 kb, distance-controlled contact correlation at 40 kb and $2(p - 0.5)$, where $p$ is the fraction of cell-specific boundaries with the correct predicted direction of change. Removing motif orientation lowered this composite by 0.067. For insulation correlation alone the mean fell from 0.56 to 0.41 (Supplementary Note 10).

### Supplementary Figure 27.

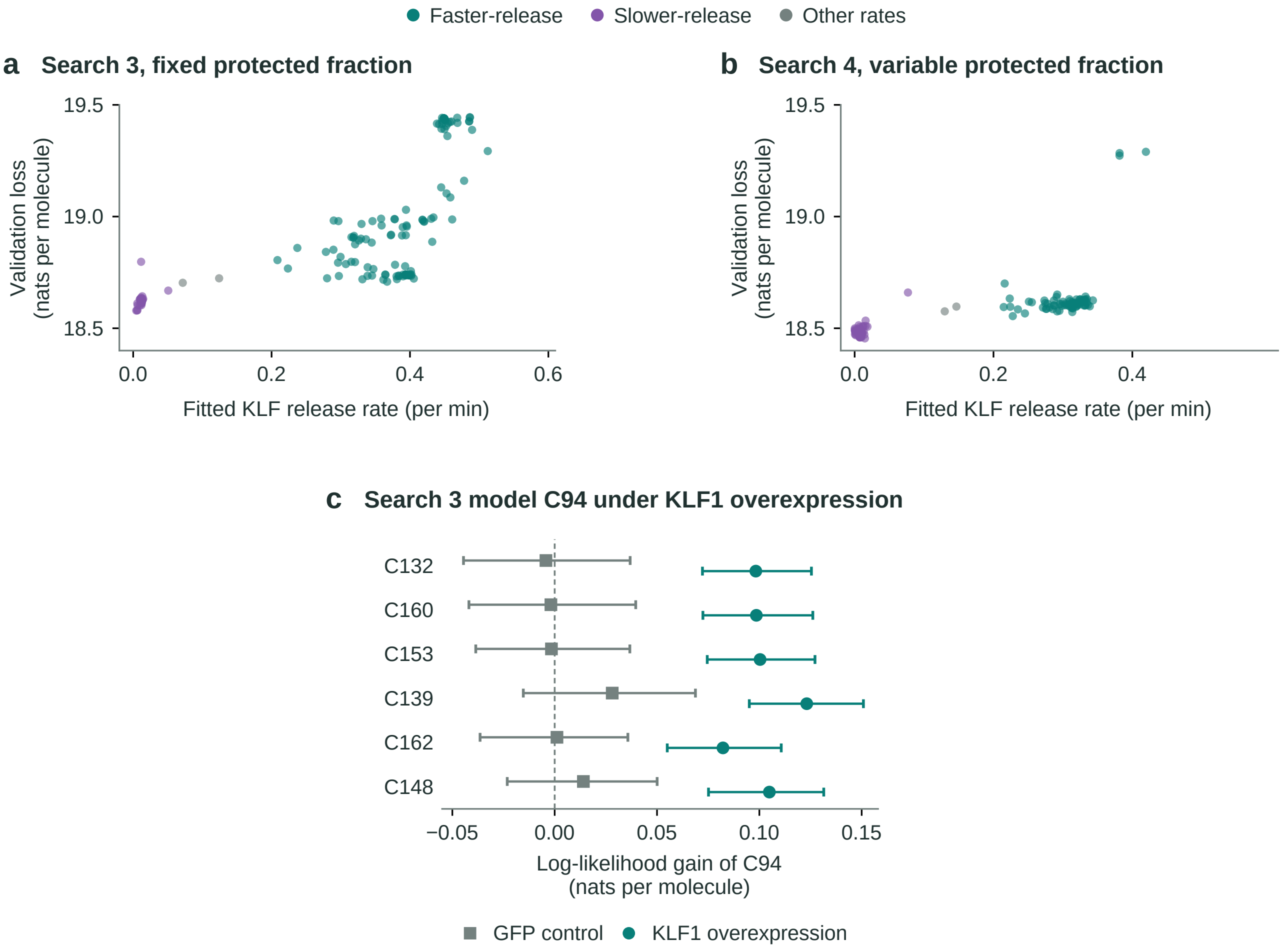


**KLF release rates and model fit after KLF1 overexpression.** **a,b**, Each point gives the validation loss and mean fitted release rate for the best valid fit of one model in search 3 (185 models) or search 4 (189). We classified release as faster if both replicate rates were 0.15–0.6 $min^{-1}$ and slower if both were below 0.1 $min^{-1}$. Gray marks the remaining fits. In search 4 we allowed the fraction of persistently protected molecules to vary and fixed methylation rates for 12 sequence contexts using earlier refits. **c**, Log-likelihood gain of C94 from search 3 over each of six slower-release models on the 200 variable-flank constructs listed by Schaepe and colleagues [S10, Table S2]. We resampled constructs within each sample to obtain paired 95% intervals. Positive values favor C94. Under overexpression C94 outscored all six slower models. In the GFP control all six intervals included zero. The comparison included 38 constructs flagged for additional binding. With the control fixed at the training concentration, C94 selected zero shift on the overexpression grid. Estimating the control and overexpression levels separately on the 162 unflagged constructs gave a positive shift of 0.654 $kT$ (Supplementary Fig. 43). The variable-flank data informed proposals in search 4. Fig. 6d uses C131 from that search.

### Supplementary Figure 28.

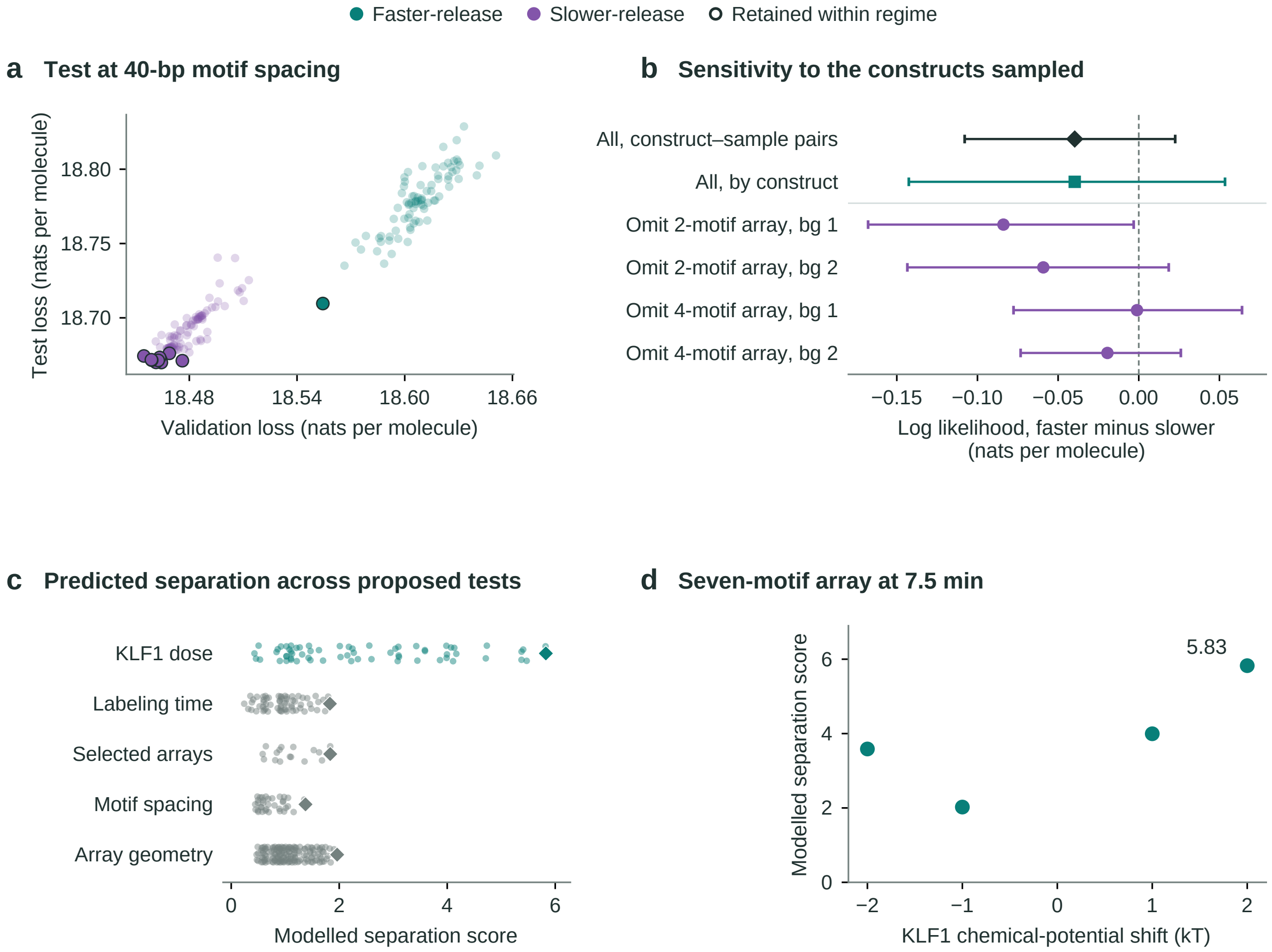


**Sensitivity of KLF turnover estimates and predictions for proposed perturbations.** **a**, Validation and test negative log-likelihood per molecule in search 4 for the 81 faster-release and 99 slower-release equations advanced by the original validation screen. Outlines identify the one and eleven equations retained, respectively, in individual comparisons with the leader of each regime on four 40-bp constructs using the prespecified construct-by-sample resampling. Whole-construct resampling retained seven faster-release and thirteen slower-release equations. **b**, Difference in log likelihood per molecule for the faster-release leader minus the slower-release leader. Positive values favor faster release. The upper rows show the same four-construct estimate with the prespecified construct-by-sample resampling and with whole constructs resampled. In each subsequent row the named construct was omitted and the leaders and paired intervals recomputed. Bars give 95% intervals. The omission analyses resample construct-by-sample units. With all four constructs, both intervals included zero. Only omitting the two-motif array on background 1 gave an interval that excluded zero, favoring slower release. The abbreviation bg denotes sequence background. **c**, Modelled separation of C131 from its closest alternative among the eleven primary slower-release fits across 324 proposed measurements, accounting for 1,000 molecules, replicate variation and shared model error. We held the fraction of persistently protected molecules fixed across doses and gave the slower-release fits equal standing regardless of the independent kinetic evidence. Diamonds mark category maxima. These scores rank proposed measurements under the fitted models and do not estimate experimental power. **d**, Four dose changes on the seven-motif, background-1 construct at 15-bp spacing. Changing the dose can alter the number of bound factors while leaving the number of motifs fixed. All 64 dose perturbations in the original ranking used 7.5 min of labeling. The +2 kT shift ranked first (5.83). We subsequently calculated the prediction at 15 min for this enhancer (Supplementary Fig. 45).

### Supplementary Figure 29.

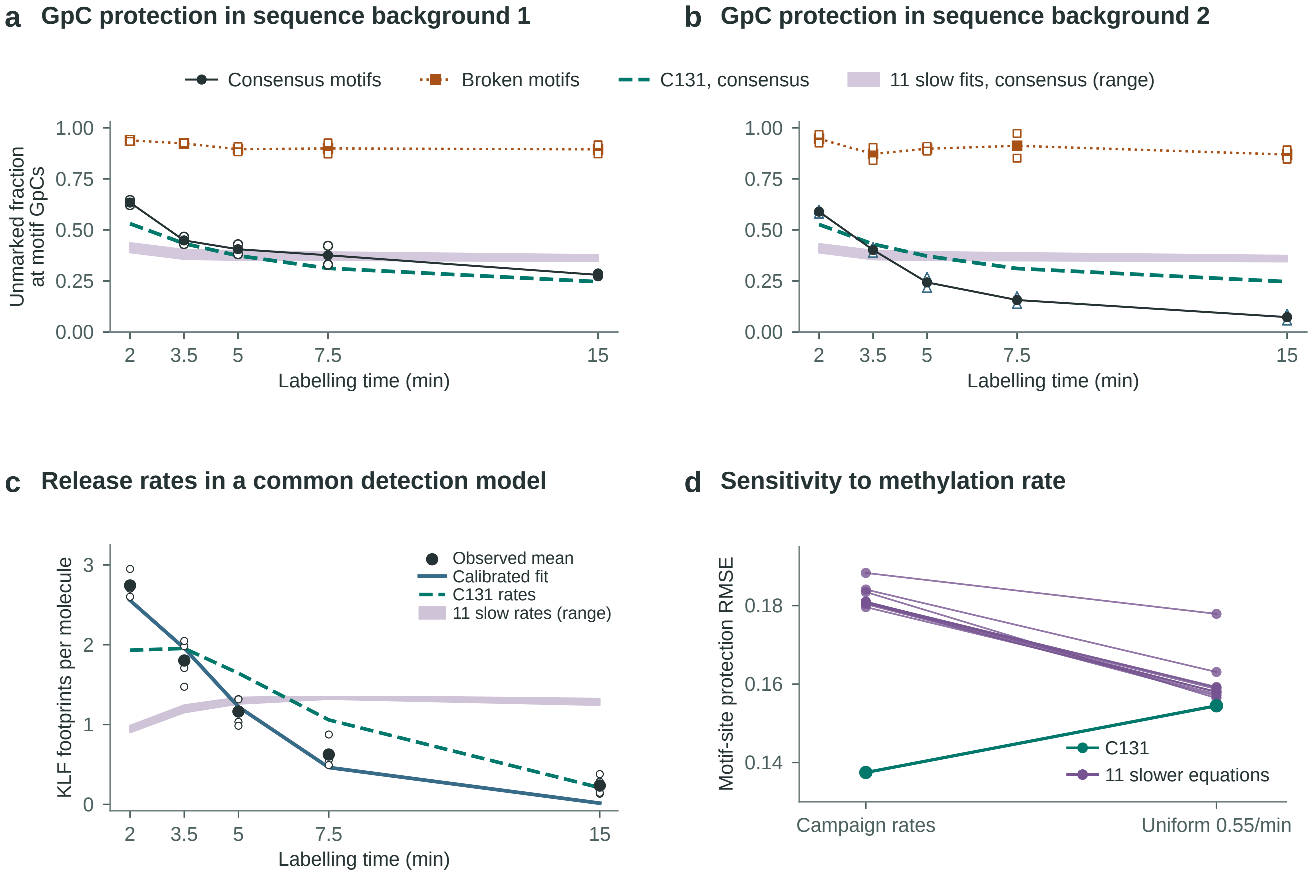


**How much protection did the seven KLF motifs lose during labeling?** a,b, Unmarked fractions at the 14 motif GpCs and the corresponding sites on disrupted arrays. Open symbols show replicates and filled symbols their means. The dashed line and band show C131 and the range of the eleven slower fits on consensus arrays. C131 came closer to the observed decline but missed the difference between backgrounds. Fig. 6d of the main text averages across backgrounds. c, Mean KLF count called per seven-motif enhancer by Schaepe et al. [S10, Table S4]. We fitted the authors’ detection model across zero to seven motifs and also substituted the fitted release rates, re-estimating initial occupancy. d, Root mean squared error of the complete equations at consensus motif sites across five times, two backgrounds and two replicates. Replacing the context-specific labeling rates with a single rate, the only change between columns, narrowed C131’s advantage (Supplementary Note 12, KLF1 campaign).

### Supplementary Figure 30.

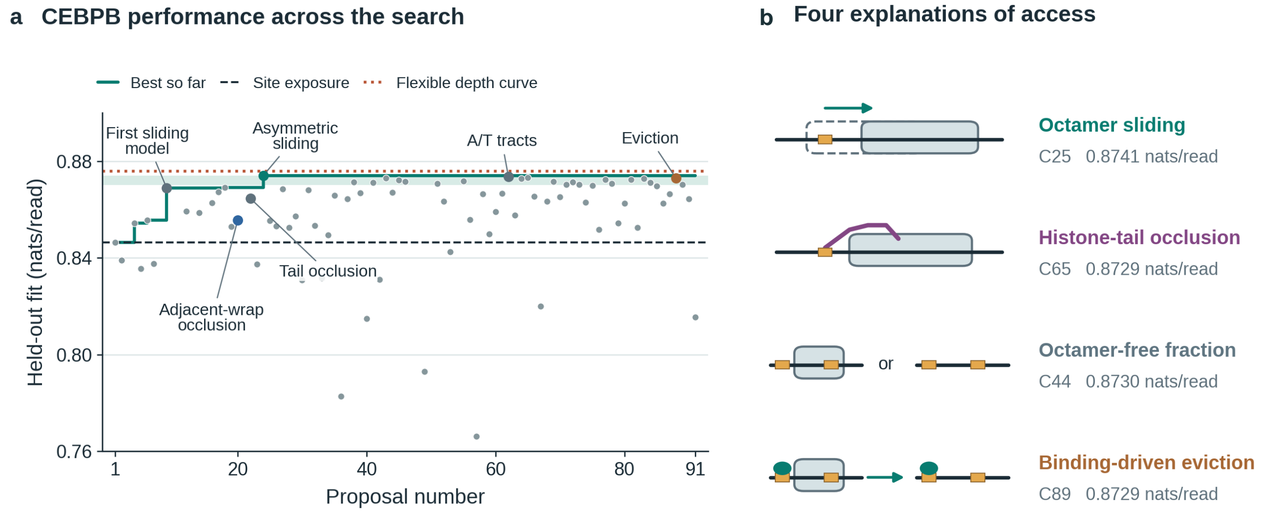



**Different routes to a binding site gave similar fits to CEBPB enrichment.** **a**, We fitted each equation on two DNA templates and predicted CEBPB enrichment on the third. Points give the mean log-likelihood gain over input abundance across rotations for the 80 scored equations in proposal order. Gaps correspond to proposals without scores. The solid line tracks the best score so far. The separately fitted curve used only distance from the nearer end to predict access and matched the score of the best sliding model. **b**, Four mechanisms and their scores on the three search templates. Gray shapes indicate DNA covered by the histone core, orange squares mark binding sites and green circles show bound CEBPB. In C44 a molecule can enter selection without its core. In C89 binding can displace the core (Supplementary Note 11, PIONEAR-seq campaign).

### Supplementary Figure 31.

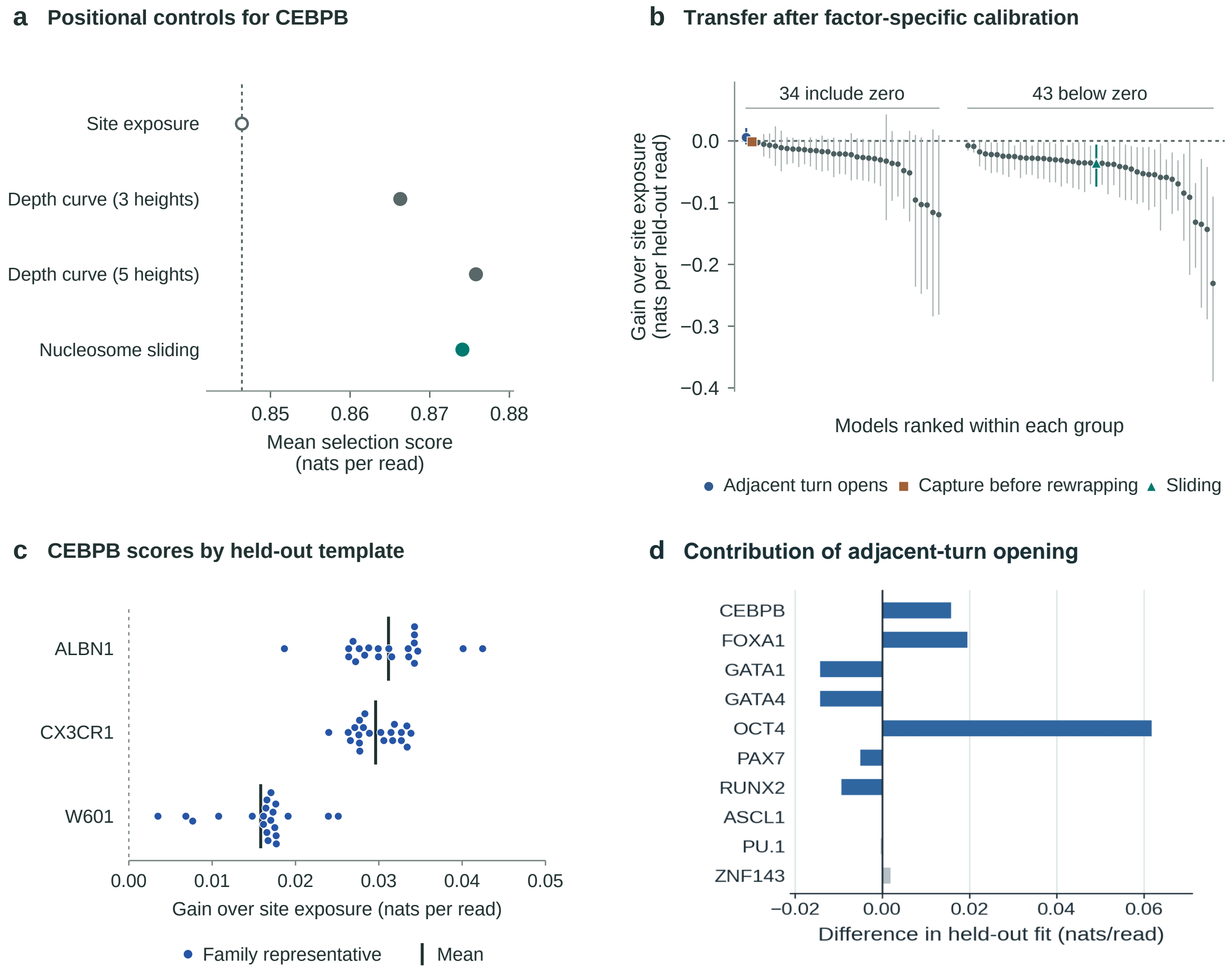



**Positional controls and transfer of nucleosome accessibility models.** **a**, We scored the CEBPB selections measured on ALBN1, CX3CR1 and Widom 601 (W601) by Mariani and colleagues [S20]. The score is the mean held-out-template log-likelihood gain per selected read over input abundance. A curve with five adjustable heights as a function of distance from the nearer nucleosome end matched the best sliding model (0.876 and 0.874 nats per read, respectively). Distance from an end could thus account for the score without specifying how the site became accessible. The two depth curves were fitted outside the agent search. The CEBPB search used replicate 1. **b**, All 77 alternatives with complete scores on ten factors, including seven with nucleosome-specific enrichment. Each point gives the mean gain over site exposure across ten fits. We fitted the accessibility parameters on nine factors and held them fixed for the tenth. We calibrated the affinity offset, nonspecific background and selection strengths on the omitted factor. Adjacent-turn opening exceeded site exposure on five of ten factors. The mean advantage was 0.0056 nats per read, falling to $-0.0006$ when OCT4 was omitted. Vertical lines are paired 95% intervals from 10,000 bootstrap resamples of the ten factors. Equations are ordered by decreasing mean gain within each interval group. Of the 77 intervals, 43 were entirely below zero and 34 included zero. **c**, We took the highest-scoring model from each of the 21 families within 0.004 nats per read of the leading three-template score (Fig. 6e). Dots show the gain over site exposure on each held-out template and bars mark the means. All 21 models improved on site exposure on each of the three search templates. Supplementary Fig. 32a shows their performance on NRCAM. **d**, Difference in held-out selection log likelihood per read between C21, which allows the adjacent turn of DNA to lift away, and site exposure for the same factor. A positive value favors C21.

### Supplementary Figure 32.

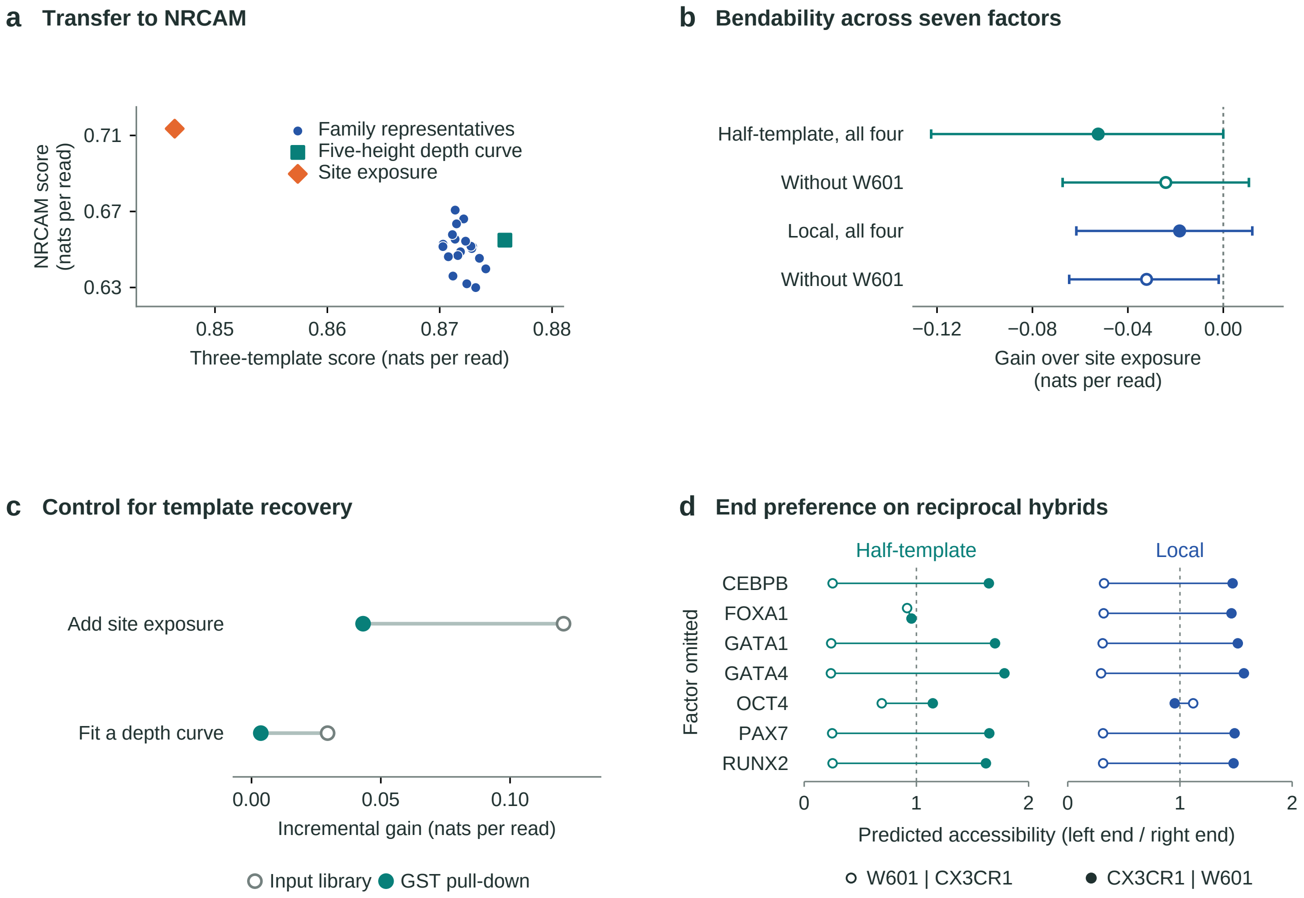



**Transfer to NRCAM and sensitivity of predicted end preference to the factors used for fitting.** **a**, CEBPB selection scores on the three search templates (ALBN1, CX3CR1 and W601) and on NRCAM for the leading member of each of 21 search-defined families. NRCAM lay outside the search objective. We disclosed selected NRCAM controls to the agents during the search and fitted the selection strength on NRCAM. All 21 representatives scored above site exposure on each search template and below it on NRCAM. **b**, Mean gain over site exposure for the two bendability laws we wrote after the search. We tested seven nucleosome-binding factors with all four templates and with W601 omitted. Horizontal intervals give paired 95% intervals from resampling the seven held-out factors after factor-specific calibration. **c**, Each gain is relative to the preceding model, first adding site exposure to sequence affinity, then fitting a five-height depth curve in place of simple exposure. Open circles use the input library. Filled circles use the GST-only pull-down as the recovery control. With this control, the gain from site exposure fell from 0.121 to 0.043 nats per read and the additional gain from the depth curve fell from 0.029 to 0.004. **d**, Predictions for the reciprocal hybrids in Fig. 6f after leaving out each named factor in turn. Each line joins the predicted ratios of left to right accessibility at sites 25 bp from the two ends. Ratios above one favor the left end. Six of seven fits of each model predicted a switch from right to left when the template halves were exchanged. Omitting FOXA1 from the half-template model left both ratios below one. Omitting OCT4 from the local model reversed the direction of the switch.

### Supplementary Note 1. STARR-seq campaign

In their STARR-seq experiments, de Almeida and colleagues measured how strongly the same enhancer fragments drove expression from two different core promoters in Drosophila S2 cells, one developmental and the other housekeeping [S1]. From the sequence of each 249-bp fragment, we wanted to predict its $\log_2$ enrichment in the reporter RNA for each promoter. We had measurements for 201,139 training fragments. By training on a random half of these fragments, we could evaluate more architectures and training procedures within our computational budget. To see how much our choice of models depended on the size of the training set, we compared their rankings before and after retraining on all the fragments. We made this comparison both for the individual models and for networks we trained to reproduce the predictions of an ensemble. In the latter case, we were also interested in how much the disagreement among models could tell us about the accuracy of a prediction for an individual fragment.

#### *Choosing which networks to train on all the fragments*

We started with DeepSTARR, the network developed for these measurements, and used the same half of the training fragments for every model the coding agent proposed. We ranked the models by their mean squared error on 40,570 validation fragments, giving both promoters equal weight. Of the 166 subsequent fits, 150 improved on DeepSTARR trained on the same half of the fragments (Supplementary Fig. 4a). Training DeepSTARR on all the fragments reduced its error from 1.383 to 1.295. Even against this stronger reference, 139 of the 166 fits had a lower error (Fig. 2d). The first was the tenth fit, C11, with an error of 1.240.

The model that eventually led the search came from a network that had never ranked first. Its parent, C150, had completed only 38 of its planned 60 epochs. It used six gated state-space blocks to exchange information across positions along the DNA. The agent suggested that these blocks might work better if they had fewer positions to process. In revising C150, it borrowed the initial convolutions and pooling layers from the leading network at the time, C152, reducing the number of positions from 124 to 62 (Supplementary Fig. 9h). We recorded this change as a structural revision of C150. The resulting network, C172, completed all 50 planned epochs and replaced C152 as the leading model, reducing validation error from 1.105 to 1.094. The agent also adopted the input noise and training schedule of C152, so we could not attribute the improvement to the change in the number of positions alone.

Many of the leading models used state-space layers. To see how much accuracy we would sacrifice by choosing an alternative, we compared the 20 highest ranking networks, counting each architecture once (Supplementary Fig. 9g). Two of our 20 finalists, C174 and C192, differed only in their training schedules. Counting the two as one network brought a gated dilated convolutional network, C159, into this comparison. Fifteen of the 20 networks used state-space layers. Yet even C159, which ranked twentieth, had a validation error of 1.131, much closer to that of C172 than to that of DeepSTARR. Networks using attention also recovered most of the improvement over DeepSTARR. How often an architecture appeared among the leading designs thus gave us little indication of how much better it performed than the alternatives.

We next retrained all 20 finalists, including both fits of the same architecture, on the full training set. We kept the training schedule of each finalist fixed so that we could compare its validation error at the two training set sizes. C172 and C152 ranked first and second in both cases, yet the rank correlation across all 20 was only 0.35 (Spearman's $\rho$, Supplementary Fig. 3a). A network that ranked seventeenth on half the fragments rose to third. This network, C190, used focal modulation to combine local and global sequence features, whereas both C172 and C152 used gated state-space layers. Had we retrained only the two leading designs, we would have retained the best of the 20 but missed an alternative that worked nearly as well. We could assess these changes in rank only among the designs we retrained.

For DeepSTARR and our finalists, we averaged predictions over both orientations of each of the 41,186 test fragments. We correlated predicted and measured activity separately for each promoter and averaged the two correlations (Fig. 2a). C172 reached $r = 0.777$, compared with 0.729 for DeepSTARR refitted on all the training fragments. Applying AlphaGenome to fly enhancers also tests how well features learned from human and mouse genomes transfer across species [S12]. Using the released PyTorch weights for the fine-tuned encoder, we obtained correlations of 0.719 and 0.787 for the developmental and housekeeping promoters (`baseline-alphagenome-ft-pytorch` in CAMEO). All 20 finalists exceeded the mean of these correlations (0.753, Supplementary Fig. 2). On the same test fragments, Murphy and colleagues [S12] reported higher correlations for their JAX model (0.739 and 0.800). Seventeen of our 20 finalists exceeded their mean (0.7695).

The random sample we used for the search still included fragments spanning the range of activities we wanted to predict. In a separate experiment, we excluded fragments with unusually high or low activity for either promoter (Supplementary Note 14). To distinguish the effect of withholding these examples from that of having fewer training fragments, we drew a random sample of the same size, 46,477 fragments (23% of the training set). On this control sample, MPRA-LegNet trained for 20 epochs gave a mean test correlation of 0.716 across three fits (0.674 for the developmental promoter and 0.758 for the housekeeping promoter). We then trained MPRA-LegNet on each sample with and without a correction to the loss for the probability of retaining each measurement. We used the same longer schedule and sequence perturbations in both cases. The correction reduced the error on the most and least active test fragments when we had withheld the extremes from training and made little difference on the matched random sample.

##### *Distilling predictions of enhancer activity and their variation across models*

We next used the 20 finalists as teachers to train a single, faster network, the student. For each promoter, we wanted the student to predict both the mean activity across teachers and how much they disagreed for each fragment. In the first search, we limited the student to one million parameters. The number of parameters gave us only an indirect measure of how quickly the student could make predictions. After evaluating ten designs, we started a second search in which we removed this limit and required students to evaluate at least 15% as many sequences per second as DeepSTARR. We also let the agent vary how the student learned from the teachers.

To give the student more examples, we perturbed the sequences of training fragments and asked the teachers to predict the activity of each new sequence. In the early fits we sampled a subset of teachers for each perturbed fragment. In one proposal from the second search, C203, the agent stored predictions from all 20 teachers for both the original and perturbed fragments. It used the continuous ranked probability score [S21] to compare the distribution of activities predicted by the student with the individual teacher predictions.

We had kept the teachers’ training schedules fixed to compare ranks at the two training set sizes. On inspecting the learning curves for the full training set, we paused the third round of student searches to see whether we could improve the predictions we were giving the students by training the teachers longer. We extended training to as many as 300 epochs and, for the eight teachers with an initial learning rate of 0.008, also repeated training at half that rate. For each teacher we kept the fit with the lowest validation error. We retained an extended fit for 12 of the 20 teachers, six at the lower learning rate. Together, these changes reduced the mean squared error of the ensemble on test fragments only slightly, from 0.983 to 0.980.

With this revised ensemble, we started three searches on half the training fragments using the training procedure developed for C203. We now allowed students as slow as 5% of the speed of DeepSTARR and varied how much we rewarded faster predictions. We scored students on how accurately they predicted measured activity on validation fragments and how closely they reproduced the standard deviation across teachers. An estimate of uncertainty would be particularly useful if it helped us identify fragments for which we were likely to make large errors. We thus also penalized a weak correlation between the predicted standard deviation and the absolute error in activity.

In choosing which students to retrain, we considered only prediction speed and mean squared error in activity on validation fragments. We set aside the starting fit in each search and selected the students on the Pareto front. For each student on this front, every faster student had a higher error and every more accurate student was slower. We repeated the selection among the remaining students and retrained the resulting 31 students on all the training fragments. In the search with the smallest weight on speed, the student with the lowest validation error in activity fell to sixth of twelve after retraining. The runner-up, w005/C3, now had the lowest error (Supplementary Fig. 3d). Its mean test correlation across promoters was 0.784, higher than that of any individual teacher (0.768–0.777) and close to that of the ensemble (0.787).

We estimated that w005/C3 made 110 times as many predictions per second as the teachers evaluated in sequence (Supplementary Table 3a). The 180-fold speedup in Fig. 3b refers to w005/C17, which had the highest test correlation of the 31 students ($r = 0.785$). For both promoters, the standard deviation predicted by the student we selected on validation data, w005/C3, correlated at $r = 0.91$ with the standard deviation across teachers on test fragments.

##### *Using disagreement among models to estimate prediction errors*

Even if a student reproduces the variation across teachers perfectly, all the teachers could agree closely on the activity of a fragment and overestimate it by a large amount. To assess how much of the error we could anticipate from their disagreement, we first treated the standard deviation predicted by the student as the standard deviation of its errors. For each fragment we constructed a Gaussian prediction interval centered on the predicted activity that, under this assumption, should contain the measured activity 90% of the time (Supplementary Fig. 33). Across the 31 students, these intervals contained a median of only 30% of the developmental and 27% of the housekeeping measurements on test fragments. Repeating the calculation directly with the mean and standard deviation of the teachers’ predictions gave similarly low coverage (32% and 28%). Most of the discrepancy thus arose before distillation.

The teachers might underestimate the size of the errors by a similar factor across all fragments. Alternatively, the relation between their disagreement and the size of the errors might depend on the activity of the fragment. We split the validation fragments at random into two halves (seed 0) and used the first half to fit four models of error variance for each promoter. We could assume the same variance for all fragments, multiply the predicted variance across teachers by a constant or allow both a scaling factor and an offset. In the fourth model, we also allowed the error to depend on predicted activity. We modeled log error variance as a function of predicted activity, its square, log predicted variance and the interaction between activity and log predicted variance. For every student and both promoters, this fourth model gave the lowest Gaussian negative log-likelihood on the second half of the validation fragments.

To calibrate the intervals, we divided the absolute prediction error for each fragment in the second half by the estimated standard deviation of that error. We used quantiles of these ratios to scale the interval widths [S22]. Since we used the same measurements to select the model of error variance and calibrate the intervals, we assessed coverage on the test fragments. For w005/C3, 90.0% of the developmental and 90.3% of the housekeeping measurements fell within the intervals. When we grouped fragments by decile of interval width, the lowest coverage in any group was 87.5% and 87.0%, respectively. Yet we could also achieve close to 90% coverage across the library simply by calibrating a single interval width for each promoter (Supplementary Fig. 33).

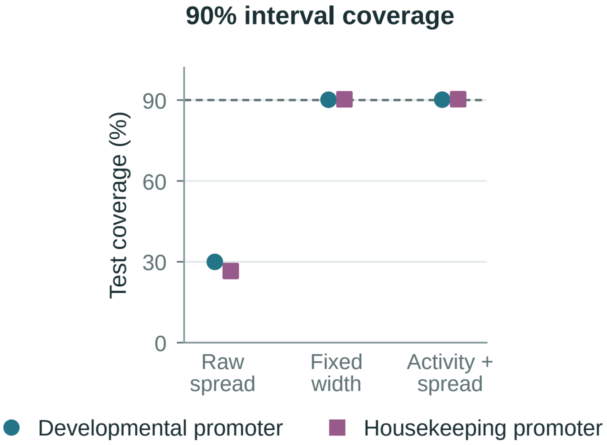


**Supplementary Figure 33. Disagreement among teachers underestimated the uncertainty in enhancer activity for both promoters.** For each fragment we first took the student's prediction of mean activity and extended the interval by 1.645 predicted teacher standard deviations on either side. Across 31 students, these intervals included a median of 30% of the measurements for the developmental promoter and 27% for the housekeeping promoter. We obtained close to the nominal 90% coverage (dashed line) by calibrating a single width per promoter on validation fragments or by allowing the width to vary with predicted activity and teacher disagreement. Points and vertical lines give the median and range of test coverage across students.

If we wanted to decide which fragments to remeasure, an interval of the same width for every fragment would give us little guidance. Since activity could influence both the size of the errors and how much the teachers disagreed, we compared fragments with similar predicted activities. Within each decile of predicted activity, we ranked the fragments by the predicted standard deviation across teachers and by the absolute error in activity. Across students, the median rank correlations were 0.069 for the developmental promoter and 0.099 for the housekeeping promoter. We could thus use the validation measurements to estimate a range of errors to expect across the library. Even though the students closely reproduced how much the teachers disagreed, their disagreement gave us little additional information about which fragments with similar predicted activities were likely to have large errors.

### Supplementary Note 2. Gosai MPRA campaign

Gosai and colleagues used a massively parallel reporter assay (MPRA) to measure the activity of the same DNA sequences in K562, HepG2 and SK-N-SH cells [S3]. We searched for networks that could predict the activity of a 200-bp insert in its plasmid context, measured as the $\log_2$ ratio of RNA to DNA in each cell line. For many applications we are interested in a difference between two such predictions. In estimating the effect of a variant, we change one base and keep the cell type fixed. In designing an enhancer to drive expression in a particular cell type, we want to know how much more active the same sequence will be in that cell type than in others. We evaluated both applications on measurements we had withheld from training and model selection.

#### *Searching for individual networks that improve on MPRA-LegNet*

We asked the coding agent to improve on MPRA-LegNet [S23, S24] by varying the architecture and training procedure. We used a random sample of 40% of the 668,946 training sequences throughout the search and ranked the models by the fraction of variation they explained in reporter activity ($R^2$) on chromosomes 19, 21 and X, averaged over the three cell lines. In the first search, the agent found that it could improve this score by training several copies of a network in parallel and averaging their predictions. We wanted to see how well individual networks could perform before combining them into an ensemble. We thus excluded these designs and their descendants and restarted the search with an automated check that each proposal used a single network. We still allowed separate outputs for the three cell types and averaging the predictions of the same network for the two orientations of an insert.

To assess how much we could gain by changing the training procedure alone, we started the new search with several fits of MPRA-LegNet trained with different settings. In Fig. 2c we measured progress relative to the starting fit and included five other fits for which we had imported scores. In all, seven of the 242 completed fits used MPRA-LegNet. Of the other 235 fits, 222 outperformed the starting fit (C1, weight decay 0.01, $R^2 = 0.80073$) and 212 still outperformed the best of the seven (C19, weight decay 0.04, $R^2 = 0.80945$). The leading model, C290, reached $R^2 = 0.843$ (Supplementary Fig. 4b). Several fits shared an architecture. Although many improved on the tuned MPRA-LegNet, we could not separate the contributions of architecture and training.

We retrained the 20 configurations with the highest validation scores on all the training sequences. Several configurations shared a model, leaving 17 distinct models among these 20 fits. When we ranked each model by its best validation score, 15 of the top 20 belonged to the same family. Yet when we had evaluated half the distinct models, none of the lineages that gave rise to these 15 models had a representative among the leading 20 (Supplementary Fig. 5a,d and Supplementary Fig. 7b). Even among the finalists, our assessment of which model performed best depended on how much data we used for training. We compared their rankings retrospectively by correlating predicted and measured activity on the same test chromosomes at both training set sizes and averaging over cell types. The Spearman rank correlation was 0.42 (Supplementary Fig. 3b). The model that ranked first with 40% of the training sequences, C221, fell to twelfth with all the sequences. C290 moved from second to first.

These changes in rank corresponded to small differences in accuracy. After retraining, the 20 finalists had test correlations ranging from 0.897 to 0.901, compared with 0.868 for the released Malinois model and 0.875 for MPRA-LegNet refitted with its starting settings (Supplementary Fig. 2). We also added a reporter output to the pretrained AlphaGenome encoder and fine-tuned it on the Gosai measurements. The encoder outperformed all 20 individual finalists from the original search ($r = 0.904$). Averaging the predictions of the 20 finalists gave a slightly higher correlation ($r = 0.907$). Since many of the test sequences came from regions represented during AlphaGenome pretraining, we repeated the comparison on the 22,736 test examples outside the pretraining intervals of the selected fold. The difference remained small and in the same direction (0.9046 for the ensemble and 0.9004 for the encoder).

Even a single member of our ensemble took 2.2 to 5.8 times as long per prediction as MPRA-LegNet. We thus used the 20 networks as teachers in a second round of searches for faster predictors. We trained each student to predict the mean and standard deviation of the teachers’ predictions for each cell type. On validation sequences, we correlated the predicted mean with measured activity and the predicted standard deviation with the standard deviation across teachers. We averaged both correlations across the three cell types, giving equal weight to accuracy on the measurements and agreement with the teachers’ estimates of uncertainty. We limited the time per prediction to 1.05 times that of MPRA-LegNet. We then used the leading student to start three searches with limits of 1.5, 2.5 and 4 times that of MPRA-LegNet.

The student with the highest validation score across the four searches, t40/C28, reached a test correlation of 0.902, compared with 0.901 for C290 and 0.907 for the ensemble (Supplementary Table 5a). We estimated that this student made about 27 times as many predictions per second as the teachers evaluated in sequence. We compared 20 of the 21 retrained students on accuracy and speed. We evaluated all 21 on variants and designed sequences. With one fit per configuration, small differences could vary across fits. We used the same student and teacher selected on validation data, t40/C28 and C290, for both applications.

##### *Predicting the effects of substitutions within and across regulatory elements*

On the two test chromosomes, 7 and 13, the original library included 28,120 pairs of sequences that differed at a single base. We had withheld both alleles of each pair. For each cell type we subtracted the activity of the reference allele from that of the alternate allele and correlated these differences with those predicted by each model. We included all pairs, even those for which the measured change in activity was small. The correlations averaged over the three cell types were 0.412 for the student, 0.408 for the individual teacher and 0.419 for the ensemble (Supplementary Table 5a).

The pairs in this comparison came from many regions of the genome. In interpreting a particular regulatory element, we might instead want to identify which of the bases within that element contribute most to its activity. Kircher and colleagues assayed the effects of substitutions throughout 20 regulatory elements [S25]. We evaluated 5,056 single-base substitutions in four of these elements, *PKLR* in K562 and *LDLR*, *F9* and *SORT1* in HepG2. We used the CAGI5 challenge and release sets distributed with DEGU (Zenodo 14145285) [S26] without a confidence filter. For each substitution we centered a 200-bp window of the human reference genome (hg19) on the altered base, placed both alleles in the reporter plasmid context and again subtracted predicted reference activity from predicted alternate activity. We withheld all mutagenesis measurements, although seven substitutions overlapped natural sequences in the Gosai training set and AlphaGenome pretraining included functional measurements at all four loci.

Since the mean effect of a substitution can differ between elements, we correlated predicted and measured effects separately within each element. As in the original library, the student and individual teacher predicted these effects nearly as accurately as the ensemble (mean $r = 0.688$, 0.680 and 0.692, respectively, Supplementary Table 5b). The comparison with the fine-tuned AlphaGenome encoder depended on which elements we considered. The ensemble predicted the effects of substitutions more accurately at *F9* and *SORT1*, whereas the encoder did so at *PKLR* and *LDLR*. Giving the elements equal weight favored the encoder (0.716 versus 0.692), largely because it outperformed the ensemble at *LDLR* (0.678 versus 0.572). Across the other three elements, their mean correlations were nearly identical (0.730 versus 0.733). Thus, even with thousands of substitutions, we had little basis for favoring one of these two predictors at a new locus.

##### *Predicting cell-type specificity on sequences designed with Malinois*

A sequence that drives strong expression in K562 cells would be a poor choice for targeting K562 if it also drove equally strong expression in HepG2 and SK-N-SH cells. Gosai and colleagues used Malinois to design sequences intended to favor one of the three cell types and then assayed each sequence in all three [S3]. We matched the 200-bp inserts in their OL46 library to the activity measurements by oligo identifier and required a finite $\log_2$ fold change and standard error in each cell type. After excluding controls, we evaluated our models without further fitting on 93,435 designed oligos, counting each identifier once. We analyzed the 23,196 natural controls separately.

To assess how well we predicted activity, we calculated one correlation across all the designs for each cell type and averaged the three correlations (Supplementary Fig. 17b,c). The student, individual teacher and ensemble predicted activity on the designed sequences about as accurately as on the original library ($r = 0.900$, 0.897 and 0.908, respectively). To measure cell-type specificity, we subtracted the mean activity in the other two cell types from the activity in the intended cell type. We made the same comparison for the predictions, correlated predicted and measured differences across the designs for each intended cell type and averaged the three correlations. The student and individual teacher again approached the accuracy of the ensemble ($r = 0.786$ and 0.777 versus 0.808). The fine-tuned encoder reached 0.803 and Malinois 0.587.

The ensemble predicted specificity more accurately than Malinois for each of the three intended cell types. The original choice of sequences matters in interpreting this comparison. If Malinois overestimates how strongly a sequence favors the intended cell type, this error makes the sequence more likely to be chosen for the assay. We could thus assess how accurately the models predicted the activities of sequences already chosen with Malinois. To determine which model could design the most selective sequences, we would need to assay sequences chosen by each model.

##### *Building on searches for other assays*

We repeated the Gosai search with access to the code, scores and findings for 747 designs from six studies in CAMEO. We excluded all previous searches on the Gosai data and trained each network from scratch. Drawing on the K562 ATAC-seq and PRO-cap searches, the agent proposed including each insert and its reverse complement in the same training batch. All 20 designs we selected for retraining incorporated this procedure. With 40% of the training sequences, the median test correlation increased from 0.887 to 0.900 (Supplementary Fig. 2b,c). After retraining on all 668,946 sequences, the 20 new models had test correlations ranging from 0.909 to 0.911. Averaging their predictions increased the correlation to 0.915. We evaluated all models on the same 66,712 test sequences, averaging correlations across the three cell types. We used Claude Opus 5.5 in the original search and Claude Fable 5.2 in the repeat. With one search under each set of conditions, we could not determine how much of the improvement was attributable to access to CAMEO.

### Supplementary Note 3. GRACE MPRA campaign

Changing the spacing between two transcription factor binding sites can affect the activity of an enhancer even when we keep the sequences of both sites the same. In the GRACE reporter assay, Fan and colleagues varied the arrangement of two binding motifs in a 30-bp insert and measured its activity in GM12878 cells [S4]. In searching for networks to predict these measurements, we were interested in how the networks kept track of the distance between motifs. For instance, a network could readily detect both motifs and lose much of the information about their spacing when averaging the signal across positions. We examined how one of the leading networks represented spacing and how often we had to predict activity for arrangements of motifs that the network had never seen.

#### *Distinguishing new sequences from new arrangements of motifs*

For each insert we predicted the $\log_2$ fold change in RNA relative to DNA estimated with DESeq2 [S27]. The insert was flanked on either side by a 10-bp adapter. Even before we varied the architecture or training procedure, we found that how we presented the insert to the network had a considerable effect on its predictions. With the weights of the released GRACE model fixed, the test correlation rose from 0.733 for the insert alone to 0.788 when we included the adapters and to 0.805 when we also averaged predictions for both orientations. We thus evaluated all models on the GRACE library using both orientations of the flanked insert. Refitting GRACE with the original training procedure gave a similar test correlation ($r = 0.803$). We measured progress from this refit. For Fig. 2d we rounded validation correlations to three decimal places to match the value in the replication log for the released model ($r = 0.826$).

We used all 49,310 training inserts in each fit and ranked the models by the fraction of variation in measured activity they explained ($R^2$) on 3,630 validation inserts. Since we kept the size of the training set fixed, we could follow the same models on validation and test inserts throughout the search. The coding agents could use the validation scores to guide successive revisions of a model. We withheld the test scores. By the 17th completed fit, we had already obtained 85% of the eventual improvement in validation $R^2$ (Supplementary Fig. 4c). On test inserts, the same fit accounted for only 32% of the improvement from our refit ($R^2 = 0.644$) to the model we selected on validation data ($R^2 = 0.655$). Of the 474 completed fits, 435 outperformed our refit on validation inserts, yet 122 of these failed to do so on test inserts. Many of these models shared a lineage. Judging by the validation scores alone, we would have overestimated how quickly we were improving predictions on new inserts.

Two networks, C440 and C441, tied for first on validation data. C440 multiplied features at pairs of positions up to 29 bases apart and pooled the products separately for each distance. The same two motifs five or six bases apart could thus contribute differently to a prediction. To see how often the network had encountered an arrangement of motifs during training, we first compared the 30-bp inserts before adding adapters. Of the 3,993 test inserts, 79 also occurred in the training or validation set. Excluding these matches, C440 still outperformed our refit of GRACE (test $R^2$ of 0.643 versus 0.634). Yet two inserts can differ at several bases and still contain the same two motifs at the same spacing. Comparing the motif arrangements annotated by Fan and colleagues, we found that only 24 of the original 3,993 test inserts had an arrangement absent from training. We were thus mainly predicting the activity of familiar arrangements in new sequence backgrounds. To assess how well we could predict activity at a new spacing, we would need to withhold that spacing across backgrounds for the same pair of motifs.

#### *Training faster predictors on the original and perturbed inserts*

In the initial search we asked the agents to introduce mutations, insertions and deletions during training to see whether we could improve predictions on the original validation inserts. Three of the resulting models performed less well than their parents. A fourth, C376, used milder perturbations and was among the 20 models we selected for the ensemble. One difficulty with augmenting the training data in this way is that we may change precisely the feature we want the model to learn. For instance, if we insert a base between two motifs, the activity we measured at the original spacing may be a poor estimate of the activity at the new spacing.

Having several accurate networks gave us a way to estimate the activity of each altered sequence. Even though the networks made highly correlated errors on the original test inserts (mean pairwise $r = 0.948$), averaging their predictions improved test $R^2$ from 0.655 for C440 to 0.674 for the first five networks in validation order and 0.679 for all 20. We used these 20 networks as teachers to predict the activity of every training insert and 20 perturbed copies of each, giving us 986,200 additional examples. We applied one or two EvoAug transformations [S2] with equal probability, drawing from substitutions, insertions, deletions, inversions, translocations and reverse complementation. We ran three searches for individual networks, or students, each targeting a different range of inference speeds. We trained the students to predict the mean and standard deviation of the 20 teachers’ predictions for each insert.

To assess how much the additional examples helped, we trained the starting network in each speed range with and without them. Including the perturbed inserts increased test $R^2$ on the original inserts by about 0.004 for the fastest and slowest networks and reduced it by 0.003 for the intermediate one. Since we combined several kinds of perturbations in each fit, we could not isolate the effect of changing motif spacing.

In these searches we wanted to see how accurately a student could predict measured activity by learning from the teachers alone. When some agents included measured activity in the loss, we asked them to restrict the loss to the teacher predictions and checked the implementation in each program. Of the 227 fits, 25 used measured activity, including three proposed after we gave this instruction. We analyzed these fits separately, using measured activity on validation inserts to select checkpoints in both groups (Supplementary Fig. 14a). Of the 202 students trained on teacher predictions alone, 112 exceeded the highest test $R^2$ among the 20 teachers and two exceeded the ensemble. Since the designs differed between the two groups, we could say little about how including measured activity in the loss would affect a given student.

Even before the agent revised any of the starting designs, the first student in each speed range (C1) predicted activity more accurately than C440, the teacher we had selected on validation data. The three students gave nearly identical test correlations ($r = 0.815$–$0.816$ versus 0.811 for C440). The slowest of the three students evaluated about as many sequences per second as C440. The fastest student evaluated more than twice as many (63,290 versus 27,088). Each student had the benefit of learning from all 20 teachers.

To compare the two rounds of searches without sacrificing the speed of GRACE, we considered models at least as fast as our refit (60,585 sequences per second on a V100, Supplementary Fig. 15a). We used the full training set in both rounds. Of the 474 fits in the initial search, 176 were at least this fast. The highest test correlation among them was 0.819. In the same speed range, 21 of the 34 students trained on teacher predictions alone exceeded this correlation. Including students that also trained on measurements gave a similar fraction (26 of 42). We compared unrounded correlations and speeds retrospectively and counted repeat fits separately.

When we relaxed the speed requirement, the comparison depended on which models from the initial search we considered (Supplementary Fig. 15b). Of the 202 students trained on teacher predictions alone, 32 were both faster and more accurate than the teacher with the highest test correlation (C376, $r = 0.8212$). The model with the highest test correlation in the initial search, C467 ($r = 0.8251$, 50,973 sequences per second), was outside the 20 we had selected on validation data. None of the 202 students surpassed C467 on both measures.

The three student searches together took 37.7 V100-hours of training, compared with 61.5 for the initial search, including our reference fit and fits we stopped early. These estimates exclude the time we spent generating teacher predictions. By directing the second round of searches toward distillation, we thus found many fast and accurate models with less training time than we had spent on the initial search. We did not continue the initial search in parallel, so we could not determine how much more computation we would have needed to obtain comparable models by training directly on the measurements.

##### *Predicting the effects of single-base substitutions in a second B-cell line*

Two students in the fastest group, C69 and C81, tied for the highest validation $R^2$ across all three searches and had identical test and variant correlations. C69 predicted activity on GRACE test inserts almost as accurately as the ensemble ($r = 0.824$ versus 0.825) while making 39 times as many predictions per second (Supplementary Table 3a). Without further training, we used this student, the teacher we selected on validation data (C440) and the ensemble to predict the effect of changing a single base. Fu and colleagues assayed both alleles of each variant in a different Epstein–Barr virus-transformed B-cell line [S16]. The difference in activity between the two alleles, or allelic skew, gave us a measurement of the effect of the substitution. We withheld these measurements from training and model selection.

Fan and colleagues reported 1,719 variants after excluding those with both an absolute $\log_2$ allelic skew of at least 0.1 and a false-discovery rate of at least 0.05 [S4]. We also required the two 150-bp oligos released by Fu and colleagues to differ only at position 75 (zero-based). Six pairs failed this check. For each of the remaining 1,713 pairs, we scored a 50-bp window centered on the substitution and subtracted predicted reference activity from predicted alternate activity. We correlated predicted and measured effects across all 1,713 variants, including the 319 with significant effects (absolute $\log_2$ allelic skew $> 0.6$ and false-discovery rate $< 0.05$).

Although we selected the student on its predictions of activity for pairs of motifs, it retained the accuracy of the ensemble in predicting the effects of single-base substitutions in this second assay. The correlation between predicted and measured effects was 0.562 for the student, 0.567 for C440 and 0.563 for the ensemble, compared with 0.534 for released GRACE (Supplementary Fig. 17a). We fitted each student once. Given the mixed effects of perturbing the training inserts in the paired comparisons, we could not attribute this generalization to augmentation.

### Supplementary Note 4. PARM campaign

Two overlapping fragments of a promoter can differ considerably in activity if one includes a binding site for a transcription factor that the other lacks. In a massively parallel reporter assay (MPRA), Barbadilla-Martínez and colleagues measured the activity of overlapping fragments from thousands of human promoters in several cell lines [S5]. They also measured how changing one base at a time affected the activity of ten promoters. We searched for networks that predicted the activity of individual fragments in K562 cells. With these measurements, we could assess how well the models distinguished strong promoters from weak ones, identified the more active fragments of a given promoter and predicted the effects of single-base substitutions.

##### *Searching for predictors of promoter activity in K562 cells*

Since fragments from the same promoter could share much of their sequence, we kept them together when dividing the data into training, validation and test sets. We used the folds from the original study, reserving fold 0 for validation and the published test set for evaluating predictions on new promoters. Four members of the released five-fold PARM ensemble had been trained on fold 0. We thus refitted PARM without this fold to follow the progress of the search and used the released ensemble for the comparison on the test set.

The fragments ranged from 93 to 600 bp. In addition to varying the network architecture and training procedure, we let the coding agent decide where to place each fragment in the input window and how to use the two DNA strands. We trained each design on all 3.10 million training fragments and ranked the models by the fraction of the variation in reporter activity ($\log_2$ reads per million) they explained on validation fragments. Our second search started with the PARM refit and the results of varying its training settings in the first search. By the 45th of 198 completed fits in the second search, we had achieved 73% of the eventual improvement in validation $R^2$ over the refit (Fig. 2b). On test fragments, $R^2$ rose from 0.702 for the refit to 0.745 for this early design (C55) and 0.763 for the design that ranked first on validation data (C239). We had thus achieved a similar fraction of the improvement on new promoters (70%) by the same point in the search.

As we followed the search, we noticed that some networks ran out of time before completing their training schedules. We increased the time allowed per fit from four to 6.5 GPU-hours. All 20 finalists came after this change and 18 used more than four hours. The agent continued to revise the networks, so we could not separate the contributions of longer training and changes to the designs. Many finalists paired filters across the two strands in the initial convolutional layers and processed sequence features at progressively lower resolution. The three leading designs differed in how they combined features at different resolutions (Supplementary Fig. 6a–c), yet their test correlations ranged only from 0.872 to 0.874. For comparison, the released PARM ensemble reached 0.833, MPRA-LegNet 0.855 and the fine-tuned AlphaGenome encoder 0.864 (Supplementary Fig. 2). Averaging predictions across the 20 finalists raised the correlation to 0.881.

##### *Distinguishing fragments of the same promoter*

A network that assigned the same activity to every fragment of a promoter could still achieve a high correlation across the library if it accurately predicted which promoters were most active. We thus averaged the measured activities of the fragments from each of the 5,020 test promoters and did the same for the predictions. Across promoters, the fine-tuned AlphaGenome encoder predicted the means more accurately than our ensemble ($r = 0.970$ versus 0.959). We next subtracted each promoter's mean from the activities of its fragments, separately for the measurements and predictions. When we correlated these differences across fragments, the order reversed. Our ensemble reached 0.820 and the encoder 0.780. For the PARM refit, the corresponding correlations were 0.937 for promoter means and 0.758 for differences within promoters. Our ensemble thus improved most over the PARM refit in distinguishing fragments of the same promoter. This was also where it outperformed the encoder.

Even two overlapping fragments can differ at many positions. To assess how precisely the models could identify the bases that contributed to activity, we used the saturation mutagenesis measurements from the same study (GEO GSE301246) [S5]. We scored the 232-bp inserts without refitting the models and excluded random-sequence controls. We averaged each barcode's $\log_2$ reads per million over replicates and subtracted the promoter's wild-type mean from each mutant's mean over barcodes. We predicted the effect of each substitution by averaging the difference between mutant and wild-type predictions over both orientations. We correlated predicted and measured effects separately for each promoter in K562 and averaged the ten correlations. The encoder again outperformed the ensemble (mean $r = 0.463$ versus 0.437). Predicting how much activity changed when a promoter fragment included or excluded a region gave us only limited guidance about how well a model could identify the individual bases responsible.

##### *Reusing the K562 designs in other cell types*

Evaluating millions of fragments with all 20 networks would be costly each time we wanted to make predictions in a new cell type. We thus ran a second round of searches in K562 for individual networks, the students, that could reproduce the predictions of the 20 finalists, the teachers. We screened students on half the training fragments in three ranges of inference speed, giving equal weight to how well they predicted the mean and the standard deviation of the teachers’ predictions on validation fragments. The teachers could also supply targets for sequences that had never been assayed. To see how much these additional sequences helped, we fitted each of 20 selected student architectures twice on the full training set, keeping the teachers and all other training settings fixed.

In one fit we used only the assayed fragments. In the other we replaced each fragment half the time with one of four altered copies chosen at random. We applied two different EvoAug transformations [S2] to generate each copy and used the teachers’ predictions for that sequence. Including these copies improved the correlation with measured activity on unaltered test fragments for all 20 architectures (median gain 0.0049, Supplementary Fig. 14b). Only one student trained on the original fragments alone outperformed the most accurate individual teacher, compared with twelve after augmentation. We thus included the altered fragments when training students in the other cell types.

Since the authors had assayed the same fragments in each cell line, we could first apply the K562 ensemble directly to the test fragments and compare its predictions with measurements in six other cell lines. Correlations ranged from 0.640 in U2OS to 0.791 in HepG2. In HepG2 the K562 ensemble even outperformed the released PARM ensemble trained on HepG2 measurements (0.776, Supplementary Fig. 17d). The measured activities in K562 and HepG2 themselves correlated at 0.83. A model could thus predict activity quite accurately in HepG2 by learning which fragments were active in both cell lines while missing which ones changed activity.

We next kept the architectures and training settings selected in K562 and trained the teachers from scratch on measurements from each of the six cell lines and from K562 cells after heat shock. We kept the same fragments and folds in all seven conditions. In each, we used the new ensemble to train the same 20 student designs. For each student we kept the checkpoint that best reproduced the ensemble on validation fragments. We then selected a teacher and a student by their $R^2$ against measured validation activity in that condition. In HepG2, retraining raised the ensemble’s test correlation from 0.791 to 0.831 (Supplementary Fig. 12a). The selected student reached 0.829, the selected teacher 0.821 and the fine-tuned AlphaGenome encoder 0.808. A single student thus retained nearly all of the improvement we obtained by retraining the ensemble in HepG2.

For a laboratory collecting new measurements, it would be useful to know whether a design that worked well in K562 would also be a good choice for a new cell type. To see how much we gained by fitting all 20 and choosing among them, we compared the teacher that ranked first in K562 (C239) with the teacher selected in each new condition. We trained both on measurements from that condition. The largest absolute difference in test correlation across the seven conditions was 0.004, in HCT116. Training C239 seven times took 43.1 of the 671.5 V100-hours recorded for the 140 teacher fits, excluding the original K562 search and distillation. Much of the benefit of the search was thus available at the cost of training one model per condition.

In distilling the predictions of all 20 teachers, we could likewise choose a single student design in K562. The student design that ranked first in K562 (A_e26) again ranked first on validation measurements in six of the seven new conditions. The rankings of the other students varied more. Across the 20 designs, the rank correlation between test performance in K562 and in the new cell line ranged from 0.50 in U2OS to 0.98 in HepG2 (Supplementary Fig. 12b). In every condition, the student selected on validation measurements came within 0.003 of the ensemble’s test correlation (Supplementary Fig. 12a). We also came within 0.003 in all seven conditions by choosing A_e26 in K562 and using that design throughout. Choosing one student in advance could thus save us the cost of comparing students, although we still had to retrain the teachers to supply its targets.

##### *Predicting substitution effects across cell lines*

The saturation mutagenesis experiment provided a second way of assessing how well the models generalized. The authors had measured the effects of the same 5,847 substitutions in all seven cell lines, excluding K562 after heat shock. We used the individual teacher and student that best predicted fragment activity on the validation set in each cell line. Some of the assayed loci may overlap training fragments, but we withheld substitution effects from training and selection. For each of the ten promoters in each cell line we correlated predicted and measured changes in activity relative to the wild type. Across the 70 promoter–cell pairs, the mean correlation was 0.462 for the encoder, 0.423 for the students, 0.406 for the individual teachers and 0.414 for the ensembles (Supplementary Fig. 16b). Students outperformed their ensembles in five of the seven cell-line averages and in 36 of the 70 individual comparisons.

These 70 comparisons involved only ten sets of substitutions. If a model captured the effects of substitutions in one promoter particularly well, it could have an advantage in all seven cell lines. We thus averaged paired differences in correlation within each promoter and resampled promoters with replacement 50,000 times (seed 52). We used the 2.5th and 97.5th percentiles of the mean differences to estimate intervals conditional on the cell lines assayed. The encoder exceeded the ensemble by 0.048 on average (95% interval, 0.008 to 0.098). The mean advantage of the student was 0.009 (95% interval, $-0.007$ to 0.032), consistent with a small gain or a small loss from replacing the ensemble with the student.

The measurements themselves varied in reproducibility. In U2OS, replicate correlations fell below 0.5 for five promoters. We repeated the comparison on the 30 promoter–cell pairs retained in the original study [S5]. The authors used a different criterion for this subset, requiring a Pearson autocorrelation of at least 0.5 between mean substitution effects at adjacent positions. This favors promoters in which substitutions at neighboring bases have similar effects. Across these pairs the encoder, ensembles and students averaged 0.642, 0.603 and 0.602, respectively. The encoder outperformed the ensemble in six of the seven cell-line averages (Supplementary Fig. 16c).

Grouping these same comparisons by promoter helped explain why the encoder’s advantage appeared so consistent across cell lines. At *LDLR*, the encoder led in all seven cell lines (mean $r = 0.735$ versus 0.638). At *NEAT1*, the ensemble led in all three retained cell lines (0.392 versus 0.290). Giving each of the seven represented promoters equal weight in the paired analysis, we estimated a mean advantage of 0.046 for the encoder (95% interval, $-0.025$ to 0.127). For a given promoter, the same model often predicted substitution effects more accurately in several cell lines. With so few promoters, we had much less information about which model to choose for a new promoter.

### Supplementary Note 5. PRO-cap campaign

In predicting transcription initiation from DNA sequence, we would like to know both where transcription begins on each strand and how often it begins in a region. PRO-cap maps the capped ends of newly synthesized RNA. The distribution of these ends across bases and strands gives us an initiation profile, and the total number of reads gives us a measure of how frequently transcription begins in the region. We used the K562 measurements from the ProCapNet study [S6] to search for networks that predicted both quantities. When we retrained the leading models to improve their predictions, most predicted the initiation profiles more accurately. Yet they made larger errors in estimating how often transcription began. We would have missed this distinction had we relied on correlations alone.

#### *Revisiting an idea from the pilot search*

We kept the chromosome split and the prediction task of ProCapNet. Given 2,114 bp of sequence, a network predicted the distribution of read ends jointly over both strands of the central 1,000 bp and the log of one plus the total count in that interval. The training chromosomes included 22,501 peaks of initiation and 59,699 regions where the DNA was accessible to DNase but showed no detectable initiation. To distinguish active initiation from accessibility alone, we sampled one of these accessible regions for every seven peaks in each epoch of our ProCapNet refit. We shifted the input windows by up to 200 bp. When calculating the profile loss, we used the Umap k36 mask [S28] to exclude positions where reads could not be mapped reliably.

We let the coding agent vary the architecture, the loss on the two outputs and the training procedure. We evaluated each model on initiation peaks from chromosomes set aside for validation. For each peak we calculated the Pearson correlation between predicted and measured profiles across positions and strands. We averaged these correlations over peaks, giving each peak equal weight regardless of how often transcription began there. To also reward accurate estimates of the amount of initiation, we measured the fraction of the variation in log counts the model explained across peaks ($R^2$). We gave the two measures equal weight in the score that guided the search.

We first ran a pilot on half of the training loci. To compare the most promising ideas from the pilot with new proposals on the same data, we retrained a representative of each of four lineages on all the training loci at the start of the main search. By the second completed fit, one of these models had already surpassed our 25-epoch refit of ProCapNet. In the seventh fit, we also improved on this reference by changing how we trained ProCapNet. It took ten fits for a newly proposed architecture to do so. The pilot thus contributed to how quickly we found a competitive model in the main search.

One idea we might have discarded on the basis of the pilot was to treat the DNA upstream and downstream of a potential start site differently. A network that used separate convolutions to read the sequence in the two directions had performed poorly. Later in the search the agent proposed first using a shared network to identify sequence features. Two branches, which we refer to as directional towers, then combined these features separately on either side of each position. In the design that eventually ranked first (C166), the agent used the shared network from one earlier design (C144) and an idea from another (C154) that allowed the two branches to exchange information (Supplementary Fig. 8e).

In setting up the main search we had initially allocated 75% of proposals to exploring new families. Halfway through, we devoted this share to refining existing lineages. C166 was the 171st of 242 fits after the reference, and 18 of the top 25 models used directional towers. Yet several networks combined information across positions quite differently and recovered much of the same improvement. On the test chromosomes, we again averaged the profile correlation and the fraction of variation explained in log counts. C166 scored 0.586 compared with 0.493 for ProCapNet trained with the same budget. A network that shifted groups of features by fixed distances along the sequence before combining them reached 0.569. Another used long convolutions and enforced reverse-complement symmetry throughout the network, reaching 0.557. Across the search, 181 of the 189 distinct new network implementations outperformed the matched ProCapNet reference on validation data. The prevalence of directional towers among the leaders thus gave us little indication of how many other architectures had also worked well.

#### *Choosing teachers for distillation*

The 20 networks we selected as teachers had each been trained for up to 25 epochs. Since their predictions would serve as targets for training a single, faster network, the student, we wanted to see whether we could improve these predictions with more training. We refitted each teacher on the same loci for up to 100 epochs, with one epoch of warm-up followed by cosine decay to 1% of the initial learning rate. For 17 of the fits, we allowed training to stop after ten epochs without improvement. The other three ran for all 100 epochs. In choosing which checkpoint to retain, we used the same measure of accuracy we report in Fig. 3b, the mean of the profile and log-count correlations, evaluated on validation peaks.

We compared each refitted model with its original fit on the same 4,334 peaks on the test chromosomes. By the mean of the two correlations, 16 of the 20 models improved. By the score we had used to guide the search, all 20 became less accurate (Supplementary Fig. 34). The two scores differed only in how we assessed the counts. Adding a constant to every predicted log count, for example, leaves its correlation with the measurements unchanged. So does multiplying every prediction by the same positive factor. Either change can increase the squared error and thus lower $R^2$. A model could accurately identify the promoters with the most initiation while systematically overestimating how often transcription began there.

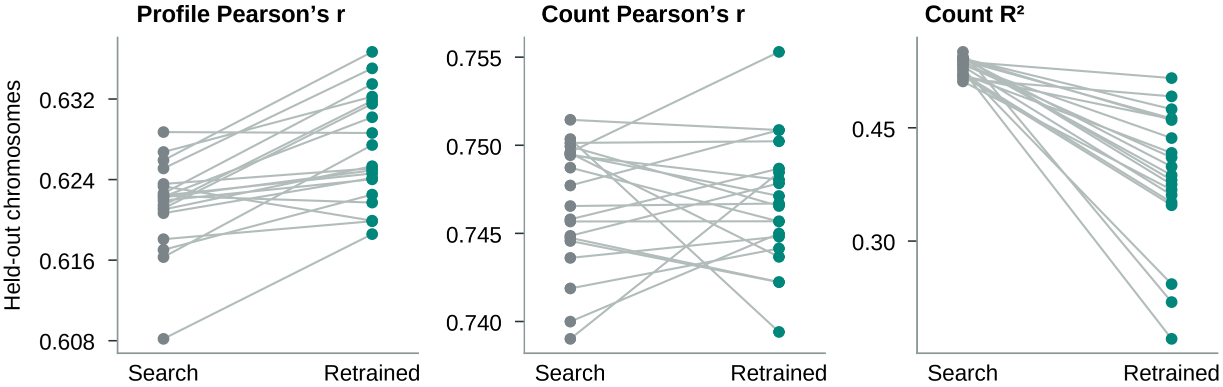


**Supplementary Figure 34. Refitting improved predictions of where transcription began in 17 of 20 models but increased squared error in log counts in all 20.** Each line joins two fits of the same model trained on the full training set. We selected checkpoints using profile correlation together with count $R^2$ during the search and with count correlation when we refitted the models. From left to right, we show mean profile correlation within peaks, correlation of log counts across the same held-out peaks and the fraction of variation in log counts explained by the model. Count correlation changed little even as count $R^2$ fell. The vertical scales differ.

Profile correlation improved in 17 of the 20 pairs. For log counts the correlation increased in 11 and decreased in nine, with little change in the mean. Yet count $R^2$ declined in every pair, falling from 0.551 to 0.219 for C166. The distinction also mattered in comparing the teachers with other models. For Fig. 2a we refitted ProCapNet and Cherimoya [S29] for up to 100 epochs using Adam with a constant learning rate of 0.0005 for both networks. All 20 refitted teachers outperformed the refitted ProCapNet in count correlation. Only seven did so in count $R^2$.

Averaging predictions can reduce errors that differ from one model to the next. To see how much of the discrepancy remained after ensembling, we averaged positional probabilities and log counts separately across the 20 teachers, without further averaging over sequence orientations. With the refitted teachers, the ensemble’s profile correlation rose from 0.644 to 0.654 and its count correlation from 0.757 to 0.761, while count $R^2$ fell from 0.552 to 0.442. We thus obtained slightly more accurate profiles for distillation at the expense of larger errors in the predicted amount of initiation. We had changed the training duration, the learning-rate schedule and the criterion for selecting checkpoints together, so we could not attribute this loss of calibration to any one of these changes.

##### *Distilling predictions of initiation and the variation among teachers*

Two teachers could agree on how often transcription began in a region and disagree about which base was the start site. To retain this information in a single network, we trained students to predict the mean and sample standard deviation across teachers of the log probability of initiation at each base on each strand. We trained them to predict the same two quantities for the log count in the region. We stored all four targets for the original sequences. To avoid evaluating all 20 teachers on every sequence we perturbed during training, the starting procedure sampled three teachers at each step for these sequences [S30]. We scored the students by how closely they reproduced the teachers on validation peaks, averaging four correlations. We calculated the two profile correlations within peaks and the two count correlations across peaks.

In a pilot we trained 18 students using predictions from the original 25-epoch fits. With the refitted teachers, we ran separate searches in three ranges of inference speed relative to ProCapNet. The student that most closely reproduced the teachers on validation peaks came from the fastest search (band C). We thus used four of its leading lineages to restart the two slower searches, lifting their upper speed limits. To assess whether the changes also improved predictions of measured initiation, we compared the validation leaders before and after each restart on the same test peaks. The mean of the profile and count correlations rose from 0.681 to 0.696 in band A and from 0.658 to 0.695 in band B (Supplementary Fig. 35a,b). Since we relaxed the speed limits at the same time, we could not isolate the contribution of sharing designs between searches.

In a separate search that allowed slower students, we initialized a student with the weights of a refitted teacher (e221) and added outputs for the variation among teachers. The student that most closely reproduced the teachers’ predictions on validation peaks in this search (0/e24) reached a mean correlation of 0.701 with measured initiation on test peaks, between that of the most accurate individual teacher (0.693) and the ensemble (0.708, Supplementary Table 3a). This was close to the highest test correlation we observed among all 132 students trained with the refitted teachers (0.702, Fig. 3b). Yet we gained little in accuracy by allowing slower networks. The student we selected after restarting band B (C22) reached 0.695 while evaluating more than six times as many sequences per second as 0/e24 (1,328 versus 215). Even 0/e24 made 14.3 times as many predictions per second as we estimated for the 20 teachers evaluated in sequence (15 per second).

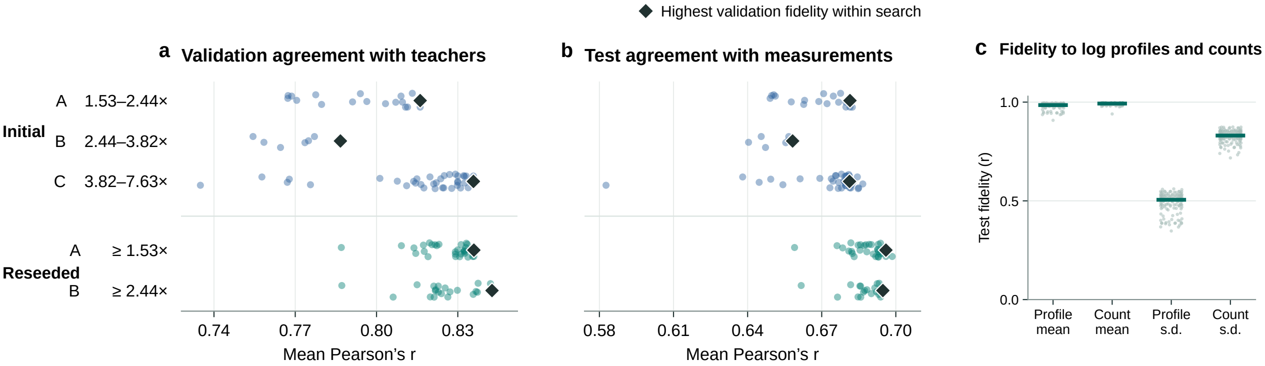


**Supplementary Figure 35. Predicting transcription initiation and reproducing the variation among teachers. a,b**, Each point represents one of 111 students from three initial searches and two restarts. Rows indicate the allowed inference speeds relative to ProCapNet. We selected students (diamonds) by how closely they reproduced the ensemble on validation data (mean of four correlations in a). When we introduced lineages from speed range C into ranges A and B and removed the upper limits on speed, the students we selected improved both on this score and in predicting measured initiation on test peaks (mean of two correlations in b). **c**, Test correlations with each of the four ensemble targets for all 132 students trained with the refitted teachers, including 21 from the slowest search. Of these 21, we initialized 15 with teacher weights and six at random. The median correlation (bars) was 0.985 for the mean log profile and 0.505 for its standard deviation. We excluded the 18 pilot students trained with the earlier checkpoints.

The students reproduced some aspects of the ensemble’s predictions much more closely than others (Supplementary Fig. 35c). Across the 132 students trained with the refitted teachers, the median test correlation with the mean log initiation profile was 0.985. For the standard deviation at the same positions it was only 0.505. For log counts the corresponding correlations were 0.993 and 0.831. Thus, even when a student closely reproduced the ensemble’s average profile, it was considerably harder to identify the individual bases at which the teachers disagreed than to estimate how much they disagreed about the total amount of initiation in a region.

### Supplementary Note 6. K562 ATAC-seq campaign

In ATAC-seq, the transposase Tn5 preferentially inserts into accessible DNA. We refer to regions with a high concentration of insertions as peaks. Given the DNA sequence of a peak, we wanted to predict where Tn5 would insert and how often. To predict accessibility throughout the genome, we also need to distinguish these peaks from regions with little or no signal, which we refer to as background. In our initial searches in K562 cells, we included background regions in training and evaluated the models only on peaks. Some of the models that most accurately predicted differences among peaks had particular difficulty distinguishing peaks from background.

#### *Redirecting the search to account for accessibility outside peaks*

We used the K562 measurements and chromosome split from the ChromBPNet study [S7]. To evaluate more designs in each of three searches, we used the same half of the training data, comprising 92,805 peaks and 92,746 background windows matched to peaks for GC content. We started with the CAPY Y-net. Given 2,114 bp of sequence, a shared network, the encoder, identified features that two branches then used to predict the distribution of Tn5 insertions along the central 1,000 bp, pooled over strands, and the log of one plus the total number of insertions in this interval. We kept this arrangement fixed and allowed the coding agent to modify the encoder, either branch and the training procedure.

In the first search, we evaluated both predictions on the 17,611 validation peaks on chromosomes 8 and 20. We calculated the Pearson correlation between predicted and measured insertion profiles across positions within each peak and averaged these correlations over peaks. We gave equal weight to this measure and the correlation between predicted and measured log counts across peaks. A model could systematically overestimate the number of insertions and still give a high correlation. In the second search, we thus replaced count correlation with the fraction of the variation in log counts explained by the model ($R^2$).

One of the leading designs restricted the loss on counts to peaks. On inspecting its predictions, we found that it often predicted high accessibility where we measured little signal. Across the 17,728 background windows on the validation chromosomes, its log-count correlation was 0.106 and its $R^2$ was $-4.26$. Predicting the mean observed log count for every background window would have given a smaller mean squared error. We had given the agent considerable latitude in deciding how to use the background regions in training, yet neither of our scores gave it any indication of how well a model predicted accessibility in these regions.

During the second search, we added a third term to the score, count $R^2$ across peaks and background windows pooled together. We gave all three terms equal weight. We then rescored earlier designs and started a third search with our reference network and ten designs from the first search, using the revised score throughout. To see how common these errors were, we reevaluated the models on the same validation regions. We had checkpoints for 112 fits from the second search and 165 of the 178 fits we scored in the third (Supplementary Fig. 10). The fraction explaining less than half of the variation in log counts across peaks and background fell from 32 of 112 to two of 165.

These errors were particularly common among the models we would have chosen for their accuracy on peaks. Of the 112 models from the second search, the one that ranked first on peaks alone ($R^2 = 0.633$) fell to 105th when we included the background ($R^2 = 0.067$). All 20 models that ranked highest on peaks explained less than 15% of the variation across peaks and background (median $R^2 = 0.079$). In the third search, the corresponding 20 models had pooled $R^2$ values of 0.647–0.681 (median 0.666). We could thus select models that accurately predicted differences among peaks and still distinguished them from the genomic background. The starting designs and the results available to the agent also changed between searches, so we could not attribute this improvement to the change in score alone.

Across the 178 fits we scored in the third search, 155 outperformed the starting network trained on the same half of the data. The leading model (C193) reached a validation score of 0.703 compared with 0.668 for the starting network (Supplementary Fig. 4f). Several designs addressed a difference between how we trained and evaluated the network. In the original multinomial loss, a peak with twice as many insertions could contribute twice as much to learning the profile, whereas we gave each peak equal weight in the score. Some designs reduced the contribution of peaks with many insertions to the loss. Others added a correlation term that gave all peaks equal weight. Several leading designs also stopped the count loss from updating the shared sequence features partway through training while continuing to refine the profile. We often saw these changes inherited together, making it difficult to assess their individual contributions.

We selected 20 models by their best validation scores, retaining separate fits that shared network code. A design we had marked for exclusion during the search (C220) ranked 24th, leaving the selection unchanged. We retrained the 20 models on all the training data. One fit (C216) diverged. For the remaining 19, the initial validation rankings agreed more closely with those on the same validation regions after full training (Spearman $\rho = 0.62$, Supplementary Fig. 3c) than with those on the test chromosomes ($\rho = 0.34$). The model that ranked fourth in the initial screen (C225) made the most accurate predictions on the test set after full training.

Although the screen gave us limited guidance in choosing among these 19 models, all 19 improved on the starting network. On chromosomes 1, 3 and 6, the models scored 0.665–0.684 on the three-term objective, compared with 0.647 for the starting network trained on all the data, 0.581 for our K562 fit of ChromBPNet and 0.643 for Cherimoya refitted with its published training procedure [S29]. The largest improvement was in predicting differences in accessibility among peaks. Relative to the starting network, the median gain in peak-count $R^2$ was 0.064, compared with 0.016 in pooled count $R^2$ and 0.009 in profile correlation.

To compare how well the models distinguished peaks from background, we asked how many background regions we would call accessible if we wanted to recover 90% of the 66,474 test peaks. We averaged the predicted log counts across the 19 models and used the tenth percentile of these predictions on peaks as our threshold. We set the threshold for ChromBPNet and Cherimoya in the same way. Of the 66,474 matched background windows, we would have called 45.7% accessible with ChromBPNet, 29.3% with Cherimoya and 24.0% with the ensemble. We could thus recover the same number of peaks as ChromBPNet while calling about half as many background regions accessible.

##### *Selecting students for accurate predictions of measured accessibility*

To make predictions more rapidly, we searched for individual networks, the students, that could reproduce both the average predictions of the 19 teachers and the variation among them. In forming the ensemble we had averaged insertion probabilities at each base and log counts for each region. We trained each student to predict the mean and standard deviation across teachers for both the log probability at each base and the log count for the region. In the first three rounds of searches we ranked students by how well they reproduced these four quantities on validation regions. The leading student in the first round reproduced the mean log profile with $r = 0.995$. On the test chromosomes it predicted measured accessibility more accurately than any other student in this round, yet its score (0.658) fell below that of every teacher. In the next two rounds we started from networks we had already trained to predict accessibility. All 26 students reproduced the mean log profile about equally well on validation regions ($r = 0.996$–$0.999$), yet their scores for predicting measured accessibility in the same regions ranged from 0.689 to 0.708, compared with 0.715 for the ensemble.

In the fourth round, we thus used the accessibility measurements themselves to help us choose among students. We ran three searches on half the training data, each targeting a different range of inference speeds. We gave the agents summary scores for earlier models, including validation and test scores for the ensemble and the leading teacher. The agents had no access to the test regions themselves. To rank new students, we used the same three measures of accuracy on validation regions as we had for the teachers, giving a small bonus for speed. We still required students to predict where the teachers disagreed, so we also assessed how well they reproduced the standard deviations across teachers for both profiles and counts (Methods).

For the original sequences, we could estimate this variation using predictions we had stored from all 19 teachers. For sequences we altered during training, we saved computation by sampling three teachers [S30]. Since the variance we estimated from three predictions was less precise, we weighted the Gamma likelihood for each variance estimate by its degrees of freedom, 18 for the original sequences and two for the altered sequences. The initial loss also included a divergence between profiles weighted by counts and errors in centered log probabilities and mean log counts. We allowed the agent to revise this loss. We retrained 15 students on all the training windows, keeping their original initializations and training procedures and removing the speed bonus. Five also learned from measured accessibility on the unaltered windows.

Three of the 15 students scored slightly higher than the ensemble on the three-term objective on the K562 test chromosomes. The largest difference was for S-C13 (0.6877 versus 0.6857, Supplementary Fig. 36a,b). Its advantage in peak-count $R^2$ (0.498 versus 0.488) outweighed small losses in the other two terms. When we used correlations for all three comparisons, the ensemble was more accurate on each, with a mean correlation of 0.8310 compared with 0.8294 for S-C13. Thus, the student made smaller squared errors in predicting the strength of peaks even though its predictions correlated slightly less well with the measurements. By either measure we retained much of the accuracy of the ensemble in a single model that evaluated 309 sequences per second, 11.5 times the estimated speed of running the teachers in sequence.

On the validation regions, the predictions of S-C13 correlated closely with both ensemble means ($r > 0.998$) and somewhat less well with the standard deviations across teachers (0.826 for profiles and 0.891 for counts). We also examined how much we could learn about errors in the ensemble's predictions from the variation among the teachers themselves. Across test loci, the standard deviation of the 19 count predictions correlated only weakly with the absolute error of their mean ($r = 0.22$). Even if a student could reproduce this standard deviation exactly, agreement among the teachers alone would give us little indication of how closely the predicted count would match the measurement.

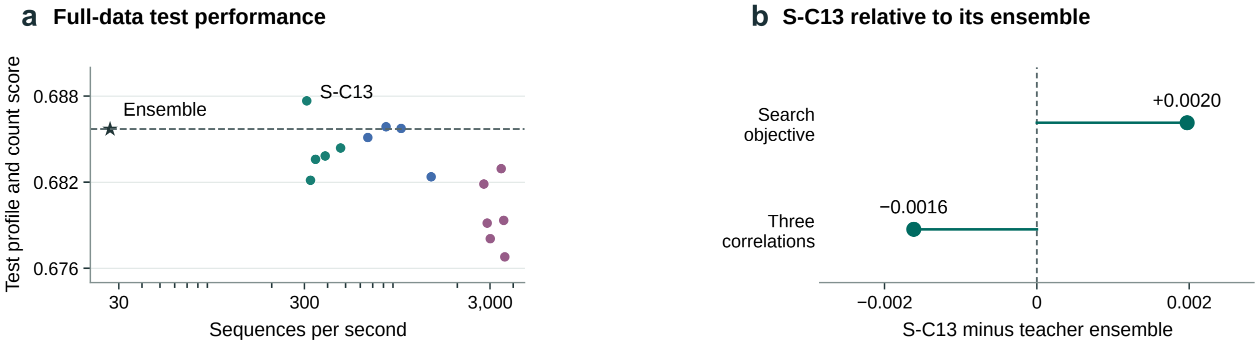


**Supplementary Figure 36. The relative accuracy of a student and its teachers in K562 depended on how we scored read counts.** **a**, We retrained 15 students on all the training data and compared their test scores and inference speeds with those of the 19-teacher ensemble (star). The dashed line gives the ensemble score. We put inference speeds on a common V100 scale. **b**, We subtracted the ensemble score from that of the student S-C13 on the same test regions. S-C13 had a lower squared error on peak counts and scored higher on the search objective, which averaged profile correlation and two count $R^2$ values. When we used Pearson correlations for all three measures, the ensemble performed better on each (Supplementary Table 3).

##### *Predicting accessibility in another cell type and the effects of single-base changes*

To assess how well the architectures and training procedures we selected in K562 generalized to a new cell type, we repeated both stages of training on ATAC-seq measurements from the lymphoblastoid cell line GM12878 without further tuning. We trained the 19 teachers from scratch on 196,086 peaks and 195,967 matched background windows. We then used the predictions of this new ensemble to train each student from its original initialization. Fourteen of the 15 students completed training. Across 62,929 held-out peaks and as many background windows, all 19 teachers and 14 students outperformed the released GM12878 models of ChromBPNet and Cherimoya in all three correlations, for profiles within peaks, log counts across peaks and log counts across peaks and background together (Supplementary Fig. 11a–c). We did not train the starting encoder–decoder on GM12878, so we could not estimate how much the search improved on this design in the new cell line.

For comparison with AlphaGenome [S11], we restricted both evaluations to the 42,355 peaks and 44,847 background windows also held out during its pretraining. We compared insertion profiles over the same 1,000 bp and used the log of summed coverage for AlphaGenome counts (Supplementary Fig. 11f). The ensemble more accurately predicted where insertions occurred within a peak ($r = 0.895$ versus 0.879). AlphaGenome more accurately predicted how accessible one region was relative to another, both across peaks (0.810 versus 0.749) and across peaks and background together (0.918 versus 0.876).

Two regions of the genome can differ in many features that influence accessibility. In predicting the effect of a variant, we often want to distinguish between two sequences that differ at a single base. To assess how well the models trained in GM12878 distinguished such sequences, we used two studies that identified variants associated with differences in chromatin accessibility or DNase sensitivity in lymphoblastoid cells [S13, S15]. We reserved the two DART-Eval panels [S14] for evaluation and used the variants designated for comparison in each. In the accessibility panel (syn60756043), we classified those labeled positive with $P \leq 0.001$ as quantitative trait loci (QTLs) and those labeled negative with $P > 0.001$ as controls. In the DNase panel (syn60756039), we used labels 1 and $-1$ for QTLs and controls, respectively.

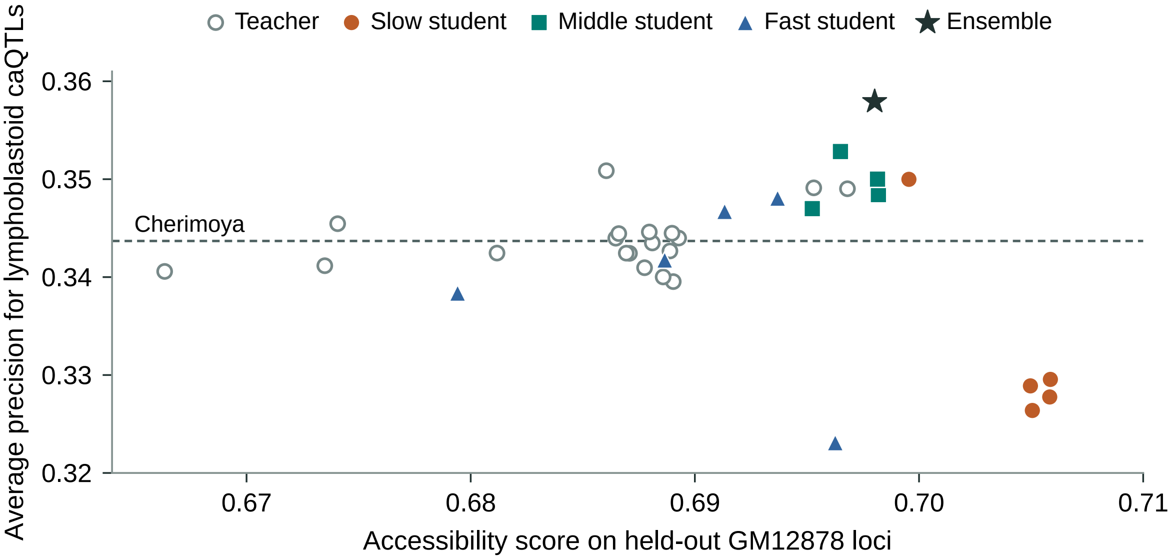


**Supplementary Figure 37. Predicting accessibility across genomic regions and the effect of changing a single base.** For each of 19 teachers, their ensemble and 14 students, we compared two measures of accuracy. On held-out regions in GM12878 we averaged the profile correlation, $R^2$ for peak counts and $R^2$ for counts across peaks and background (horizontal axis). In lymphoblastoid cells we measured average precision for distinguishing variants associated with changes in accessibility from controls (vertical axis). Seven students outperformed the released GM12878 model of Cherimoya (dashed line) on the variant comparison. The four students that scored highest across regions all fell below it. Symbols distinguish the speed ranges we specified for the K562 student searches.

We centered each sequence window on the variant, predicted the log count for each allele and averaged the difference over the two sequence orientations. For AlphaGenome we summed the GM12878 ATAC signal over the central 501 bp of a 1-Mb input. To distinguish QTLs from controls, we ranked variants by the absolute value of the predicted difference, irrespective of which allele we predicted would be more accessible. Across 11,068 accessibility QTLs and 197,804 controls, the ensemble reached an average precision of 0.358, compared with 0.344 for Cherimoya and 0.389 for AlphaGenome (Supplementary Fig. 11d). Among the significant QTLs alone, we also compared the direction and magnitude of the predicted effects with the measurements. The ensemble and Cherimoya gave similar correlations with signed effects (0.648 and 0.650), compared with 0.689 for AlphaGenome.

Of the 14 students, seven surpassed Cherimoya in average precision for accessibility QTLs. Yet the four students that ranked highest on the three-term score for regional accessibility all fell below Cherimoya (0.326–0.330, Supplementary Fig. 37). On the second panel, comprising 560 DNase-sensitivity QTLs and 26,813 controls, all 14 fell below Cherimoya (Supplementary Fig. 11e). Although the improvements in predicting accessibility across regions carried over consistently from K562 to GM12878, we would have overlooked the students most sensitive to the effects of single-base changes had we relied on these predictions alone to choose a model.

### Supplementary Note 7. CREsted campaign

In choosing an enhancer to drive expression in one cell type, we are often just as interested in the other cell types in which it might be active. One way to identify candidate enhancers is to look for regions of the genome that are accessible in the cell type of interest and relatively inaccessible in the others. In mouse motor cortex, most accessible regions are shared across cell types. A network that predicts accessibility accurately across these regions could thus perform quite poorly on the regions we would be most interested in using as enhancers.

In the CREsted study, Kempynck and colleagues used the mouse motor cortex data from Zemke and colleagues [S9] to train DeepBICCN2 in two stages. They first trained the network on all peaks of accessibility and then fine-tuned it on peaks specific to relatively few cell types [S8]. We used this distinction to guide two searches. In the first, we varied the architecture and how we trained the network on all peaks. In the second, we kept the network fixed and varied how we fine-tuned it. We also had a way to assess how well the resulting predictions would serve us in choosing enhancers. Ben-Simon and colleagues delivered enhancers in viral vectors to mice and identified the cell types in which they drove expression [S17]. We used the 171 enhancers in the CREsted benchmark [S8] to see whether the models that best predicted accessibility could also identify enhancers specific to a given cell type.

#### *Searching for networks that predict accessibility across all peaks*

From 2,114 bp of DNA, we predicted the number of Tn5 insertions measured by ATAC-seq in the central 1,000 bp for each of 19 cell types. We calculated the correlation between predicted and measured log counts across peaks for each cell type and averaged the 19 correlations. Of the 49,936 peaks on the test chromosomes, 8,198 met CREsted's criterion for cell-type specificity. The more the insertions at a peak are concentrated in a few cell types, the higher its Gini coefficient. We compared the same models on all peaks and on those above the Gini threshold. Even our choice of a published predictor depended on which peaks we scored. Across all peaks, the released DeepBICCN model outperformed DeepBICCN2 ($r = 0.743$ versus 0.717). On specific peaks the order reversed (0.700 versus 0.767, Supplementary Fig. 2). DeepBICCN had been trained on mean coverage and DeepBICCN2 on cut sites. We evaluated both on the same cut-site measurements.

In a pilot search we let the coding agent vary both the network and how to fine-tune it. Starting with DeepBICCN2, the agent made mostly small changes to the architecture. We thus restarted with a minimal network, leaving more of the design to the agents. Even then, seven of the first eight proposals used the same type of layer, a bidirectional state-space layer. We stopped five of these runs and asked the agents to explore other architectures. This gave us five designs from different families with which to start the next search. We also wanted to be able to tell whether an improvement on specific peaks came from the choice of network or from how we fine-tuned it. We thus deferred fine-tuning and used performance across all validation peaks to guide the search.

To compare more designs, we trained each on the same 40% of the 440,993 training peaks. We refitted DeepBICCN2 on this subset to measure progress during the search. Its mean validation correlation was 0.799, compared with 0.821 for the best of 118 fits (Supplementary Fig. 4g). For the test comparisons we used the released DeepBICCN2 weights. Although we explored eight families of networks, the ten that ranked highest on validation data all used selective-kernel convolutions. At each position along the DNA, these layers learn how much weight to give filters that consider different lengths of surrounding sequence. We chose one of these networks, R125, for the fine-tuning search.

#### *Retaining accuracy across all peaks during fine-tuning*

When we continued training R125 on the 73,326 cell-type-specific training peaks alone, the correlation on specific peaks on the validation chromosomes increased from 0.749 to 0.781. Across all validation peaks, however, it fell from 0.818 to 0.748. We reasoned that we could limit this loss by occasionally showing the network examples from the broader set of peaks, a continual learning approach known as replay. Starting from the same pretrained network, we drew a quarter of each batch from the broader set and asked the network to predict their measured counts. In both fits we selected the checkpoint with the highest correlation on specific validation peaks. With replay we recovered most of the lost accuracy across all peaks ($r = 0.813$), at a cost of 0.007 on specific peaks (Supplementary Fig. 20a).

Since these two correlations changed in opposite directions, we used both to guide a search over ways of fine-tuning R125. We asked the agent to vary the training procedure while keeping the architecture and starting weights fixed. We compared 29 procedures in 40 fits. To select checkpoints we now used a weighted average of the two validation correlations. Since our main interest was in specific peaks, we initially gave their correlation twice the weight of the correlation across all peaks. After five fits we increased this weight to four times that across all peaks and rescored the earlier fits. Four procedures finished within 0.0001 of one another on the revised score. Of these, we chose the one that retained the highest correlation across all peaks (R36, Supplementary Fig. 21a).

In our first attempt at replay we had asked the network to predict the measurements again. Since we wanted to preserve what it had already learned, we could instead ask it to reproduce its own earlier predictions. R36 combined replay with distillation in this way [S31, S32]. In each batch the network learned from measured counts on 64 specific peaks and from the predictions of a frozen copy of R125 on 32 peaks drawn from the broader set. The weight on the replay loss decreased by 0.3 each epoch from 1 to a minimum of 0.1. On specific peaks R36 also added a term to CREsted's loss to improve the Pearson correlation for each cell type. On the test chromosomes, R36 and ordinary fine-tuning on specific peaks alone gave the same correlation on specific peaks to three decimal places (0.783). Across all peaks R36 retained more accuracy (0.796 versus 0.772, Supplementary Fig. 20b).

We had developed this procedure using a single network pretrained on a subset of the data. To see how well it generalized, we pretrained 20 designs on the full training set and applied R36 to each, using a frozen copy of the corresponding network for replay. We had selected these designs from the first 117 fits, before the eventual validation leader, R126, finished. Two LambdaNetworks overflowed in half precision during fine-tuning. For the remaining 18 networks we compared predictions on the same test peaks before and after fine-tuning. The median gain in correlation on specific peaks was 0.017 and the median change across all peaks was less than 0.001. Averaging the predictions of the 18 networks gave correlations of 0.810 and 0.823, respectively. We could thus use the same procedure to improve predictions on specific peaks across a range of architectures with little loss in accuracy across all peaks.

##### *Using enhancer activity in mice to guide the choice of students*

The ensemble could evaluate only 35 sequences per second on a V100 GPU. To find faster predictors, we used the 18 networks as teachers and searched for individual networks, or students, that could reproduce their average predictions. The students could also learn from the measured counts. In a pilot, generating predictions from the teachers for perturbed sequences took a median of 77% of each training epoch. To avoid repeating this calculation for each student, we stored the teachers' predictions for the unperturbed sequences at the same 40% of peaks used in the architecture search. For two peaks on which R130 gave non-finite predictions we averaged the other 17 teachers. We reused these predictions across four searches targeting different inference speeds (Supplementary Fig. 14c, which excludes the cost of computing these predictions in advance). We reserved the more costly step of labeling EvoAug perturbations for the finalists.

Within each speed range we ranked students by how well they predicted measured accessibility, using the same weighting of specific and all validation peaks as in the fine-tuning search. To select an enhancer, however, we need to compare predictions for the same sequence across cell types. Adding the same positive constant to the predicted log counts for one cell type, for example, would leave the correlation across peaks unchanged yet make many enhancers appear more specific to that cell type. For each of the 171 enhancers we divided its predicted accessibility in the desired cell type by the sum across all 19 types. We ranked enhancers by this fraction and measured how well the ranking favored vectors that drove expression in that cell type in mice. We calculated average precision for each of the 17 cell types with at least one annotated target and averaged over these types.

Across the 174 students, models that predicted accessibility more accurately on specific test peaks tended to rank the enhancers more accurately as well (Spearman $\rho = 0.502$). This relationship was of little help in choosing among the 50 students in one speed range (E3, $\rho = -0.030$). For example, two students we identified after examining both scores, R9 and R18, had the same accessibility correlation to three decimal places (0.759), yet their mean average precisions on the enhancer panel were 0.765 and 0.181 (Supplementary Fig. 20d). We saw a similar change in rank even before distillation. Of the 18 teachers, R134 ranked first on both sets of test peaks and last on enhancer targeting (0.722). R129 predicted accessibility slightly less accurately on specific peaks (0.789 versus 0.795) and ranked first on enhancer targeting (0.795). From the rankings alone we could not tell how much of the difference arose from the relative scales of the predictions across cell types.

Sixteen of the 50 students in E3 had a mean average precision below 0.60. After examining all 174 students, we required a mean average precision of at least 0.60 when choosing which designs to retrain on the full dataset. In the first speed range (E1), we chose the five eligible designs with the highest weighted validation correlations. In each of the other three we chose five at different speeds within 0.01 of the leading validation score. The 174 students included E1 R23, whose fit we interrupted when we reduced the number of epochs we allowed without improvement. We resumed this fit from its checkpoint outside the search. Since we had searched the first range on H100s and the others on V100s, we timed all finalists again on a V100.

We trained the 20 students from scratch, drawing half of each batch from a pool of 20 EvoAug perturbations per peak [S2] labeled by the teachers. We thus changed both the amount of training data and the types of perturbations used in training. Although the teachers had already been fine-tuned, we wanted to see whether the students would also benefit from fine-tuning on specific peaks and their perturbed copies. For replay on the broader sample of peaks we used the predictions of the ensemble. All 20 students improved on specific test peaks and lost accuracy across all peaks, with median changes in correlation of $+0.004$ and $-0.006$, respectively (Supplementary Fig. 21b). Compared with the teachers, the students thus gained less on specific peaks and lost more across all peaks.

After training on the full dataset and fine-tuning, we compared the student and teacher with the highest validation scores in their respective groups (E1 R23 and R119). On held-out chromosomes, the student predicted accessibility at cell-type-specific peaks more accurately than the teacher in all 19 cell types (mean $r = 0.806$ versus 0.793) while evaluating 291 sequences per second. Even at 1,627 sequences per second, a second student (E2 R24) reached 0.798, slightly above the highest test correlation of any individual teacher (0.795). All 20 students outperformed the released DeepBICCN and DeepBICCN2 models on specific test peaks. The two students also ranked the enhancers about as accurately as the ensemble (mean average precision of 0.797 and 0.788 versus 0.786). Of the 20 students, 19 outperformed DeepBICCN (0.690) and nine outperformed DeepBICCN2 (0.767). None of the five fastest matched DeepBICCN2 (Supplementary Fig. 18a,b).

The range of speeds over which we could improve on DeepBICCN2 thus depended on what we wanted to use the model for. Had we considered only accessibility at cell-type-specific peaks, we would have had little reason to exclude even the fastest students. Measuring where the enhancers drove expression gave us information we could use to guide this choice. We used the same 171 enhancers to select and evaluate the students. We would need measurements on additional enhancers to assess how well this choice generalizes.

### Supplementary Note 8. Enhancer–gene mapping campaign

A gene may have several accessible regions nearby, any one of which could regulate its expression. Conversely, an accessible region may lie near several genes. To assess how well we could distinguish among these possibilities, we used the K562 screens assembled by Gschwind and colleagues [S18]. In these screens, researchers perturbed candidate regulatory elements with CRISPR and measured the expression of the proposed target genes. Expression fell significantly for 471 of the 10,356 element–gene pairs tested. We wanted to know how well we could have identified these pairs from chromatin measurements and which measurements helped us favor one pair over another.

#### *Searching for informative combinations of chromatin measurements*

We started with the Activity-by-Contact (ABC) model [S33]. For each candidate enhancer of a gene, ABC multiplies an estimate of its activity by how often it contacts the promoter and divides by the sum of these products over all candidate enhancers of the gene. We estimated activity from the geometric mean of the normalized counts for DNA accessibility (DNase) and histone acetylation (H3K27ac). We estimated contact frequency from a Hi-C map averaged across cell types [S34], using genomic distance where measurements were missing. ENCODE-rE2G uses DNase alone to estimate activity in its ABC score and combines this score with seven other features in a logistic regression [S18]. We reasoned that by searching over the features of a regression, we might identify combinations of measurements that would also be useful in a simple rule like ABC.

For each gene tested, we considered accessible elements within 5 Mb of its transcription start site. We wanted the agent to explore how to estimate enhancer activity, so we gave it access to measurements beyond the DNase and H3K27ac signals used by ABC. For example, it could use H3K4me3 to distinguish a promoter from an enhancer or compare the signal at an element with that in a wider window. It could also use measurements along the intervening DNA to estimate contact. The regions targeted by CRISPR need not coincide exactly with the accessible elements. In fitting each regression, we labeled an element–gene pair positive if any perturbation overlapping the element significantly reduced expression of that gene. In evaluating the predictions, we assigned each tested pair the highest score among overlapping elements paired with that gene, or zero if none overlapped. We withheld one chromosome at a time when fitting the regression and pooled the predictions for the withheld chromosomes. We used average precision to measure how highly the regression ranked the 471 pairs for which expression fell. As we moved down the ranked list, we weighted the precision at each threshold by the increase in the fraction of these 471 pairs we recovered. Since we gave the agent this score after each evaluation, the perturbations on every chromosome informed the choice of features (Supplementary Fig. 38).

#### *Searching for predictors that work with and without Hi-C*

With Hi-C, the first regression improved average precision from 0.604 for ABC to 0.715. After 248 evaluations, the leading regression reached 0.751. For many cell types, however, we lack a Hi-C map. To isolate the effect of losing this measurement from that of changing cell type, we returned to the same K562 perturbations. We withheld both the K562 and averaged Hi-C measurements, along with the ABC scores calculated from them, and refitted the two regressions. The first regression still scored 0.684, whereas the one we had selected after 248 evaluations fell to 0.354. In improving on the first proposal, we had selected a regression that relied much more heavily on Hi-C.

We thus carried 20 designs into a second search in which we fitted each proposal twice, with and without Hi-C. In both fits the regression could use genomic distance and evidence of chromatin loops from a separate assay, ChIA-PET. We gave equal weight to average precision with and without Hi-C and also considered the number of fitted parameters when choosing which designs to revise. At evaluation 470 of 552, we found the regression with the highest mean score (0.762). This regression, C452, reached 0.767 with Hi-C and 0.757 without it. Even without a contact map, the new regression ranked pairs slightly more accurately than the previous one had with a map.

The scores of the 14 leading regressions ranged from 0.7607 to 0.7623. For the 13 with recorded pairwise comparisons, the median rank correlation was 0.9997. Many of these regressions combined similar measurements in different ways. In C452, for instance, one feature compared the activity and contact of each enhancer with those of other enhancers near the same gene, much like ABC. Another measured the share of the enhancer’s contacts with each candidate gene, weighting contacts by promoter activity. To see how well each feature ranked pairs on its own, we fitted a regression with that feature alone. To see how much of that information we could recover from the other features, we also removed each feature in turn and refitted the remaining coefficients on the same chromosomes. For comparison, we refitted the eight-feature ENCODE-rE2G logistic regression without a penalty, replacing missing values with zero and transforming each feature as $\ln(|x|+0.01)$. We averaged the scores with and without Hi-C in all three comparisons.

The revised activity–contact score alone gave an average precision of 0.630, close to the 0.625 of our ENCODE-rE2G refit (Supplementary Fig. 24). Yet removing it from C452 and refitting the other ten features reduced the mean by only 0.012. Had we judged the score solely by how much we lost on removing it, we might have overlooked how well this single combination of measurements worked on its own. We thus used the regressions as a starting point for a search over simpler rules.

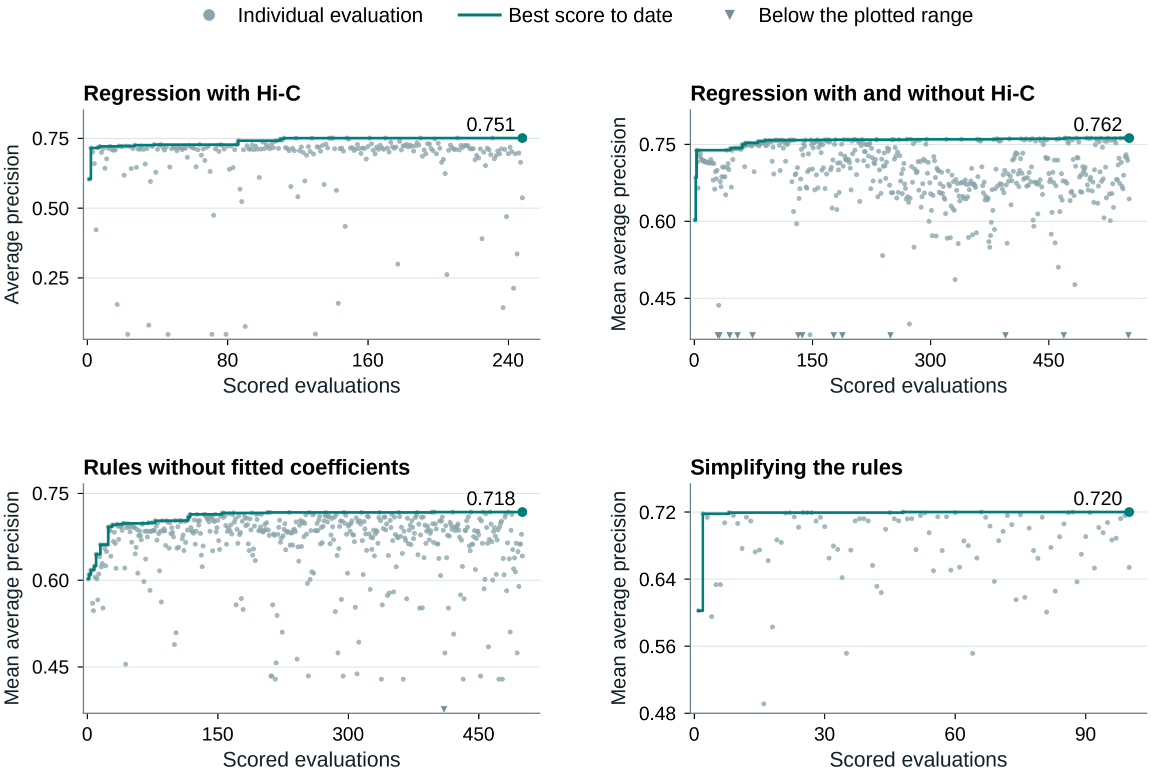


**Supplementary Figure 38.** **Searching for enhancer–gene predictors we could use in cells without a Hi-C map.** In the four original searches we used average precision on 10,356 K562 pairs. We first fitted regressions with Hi-C. Refitting the leading regression without Hi-C reduced average precision from 0.751 to 0.354. When we gave equal weight to predictions with and without Hi-C, the new leader reached 0.767 and 0.757, respectively. We used this mean to search for rules without fitted coefficients and to simplify them. Points show individual evaluations, including starting designs and repeats, in order of completion. Lines follow the best score in each search. Triangles mark scores outside the plotted range. For the three follow-up searches in Fig. 5 we used the area under the precision–recall curve calculated as in Pritchard et al. [S37].

##### *Comparing enhancers near the same gene and genes near the same enhancer*

One proposal from the regression search already took the form of an activity–contact rule with no fitted weights (C499). We started a search for rules of this kind, allowing the agent to vary how it estimated activity and contact and how it normalized scores across pairs. After 14 evaluations, we gave the agent C499 and ideas from other designs in the regression search. These included ways to account for competition among promoters and to distinguish enhancers from promoters using H3K4me1 and H3K4me3. We restricted the measurements and numerical constants it could use, excluding gene-body signals, RNA abundance and gene-expression flags. To favor simpler rules, we counted the distinct input columns and occurrences of nontrivial constants in each equation. Although the agent could no longer fit coefficients to the perturbations, we still used the same K562 measurements to choose among equations.

We continued to score each proposal by the mean of the two average precisions. From 0.602 for ABC, the score rose to 0.692 by evaluation 24 and to 0.718 by the end of 500 evaluations. We took two rules (C437 and C468) into a further 100 evaluations, asking the agent to simplify the equations so that we could interpret each term. The contact share rule (C28) appeared at evaluation 29 of this search and scored 0.714 with five terms. The highest-scoring rule (C46) used seven terms and scored 0.720. The shorter equation thus retained about 95% of the improvement of C46 over ABC. We could now examine how each term affected the ranking of candidate pairs.

Consider an accessible region with high H3K27ac. ABC would assign it high activity, yet the region could itself be the promoter of a nearby gene. C28 combines accessibility at the element with measurements of two histone marks over a wider, 2-kb window. In addition to H3K27ac, it uses H3K4me3, a mark enriched at active promoters [S35]. The higher the element’s H3K4me3 percentile in that cell type, the more C28 discounts its activity, except when the element is the target gene’s own promoter. The rule also allows contact frequency to fall more slowly with distance for more active target promoters, giving distant elements relatively more weight. When a cell-specific Hi-C map is available, C28 takes the geometric mean of this distance estimate and the scaled Hi-C measurement (Supplementary Table 8c).

For an element $e$ and a gene $g$, C28 assigns the score

$$S_{eg} = \frac{A_{eg}C_{eg}}{\sqrt{\sum_i (A_{ig}C_{ig})^2}} \sqrt{\frac{C_{eg}}{\sum_j C_{ej}}}.$$

Here $A_{eg}$ is the estimated activity of the element, $C_{eg}$ is its estimated contact with the promoter, $i$ indexes candidate elements for gene $g$ and $j$ indexes candidate genes for element $e$. Like ABC, the first factor compares enhancers near the same gene. C28 divides the activity–contact product by the square root of the sum of squared products, giving more weight in the denominator to the strongest alternatives. The second factor compares genes near the same enhancer. The larger the fraction of the enhancer's contacts with this gene, the less the score is discounted. Hecker and colleagues also apportioned enhancer activity among genes in generalized ABC, in their case before normalizing over elements [S36].

For example, suppose a gene has two candidate enhancers with unit activity. The first contacts the promoter with a frequency of 3 and the second with a frequency of 4 in the same units. ABC gives the first enhancer a score of $3/7 = 0.429$. If this gene is the enhancer's only candidate target, C28 gives it $3/5 = 0.600$. Now suppose we include a second candidate gene that the first enhancer contacts with frequency 1. None of the measurements for the original pair have changed. The ABC score stays the same, whereas the C28 score falls to $(3/5)\sqrt{3/4} = 0.520$. Thus, the score of a pair depends on which other genes we consider. We restricted the candidate genes to those tested in each screen.

**a** **Contribution of individual terms in the contact share rule (C28)**

| K562 search | With Hi-C | Without Hi-C | Mean |
| --- | --- | --- | --- |
| **Average precision of C28** | **0.732** | **0.695** | **0.714** |
| **Change in average precision relative to C28** | | | |
| Omit contact share | −0.036 | −0.042 | −0.039 |
| Use ABC normalization | −0.045 | −0.046 | −0.046 |
| Omit H3K4me3 discount | −0.037 | −0.043 | −0.040 |
| Use ABC activity | −0.066 | −0.072 | −0.069 |
| Omit promoter adjustment | −0.012 | −0.011 | −0.011 |
| Omit Hi-C | −0.037 | 0.000 | −0.018 |

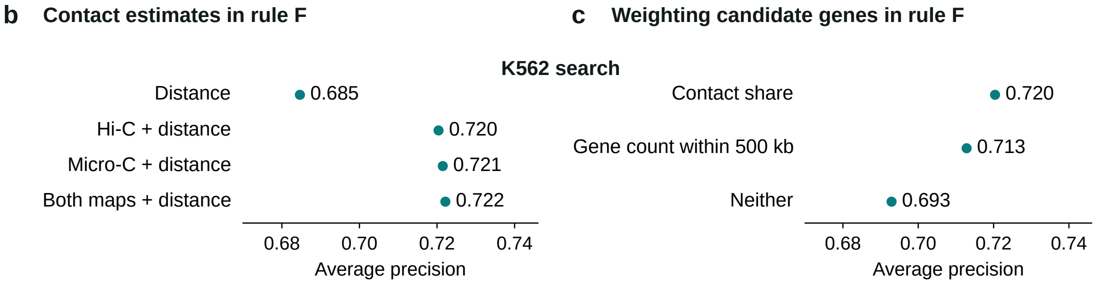


**Supplementary Figure 39. Contributions of activity and contact to the original K562 rule.** **a**, We varied one component of the contact share rule (C28) at a time and scored the same 10,356 K562 pairs used in the original search. The top row gives average precision with and without Hi-C and the mean used to select rules. Teal indicates a decrease relative to C28. We took the highest score among overlapping elements in this search. For Fig. 5 and Supplementary Table 7 we summed their scores and calculated AUPRC as in Pritchard et al. [S37]. To restore ABC normalization we removed the contact share and divided each activity–contact product by the sum of the products for the gene. ABC activity is the geometric mean of normalized DNase and H3K27ac counts. **b,c**, In rule F we omitted the adjustment for promoter activity in C28. **b**, We estimated contact from genomic distance alone or incorporated the indicated maps. **c**, We retained Hi-C and multiplied the score by the square root of the fraction of the element's contacts with the gene, the reciprocal square root of the number of candidate genes within 500 kb, or one. We counted a gene if its transcription start site was within this distance and set the multiplier to one if the count was zero.

*Contributions of the individual terms.* To isolate the contribution of the other candidate genes, we set the second factor to one, leaving the estimated contact between each enhancer and its proposed target unchanged. To restore ABC normalization in a separate comparison, we both removed the second factor and replaced the square root of the sum of squared products in the first factor with their sum. On the K562 screens used for the search, removing the second factor alone reduced mean average precision from 0.714 to 0.675, about as much as removing the H3K4me3 discount (0.674). Restoring ABC normalization reduced the mean to 0.668. Replacing our estimate of activity with that of ABC had a larger effect (0.645, Supplementary Fig. 39a).

*Counting nearby genes.* If an enhancer contacts several genes equally often, the fraction of its contacts with any one gene is simply the reciprocal of the number of genes. We thus wondered how much of the improvement we could recover by counting nearby genes. We used a simplified rule (F) in which contact falls off with distance at the same rate for all promoters. On the same K562 pairs, average precision rose from 0.685 when we estimated contact from distance alone to 0.720 with Hi-C and 0.721 with Micro-C (Supplementary Fig. 39b). We then kept Hi-C for the pair being scored and varied only the multiplier for the gene's share of contacts. Without this multiplier, average precision fell to 0.693. Replacing it with $1/\sqrt{\max(1,n)}$, where $n$ counts candidate genes with a transcription start site within 500 kb of the enhancer, gave 0.713 (Supplementary Fig. 39c). We could thus recover much of the improvement by counting nearby genes without measuring how often the enhancer contacted each of them. Whether these genes compete for enhancer activity remains an experimental question.

##### *Searching directly for enhancer–gene rules*

Our search for simple rules had been guided by the features of the regressions we found most informative. By the time we asked the agent to simplify C437 and C468, we had already excluded many other ways of combining the measurements. For instance, in going from the regressions to the rules, we had excluded information about the expression of the target gene. Yet knowing whether a gene is expressed in most cell types might help us predict how likely it is to respond to perturbation of a nearby enhancer. We thus started a follow-up campaign from ABC, allowing the agent to use any combination of the available measurements without fitting coefficients to the perturbation data. Initially, we placed no limit on the number of inputs or constants.

To compare these rules with published models, we adopted the scoring procedure of Pritchard and colleagues [S37, Tables S4 and S5]. We continued to use the same 10,356 K562 pairs to score each proposal. If a perturbation overlapped two candidate elements, we now summed their scores for the gene tested, whereas we had previously taken the larger score. We also integrated the precision–recall curve using the trapezoid rule in place of average precision. We rescored ABC and C28 in the same way. For C28, we obtained a mean average precision of 0.714 in the original search and a mean area under the precision–recall curve (AUPRC) of 0.698 with the new scoring procedure. With Hi-C, C28 scored 0.717 and without it 0.679. We selected rules by the mean and report AUPRC with all available inputs in Fig. 5a (Supplementary Table 7a).

We stopped the first search after seeing how complicated the equations had become. The highest-scoring rule we evaluated, C608, used 28 input columns and 18 occurrences of numerical constants (Supplementary Table 8d). For instance, for an enhancer between 10 and 100 kb from a promoter, the rule compares the two chromatin profiles across several histone marks and accessibility measurements. For a more distant enhancer, it uses the relative amounts of H3K4me3 and H3K27me3 at the promoter. To determine how much of the improvement we could obtain with a simpler equation, we returned to ABC and limited the agent first to eight input columns and then to six, allowing up to four distinct numerical constants in each search. We told the agent which approaches had worked well in the preceding searches. In the last search we also described the rule we had found with eight inputs. Although only the two K562 scores entered the search objective, we had inspected results on additional screens and let the agent know that some of the later gains in K562 had carried over poorly.

We obtained 626, 500 and 500 scores in the three searches, including repeat evaluations. In the first search we improved on C28 in K562 both with and without Hi-C at evaluation 73. With at most eight or six inputs, we first improved on C28 in both settings at evaluations 54 and 74, respectively. The highest mean AUPRC in each search was 0.750 for C608, 0.740 for C316 and 0.717 for C387. With Hi-C, C608 and C316 differed by only 0.002 AUPRC (paired 95% interval for C608 minus C316, $-0.007$ to 0.012, Fig. 5a). Without Hi-C the difference was 0.019 (0.007 to 0.031). Thus, how much we appeared to gain by allowing a more complicated equation depended in part on which measurements we had available. We used the same K562 perturbations to select these rules and to compare their predictions. The intervals describe the variation we observed on resampling pairs with the rules held fixed.

Counting each candidate once, 77 of 597 candidates in the unrestricted search, 33 of 477 in the search limited to eight inputs and 50 of 477 in the search limited to six came within 0.005 of the highest mean K562 AUPRC in their respective searches. Some candidates gave identical AUPRCs both with and without Hi-C. Counting each distinct pair of AUPRCs once reduced these numbers to 60, 18 and 42, respectively.

##### *How the rules distinguish among potential targets of an enhancer*

Consider again the enhancer that contacts two promoters with frequencies of 3 and 1. In C28 the first gene receives a larger fraction of the enhancer's contacts. In the promoter-weighted rule (C608), the second gene could rank first if its promoter were sufficiently active. In the enhancer-weighted rule (C316), the second gene could also rank first, for a different reason. Suppose the enhancer overlaps neither promoter and still contacts the first promoter three times as often as the second after we account for intervening CTCF loop anchors. If only the first gene is annotated as ubiquitously expressed, C316 multiplies its contact by $1/4$ when ranking the genes. The adjusted contact with the first promoter is now three-quarters of that with the second. The first gene thus ranks second, which further reduces its score by half (Fig. 5c). For a given enhancer, the estimate of its activity is common to both genes and cancels in this comparison. It still influences how the enhancer ranks among other candidate enhancers of either gene.

In the search limited to six inputs, the agent also explored how to compare candidate enhancers of the same gene. In three otherwise identical rules, the denominator included only the strongest candidate enhancer, the three strongest or all candidate enhancers (Supplementary Table 8c). Changing this denominator rescales all the scores for a gene by the same factor. It can thus affect which pairs we would select for an experiment across many genes without changing which enhancers we would choose for any one gene. The three rules differed by less than 0.0005 in mean K562 AUPRC. In WTC11, however, AUPRC rose from 0.465 with the strongest enhancer alone to 0.522 with the three strongest and was 0.517 with all of them.

Given how similarly C316 and C608 performed in K562 with Hi-C, we asked how often the two rules ranked the same gene first. For each of the 2,105 perturbed regions for which at least two genes had been tested, we ranked the genes by their final scores after summing over all overlapping elements. Both rules assigned zero to all genes for 231 regions. We excluded these and one other region with a tie for first place. For 204 of the remaining 1,873 regions, the two rules ranked different genes first. Perturbing 11 of these 204 regions significantly reduced expression of at least one of the genes tested. In three cases, expression of both proposed targets fell significantly. In six, expression fell significantly for only one of the two (one favored by C316 and five by C608). In the remaining two, expression fell significantly only for genes that neither rule ranked first.

##### *Applying the rules to additional perturbation screens*

When we first applied C28 and C387 to the Jurkat screen in the follow-up searches, both rules assigned a score of zero to every pair. In estimating enhancer activity, both multiply DNase by H3K27ac. We lacked H3K27ac measurements in Jurkat and had assigned zero to the missing signal. We thus substituted DNase at the element for H3K27ac, as in C316. With this substitution, AUPRC in Jurkat was 0.598 for C28 and 0.664 for C387. We used these predictions throughout Fig. 5 and Supplementary Tables 7 and 8.

On the 1,918 additional K562 pairs, AUPRC rose from 0.548 for ABC to 0.651 for C28, 0.663 for C387, 0.688 for C316 and 0.695 for C608 (Supplementary Table 7b). As in Pritchard and colleagues [S37], we pooled the 2,460 pairs tested in GM12878, HCT116, WTC11 and Jurkat and weighted each pair according to the evidence for a direct effect of the perturbation. The three rules we found in the follow-up searches gave similar AUPRCs on these pairs (0.613 for C387, 0.623 for C316 and 0.612 for C608, compared with 0.572 for C28). For each of the three comparisons with C28, the paired 95% interval for the difference included zero (Supplementary Table 8b).

WTC11 accounted for 1,921 of the 2,460 pairs tested, yet only 15 of the 72 pairs for which expression fell significantly. We thus omitted each cell type in turn, keeping the predictions and weights for the remaining pairs fixed. When we omitted WTC11, C28 ranked pairs more accurately than any of the three new rules (AUPRC 0.697 versus 0.613–0.661, Supplementary Table 8a). When we omitted any one of the other cell types, all three new rules still ranked pairs more accurately than C28. Pooling pairs also introduces comparisons between cell types. For example, changing the scale of the scores in Jurkat could affect how many pairs from Jurkat we ranked ahead of regulated pairs in HCT116 without changing the order of any two pairs in either screen.

The 33 candidates that came within 0.005 of the highest mean K562 AUPRC in the search limited to eight inputs spanned a much wider range of AUPRCs in WTC11 (0.404–0.485). With only 15 regulated pairs in this screen, changing the rank of even one of these pairs could have a considerable effect on AUPRC. We would thus be reluctant to choose among these rules on the basis of their performance in WTC11 alone.

With Hi-C, we obtained nearly the same accuracy in K562 using the ten terms of C316 as we did with the 46 terms of C608. The simplicity of C316 allowed us to examine how much each component contributed to its predictions by omitting it and rescoring the pairs in each screen (Fig. 5d,e). In the additional K562 screens, removing the weight for ubiquitous expression reduced AUPRC by 0.040. This weight affects both the score of a pair and the rank of the gene among the enhancer's potential targets. In GM12878 and HCT116, each candidate element had only one tested gene within 5 Mb. In these screens the rank was always one, so we could learn little about the utility of ranking genes. In GM12878, omitting the adjustment for intervening CTCF loop anchors reduced AUPRC by 0.077 even though we had a Hi-C map for these cells. Conversely, retaining this adjustment and estimating contact from distance alone gave nearly the same AUPRC as using the measured map (0.714 versus 0.709).

### Supplementary Note 9. Bolero campaign

In mouse motor cortex, we assessed how well a network predicted differences in accessibility among regions of the genome in a given cell type (Supplementary Note 7). A network could do quite well by recognizing regions that are highly accessible in most cell types. In developing human cortex, we were interested in how much the accessibility of the same region varied from one cell state to another. Since the DNA sequence stays the same, the network has to use what we tell it about the cell to predict these differences.

In developing Bolero, Liu and colleagues adapted Flashzoi, an accelerated implementation of the pretrained sequence model Borzoi, to predict accessibility from DNA sequence and a numerical representation of cell state [S38]. They trained Bolero on measurements from more than ten million cells across six mammalian species. We focused on one of these datasets, in which Wang and colleagues measured chromatin accessibility and gene expression in the same nuclei from developing human prefrontal and primary visual cortex [S39]. In the HumanBrainDev release of Bolero [S38], Liu and colleagues grouped 241,035 nuclei in similar states and pooled the measurements within each group. They provided a 30-dimensional representation of each of the 535 groups, or pseudobulks. By starting each fit with these same representations and the same Flashzoi architecture and pretrained weights, we could focus the search on how and where to incorporate information about cell state into the network.

#### *Searching over ways of incorporating cell state*

At each peak, we calculated the correlation between predicted and measured accessibility across a fixed panel of 100 states sampled from the 535. We were particularly interested in peaks that differed across states, so we averaged the correlations over the 60% of peaks with the greatest variation in measured accessibility. Bolero can also take as input a track of measured accessibility along the DNA in a reference cell state. We scored each model with and without this information and used the mean of the two scores to guide the search.

In optimizing performance on variable peaks, we wanted to retain accuracy across all peaks. We thus followed two additional correlations on validation data, one across peaks within a state and the other across states at a given peak. We averaged each over the two input conditions. Even a model that predicts which states have the highest accessibility at a peak could systematically underestimate how much they differ. To account for the magnitude of these differences, we also calculated the fraction of variation explained across states ($R^2$) with the reference track present. We required each of these three scores to fall no more than 0.005 below the corresponding score for our calibrated Bolero reference.

Bolero uses small networks, or adapters, that take the numerical representation of a cell state as input and make low-rank adjustments to the weights of individual layers in Flashzoi. We asked the coding agent to explore other ways to condition the model on cell state. The agents tried using cell state to determine the weights of the output layer, to scale and shift features within the network and to modify how the features were normalized. Two of the most accurate designs retained Bolero’s adapters and gave cell state a second influence on how the network used the DNA sequence.

In one design (C132), cell state influenced how features at one position along the DNA contributed to the representation at another. In an attention layer, the network compares a query at one position with keys at other positions to determine how much information to draw from each. By making the query and key depend on cell state, the network could attend to different parts of the same sequence in different cells. The agent proposed rank-eight updates to the query and key projections as well as to the value and output projections, allowing the information exchanged between positions to depend on cell state as well. Among designs that completed the initial training and made a single prediction per input, this model ranked first on validation data.

In the other design (C131), cell state influenced the length scale over which the network recognized changes in a feature. For example, a feature might vary sharply over a few bases within a broader region where that feature is abundant. The model could emphasize the local variation in one cell state and the broader pattern in another. To do so, it applied spatial filters as the features left the transformer and again as they entered the layers that predicted accessibility. Each filter divided the feature channels into 16 groups and represented variation along the DNA in 12 overlapping frequency bands. The cell-state representation determined how much to amplify or attenuate each band, starting with a gain of one for all bands.

We also let the agent vary the training procedure, including how quickly to update the pretrained weights relative to the adapters. We extended the first search from 150 to 180 evaluations and directed most of the additional proposals toward this choice of learning rates, conditioning the attention layers and averaging predictions over the two sequence orientations. We monitored the same 64 validation windows every 20,000 training examples to decide which fits to continue and which checkpoints to evaluate on all 695 validation windows. A separate search starting from Bolero’s original conditioning with a different coding agent stopped before convergence.

Stopping a fit that is unlikely to improve on the leading model frees up time to evaluate another idea. The difficulty is that two designs that ultimately perform about equally well may improve at quite different rates. For a model trailing the leader, EvoLoop proposed stopping after three consecutive declines in the validation score or if the recent rate of improvement suggested it would take more than ten additional checks to catch up. A reviewing agent could override this decision. We later extended the projection to 20 checks. We also relaxed a separate stopping criterion from three checks without a gain of 0.005 to five without a gain of 0.001.

We started 257 fits in the first search, including unsuccessful attempts that did not count toward the final budget. Of these, 113 stopped early. After inspecting the available test scores, we chose eight to resume, this time allowing ten checks without a gain of 0.001 and dropping the comparison with the leader. Six completed the additional training (Supplementary Fig. 22). The spatial-filter model had stopped at check 24. With further training it reached its highest validation score at check 33 of 40. Had we considered only the completed fits, we would have missed the spatial filters as an alternative to conditioning attention. Since we chose which fits to resume, we could not estimate how often other designs would have caught up.

##### *Comparing conditioning mechanisms on the same data*

In comparing the two designs with Bolero, we had to consider how much of an improvement we might expect simply from changing the training procedure. We first evaluated the released Bolero models [S38] on held-out genomic regions. At the most variable peaks, the mean correlation across cell states was 0.636 for the human model WholeHuman and 0.657 for the multispecies model Borzoi10M. Liu and colleagues trained both models on multiple datasets, including HumanBrainDev, with 50 pseudobulks per step and a learning rate schedule spanning 2,000,000 steps. We refitted the original model on HumanBrainDev alone, using ten pseudobulks per step, a learning rate decay over 250,000 steps and the checkpoint with the highest validation score. This fit stopped early and reached a test correlation of 0.638. Extending the allowance to ten checks without a gain of 0.001 raised the correlation to 0.660.

Both the attention and spatial-filter models improved on our initial refit. To see how well the training procedures developed in the search would work with Bolero’s original conditioning, we combined two ideas the agents had proposed. One was to update the pretrained weights more slowly than the adapters, which had to learn how to use the cell-state information. The other was to increase the adapter learning rate to 0.00015 and keep an exponential moving average of the weights. With both changes and a learning rate for the pretrained weights one tenth that of the adapters, Bolero’s original conditioning (C104) reached 0.671. With similar training procedures, conditioning attention (C132) gave a correlation of 0.672 and spatial filtering (C131) gave 0.673 (Supplementary Fig. 20c). We also tried two ways of combining attention and spatial filtering. Neither improved on the individual designs.

We fitted each design once, and the training procedures still differed in several respects. We resumed the spatial-filter model with a fresh optimizer and 500 warm-up steps, using a separate learning rate for its filters. For the attention model, we allowed five checks without improvement and selected check 29 of 30. For the model with the original conditioning, we selected check 36 of 41. We thus attached little significance to the order in which the three ranked. On this dataset, we could account for differences in accessibility about equally well by incorporating cell state in several quite different ways.

##### *Extending the models to predict gene expression*

Since Wang and colleagues measured RNA abundance in the same nuclei, we could extend the networks to predict expression as well as accessibility across the same cell states. After inspecting the accessibility test scores, we chose five models and compared three ways of training them to predict expression while retaining their accuracy on accessibility. We added an output layer to predict the log-transformed RNA count per million for each gene in each pseudobulk. In the 9,937 training windows centered on genes, we marked the position of each gene with a mask and continued to train the network to predict accessibility. Even if we maintained accuracy in these windows, we might lose accuracy elsewhere in the genome.

For the spatial-filter model (C131), we followed both predictions throughout training, evaluating expression for the same 64 genes and accessibility in the same 64 genomic windows at each validation check. When we trained all layers on both tasks from the outset, the correlation for accessibility across cell states fell from 0.667 to 0.546 in just two checks. In mouse cortex, revisiting a sample of the original training examples during fine-tuning had helped us retain accuracy across all peaks. We adapted this form of replay [S32] by drawing a third of the batches from the original accessibility windows. On these windows we asked the network to reproduce the predictions of a frozen copy of itself saved before training on expression [S31]. With replay the correlation for accessibility at the second check was 0.601. We had matched the number of updates. Some of the difference could thus be due to the network seeing a third fewer batches with expression measurements when we used replay.

Early in training, errors in the expression predictions could arise simply because the new layers had yet to learn how to use the existing features. We thus tried giving these layers time to learn before allowing the same errors to influence the shared weights. For the first five checks we trained only the new layers of the spatial-filter model. We then trained the network jointly on both tasks with replay, reducing the learning rates for the shared weights tenfold. In both procedures with replay we weighted the replay loss by 1, 0.7 and 0.4 over the first three intervals of joint training and by 0.1 thereafter.

With this staged training procedure, the correlation for accessibility was still 0.653 two checks after we began updating the shared weights (Supplementary Fig. 20e). At this point, however, the model predicted expression less accurately ($r = 0.347$) than when we trained all layers from the outset, either with replay ($r = 0.377$) or without it ($r = 0.413$). Had we stopped here we might have concluded that preserving accuracy on accessibility came at a considerable cost to expression prediction. As we continued training this model, the correlation for expression rose to 0.520 by the eleventh check of joint training, with little further change in accessibility ($r = 0.649$, Supplementary Fig. 23a). We had stopped the other two fits early, so we could not compare the three procedures at convergence.

In selecting checkpoints, we used the expression correlation alone for the fit without replay. For the two fits with replay, we gave expression twice the weight of accessibility. After staged training, we evaluated the spatial-filter model on held-out genomic regions. We averaged correlations across states over the most variable 60% of genes and of peaks separately. During validation we had scored a moving average of the weights, whereas at the selected checkpoint (joint check 11) we had saved only the unaveraged weights. These gave test correlations of 0.501 for expression and 0.655 for accessibility. Using the averaged weights at the end of training (joint check 21), the corresponding correlations were 0.538 and 0.657 (Supplementary Fig. 23b). The two estimates of accuracy differed more for the newly learned expression task than for accessibility. Since the two evaluations also differed in how long we trained the network, we could not determine how much of this difference came from averaging.

All five models completed staged training. To see how much we gained by combining their predictions, we again used the unaveraged weights at the checkpoint selected on validation data for each model. We averaged the predictions across models before calculating the correlations across states for each gene and peak. The ensemble improved on the spatial-filter model alone for both expression ($r = 0.562$) and accessibility ($r = 0.668$). Bolero’s WholeHuman-Gene model reached 0.547 and 0.581, respectively, and Borzoi10M-Gene reached 0.583 and 0.598. Although we had fine-tuned the pretrained network on only the developing human cortex dataset, we approached the accuracy of the multispecies model for expression and predicted accessibility more accurately. We had selected these networks for their ability to predict accessibility alone. Drawing on our experience with replay in mouse cortex helped us extend them to a second task while retaining much of their accuracy on the first.

### Supplementary Note 10. Hi-C campaign

Hi-C measures how often pairs of genomic regions come into contact. Regions within a chromatin domain tend to contact one another more frequently than they contact regions on the other side of a domain boundary. We can thus locate boundaries by looking for dips in the frequency of contacts spanning each position along a chromosome. We refer to this pattern of contact frequencies along the chromosome as the insulation profile. Many of these dips occur at the same positions in different cell types. For example, we obtained a correlation of 0.740 with the measured insulation profile of HepG2 simply by using the profile of GM12878 as our prediction.

In a cell type for which we lack a Hi-C map, we often have measurements of chromatin accessibility, histone modifications and the binding of proteins involved in organizing chromatin. We wanted to know how well a simple rule could use these measurements to predict contacts and, in particular, where we would expect domain boundaries to differ from those in other cell types. Over the course of six searches, we evaluated 3,917 designs, with 189 repeat evaluations (Supplementary Fig. 40). We began with a single map from K562. Examining where the rules fell short in a second cell line led us to reconsider how we scored them.

#### *Searching for rules to predict a contact map*

We used ENCODE Hi-C maps [S40] to measure contacts between 10-kb bins separated by 20 kb to 2 Mb. To predict the frequency of each contact, the coding agent could use gene annotations, CTCF motifs and measurements of CTCF binding, cohesin binding, accessibility, transcription and chromatin state at both ends of each contact and anywhere in between. To compare the same measurement across cells, we mapped the quantiles of each track to its K562 distribution. We also wanted to distinguish CTCF sites that could impede the growth of a DNA loop from opposite directions. We scanned both DNA strands with the CTCF motif from JASPAR (MA0139.1) [S41] and weighted each site by its motif score and local CTCF binding. We divided the peak CTCF signal in each bin between the two orientations in proportion to the summed weights on each strand, or equally when neither strand had a weighted hit.

Two regions close to one another along a chromosome tend to come into contact much more often than two regions far apart. To illustrate how much this contributes to the agreement between maps, we went back to the HepG2 data and compared raw contact frequencies across pixels in 2-Mb windows on chromosomes 14–21. A prediction based on distance alone had a correlation of 0.74 with the measured contacts. In the same comparison, a second Hi-C library from HepG2 had a correlation of 0.53 with the first. We could thus exceed the agreement between replicates without predicting where a single domain began or ended.

We were interested in what distinguished pairs of regions the same distance apart. For each pair we divided the SCALE-normalized contact frequency by the mean for all pairs at the same separation on that chromosome. We asked the agent to predict $\log(r+0.05)$, where $r$ is this ratio. We calculated a Pearson correlation between predictions and measurements separately at each separation. Since many more separations contribute to the comparison at long distances, we first averaged the correlations within three ranges (20 to less than 100 kb, 100 to less than 500 kb and 0.5 to 2 Mb) and then gave the three ranges equal weight.

A rule could also capture the location of a boundary without accurately predicting every contact that crossed it. We therefore gave as much weight to predicting the insulation profile as we did to predicting individual contacts. For each bin, we averaged the observed-to-expected ratios for contacts that crossed the bin with both ends within 150 kb, requiring at least half of the possible contacts to be valid. We took the log of this average. A dip in this profile indicates that fewer contacts span this bin than neighboring bins [S42]. For each chromosome we averaged the contact correlation and the correlation between the predicted and measured insulation profiles, then averaged across chromosomes to obtain the map score.

In the first search we let the agent change how we combined chromatin measurements in a regression. We sampled up to 50,000 contacts per distance range on each of K562 chromosomes 1–8 and 10–13 and fitted a ridge regression with 40 standardized terms. On chromosomes 14–17, this regression gave a map score of 0.30. Keeping the limit of 40 terms, the agent found a set of features that raised the score to 0.545 (C724). In the second search, we asked the agent to write equations that gave the contact frequency directly, without fitting regression coefficients to Hi-C measurements. For this and all subsequent searches, we developed the rules on chromosomes 2, 4, 6, 8, 11 and 13. The leading rule for K562 (C935) scored 0.643. Since we changed chromosomes as well as the form of the model, we could not attribute the difference in scores to the choice of model.

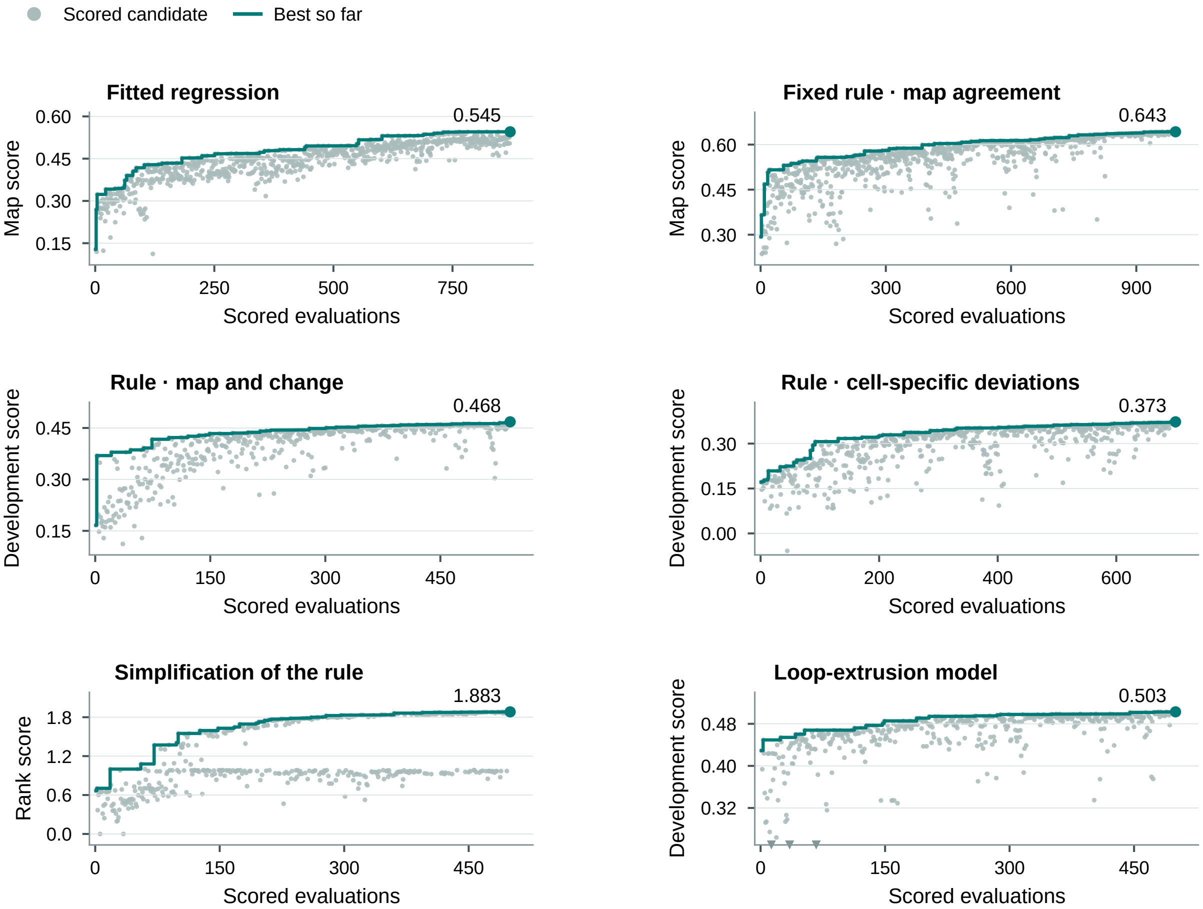


**Supplementary Figure 40. Directing the search toward differences in chromatin contacts across cell types.** In the first two searches we scored agreement with the K562 map. A model could thus predict a boundary in every cell type and receive full credit for locating it in K562. We next gave equal weight to predicting the K562 map and how it differed from GM12878. To extend this comparison to more cell types, we added IMR-90 and scored deviations from the mean of the three maps. The fifth search favored shorter formulas that retained accuracy on both tasks. In the sixth, we fixed the calculation of loop extrusion. Points show individual evaluations and lines follow the best development score within each search. Scores across searches are on different scales. Triangles mark scores outside the plotted range.

##### *Directing the search toward differences between cell types*

In both searches, a rule that predicted the same boundary in every cell would do well wherever K562 had a boundary. To see how well the rules distinguished cell lines, we applied four of the rules from the second search to chromatin measurements from K562 and GM12878. At each position, we subtracted the K562 prediction from the GM12878 prediction and compared this difference with the one we measured by Hi-C. As before, we averaged the correlations for contacts and insulation. On the same six chromosomes, the four rules (C2–C5 in the third search) scored 0.519–0.579 on the K562 map and only 0.178–0.186 on the differences between maps. We thus gave these two scores equal weight in the third search (Supplementary Fig. 40). The leading rule (C514) scored 0.612 on the K562 map and 0.324 on the differences, for a mean of 0.468.

To extend the comparison beyond a single pair of cell lines, we added IMR-90 and directed a fourth search toward predicting how each of the three maps differed from their mean. For each pair of bins we subtracted the mean log contact frequency across the three cell lines from the log contact frequency in each. A rule that predicted the same map for all three would now predict zero everywhere. The agent could use the chromatin measurements in each cell as well as their deviations from the three-cell mean. We also considered how reproducibly we could measure a change in contact frequency. In a separate comparison of K562 with HepG2, the correlation between replicate estimates of the change increased from 0.52 at 10 kb to 0.62 at 40 kb. We thus pooled $4 \times 4$ blocks of contacts to 40-kb resolution to compare individual contacts at matched separations. For the mean deviation across contacts spanning each bin, we retained the 10-kb resolution. We averaged these two correlations across chromosomes and cell lines.

By focusing on differences between cells, we had removed any incentive to predict the many boundaries they shared. We thus combined the leading rule from the K562 search (C935) with the leading rule for predicting deviations after 500 evaluations (C475). At each separation, we scaled the predictions of C935 to the K562 distribution and those of C475 by the standard deviation of the measured deviations. We added 0.2 times the prediction of C475 to that of C935. In a fifth search, we asked the agent to simplify this equation while keeping both development scores within 0.01 of those of the combined rule.

The resulting rule (C478) combined eight terms calculated from twelve tracks. Some terms compared chromatin measurements at the two ends of a contact with their averages across the three reference cells. Others compared barriers formed by CTCF and cohesin along the intervening DNA with nearby barriers. These latter terms illustrate how a rule can predict differences between cells even without explicitly comparing them. If a site binds more CTCF in one cell line, the same dependence of contact frequency on barrier strength can give fewer contacts across that site in this cell line than in the others.

*Applying the rules to two other cell lines.* We evaluated the rules on chromosomes 14–21 in HepG2 and HCT116. We excluded these cell lines from the search objectives, although we inspected their scores in choosing which rules and comparisons to report. We also included aggregate results from outside the development set for three models in the instructions for the final search. We first examined how well we could predict deviations from the mean of the three reference maps. In extending the fourth search by 200 evaluations, we had improved this score in the reference cells from 0.361 (C475) to 0.373 (C670). When we used the same mean map to calculate deviations in the two new cell lines, the later rule improved on the earlier one in HCT116 but did worse in HepG2. The mean score across the two fell from 0.257 to 0.237.

We next compared the original K562 rule and the revised rule on the full insulation profiles. We averaged correlations across nonoverlapping 2-Mb windows with at least 100 evaluable bins (Supplementary Table 9). In HepG2, the revised rule (C478) predicted insulation slightly more accurately than the original K562 rule (C935), with correlations of 0.573 and 0.556, respectively. In HCT116, the original rule performed better (0.649 versus 0.626). The mean reference map gave higher correlations in both HepG2 (0.776) and HCT116 (0.837). Yet we had made exactly the same prediction for both cell lines. We thus examined sites where we knew from Hi-C that a boundary differed between cells.

*Predicting the direction of change at known boundaries.* We found 90 boundaries in HCT116 with no boundary within 50 kb in any of the three reference cells. At each site we expected fewer contacts across the boundary in HCT116 and thus a lower insulation score than the mean for the reference cells. The revised rule correctly predicted a lower score at 62 of the 90 sites, compared with 53 for the original rule (Supplementary Fig. 25c). In HepG2, the revised rule did so at 91 of 149 sites, compared with 73 for the original. The revised rule might, however, predict a lower score at the same sites in both cell lines. We thus kept the sites fixed and exchanged the HCT116 and HepG2 chromatin tracks. At HCT116 boundaries, the number of correct predictions fell from 62 to 46 of 90. At HepG2 boundaries, the HCT116 tracks gave 95 correct predictions at the 148 sites we could score. Only in HCT116 did we gain by using the cell line’s own measurements.

A rule that predicted a lower insulation score everywhere in a new cell line would correctly predict the direction of change at every gain. It would also miss every loss. We thus examined K562 boundaries for which we found a boundary within 20 kb in both GM12878 and IMR-90 and none within 50 kb in the new cell line. Here we expected more contacts across the site. The original rule predicted this increase at 30 of 48 sites in HCT116 and 41 of 60 in HepG2 (Supplementary Fig. 25e). The revised rule did so at only 23 and 33 sites, respectively. In both cell lines, we had gained accuracy at new boundaries and lost accuracy where a shared boundary was absent.

To account for any tendency to predict a lower insulation score throughout the genome, we compared how often each model predicted a decrease at known gains and across all bins. The regression (C724) illustrates why the choice of comparison matters (Supplementary Fig. 25a,c,f). In HCT116, it gave the highest whole-map correlation of the four models (0.730). For this comparison we smoothed each map with a $5 \times 5$-bin mean filter and combined correlations at fixed separations using HiCRep weights [S43]. The regression correctly predicted a decrease at only 43% of gains. Although this was below 50%, the regression predicted a decrease at just 33.4% of all bins. It was thus more likely to predict a decrease where HCT116 had gained a boundary than at a typical position along the chromosome.

In practice, we would have to locate the boundaries in the first place. We called a boundary wherever the measured insulation profile had a local minimum with a prominence of at least 0.1, requiring at least 100 kb between minima. A rule could recover more boundaries simply by predicting more of them. We thus ranked the predicted minima by prominence on each chromosome and retained at most as many as there were measured boundaries with finite predictions. We counted a boundary as recovered if we predicted one within 20 kb and averaged this fraction across chromosomes. The revised and original rules recovered 51.0% and 51.8% of all HCT116 boundaries, respectively, including those shared with the reference cells. In HepG2, the corresponding fractions were 46.6% and 47.1% (Supplementary Fig. 25d). The improvement we saw at known gains thus did not extend to locating boundaries along a chromosome.

##### ***Predicting contacts from a model of loop extrusion***

We could also use what we know about how loops form to constrain the search. As cohesin enlarges a DNA loop, bound CTCF can impede its progress more strongly from one direction than the other. A barrier to loop growth reduces the frequency of contacts across it, giving rise to a dip in the insulation profile. The differentiable loop extrusion model (dLEM) developed by Subic and colleagues [S19] predicts contacts from the rates at which the left and right ends of a loop move past each position. To see how well this model could account for the measured insulation profiles, we first fitted both rates in each 10-kb bin directly to the Hi-C maps of HepG2 and HCT116. The resulting correlations of 0.848 and 0.909 tell us how accurately we could reconstruct insulation when we already had the map for each cell line.

To make a prediction in a cell line for which we lack a Hi-C map, we need some way to infer these rates from other measurements. In one comparison, we fitted dLEM to the K562 map on chromosomes 14–17 and used the inferred rates as targets for a ridge regression. We predicted the logit of each rate from CTCF binding, CTCF motif orientation, cohesin binding and their interactions in the same bin and two bins on either side. We then applied the regression to chromatin measurements from HepG2 and HCT116 and used the predicted rates in dLEM. The insulation correlations fell to 0.365 and 0.398 on chromosomes 14–21, even though four of these chromosomes (14–17) were represented in the K562 data used to fit the regression.

In the sixth search, we kept dLEM’s calculation of loop growth fixed and asked the agent to propose rules for how DNA sequence and chromatin measurements determine the strength of a barrier in each direction. We let the agent specify how the rate of cohesin loading varied along the chromosome and how much more frequently regions in the same chromatin compartment contacted one another. In addition to chromatin measurements, the agent could use strand-specific motif counts and strengths, CpG content and GENCODE v46 gene annotations [S44]. We scored the resulting contact maps against Hi-C on chromosomes 2, 4, 6, 8, 11 and 13 in K562, GM12878 and IMR-90. The agent could revise both the rules and their numerical constants in response to the scores. We did not fit regression coefficients or supply rates inferred from Hi-C as targets.

Given how differently the earlier rules performed depending on what we measured, we included four measures in the score for this search (Supplementary Fig. 26b). For each reference cell line we averaged the insulation correlation, the fraction of boundaries recovered, the contact correlation at 40 kb and $2(p-0.5)$, where $p$ is the fraction of cell-specific boundaries at which the rule predicted the correct direction of change relative to the other two cell lines. We then averaged across the three cells. We applied the selected rules (C462) unchanged to chromosomes 14–21 in HepG2 and HCT116. Neither cell line’s Hi-C map was an input to the extrusion model. The extrusion model predicted insulation less accurately than the direct rule (C478), with correlations of 0.531 in HepG2 and 0.591 in HCT116. Yet it correctly predicted the direction of change at a similar fraction of known gains (60% and 67%, respectively).

In the selected model, the strength of a barrier depended on the orientation of an occupied CTCF motif and the local cohesin signal. Inverting CTCF sites can alter chromatin looping [S45]. To isolate the contribution of orientation to our predictions, we kept the total CTCF signal in each bin fixed and divided it equally between the two directions without refitting the rule. The mean insulation correlation across HepG2 and HCT116 fell from 0.56 to 0.41, and the score combining all four measures fell by 0.067 from 0.410. Knowing which way a bound CTCF site faced thus helped us predict insulation given the assumptions we made about loop extrusion. Establishing whether these sites actually impede cohesin with the strengths we inferred would require an independent measurement.

*Comparison with neural networks.* Both the direct rule and the extrusion model predict contacts from measurements we can make independently of Hi-C. To see how well neural networks used similar measurements, we compared the direct rule with C.Origami [S46] and Epiphany [S47]. C.Origami combines DNA sequence with CTCF binding and chromatin accessibility. Epiphany uses epigenomic signals and predicts contacts up to 1 Mb apart. We used the released weights of both networks without retraining and rescaled the ENCODE tracks to the input scales of each network. On chromosomes 14–21, the mean insulation correlations in 2-Mb windows in HepG2 and HCT116 were 0.57 and 0.63 for the revised rule, 0.51 and 0.41 for C.Origami and 0.42 and 0.39 for Epiphany.

The authors of both studies had processed the sequencing data differently from us. In cell lines for which they provided processed inputs, we could assess the effect of changing the inputs while keeping the networks fixed. Here we used the map score, which gives equal weight to contact and insulation correlations. Substituting our ENCODE tracks for the authors’ inputs lowered the score for C.Origami from 0.632 to 0.499 in IMR-90 and from 0.495 to 0.433 in GM12878. For Epiphany, the score fell from 0.437 to 0.416 in GM12878. We thus could not tell how the networks would compare with the rule in HepG2 and HCT116 had we processed the data as the authors did. The archive contains the tabulated scores and a subset of the individual outputs.

Averaging Hi-C maps from other cell types already gave us a good indication of where many boundaries lay. The more difficult problem was to predict which boundaries would differ in a new cell type. By directing the search toward these differences, we improved predictions at known gains in both cell lines, although only in HCT116 did this accuracy fall when we substituted measurements from the other cell line. The original rule did better at known losses. When we used the predictions to locate boundaries, both rules missed about half of them. Agreement with the map as a whole thus told us little about how well a rule could identify boundaries specific to a new cell type.

### Supplementary Note 11. PIONEAR-seq campaign

Consider a binding site near the middle of the DNA wrapped around a histone core. For a transcription factor to reach this site, much of the DNA on one side of the nucleosome might have to unwrap. If the histone core slid along the DNA, the same site could end up near the edge of the nucleosome, where very little DNA would have to unwrap. Both mechanisms could account for binding at an internal site. To distinguish between them, we might compare how readily a factor binds at a series of positions along the DNA. Mariani and colleagues made measurements of this kind for eleven transcription factors using PIONEAR-seq [S20]. We used DISCERN to explore how many other mechanisms could account for the same measurements and to identify where their predictions differed.

#### *Separating sequence preference from access to a binding site*

Mariani and colleagues randomized a 20-bp stretch of DNA at different positions along each of four 147-bp templates. By sequencing the library before and after selecting for molecules bound by a transcription factor, they could measure how much each sequence was enriched by selection. The authors carried out the selection both on free DNA and on DNA assembled into nucleosomes. We began with the first replicate of their measurements for CEBPB. On Widom 601 (W601), a synthetic sequence that positions a nucleosome [S48], CEBPB favored internal sites. On two genomic templates, CX3CR1 and NRCAM, it favored opposite ends. On a third, ALBN1, it showed no clear positional preference.

A sequence could be enriched on nucleosomes because CEBPB had a high affinity for a site that was seldom exposed or because a weaker site was more often accessible. Moreover, sequencing identified the molecule that was selected, leaving open where on that molecule CEBPB had bound. To estimate the relative affinity of CEBPB for each possible site, we fitted a 10-position matrix to four rounds of selection on free DNA for each of the four templates. We held the matrix fixed and first predicted which molecules would be enriched on nucleosomes if all sites were equally accessible. We then allowed accessibility to vary with the position of the site. For each molecule, we multiplied the affinity of each site by its accessibility and summed over all positions and both orientations. We multiplied this sum by an affinity factor $e^{\mu}$ and added a contribution $b$ from nonspecific binding. Since we measured relative enrichment, multiplying both contributions by the same factor left our predictions unchanged. We could thus estimate only the ratio $e^{\mu}/b$.

As a starting point, we adapted the site-exposure model of Polach and Widom [S49]. In this model, DNA transiently unwraps from an end of the nucleosome, exposing a site long enough for a factor to bind. For a site at distance $d$ from the nearer end, we set $\log A = -\alpha \min(d, d_{\max})$, where $A$ is accessibility. We fitted the cost of unwrapping each base pair, $\alpha$, and the depth $d_{\max}$ beyond which the cost ceased to rise. This simple model makes two predictions that we could examine separately. Sites near an end should be at least as accessible as internal sites, and sites equally far from opposite ends should be equally accessible.

#### *Searching for alternative mechanisms of access*

We asked the coding agent to propose physical mechanisms and express each as an equation for the accessibility of a binding site. The agent could use the position of the site, the location of the randomized window, the sequence of the molecule and the identity of the template. We allowed up to ten physical parameters and kept the model of sequence recognition, the calculation of the selection likelihood and the fitting procedure fixed. For example, we suggested that the histone core could slide. To turn this idea into a prediction for a given sequence, the agent had to specify how likely the core was to occupy each position and how much DNA would have to unwrap in each case to expose the site.

We wanted a mechanism that could account for the different preferences of CEBPB on different templates. We thus fitted each equation to the round-4 nucleosome selections on two templates and scored it on a third, rotating through ALBN1, CX3CR1 and W601. On the third template, we used the same reads we scored to recalibrate only the strength of selection, which determines how much a difference in binding weight affects the relative abundance of two sequences after selection. We measured the gain in log likelihood per selected read over sampling each sequence in proportion to its abundance in the input library. We gave the agent the mean gain across the three rotations. After 17 evaluations we discontinued an initial screen that had stopped some designs after scoring them on a single template.

How much position helped depended on the template. Adding site exposure to sequence affinity improved the mean score by 0.121 nats per selected read. On CX3CR1 the gain was $+0.294$, whereas on W601 it was $-0.005$. On the very template where CEBPB favored internal sites, we did about as well assuming that every site was equally accessible. The agent first implemented sliding at proposal 9. At proposal 24, allowing the core to slide more readily in one direction than the other gave the highest score of the entire search, 0.8741 nats per read (Supplementary Fig. 30a and Fig. 6e of the main text).

In this model (C25), moving the core by $u$ changes the position of a site at $x$ relative to the core. To calculate access, we averaged the accessibility for a fixed core, $A_0$, over possible displacements,

$$A_{25}(x) = \sum_u p(u) A_0(x-u), \qquad p(u) \propto \exp[-g_L \max(-u,0) - g_R \max(u,0)].$$

Here $p(u)$ is the probability of a displacement $u$. The fitted costs of sliding to the left and right, $g_L$ and $g_R$, were 0.142 and 0.166 in units of $k_\mathrm{B}T$ per base pair. Averaging over displacements allows the rate at which accessibility falls with depth to vary along the DNA. The difference in costs also allows two sites equally far from opposite ends to differ in accessibility.

Had we stopped at proposal 24, we might have attributed the improvement to sliding. At that point, sliding was the only family of models within 0.004 nats per read of the best score. We continued the search and scored 80 of the 91 proposed equations. By the end, 22 equations fell within the same range, with no further improvement in the best score. These equations represented 21 of the 58 families named by the agent. Since the agent sometimes gave closely related equations different names, we examined which physical assumptions differed and how these differences affected the predictions.

##### *Comparing the predictions of models with similar scores*

Two equations within 0.0013 nats per read of sliding attributed access to loss of the histone core (Supplementary Fig. 30b). In one, a small fraction of the molecules had already lost the core when CEBPB bound (C44). In the other, binding of CEBPB could displace the core (C89). The two equations could have achieved similar scores by predicting enrichment accurately for different subsets of the library. To compare their predictions on the same molecules, we placed a CEBPB consensus motif at 18 positions spaced 6 bp apart on each template in silico. For each equation, we calculated the predicted log selection weight at each position relative to its mean on that template. Across all 72 virtual probes, the largest difference between the two predictions was 0.0032. Even moving the binding site along the DNA gave us little basis for distinguishing which event came first.

For sliding, we could ask how much of the improvement over simple unwrapping we could recover just by allowing more flexibility in the dependence of access on depth. Outside the search, we fitted a curve that assigned the same access to sites equally far from either end. We set log accessibility to zero at the end of the template, fitted its value 15, 30, 45, 60 and 73 bp from the nearer end and joined these heights by straight lines (Supplementary Fig. 31a). The curve scored 0.8758 nats per read, exceeding the sliding model by 0.0017. We had treated differences smaller than 0.002 nats per read as negligible during the search. We could thus account for the score of the sliding model without specifying how a site became accessible or even allowing one end to open more readily than the other.

The input library accounts for differences in how often each sequence was present at the start of selection. Some sequences might also be recovered more readily than others even in the absence of CEBPB. To see how much this affected our comparison, we refitted the three models using the abundance of each sequence in a glutathione S-transferase (GST)-only pull-down in place of its input abundance (Supplementary Fig. 32c). The gain from adding site exposure to sequence affinity fell from 0.121 to 0.043 nats per read. The additional gain from replacing site exposure with the flexible depth curve fell from 0.029 to 0.004. With this control for recovery, the distance of a site from the nearer end still helped predict enrichment, but very little of the advantage of fitting a more flexible curve remained.

##### *Predicting enrichment on a fourth DNA template*

A model that uses only distance from the nearer end predicts the same access at a given depth on every template. Given how well the flexible curve performed, after 31 evaluations we directed the agent to explore how the surrounding DNA sequence might account for departures from this prediction. The agent had already compared some equations with and without individual sequence terms and found little consistent improvement. We later asked it to make these comparisons systematically by setting each added term to zero. This request came after the last successful proposal, so we could assess only the comparisons it had already made.

To see whether the gains over site exposure came largely from one template, we took the highest-scoring equation in each of the 21 families and compared the scores on each template separately (Supplementary Fig. 31c). All 21 equations improved on site exposure on all three templates. The mean gains were 0.0312 nats per read on ALBN1, 0.0296 on CX3CR1 and 0.0158 on W601. For every equation, the largest gain came from a genomic template. Both genomic templates, however, had contributed to our choice of equations. To test how well the gains carried over to a new sequence, we fitted each equation on all three templates together and predicted enrichment on the remaining genomic template, NRCAM. We held the accessibility parameters fixed and again recalibrated only selection strength on the reads we scored.

The NRCAM nucleosome selections did not enter the search objective. We had used the free-DNA selections on NRCAM to estimate the CEBPB motif and examined its nucleosome data in assessing the feasibility of the search. The agent saw predicted profiles on NRCAM. At evaluation 31 we told it that a flexible positional control transferred poorly. We shared a numerical score for a positional control only after the last successful proposal. On NRCAM, all 21 family representatives scored below site exposure, by 0.0634 nats per read on average (Supplementary Fig. 32a). When we compared all 80 equations on NRCAM, the sliding model that had led the search ranked 69th. An equation in which DNA unwraps as successive contacts with the histone core break (C77) rose from 63rd on the three search templates to first on NRCAM. By restricting our attention to the families that performed best on the three search templates, we would have missed the model that performed best on the fourth.

##### *Looking for a mechanism shared across transcription factors*

The change in ranking on NRCAM led us to reconsider all 80 equations when we asked how well a model of access could generalize across transcription factors. If the cost of unwrapping a stretch of DNA depends largely on its contacts with the histone core, we might be able to estimate this cost from measurements on one set of factors and use it to predict where another factor binds. To account for differences in the sequences each factor recognizes, we fitted a separate 12-position matrix to each factor’s free-DNA selections. Of the eleven factors assayed by Mariani and colleagues, we excluded KLF4 because its matrix fit diverged. We pooled the round-4 nucleosome selections for each of the remaining factors on each template.

We fitted the parameters governing access on nine factors across all four templates and held them fixed for the tenth. For the tenth factor, we calibrated only the affinity offset, nonspecific background and selection strengths on its nucleosome selections. We repeated this comparison for each factor in turn, pooling log-likelihood gains over input abundance per selected read across templates within each factor and weighting the factors equally. We obtained complete scores for 78 of the 80 equations, including the site-exposure model. Of the 21 family representatives we had selected for CEBPB, 20 gave complete scores. Every one of these 20 performed worse on average than site exposure.

Of the 77 alternatives, only one improved on site exposure on average (Supplementary Table 14). This model (C21) had ranked 54th in the CEBPB search. Consider again a site near the middle of the nucleosome. Exposing the site by unwrapping from an end would require breaking many contacts with the histone core. If the neighboring turn lifted away, the factor might have room to bind while the site itself remained wrapped. The model allows both routes,

$$A_{21}(x) = A_{\text{end}}(x) + e^{-G_{\text{direct}}} P_{\text{clear}}(x),$$

where $A_{\text{end}}(x)$ denotes access by unwrapping from an end, $P_{\text{clear}}(x)$ is the probability that the adjacent turn leaves room for binding and $G_{\text{direct}}$ is the cost of direct access in units of $k_{\text{B}}T$.

Allowing this second route improved predictions for five of the ten factors, with a mean gain of 0.0056 nats per read across all ten (95% interval $-0.006$ to 0.021, Supplementary Fig. 31b). We estimated the interval by resampling the ten factors 10,000 times, keeping each pair of scores together. These intervals describe variation among factors and are unadjusted for the number of equations we compared. For OCT4 alone, the gain was 0.062 nats per read (Supplementary Fig. 31d). Simply omitting OCT4 from the average, without refitting any equation, changed the gain from $+0.0056$ to $-0.0006$ nats per read. The apparent advantage across factors could thus be accounted for by a single factor. The comparison identified where simple unwrapping might be inadequate, although enrichment alone could tell us little about how OCT4 reached its sites.

##### *Relating the preference for one end to DNA bendability*

For predicting enrichment across factors, we had little reason to favor a more elaborate model over unwrapping from the nearer end. Yet this model could never explain why CEBPB preferred opposite ends on CX3CR1 and NRCAM. Mariani and colleagues [S20] found that CEBPB, RUNX2 and PAX7 favored the end adjacent to DNA with lower predicted cyclizability, a measure of how readily a short DNA fragment bends into a loop. This association was weaker or absent for the other four factors with nucleosome-specific enrichment. The authors proposed that DNA that is more difficult to bend around the histone core should also unwrap more readily. In a separate assay, they placed the same CEBPB motif near either end of NRCAM and observed stronger binding at the end predicted to be more rigid. In another study, reversing the central 73 bp of W601 changed which end unwrapped at lower force [S50].

We followed up on the proposal of Mariani and colleagues after the search. If the cost of unwrapping depends on how readily the DNA bends, we might be able to use the same relationship between these two quantities to predict access across factors. We wrote two equations that differed in how much of the surrounding DNA contributed to this cost. For both, we used DNAcycP [S51] to predict cyclizability in 50-bp windows on both strands. We averaged the predictions across strands, standardized the calibrated values across all four templates and interpolated between windows. All molecules derived from a given template shared its cyclizability profile.

In the first equation, we used the mean standardized cyclizability of the corresponding internal half of the template, $\bar{z}$, to assign the same cost, $\alpha_0 \exp(\beta \bar{z})$, to each base pair released from that end. In the second, we summed the local costs $\alpha_0 \exp(\beta z)$ as successive bases were released, allowing the cumulative cost to level off with depth. Here $\alpha_0$ is the cost at the mean cyclizability, $z$ is the local standardized cyclizability and $\beta$ determines how the cost changes with cyclizability. We summed the contributions to access from unwrapping at either end. Even when $\beta = 0$, this sum can differ from the prediction of the site-exposure model, which considers only the nearer end. We thus cannot attribute the full difference in score between these models to bendability.

We fitted each equation on six of the seven factors with nucleosome-specific enrichment and scored it on the seventh. To check how much the synthetic positioning sequence influenced the fits, we repeated the comparison without W601. In 26 of the 28 fits, the cost of unwrapping increased with predicted bendability, consistent with the authors’ proposal. Many of the same factors and templates contributed to these fits. Moreover, the agreement on the direction of the effect did not translate into more accurate predictions for the factor left out. Across the four templates, the half-template and local equations scored 0.052 and 0.018 nats per read below site exposure on average (Supplementary Fig. 32b).

##### *Exchanging halves of two nucleosome templates*

On any one template, we might explain a preference for the left end equally well by assigning a lower cost to unwrapping from the left or by allowing the cost to depend on the DNA sequence. We wanted to identify a measurement for which these explanations would give different predictions [S52]. Simply reverse complementing the template would present the same duplex in this assay, which uses internal primers. We thus considered joining the first 74 bp of one template to the last 73 bp of another and exchanging which template supplied each half. For each of the twelve possible hybrids, we recomputed cyclizability across the junction, keeping the standardization from the original templates. We then used the median parameters across the seven fits to predict access at matched sites 25 bp from either end.

Consider the two hybrids of W601 and CX3CR1 (Fig. 6f of the main text). With W601 on the left and CX3CR1 on the right, the half-template equation predicts that the left site will be 0.26 times as accessible as the right. With CX3CR1 on the left and W601 on the right, this ratio increases to 1.63. The local equation predicts a similar reversal, from 0.32 to 1.47. Both favor the end contributed by CX3CR1, whichever side it occupies. Fixed costs for the two ends give a ratio of 0.79 on both hybrids and simple site exposure gives 1.00. For each bendability equation, six of seven fits predicted a switch in the same direction (Supplementary Fig. 32d). Omitting FOXA1 left the half-template equation favoring the right end on both hybrids. Omitting OCT4 reversed the direction of the switch for the local equation.

We have yet to measure binding on these hybrids. After verifying nucleosome occupancy and positioning, we could compare binding of the same factor at the matched sites. A reversal would implicate the DNA sequence in determining which end the factor favors. Exchanging halves changes several properties of the DNA together, so isolating the contribution of bendability would take a further experiment. Had we chosen a model solely on how well it predicted enrichment across factors, we would have favored simple unwrapping from the nearer end. In trying to explain where that model failed, we arrived at a way to test whether the preference for one end follows the DNA sequence.

### Supplementary Note 12. KLF1 campaign

A KLF molecule bound to an enhancer can shield its binding site from a labeling enzyme. If binding also displaces a nucleosome, the enzyme may gain access to a much longer stretch of DNA on either side of the site. We were interested in how much our estimate of the time KLF remains bound would depend on how we modeled these interactions. Schaepe and colleagues [S10] had measured the accessibility of synthetic enhancers as they varied the number and spacing of KLF binding sites. They inferred a residence time of 1.8 min in nuclei, close to the 1.4 min they measured for the purified KLF1 DNA-binding domain. Several members of the KLF family recognize the same motif. Following the authors, we refer to the factor occupying these sites in nuclei as KLF and to the purified or overexpressed protein as KLF1.

As the authors added KLF sites, the fraction of accessible enhancers increased nonlinearly. They fitted a model in which bound KLF destabilizes nucleosomes to measurements on enhancers with sites 15 bp apart. When they moved the sites farther apart, the accessible region broadened and became shallower, as the model predicted. A model with direct interactions between bound factors predicted this change less accurately, although the authors left open a contribution from these interactions. We used EvoLoop to explore a wider range of mechanisms. In the first two searches, we asked which models could predict the changes in average nucleosome occupancy with motif spacing. In the next two, we went back to the measurements on individual molecules to see how well we could distinguish among mechanisms that gave similar averages.

#### *Measuring protection at a KLF site*

Schaepe and colleagues integrated the enhancers at a common locus in K562 cells and exposed isolated nuclei to an enzyme that methylates accessible GpC sites. Each sequencing read tells us which sites the enzyme marked on one molecule (Supplementary Fig. 41). As in the enhancer measurements of Doughty and colleagues [S53], an unmarked site could have been protected by a transcription factor or a nucleosome, or the enzyme may simply have lacked time to mark an exposed site. The surrounding DNA helps us interpret the same observation. A short stretch of unmarked DNA at a KLF motif provides stronger evidence for KLF binding if the enzyme has marked the DNA on either side. If the unmarked stretch extends well beyond the motif, a nucleosome could account for the entire footprint.

The longer KLF remains bound, the longer we expect the motif to escape labeling. To follow the loss of protection over time, we used measurements on different molecules after 2, 3.5, 5, 7.5 and 15 min of labeling in each of two biological replicates. We measured protection at each GpC as the fraction of molecules on which it remained unmarked. We included only GpCs whose cytosine lay outside a CpG and modeled the bound factor as KLF1.

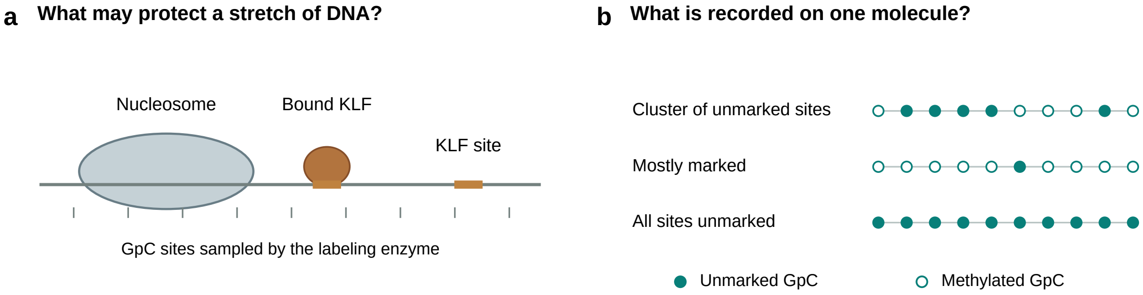


**Supplementary Figure 41. Interpreting a footprint on a single enhancer molecule.** **a**, A nucleosome and a bound KLF molecule protect stretches of DNA of different lengths from the labeling enzyme. **b**, Each row illustrates one molecule and each column one GpC site. A site can remain unmarked (filled circle) because a protein blocked access or because the enzyme failed to label an exposed site. Open circles indicate methylated sites.

#### *Searching for mechanisms that explain average nucleosome occupancy*

Schaepe and colleagues inferred where KLF and nucleosomes were bound on each molecule. Averaging their assignments across molecules gives the fraction of molecules on which a nucleosome covers each base. Even if KLF binding has no effect on nucleosomes beyond preventing them from occupying the same stretch of DNA, we might still see evidence of cooperation between sites. Consider a nucleosome that would cover two KLF motifs. Binding at one motif excludes the nucleosome, leaving the second motif accessible without the two factors ever having to contact one another [S54]. We asked the coding agent to explore how well this competition could explain the measured profiles and what we gained by allowing bound factors to interact or to destabilize nucleosomes elsewhere on the enhancer.

For each proposed mechanism, the agent specified an energy for each arrangement of KLF and nucleosomes. These energies determine how often each arrangement occurs and thus the average nucleosome occupancy at each base. We fitted the models on 16 enhancers spanning zero to seven motifs on two sequence backgrounds, with neighboring motifs 15 bp apart. We used six enhancers with motifs 25 bp apart for validation and four with motifs 40 bp apart for a further comparison. The bases flanking each motif stayed the same (Supplementary Table 11). As a check, we refitted the two free energies in the authors’ destabilization model to the 7.5-min profiles separately for each replicate. We weighted all 190 bases and 16 training constructs equally, kept the authors’ exclusion rules and fixed the intrinsic nucleosome energy at $-1.2\,k_{\mathrm{B}}T$. Without adjusting the energies, we recovered the authors’ finding that the model predicted the shape of the profiles at wider spacings. The correlations between predicted and measured occupancy in the two replicates were $r = 0.824$ and 0.932 at 25-bp spacing and 0.811 and 0.879 at 40-bp spacing.

In our first search, we fitted each equation separately for each replicate and labeling time. We measured the mean squared error in nucleosome occupancy across bases on the 25-bp enhancers. To allow for variation between replicates, we added half the error between their validation profiles (0.0093) to the error of the refitted destabilization model (0.0191). Of 406 evaluations of 387 designs, 381 met the resulting cutoff of 0.0284. These included a model with direct cooperation between bound KLF molecules. We could also extend the simple competition model tested by Schaepe and colleagues by allowing nucleosomes to favor positions near an edge of the enhancer. This gave an error of 0.0111, close to the 0.0102 we obtained with a model in which nucleosomes remained destabilized after KLF had left.

A discrepancy between replicates often extended over many neighboring bases. By counting the error at each base separately, we could give considerable weight to a single difference between the two measurements. In the second search, we averaged occupancy in nineteen 10-bp bins and gave less weight to patterns of variation that differed more between replicates. We estimated the covariance of the differences across bins using all spacings, including 40 bp. For 154 of the 439 designs, we also used the fit from each replicate to predict the other at matched times on the training and validation constructs. We formed nominal 90% model confidence sets [S55] by successively eliminating models using 2,000 bootstrap resamples of constructs. To see how sensitive the comparison was to our estimates of correlations between bins, we shrank the estimated correlation matrix by 10%, 30% or 60% toward the identity. The three sets had 52 designs in common.

Even if we knew exactly how often each of two sites was protected, we would still have little information about how often they were protected together on the same molecule. We refitted several of the leading equations from the second search to the patterns of methylation marks on individual molecules. The coefficients for the proposed interactions between KLF molecules went to zero. We thus redirected the search toward mechanisms that could account for which sites were protected together.

##### *Inferring release rates from the pattern of marks on each molecule*

To predict the footprint left by a bound factor, we had to account for the time it took KLF to leave the DNA and the time it took the enzyme to mark the exposed motif. In the third search, we allowed KLF to dissociate during labeling and assumed it could not rebind. For each arrangement of bound proteins, we multiplied the probabilities of observing the marks at the individual GpCs on a molecule. Since we did not know which arrangement had given rise to the footprint, we averaged these likelihoods over all allowed arrangements, weighting each by its fitted frequency. We also allowed a fraction of molecules to remain protected across the entire enhancer throughout labeling. On these molecules every site had the protection probability of nucleosomal DNA. We assumed this fraction was the same for all constructs within a replicate.

We fixed the assay parameters for each replicate using an earlier fit of the background model (C153). We then fitted the release rate and the energies of the different arrangements jointly across all five labeling times, separately for each replicate. We ranked equations by their mean negative log likelihood per molecule on the six 25-bp arrays.

Among models that predicted the footprints about equally well, some gave residence times of minutes and others of hours (Supplementary Fig. 42). After 154 evaluations, we shared the in vitro KLF1 release rates measured by biolayer interferometry with the agents [S10, Table S7]. Both groups had already emerged. We asked the agents proposing slower release to explain how KLF could remain bound for hours in cells, leaving the release rate free to vary in the fits. Of the 185 equations we scored, 122 gave rates of 0.15–0.6 $\mathrm{min}^{-1}$ in both replicates and 61 gave rates below 0.1 $\mathrm{min}^{-1}$ in both. We refer to these as faster and slower release, respectively. Two equations met neither criterion (Supplementary Fig. 27a).

##### *Testing the models on a second library with increased KLF1 expression*

Adding KLF motifs changes both the number of factors that can bind and the positions available to nucleosomes. Increasing the concentration of KLF1 lets us change how many factors bind while keeping the sequence of the enhancer fixed. In a second library, Schaepe and colleagues varied the bases flanking four KLF motifs and measured footprints after 2 min of labeling in one sample overexpressing KLF1 and one GFP control [S10]. They observed an increase in KLF occupancy at sites of intermediate affinity and inferred a higher effective concentration of the factor. We used this experiment to compare predictions of the two groups of models.

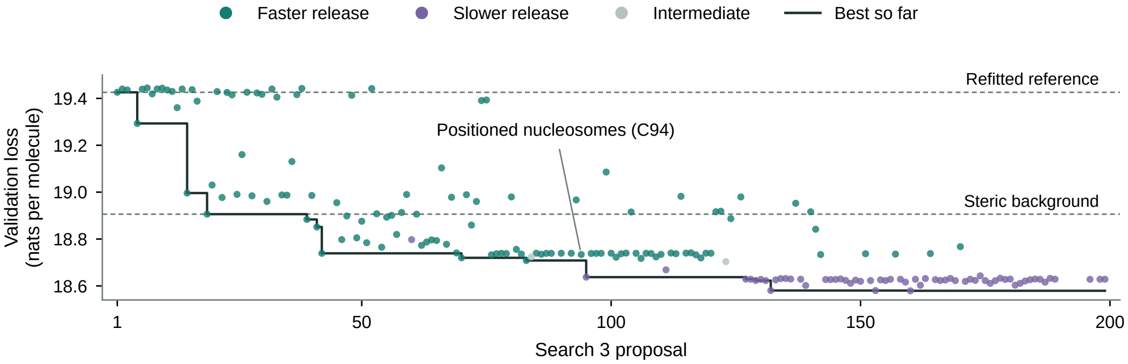


**Supplementary Figure 42. Models with similar accuracy in the third search gave widely different KLF release rates.** For each model we calculated the negative log likelihood per molecule on arrays with wider motif spacing than in the training set. Models with similar losses predicted the observed patterns of marks about equally well yet differed in how long KLF remained bound. The step curve follows the lowest loss so far. Horizontal lines show the steric and nucleosome-destabilization models we refitted to individual reads. One model, C94, allowed both preferred and disfavored nucleosome positions.

We began the comparison during the third search, using the first 131 equations scored. On the original library, we used each replicate’s fit to predict the other replicate’s training and validation reads. We wanted to keep both explanations for the footprints under consideration. Within each range of release rates, we thus formed a separate nominal 90% model confidence set [S55] using 4,000 bootstrap draws over constructs. This left 16 models with faster release and one with slower release (C132).

To apply the models to the 200 enhancers in the authors’ Table S2 [S10], each with four motifs spaced 32 bp apart, we needed to account for how the flanking bases affected KLF affinity. We used 6,614 in vitro titrations to fit a ridge regression predicting $\log K_D$ from the ten bases on either side of the motif. We adjusted the binding energy at each site by the predicted difference in $\log K_D$ from the original flanking sequence. We kept the chromatin parameters fitted to the first replicate of the original library and allowed only the effective KLF concentration to change under overexpression.

The two models that predicted the footprints most accurately under overexpression both favored faster release. The first favored particular nucleosome positions (C94) and the second penalized short nucleosome footprints (C109). The log likelihood of C94 relative to the slower model, C132, rose from $-0.004$ nats per molecule in the control to $+0.098$ under overexpression. All 16 faster fits gained relative to C132, although only seven outperformed it under overexpression. We also compared C94 with five additional slower models (Supplementary Fig. 27c). C94 outperformed all six slower models under overexpression, whereas all six paired 95% intervals for the difference in the GFP control included zero.

On inspecting the fits, we realized that all 16 faster models had predicted exactly the same distribution of footprints in the two samples. To model overexpression we had increased the chemical potential of KLF, which favors arrangements with more bound factors. We assumed the effective concentration in the GFP control was the same as in the original library and tested increases in chemical potential from 0 to $2\,k_{\mathrm{B}}T$ in steps of $0.5\,k_{\mathrm{B}}T$. C132 favored an increase of $0.5\,k_{\mathrm{B}}T$. All 16 faster models favored zero. The gain in likelihood relative to C132 had thus told us little about whether a model captured the response to overexpression.

After the search, we went back to the authors’ assignments of bound KLF molecules and the underlying methylation marks. We excluded 38 enhancers that the authors had flagged for binding outside the KLF motifs in Table S2. We gave each of the remaining 162 enhancers equal weight. The mean number of KLF molecules the authors identified per read rose from 0.349 to 0.614 under overexpression. Yet the fraction of unmarked GpCs across the enhancer fell from 0.833 to 0.776. We could thus detect more short KLF footprints on DNA that, on average, was more accessible to the labeling enzyme.

We reprocessed the paired-end reads, requiring a quality score of at least 20 at each modeled GpC and at least 85% conversion outside GpC and CpG contexts. We sampled up to 1,000 molecules per construct and condition. The faster models still favored zero with the original reference level. We had effectively asked whether the KLF concentration under overexpression exceeded the concentration in a different experiment. To compare the two samples on the same library, we now estimated the chemical potential separately in each. We maximized the likelihood of the reads over shifts from $-3$ to $+3\,k_{\mathrm{B}}T$ relative to the original library, holding all other parameters fixed. A shift of $\mu\,k_{\mathrm{B}}T$ multiplies the weight of an arrangement with $n$ bound factors by $\exp(\mu n)$.

For C94, we estimated shifts of $-1.494$ and $-0.840\,k_{\mathrm{B}}T$ for the GFP control and overexpression sample, respectively. Both estimates fell below the lowest value we had allowed in the original comparison. Within the second library, the estimated increase was $0.654\,k_{\mathrm{B}}T$ (95% paired construct interval 0.50–0.85, Supplementary Fig. 43). All 16 faster models now gave positive shifts, as did C132. By fixing the control at too high a concentration for the faster models, we had missed an increase in binding that models with either range of release rates could accommodate. With one biological sample per condition, the interval describes how much the estimate varied with the choice of enhancers in this pair of samples.

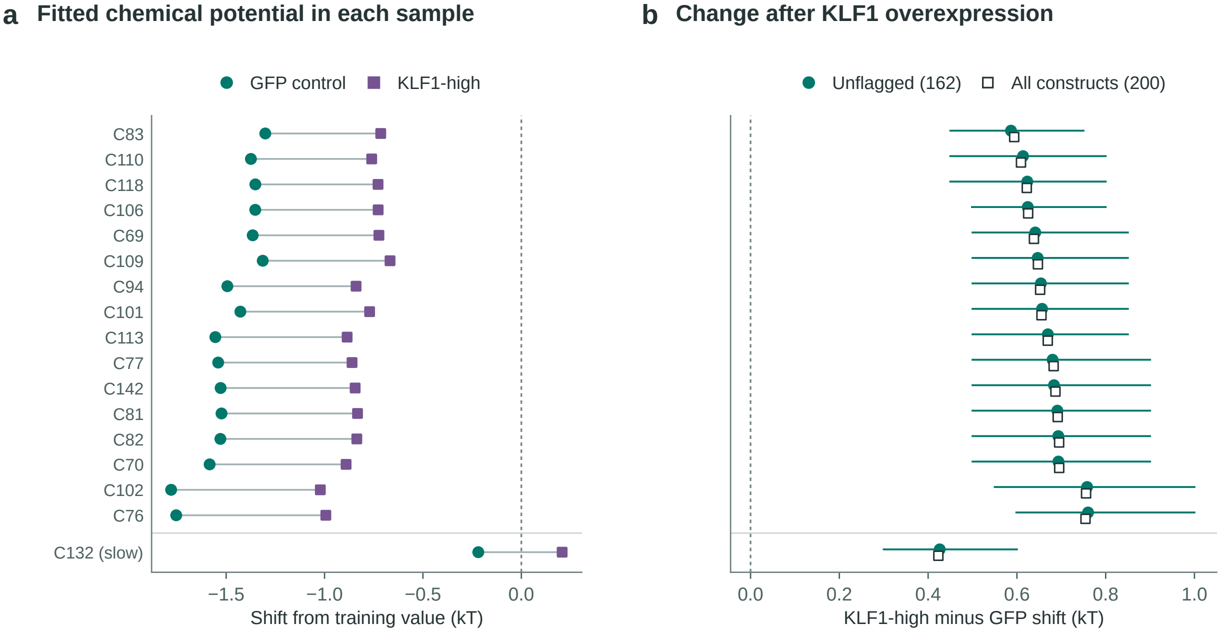


**Supplementary Figure 43. Models with both fast and slow release inferred an increase in KLF chemical potential upon KLF1 overexpression.** Higher chemical potential favors binding more KLF molecules. **a**, We fitted each equation retained from the third search to the same enhancers with variable flanking sequences, separately for the GFP control and the overexpression sample. Lines join estimates for the two samples relative to the value fitted on the constant-flank training arrays. For all 16 faster fits, both estimates fell below the training value. C132 gave slower release. **b**, We subtracted the control estimate from the overexpression estimate for the 162 unflagged constructs and for all 200. The 95% intervals reflect 1,000 bootstrap resamples of the 162 matched construct pairs. We had one biological sample per condition.

##### *Allowing protection across the enhancer to vary with the number of KLF sites*

On returning to the original enhancers with the same bases flanking each motif, we noticed a discrepancy common to many models in both groups. The leading faster-release models underestimated the fraction of unmarked GpCs on enhancers with two motifs and overestimated it on those with four to seven. Many slower models made the same error (Supplementary Fig. 44). We had assumed that about 13% of molecules remained protected throughout labeling on every enhancer. When we averaged the estimates reported by Schaepe and colleagues for sequence background 1, this fraction fell from 14.88% on enhancers with one or two motifs to 2.02% on those with four to seven [S10, Table S4]. Even if the models described binding on the accessible molecules perfectly, our assumption would leave too many sites protected on enhancers with many motifs.

We thus asked the agent to explore what might determine the fraction of molecules that remained protected throughout labeling. We refer to this persistent protection across an enhancer as silencing. In our fourth search, silencing could depend on how many motifs an enhancer contained, how often KLF occupied several sites at once or how compactly nucleosomes covered the enhancer. We also allowed the bases flanking an exposed GpC to influence how quickly the enzyme marked it. We fixed methylation rates for 12 GpC sequence contexts using replicate-specific multipliers averaged over refits of four models from the third search. The resulting rates ranged from 0.371 to 2.399 $\mathrm{min}^{-1}$.

We kept the same sets of enhancers for fitting and validation and continued to score the patterns of marks on individual molecules. We asked the agents to pursue both faster and slower release and drew their attention to the two models that had performed best under KLF1 overexpression. One of the leading proposals from the fourth search (C131) cited this guidance and incorporated a penalty for short nucleosome footprints, as in C109. The comparison on the second library had thus influenced which mechanisms we considered in the fourth search.

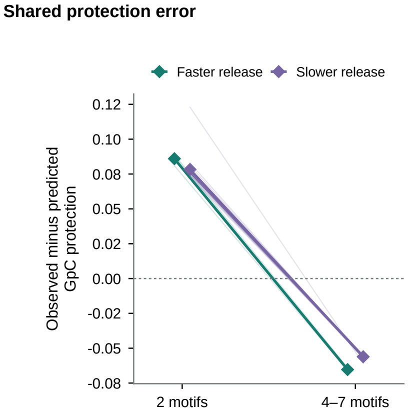


**Supplementary Figure 44. Both groups of models underestimated protection on arrays with two motifs and overestimated it on arrays with four to seven.** For arrays with constant flanking sequences, we subtracted the predicted fraction of unmarked GpCs from the measured fraction. All models assumed that the same fraction of molecules remained persistently protected regardless of the number of motifs. Thin lines show individual equations from the third search for which we recorded these differences. Diamonds give the means for the three faster and 26 slower fits.

##### *Narrowing the alternatives on enhancers with more widely spaced sites*

Moving the motifs farther apart had helped Schaepe and colleagues distinguish models of nucleosome occupancy. We used the same measurements to compare predictions of the footprints on individual molecules. Of the 189 equations we scored in the fourth search, 86 gave faster release, 101 gave slower release and two met neither criterion (Supplementary Fig. 27b). The agents assigned 150 family names to these equations. On the six validation enhancers with motifs 25 bp apart, we used each replicate's fit to predict the other's patterns of marks at all five labeling times. For the prespecified 90% screen, we divided each equation's loss relative to its group mean by the bootstrap standard deviation of its own loss. We retained 81 faster and 99 slower fits from 143 families.

At 40-bp spacing, we had measurements on 88,375 molecules but only four enhancers, with two or four motifs on each of two sequence backgrounds. Even with so many molecules, a difference on one enhancer could influence which models we retained. We had seen preliminary scores on a subset of molecules at this spacing. The campaign records indicate that these scores were excluded from agent feedback and selection. We fixed the equations, parameters and decision rule before scoring all molecules with each replicate's own fit to the closely spaced arrays. Preliminary and full scores were highly correlated ($r = 0.998$).

We compared each equation with the best in its group on the same reads we used to identify the leaders. Five labeling times and two replicates gave us ten samples per enhancer. We resampled these 40 sets of reads and retained equations whose paired 95% interval for the difference in log likelihood included zero. This left twelve equations from eleven families, one with faster release (C131) and eleven with slower release (Supplementary Table 12 and Supplementary Fig. 28a). The leading slower model (C141) gained 0.623 nats per molecule over our adaptation of the authors' destabilization model (95% interval 0.517–0.735). The authors had evaluated predictions of average nucleosome occupancy. Here we scored complete reads and fitted 14 parameters in C141 and three in the reference, adding a release rate to the two published energies.

To see how much our conclusions depended on which enhancers we had measured, we repeated the comparison keeping all ten samples from each enhancer together. C131 scored 0.040 nats per molecule below C141. Across all 256 ordered draws of four enhancers with replacement, the 95% interval for this difference widened from $[-0.108, 0.023]$ to $[-0.143, 0.053]$ (Supplementary Fig. 28b). Comparing each equation with its original group leader now left seven faster and thirteen slower fits. We also omitted one enhancer at a time and reselected the leaders. Only when we left out the two-motif array on background 1 could we resolve a difference favoring slower release. With all four enhancers, neither resampling procedure distinguished the two leaders.

The choice of screen at 25 bp mattered less. Some enhancers may be difficult for all the models to predict. To account for this shared variation, we standardized each equation's loss relative to the group mean by the bootstrap standard deviation of that difference. This left 79 faster and 95 slower fits, including the original twelve. One additional faster model (C73) qualified for the comparison at 40 bp, where C131 outperformed it by 0.158 nats per molecule (95% interval 0.119–0.196). Either screen thus led us to the same twelve equations.

We kept the original twelve fits for the remaining comparisons. The models differed in how they accounted for persistent protection across an enhancer (Supplementary Table 13). In C131 the fraction of persistently protected molecules depended on the number of motifs. In C141 it fell as the expected number of triplets of bound KLF molecules increased. Adding motifs can also increase the number of occupied triplets. The two models could thus account for the same decline in silencing for different reasons. We could separate these effects by changing the concentration of KLF1 on a single enhancer.

##### *Using the time course at KLF sites to estimate residence times*

The two leading models gave very different estimates of how long KLF remained bound. In the two replicates, C131 gave residence times of 4.46 and 4.32 min and C141 gave 7.1 and 1.4 hours (Fig. 6c of the main text). If KLF usually remained bound for hours, few of the factors bound at the start of labeling would have left by 15 min. Yet most GpCs we scored on a whole molecule lay outside the motifs, where release of KLF would have little direct effect. We thus went back to two of the enhancers we had used for fitting, each with seven KLF motifs, and examined the loss of protection over time at the 14 GpCs within the KLF footprints.

At endogenous KLF levels, we compared the seven-motif arrays with arrays on which the authors had disrupted the motifs. We required an unambiguous bisulfite-aware alignment of the first read in each pair and applied the same conversion and base-quality thresholds as in the dose reanalysis. This left 20,250 reads for the consensus arrays and 14,821 for the disrupted arrays. From 2 to 15 min, the unmarked fraction on the consensus arrays fell from 0.634 to 0.280 on background 1 and from 0.590 to 0.073 on background 2 (Supplementary Fig. 29a,b). At the same positions on the disrupted arrays, the unmarked fraction fell only from 0.939 to 0.895 and from 0.947 to 0.869. The authors identified few bound KLF molecules on these arrays. A nucleosome covering a disrupted motif could keep it protected even in the absence of KLF.

Averaged across the two consensus arrays, protection declined by about 44 percentage points. C131 predicted a decline of 28 points, compared with 4–6 for the eleven slower fits (Fig. 6d of the main text). Even C131 predicted nearly identical protection on the two backgrounds after 15 min, about 0.247. On background 2, protection in both replicates fell below the minimum of about 0.16 that the model allowed. Focusing on the sites where KLF binds thus revealed a difference between the faster and slower fits and a limitation they all shared.

Schaepe and colleagues had estimated residence times in nuclei by following the number of KLF footprints they could identify on each enhancer [S10]. On seven-motif arrays, the mean number of these footprints fell from 2.74 at 2 min to 0.24 at 15 min. To relate these counts to the time KLF spends on the DNA, we need to account for how a footprint becomes detectable. In the authors’ model, the enzyme must mark the flanking DNA before the factor leaves. Otherwise the unmarked motif could be part of a longer stretch assigned to a nucleosome. Once KLF leaves, its footprint remains detectable until the enzyme marks the exposed motif.

We first reproduced the authors’ estimate using their detection model. We fixed the labeling rate at 0.55 $\text{min}^{-1}$ and fitted initial occupancy and release by least squares, giving equal weight to the 160 construct–sample means. Initial occupancy for $n$ motifs was $A\max(n-2,0)/5$, where $0 \leq A \leq 7$ is the expected number of bound factors on the seven-motif enhancer at the start of labeling. We recovered a residence time of 1.81 min ($R^2 = 0.929$), with initial occupancy at the upper bound of seven. To isolate the effect of changing the release rate, we substituted the rates we had inferred from whole molecules and refitted only initial occupancy. C131’s rates gave $R^2 = 0.819$, compared with 0.305–0.368 for the slower fits (Supplementary Fig. 29c). Adjusting how many factors were bound initially could do little to compensate for the slow loss of footprints these rates predicted.

Even if KLF leaves early, a site can remain unmarked late in the reaction if the enzyme is slow to label the exposed DNA. In fitting whole molecules, we had allowed the labeling rate to vary with the bases surrounding each GpC. We thus examined how much our predictions at the motifs depended on these rates. Giving equal weight to the squared errors in protection across sites, times, backgrounds and replicates, we obtained a root mean squared error of 0.137 for C131 and 0.180–0.188 for the slower fits. We then replaced the context-specific rates with the rate of 0.55 $\text{min}^{-1}$ that Schaepe and colleagues had measured on accessible DNA flanking CTCF sites. Holding all other parameters fixed, this change narrowed the difference to 0.154 versus 0.156–0.178 (Supplementary Fig. 29d).

With this independent estimate of the labeling rate, we refitted only KLF release to the time course at the motif GpCs. We fitted both backgrounds together in each replicate and kept each model’s initial probabilities of the different arrangements of KLF and nucleosomes fixed. C131 gave residence times of 1.91 and 1.33 min. The eleven models that had given slower release when fitted to whole molecules now gave residence times of 2.2–8.4 min. The error on the same fractions used for fitting was 0.128 for C131, 0.125–0.126 for ten of the other equations and 0.139 for C194. By changing which observations we fitted and how we estimated the labeling rate, we recovered the authors’ conclusion that KLF remains bound for minutes across quite different models of the surrounding chromatin. The time course helped us distinguish the original estimates of release while leaving several explanations for how KLF and nucleosomes occupy the enhancer.

##### *Testing the KLF-dependent penalty for short nucleosome footprints*

Of the twelve models, C131 came closest to predicting the decline in protection with its original parameters. In this model, shortening a nucleosome footprint carried an energy cost that could depend on whether KLF was bound nearby. We wanted to know how much this dependence on KLF contributed to the predicted decline. In an arrangement $s$ of bound KLF and nucleosomes, C131 assigned an additional energy cost to shortening the DNA footprint of each nucleosome,

$$\frac{E_{\text{short}}(s)}{k_{\text{B}}T} = \sum_{j \in s} \frac{L_{\text{max}} - L_j}{100\,\text{bp}} \left[a - b I_j(s)\right],$$

where $L_j$ is the span of nucleosome $j$, $L_{\text{max}}$ is the longest footprint allowed on the construct and $I_j(s)$ indicates whether bound KLF can influence nucleosome $j$ in this arrangement. The larger the cost, the less often we expect to see that arrangement. The baseline costs $a$ were 3.68 and 3.48 in the two replicate fits. The model allowed KLF binding to reduce the cost of a short footprint when $I_j = 1$. Both fits went in the opposite direction. The coefficients $b$ were $-4.00$ (the lower fit bound) and $-3.74$. For a footprint 20 bp shorter than $L_{\text{max}}$, the presence of KLF would thus add 0.80 or 0.75 $k_{\text{B}}T$ to the cost whenever the indicator was active.

On the seven-motif arrays, the indicator could be active only if the center of a bound motif lay within 20 bp outside a nucleosome edge. None of the 9,909 allowed arrangements on background 1 or the 10,917 on background 2 met this condition. Setting $b = 0$ while keeping the baseline cost $a$ and all other fitted parameters fixed left the energy of each arrangement and the predicted time course unchanged. When we refitted the remaining parameters on the original training constructs, the predicted decline fell from 28 to 26 percentage points. This small change arose entirely through the other parameters. We could thus rule out a direct contribution of the KLF-dependent penalty to C131's prediction on either of these enhancers.

On the two- and four-motif arrays, the code stored the motif positions in a list of seven entries. When the list had missing entries, any bound KLF could trigger the additional penalty, regardless of its distance from a nucleosome. We refitted the equation with and without the KLF-dependent penalty on the original training arrays and scored complete methylation patterns at 40-bp spacing. Removing the penalty increased the loss by 0.036 nats per molecule. The 95% interval ranged from 0.024 to 0.047 when we resampled construct-by-sample units and from $-0.004$ to 0.058 when we resampled whole constructs. Only the first interval excluded zero. Even where the penalty improved our predictions, the way the agent implemented it prevented us from inferring how close KLF would have to bind to affect a nucleosome.

##### *Using disagreement among models to choose a measurement*

Before examining the time course at KLF motifs, we had used the twelve fits retained at 40-bp spacing to identify measurements that might distinguish faster from slower release (Supplementary Fig. 28c,d). We used the original release and labeling rates from the analysis of whole molecules throughout this comparison. We considered 324 combinations of motif arrangement, labeling time and KLF dose. A measurement that separated C131 from ten slower fits could still leave us unable to distinguish it from the eleventh. We thus favored measurements for which even the closest of the eleven alternatives made a substantially different prediction.

At each GpC we predicted the fraction of molecules that would remain unmarked, averaging over the two replicate fits. We divided the squared difference between C131 and each slower fit by the sum of the binomial sampling variance, the squared half-difference between replicates for each model and a shared residual variance estimated on the training data (0.01334). A single nucleosome can protect several GpCs together. We estimated that the 45 sites measured on average gave us the equivalent of 7.29 independent observations. We thus multiplied the sum over sites by $7.29/45$ before taking its square root. We ranked measurements by the smallest of the eleven separations across sites. This score gives no estimate of the power to detect a change in mean protection.

All 64 dose changes we had considered assumed 7.5 min of labeling. The largest separation occurred on the seven-motif array with 15-bp spacing on background 1, for an increase in chemical potential of $2\,k_{\text{B}}T$, corresponding to about sevenfold more free KLF1 under ideal binding. A longer reaction would give the enzyme more time to mark motifs exposed as KLF left the DNA. We thus extended the calculation on this enhancer to 15 min. At this time the equations disagreed even on the direction of the change in mean protection.

To include changes in accessibility on either side of the motifs, we averaged the unmarked fraction over all 43 GpCs on this construct, 28 in the enhancer insert and 15 in the flanking DNA. At endogenous KLF levels, C131 predicted 41.0% protection across this entire region, compared with 24.6% at the 14 motif GpCs in Supplementary Fig. 29a. Holding the persistently protected fraction fixed, C131 predicted that mean protection across the amplicon would fall to 34.3% at the higher dose. All eleven slower fits predicted a rise, from 43.3–48.6% to 52.5–55.7% (Supplementary Fig. 45).

We had held the fraction of persistently protected molecules fixed to isolate the effect of increasing KLF binding on the remaining molecules. Yet eight of the slower fits linked persistent protection to occupancy, simultaneous binding of several factors or compaction, all of which could change with dose. We allowed this fraction to vary from zero to one at the higher dose in each replicate, keeping protection within each state fixed. After averaging the replicate minima, the lowest prediction among the slower fits was 52.1%, still above their highest prediction of 48.6% at the endogenous dose.

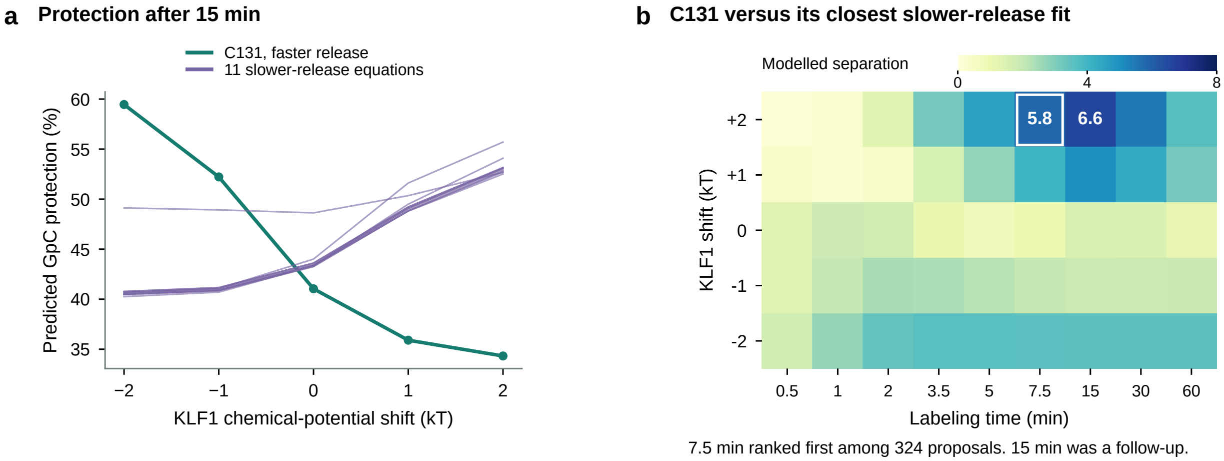


**Supplementary Figure 45. Predicted effects of increasing KLF1 on the seven-motif array in background 1.** **a**, We varied the effective concentration of KLF by changing its chemical potential. For each GpC site we predicted the fraction of molecules that would remain unmarked after 15 min and averaged across all 43 sites, including 15 in the flanks. From the endogenous to the highest dose, C131 predicted a decrease in protection and all eleven slower fits predicted an increase. **b**, We compared the predictions of C131 with those of its closest slower alternative across sites, assuming 1,000 molecules. The outlined 7.5-min condition ranked first among 324 proposals (score 5.83). The score of 6.6 at 15 min came from a subsequent calculation. Both panels use the release and labeling rates from the whole-molecule fits and hold the fraction of persistently protected molecules at its endogenous value.

At the original release and labeling rates, a decrease in protection would thus challenge all eleven slower fits regardless of how silencing changed with dose. An increase would be harder to interpret, since increasing the fraction of persistently protected molecules could reverse the decline predicted by C131.

We then asked whether the twelve models would still disagree if we used the release rates we inferred from the time course at the KLF sites. At each dose we retained the initial binding probabilities from the original calculation. We again held the persistently protected fraction at its endogenous value. With the labeling rate fixed at $0.55\ \text{min}^{-1}$ at all 43 GpCs, all twelve models now predicted a decrease in mean protection, ranging from 2.1 to 8.7 percentage points. All twelve still predicted a decrease when we restored the original sequence-dependent labeling rates. Conversely, when we changed only the labeling rate in the original fits, C131 remained the only model predicting a decrease.

The direction of the change thus depended on how long KLF remained bound. Once we accounted for the time course at the KLF sites, the direction alone could no longer distinguish the models of the surrounding chromatin. Following the pattern of marks on individual molecules across doses could help us distinguish changes confined to the binding sites from changes in accessibility across the enhancer. The published dose comparison used four-motif enhancers and 2 min of labeling. The proposed measurement on the seven-motif enhancer at 15 min remains untested.

### Supplementary Note 13. rTetR–VP48 campaign

In the synthetic transcription factor rTetR–VP48, rTetR recognizes a specific DNA sequence and VP48 activates transcription. Removing VP48 leaves the DNA-binding domain intact. Yet Doughty, Hinks, Schaepe and colleagues [S53] found that removing VP48 reduced the number of factors bound to an enhancer. Inhibiting BAF, a complex that remodels chromatin, also reduced binding of the intact activator and had little effect on rTetR alone. The authors proposed that VP48 promotes binding by destabilizing nucleosomes. We used DISCERN to investigate how much of the decrease in binding we could predict from measurements made with VP48 present. Since the authors had also measured binding after removing VP48, we could use their experiment to distinguish among mechanisms that accounted for binding of the intact activator equally well.

The authors integrated reporters carrying different numbers of rTetR binding sites (TetO) at a common locus in K562 cells. Adding doxycycline induced binding to these sites. To infer where proteins were bound, the authors exposed DNA in nuclei to an enzyme that methylates accessible GpC sites. A bound factor could protect a short stretch of DNA at a TetO site from methylation. A nucleosome could protect a much longer stretch, often spanning several TetO sites. By sequencing individual molecules, the authors could relate the pattern of protection at an enhancer to the state of its promoter on the same molecule. Across reporters, the mean number of bound factors predicted both the fraction of active promoters and reporter expression. We focused on the enhancer footprints, excluding the promoter and expression measurements from the search.

#### *Relating the binding of factors and nucleosomes to individual footprints*

On molecules the authors classified as free of nucleosomes, the distribution of occupied TetO sites was consistent with factors binding independently. On molecules with a nucleosome, adjacent sites were often occupied together. One way this could arise is if a factor binding at one site weakened the interaction of a nucleosome with the DNA, making a neighboring site more accessible to a second factor. Doughty and colleagues fitted models to the arrangements of factors and nucleosomes they inferred from the footprints, separately for each sequence background and dose. For the intact activator, allowing a bound factor to destabilize a nucleosome explained the distributions of occupied sites better than simple competition for DNA or the interactions between factors the authors tested. For rTetR alone, the authors used simple competition.

We wanted to allow for uncertainty in inferring which proteins were bound to an individual molecule. Two arrangements of proteins can leave similar footprints, and even an accessible site may escape methylation during labeling. We thus fitted each model directly to the pattern of marks on each molecule. We considered all nonoverlapping arrangements of factors bound at TetO sites and nucleosomes spanning 110–140 bp. Each model assigned an energy to each arrangement, determining how often we expected to observe it. We then calculated the probability of the observed pattern of marks by summing over these arrangements and three classes of enzyme access. We used 29 reporters with zero to nine TetO sites on three sequence backgrounds. For each reporter in each sample, we required at least 50 molecules with complete enhancer calls and sampled up to 150 without replacement.

The duration of labeling affects how readily we can distinguish an accessible site from a protected one. To calibrate the assay we used samples without doxycycline and six samples of rTetR alone after 24 h at 1,000 ng/ml doxycycline, labeled for 3.25, 15 or 30 min (Supplementary Table 10a). We kept this calibration fixed as we fitted the binding models. We reserved two other samples of rTetR alone, one per replicate at the same dose and induction time but labeled for the standard 7.5 min, to compare the predictions after deletion. Thus, although some measurements of rTetR alone informed how we interpreted the marks, we withheld the scores on the two samples used to compare the deletion predictions and on all inhibitor samples.

We adapted the authors’ nucleosome destabilization model as a starting point for the search (C1). We allowed binding to saturate with doxycycline dose and approach steady state exponentially after induction. In this reference model, either form of rTetR could weaken nucleosome binding. We asked the coding agent to explore cooperation between factors, remodeling that depended on the activation domain, delayed recruitment and heterogeneity among cells. For each proposed equation, we fitted one set of parameters across doses, induction times and sequence backgrounds within each biological replicate. Across replicates, we used 43 samples of the intact activator for fitting. The 14 samples we withheld for validation comprised the 24-h measurements at 16 and 250 ng/ml doxycycline and the 30-min and 8-h measurements at 1,000 ng/ml.

To predict binding after deletion, we removed any contribution specific to VP48 and kept all other parameters at the values fitted to the intact activator. We gave the agent both the validation score for the intact activator and the predicted occupancies after deletion. Early in the search, we asked the agent to consider processes that might be slower than the uptake of doxycycline. After 96 evaluations, we asked it to divide the remaining proposals between simplifying the leading equations and exploring mechanisms that made different predictions for rTetR alone. An equation proposed between these requests (C48) illustrates how varying the dose and induction time could help us identify a contribution from VP48.

In this model, either form of rTetR can weaken nucleosome binding, as in our reference. With VP48 present, there is an additional contribution to the binding energy that increases in magnitude with dose and time. For a configuration with $n$ bound factors this term is

$$-n\,g\,f(d)\left(1 - 2^{-t/t_{\mathrm{AD}}}\right) I_{\mathrm{VP48}}(e),$$

where $d$ is the doxycycline concentration, $f(d)$ increases with dose and saturates, and $t$ is the time since induction. The indicator $I_{\mathrm{VP48}}(e)$ is one for the fusion and zero for rTetR alone. At saturating doses, $g$ gives the magnitude of the additional binding energy per factor at long times in units of $k_{\mathrm{B}}T$, and $t_{\mathrm{AD}}$ is the time it takes this contribution to reach half its full magnitude. In the two replicate fits, this took 113 and 96 min, with $g = 0.72$ and 0.80, respectively. By comparison, the half-time for the initial rise in active factor reached its lower bound of one minute in both fits. How quickly occupancy changes depends on all the terms in the model.

##### *Retaining models that made different predictions for rTetR alone*

If we retained only the equation that best predicted the validation footprints, we would have a single prediction for binding after deletion and little sense of how strongly the data supported it. We thus wanted to retain the range of equations that accounted comparably well for the intact activator. On 6 December 2026, while the search was still running and before inspecting the deletion scores, we specified how we would make this comparison. We first applied the procedure to 240 designs and then to all 249 designs in the final analysis. We scored the reference (C1) separately.

During the search we ranked equations by the negative log likelihood per molecule on the validation samples, averaged across the two replicate fits. A small difference in this score could reflect a consistent advantage across reporters or a large improvement on just one reporter. To account for this variation, we formed a model confidence set [S55]. We averaged the losses within each of the 362 combinations of reporter and validation sample and gave these combinations equal weight. At each step, we compared each equation's loss with the mean over the remaining equations. We resampled whole reporters 2,000 times to estimate how much these differences varied, keeping the measurements on the same reporter together across equations and samples. We used a maximum-statistic test to decide at each step whether we could exclude the equation with the largest standardized excess loss (Methods). Of the 249 equations, 138 remained in the nominal 90% confidence set.

We grouped these 138 equations by how much they predicted binding would change upon removal of VP48 after 24 h at 1,000 ng/ml doxycycline. We used five reporters carrying two, five or nine sites at 18-bp spacing or four or eight sites at 21-bp spacing. For each equation, we averaged predictions over replicate fits and took the largest absolute change in the mean number of bound factors or nucleosomes on any of the five reporters. Even though we had encouraged the agent to explore different responses to deletion, 94 equations predicted almost no change (less than 0.001 per enhancer). Another 39 predicted a substantial change (at least 0.05) and five fell between these thresholds.

We next compared the predictions with the footprints of rTetR alone. Within each group, we selected the equation that assigned the highest mean log likelihood per molecule to the methylation patterns in the two samples we had set aside. These same samples thus informed which models we went on to compare. Of the equations predicting a substantial change, the one that best accounted for the deletion footprints was C48. Among those predicting little change it was C244. On the intact activator, their validation losses exceeded the minimum by 0.0202 and 0.0295 nats per molecule, respectively (Supplementary Fig. 46). Had we simply retained equations within 0.020 nats per molecule of the best validation score, we would have excluded the model in each of these groups that best accounted for binding after deletion.

##### *Estimating how much VP48 contributes to binding*

On the two deletion samples used to select both models, C48 outperformed C244 by 0.287 nats per molecule (95% interval 0.170 to 0.434, Fig. 6b of the main text). We estimated this interval by resampling the 29 reporters 4,000 times, keeping replicates together and the chosen equations fixed. Omitting each reporter in turn and repeating the selection, we found that C48 continued to lead its group and the gain ranged from 0.240 to 0.297. Yet only six of the 39 models predicting a substantial change outperformed C244. Recognizing that VP48 could contribute to binding left considerable uncertainty about how much binding to expect in its absence.

One equation (C227) illustrates how two fits to the intact activator could lead to different predictions after deletion. In this model, VP48 adds a constant to the binding energy of rTetR. With VP48 present, we can increase one contribution and decrease the other by the same amount without changing a single prediction at any dose or induction time. The sums of the two contributions in the replicate fits were similar, $-1.33$ and $-1.46$ in units of $k_{\mathrm{B}}T$. Removing the VP48 term left binding energies of $-4.64$ and $-0.51$, respectively. The two fits thus made very different predictions for the same protein after deletion. In C48, the contribution from VP48 varies with dose and time, giving us a way to distinguish it from a constant contribution by rTetR.

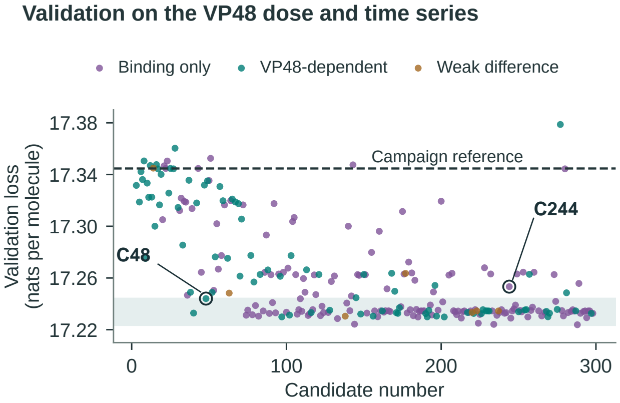


**Supplementary Figure 46. A fixed cutoff on the intact fusion would have excluded both models that led their groups after VP48 deletion.** Points show the mean negative log likelihood per molecule on validation data for 249 designs. The dashed line gives the loss for the reference model (C1). The shaded band extends 0.0200 nats per molecule above the lowest loss. The 90% model confidence set retained C48 and C244 even though their losses exceeded the minimum by 0.0202 and 0.0295, respectively. On the deletion data, C48 ranked first among models predicting a substantial effect and C244 ranked first among those predicting little change.

After inspecting the interim results, we asked how much the choice of replicate influenced our conclusions by selecting the leading models on one replicate and comparing their predictions on the other. Selecting on replicate 2 gave us C227 for the group predicting a substantial change and C244 for the group predicting little change. On replicate 1, C227 scored 2.41 nats per molecule below C244 (1.90 to 2.88). Selecting on replicate 1 gave us C48 and C91, respectively. On replicate 2, C48 outperformed C91 by 0.312 nats per molecule (0.192 to 0.453). Which response to deletion appeared better supported thus depended on the replicate we used to choose the models.

We also wanted to compare the magnitude of the decrease predicted by C48 with the decrease Doughty and colleagues inferred from their footprints (Supplementary Table 10b). After selecting C48, we averaged the two measurements of the intact activator at the 24-h endpoint within each reporter and gave the 26 reporters with TetO sites equal weight within each replicate. C48 predicted decreases of 65% and 70% relative to its own starting levels, close to the authors’ estimates of 69% and 70%. Yet it overestimated how many factors were bound both with and without VP48 (Fig. 6a of the main text). For rTetR alone, C48 predicted 0.805 and 0.708 bound factors per molecule compared with the authors’ estimates of 0.579 and 0.548. When we also used the marks on each molecule to infer how many factors it carried, our estimates fell to 0.592 and 0.527. This closer agreement reflects the additional information in the deletion footprints.

Having compared the leading models, we returned to the 138 equations to see which alternatives the deletion measurements allowed us to rule out. Within each group, we compared each equation with the leader on the same two rTetR-only samples and retained those whose paired 95% intervals for the difference in log likelihood included zero. Of the 94 equations predicting little change, we retained C244 and six others whose fits we could not distinguish from it. In each of the other two groups we retained only the leading equation, one predicting an intermediate change and the other a substantial decrease (C48). Thus seven of the nine equations predicted little change, even though C48 accounted for the deletion footprints more accurately than any of the seven when we pooled the two replicates. Of the 183 families named by the agent for the original 249 equations, 115 were represented among the 138 equations in the confidence set. Each of the nine remaining equations had a different family name.

Doughty and colleagues found that inhibiting transcription reduced the fraction of active promoters while leaving mean enhancer occupancy largely unchanged. This gave us another set of enhancer footprints on which to compare the nine equations. Across both transcription inhibitors, a model predicting little change after deletion (C294) outperformed C48 by 0.026 nats per molecule (0.015 to 0.038). A model might predict the treated samples more accurately simply because it already described the untreated samples better. We thus compared each inhibitor sample with its matched untreated control retrospectively. For C48 and C244, the advantage of C48 changed little for the shorter treatments and fell after prolonged inhibition. Each equation gave the same predictions with and without treatment, so changes in their relative fit could not tell us how the drugs act.

##### ***Refitting the binding energies after deletion***

Doughty and colleagues had accounted for binding of rTetR alone by fitting a model in which rTetR and nucleosomes simply competed for DNA. We had asked how well we could predict binding of rTetR alone using energies fitted with VP48 present. To see how much this distinction mattered, we implemented simple competition by switching off nucleosome destabilization in our reference model (C1) for rTetR alone. When we kept the energies fixed at the values fitted to the intact activator, C48 outperformed simple competition by 0.397 nats per molecule (0.303 to 0.494, Fig. 6b of the main text).

We then refitted the binding energies of rTetR and the nucleosome on one deletion replicate and scored the other. We repeated this comparison in both directions for C48, C244 and simple competition. All other parameters retained their values from the fit to the intact activator in the replicate we scored. The advantage of C48 over simple competition fell to 0.017 nats per molecule ($-0.008$ to 0.041). C48 thus helped us predict the effect of removing VP48 when we had to infer both binding energies from the intact activator. Once we could estimate these energies from measurements on rTetR alone, simple competition accounted for the footprints about as well as C48.

The two samples we used to compare these models tell us how much rTetR was bound 24 h after induction. They leave open how quickly binding approached this level. At 1,000 ng/ml doxycycline, C48 predicts that binding of rTetR alone levels off within 10 min, whereas binding of the intact activator continues to increase for hours. C244 predicts a rapid rise to a higher occupancy for rTetR alone, with nearly identical time courses for both proteins. Measuring binding of rTetR alone over the first minutes and hours after induction would distinguish these predictions. Doughty and colleagues [S53] observed appreciable binding of the intact activator even when they added doxycycline only to the processing buffer. Including this control would help distinguish binding acquired during handling from the rapid rise in cells predicted by C48. This time course remains to be measured.

### Supplementary Note 14. Selection loss campaign

In designing regulatory sequences, we often seek sequences that drive expression more strongly than any we have assayed [S1, S3]. If we divide a library at random into training and test sets, we are likely to have examples of the strongest sequences in both. We wanted to know whether we could change how we trained an existing network to predict activities beyond the range it had seen. To study this distribution shift, we took advantage of a library in which we already knew the activity of each fragment. We could then vary how often we included the most active fragments in training and still evaluate our predictions on the same test fragments. We included the least active fragments in this comparison as well.

#### *Searching for a training procedure that accounts for how we sampled the library*

Agarwal and colleagues [S23] measured the activity of each fragment in a massively parallel reporter assay in K562 cells. The amount of RNA produced relative to the abundance of the fragment in the DNA library gives a measure of its activity. We trained MPRA-LegNet [S23, S24] to predict the $\log_2$ RNA-to-DNA ratio from the sequence. Of the 157,328 training fragments in folds 2–9, 31,385 fell in the lowest or highest decile of activity, below $-0.663$ or above 0.681. We pooled the fragments in the two tails, shuffled them and retained 10%, 2% or none of them. We sampled enough fragments of intermediate activity to bring each training set to 125,943 (Fig. 4a). For a matched control, we drew 125,943 fragments at random from the original training set, without regard to activity. This sample included 25,182 fragments from the two tails. We could thus vary the range of activities represented in training while keeping the number of fragments fixed.

We gave the coding agent the two activity cutoffs and told it what fraction of the fragments outside these cutoffs we retained in each training set. We kept the architecture fixed and asked the agent to find one training procedure that worked well across all three biased samples. The agent could change the loss function, optimization and data augmentation. For each proposal, we trained three networks, one on each sample, and evaluated them on the same validation fragments (fold 1). We used the cutoffs from the training set to identify the two tails in the validation and test sets (folds 1 and 10, respectively). The distinction between training and validation matters here. Even when we excluded both tails from training, the agent could still learn from the errors the networks made at the extremes on validation data.

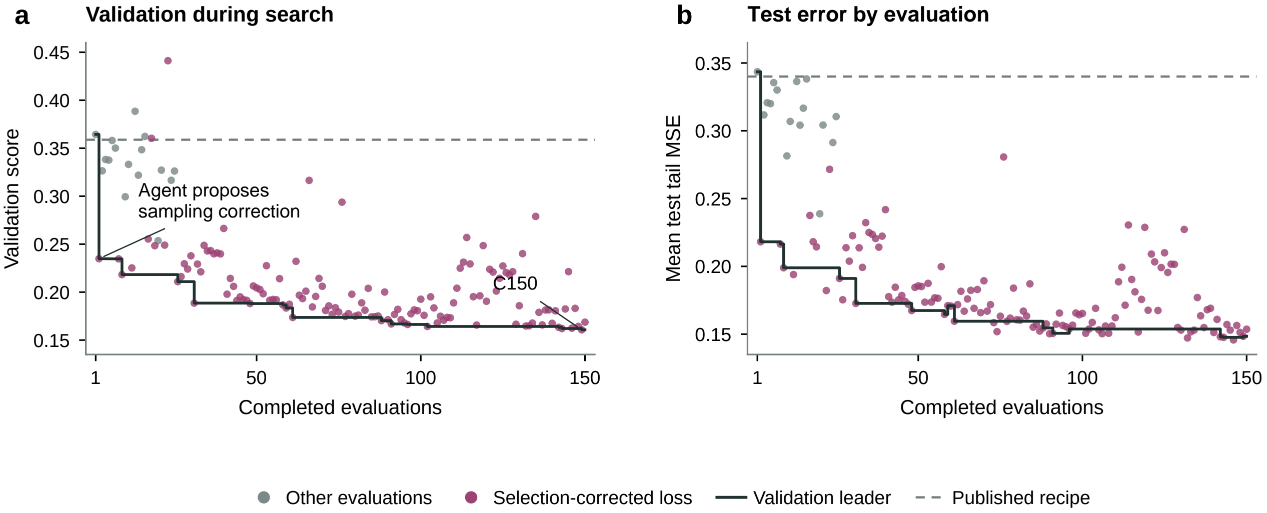


**Supplementary Figure 47. Searching for a training procedure when the most and least active fragments were rare or absent from training.** **a**, We scored each proposed procedure on validation data after training MPRA-LegNet separately on each of the three biased samples. We averaged the three scores. The first revision corrected the loss for sampling and accounted for nearly two-thirds of the eventual improvement. **b**, We examined the same fits retrospectively using mean squared error on test fragments in the two tails. In both panels the black line follows the procedure with the best validation score so far. Color identifies procedures that corrected for sampling. Every subsequent validation leader retained the correction. Dashed lines give the means over three seeds for the published procedure. The 150 evaluations include six repeats.

A network could reduce these errors simply by spreading its predictions farther apart, even if this made its predictions less accurate for most of the library. For each fit, we calculated the mean squared error (MSE) in the two validation tails at the final epoch. If MSE across the full validation fold exceeded the mean for three fits of the published procedure on the same training sample, we added twice the excess to the score. We averaged the three scores to guide the search. The evaluator recorded test performance separately so we could examine it afterwards. We also asked a second agent to review the results periodically and suggest directions for the search. It did so eight times without further input from us.

The first change the coding agent proposed was to account for the probability that a fragment entered the training set when calculating the loss. With this change (C2), the validation score fell from 0.364 to 0.235, nearly two-thirds of the improvement we obtained over 150 evaluations (final score 0.161, Supplementary Fig. 47). The agent also tried oversampling, weighting examples by the inverse of their density and ranking pairs of fragments by activity. Every subsequent procedure that improved on the best validation score retained a version of the sampling correction.

##### *How sampling by activity biases a prediction*

Consider a fragment whose mean activity lies just above the upper cutoff (Fig. 4c). If we assayed it repeatedly, we would preferentially retain measurements that happened to fall below the cutoff. Even with many measurements, minimizing squared error would give us the mean of the measurements we retained and we would underestimate the activity of the fragment. For a fragment just below the lower cutoff, we would overestimate it (Supplementary Fig. 19a). Giving greater weight to the few observations above the upper cutoff might help when we retained some of them. When we retained none, there would be no such observations to reweight.

If we know how we sampled the fragments, we can ask how likely we were to observe a particular value given that we retained it, as in truncated regression [S56, S57]. Suppose that repeated measurements $y$ of the activity of a fragment vary normally about the predicted activity $f$ with standard deviation $s$. Denote the lower and upper cutoffs by $a$ and $b$. We take the probability of retaining a measurement between the cutoffs as our unit and denote the relative probability of retaining one outside them by $\rho$. Even for a fragment whose mean lies outside the cutoffs, some measurements will fall between them. Averaging over the possible measurements gives the relative probability $Z(f)$ of retaining the fragment. The correction to squared error then takes the form

$$
\begin{aligned}
Z(f) &= \rho + (1-\rho)\left[\Phi\left(\frac{b-f}{s}\right) - \Phi\left(\frac{a-f}{s}\right)\right], \\
\mathscr{L}(f,y) &= (y-f)^2 + 2\lambda s^2 \log Z(f),
\end{aligned}
$$

where $\Phi$ is the standard normal cumulative distribution function and $\lambda$ determines how much weight we give the correction. To obtain the density of a retained measurement, we multiply its Gaussian density by the relative probability of retaining that value and divide by $Z(f)$. At a fixed value of $y$, only the Gaussian density and $Z(f)$ depend on the prediction. Taking the negative logarithm, multiplying by $2s^2$ and dropping terms independent of $f$ gives the loss above with $\lambda = 1$.

When we sample at random, $\rho = 1$, so $Z(f) = 1$ and we recover squared error. When we preferentially retain fragments of intermediate activity, $Z(f)$ decreases as the predicted activity moves farther into either tail. For the fragment in our example, the second term thus offsets part of the penalty for predicting an activity higher than we measured. How much of a difference this makes depends on the variability we assume in repeated measurements. The first proposal (C2) used $s = 0.30$ and bounded $Z(f)$ below by $10^{-4}$. It estimated $\rho$ by dividing the odds that a retained fragment fell in either tail by the corresponding odds in the original library. A later proposal (C9) used $s = 0.33$ in $\log_2$ activity units and set a lower bound of 0.003 on $\rho$. We used this version to isolate the contribution of the loss (Pseudocode 14.1).

**Pseudocode 14.1. Implementing the selection-corrected training loss.**

```
Before training, for each output
  a, b = activity cutoffs used to construct the training sample
  pi = fraction in the tails before depletion
  q = mean((y_train < a) OR (y_train > b)) on retained labels
  rho = clip(q * (1 - pi) / (pi * max(1 - q, 1e-9)), 0.003, 1)
  fix the residual scale s and correction weight lambda

For each minibatch with predictions f and measured activities y
  inside = Phi((b - f) / s) - Phi((a - f) / s)
  Z = rho + (1 - rho) * max(inside, 0)
  loss = mean((f - y) ** 2 + 2 * lambda * s ** 2 * log(Z))
  update the model parameters by differentiating loss through f
```

$\Phi$ is the standard normal cumulative distribution function. For upper-tail depletion we set the lower cutoff to minus infinity. We used $\lambda = 1$ for C9 and for transfer. For two tails we set $\pi = 0.20$ per output and for the upper tail alone we used $\pi = 0.10$.

##### *What further search added to the sampling correction*

The five leading procedures had validation scores between 0.161 and 0.164. For comparison, the standard deviation across fits of the published procedure was 0.005. With a different initialization we might have selected a different procedure. We thus refitted all five on each of the three biased samples and on the matched control, using the same three random seeds for each comparison. To isolate the contribution of the sampling correction, we added it to the published procedure and removed it from the procedure we selected on validation data (C150).

With both tails withheld from training, adding the C9 correction to the published procedure reduced MSE on the 3,921 test fragments in the two tails from 0.376 to 0.206 (Supplementary Fig. 48a). On the matched control the two procedures gave the same error to three decimal places (0.177). With both tails withheld, we reduced the error at the extremes further to 0.153 with C150. Removing the correction from C150 more than doubled this error to 0.322, but reduced the error at intermediate activities from 0.108 to 0.063. Since four in five test fragments had intermediate activities, this smaller gain outweighed the loss at the extremes. Across the full test set, MSE fell slightly, from 0.117 to 0.115. We saw the same tradeoff for all three samples and all three seeds. Whether we would choose to use the correction thus depended on which activities we wanted to predict most accurately.

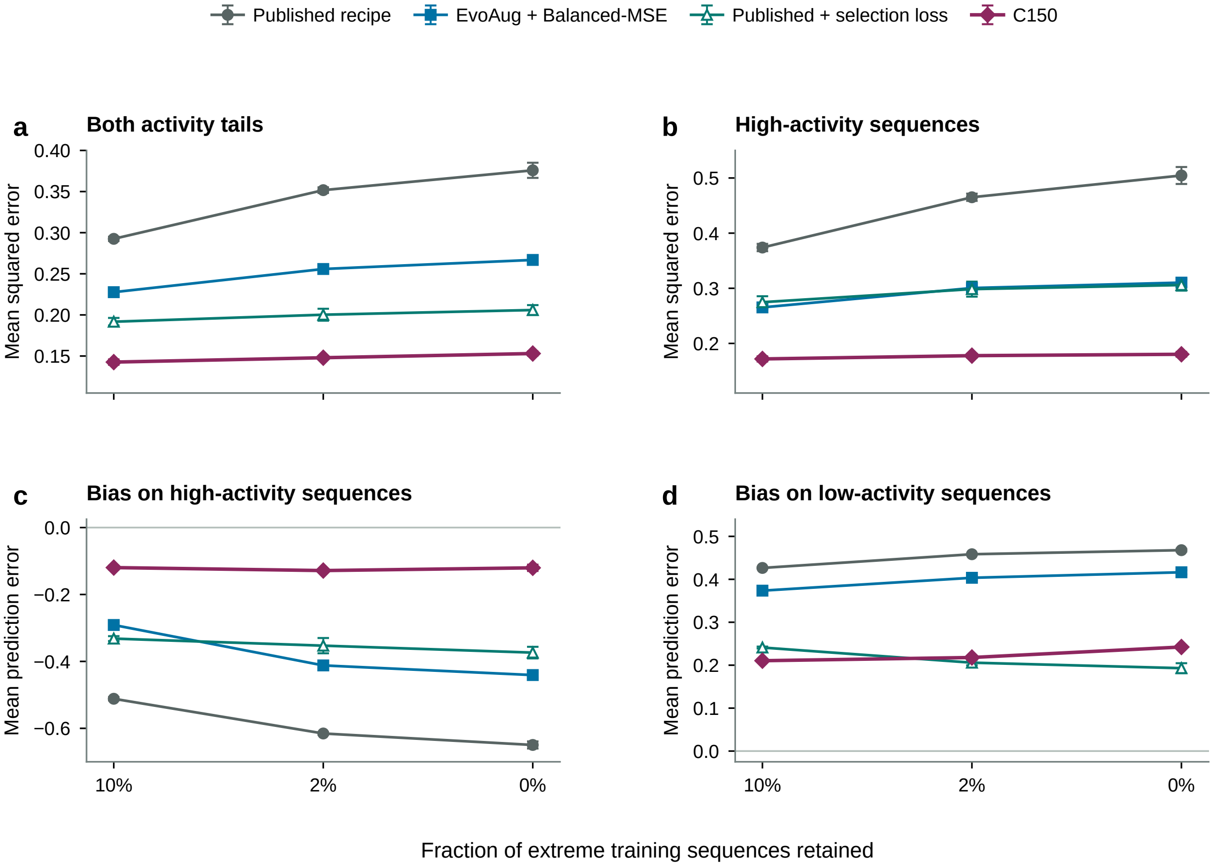



**Supplementary Figure 48. Accounting for sampling reduced prediction errors at both extremes of activity in K562.** We varied the fraction of fragments retained in the two tails during training and evaluated each model on the same test fragments. **a,b**, Mean squared error across both tails and in the upper tail alone. **c,d**, Mean predicted minus measured $\log_2$ activity in each tail. Points and bars give the mean and one standard deviation across three training seeds. Adding the C9 correction to the published procedure changed only the loss. With both tails withheld, the full procedure selected on validation data (C150) reduced mean underprediction in the upper tail from 0.65 to 0.12 $\log_2$ units. For the comparison with Balanced MSE [S58] we used a separate 35-epoch procedure with EvoAug [S2].

The agent had changed both how strongly we corrected for sampling and how much each example contributed to training. C150 kept the scale and lower bound on $\rho$ from C9 and set $\lambda = 1 + 0.2 \min(1, q/0.025)$, where $q$ is the fraction of the training set that falls in either tail. Thus, when we withheld both tails, C9 and C150 gave the correction the same weight. C150 also gave greater weight to measurements farther from the median, including those that approached the cutoffs from within the range we retained. Each fragment received a weight of $1 + 0.4 \min(|y - m|/d, 3)^2$, where $m$ and $d$ are the median and standard deviation of the training activities. We normalized these weights to average one in each batch.

In C150, we trained the network to predict the same activity whether we represented a fragment by its sequence or by its reverse complement. For each orientation, C150 added $0.1(1-r)$ to the mean weighted loss, where $r$ is the unweighted Pearson correlation between predicted and measured activities in the batch. It averaged the losses for the two orientations and penalized disagreement by adding the mean squared difference between the two predictions for each fragment. C150 also extended training from 20 to 40 epochs, averaged the network weights over the final quarter of training and adjusted the intercept using fragments of intermediate activity.

We next removed the weighting and the penalty for disagreement one at a time. With both tails withheld, giving all fragments equal weight increased MSE at the extremes from 0.153 to 0.171. Keeping both orientations in each batch but removing the penalty increased it to 0.175. Each change increased the error at the extremes in all nine comparisons. Giving all fragments equal weight also improved predictions at intermediate activities.

The largest errors were on the 1,937 most active test fragments. With both tails withheld, MSE on these fragments fell from 0.505 with the published procedure to 0.306 with the correction alone and to 0.180 with C150 (Supplementary Fig. 48b). On average, we underestimated their activity by 0.65 $\log_2$ units with the published procedure and by 0.12 with C150. For the 1,984 least active fragments, mean overprediction fell from 0.47 to 0.24. With C150 we could thus withhold every example at the extremes and predict these activities nearly as accurately as when we kept one in ten (MSE 0.153 versus 0.143, compared with 0.376 versus 0.293 for the published procedure).

##### *Transferring the loss to other assays and architectures*

In the K562 search we knew the sampling rule and had examples at both extremes with which to evaluate each proposal. In another assay we might know how the library was sampled but have few highly active sequences even for validation. To test how well the loss generalized, we applied the correction to three other assays without repeating the search (Fig. 4e). For each model, we compared its original loss with the corrected loss using the same training examples, settings and random seeds. For PARM, this comparison also involved a change in the underlying loss. We repeated each comparison on a random sample of the same size. In each assay we retained the full range of activities for testing. When we withheld the extremes of interest from training, the models trained with the corrected loss had lower test MSE at those extremes in every paired comparison (Supplementary Fig. 19b). On the random samples, mean errors were similar in the reporter assays and the results were mixed for transcription initiation.

In the Drosophila STARR-seq assay [S1], a fragment that drove little expression from one core promoter could drive appreciable expression from the other. We removed a fragment if its activity with either promoter fell in either tail. We thus made a single decision about whether to keep a fragment based on two measurements. We approximated this sampling rule by correcting each output separately, setting $s$ to 0.627 times that output's standard deviation in the full training set. We drew each sample of 46,477 fragments from a random 35% of the training library and kept the full validation set. On the matched random control, MPRA-LegNet trained for 20 epochs gave a mean test correlation of 0.716 across the two promoters after averaging predictions over both strands. Extending training to 35 epochs with EvoAug [S2] increased this correlation to 0.743. We used the latter procedure for both losses. We calculated MSE on each promoter's own test tails and averaged across promoters. With both tails withheld from training, the correction reduced this error at the final epoch from 6.71 to 5.18.

In a new library, observing few active sequences would tell us little about how they came to be so rare. We thus also considered a loss that does not require us to specify a sampling rule. The batch-based version of Balanced MSE [S58] estimates a correction from the distribution of labels within each batch. We added this term to squared error with a weight of 0.5. With both tails withheld, MSE at the extremes was 5.89. We obtained a lower error of 4.23 when we also stretched the targets and chose the epoch using errors in the tails of the full validation set. We chose the two stretch factors by withholding the outer deciles of the retained training data. Since we changed both the targets and how we selected the epoch, we could not attribute the additional gain to the loss. This comparison also relied on having validation examples in the very range we had omitted from training.

For the two K562 assays, we withheld the upper decile from training and removed examples above the same cutoff from validation. We set $s$ to 0.6 times the standard deviation of the retained training labels. In the promoter assay we trained PARM [S5] and selected the epoch with the highest validation $R^2$ for each fit. Of 771,323 test fragments, 79,594 exceeded the training cutoff of 5.886 $\log_2$ reads per million. Replacing PARM's Poisson loss with selection-corrected squared error reduced MSE on these fragments from 5.95 to 4.53. On the remaining fragments it rose from 0.854 to 0.873. We changed the underlying loss as well as correcting for sampling, so we could not determine how much of the improvement we would have obtained with squared error alone.

PRO-cap measures both where transcription initiates within a sequence and how often it initiates. We withheld the 2,250 peaks with the highest counts among 22,501 training peaks and kept all 59,699 background regions. Since we had selected peaks by their total counts, we corrected only the count loss and left the loss for the distribution of initiation sites unchanged. We made this comparison in ProCapNet [S6], Cherimoya [S29] and the leading model after refitting in our PRO-cap search (e260). We estimated the correction on the original peak windows and applied it to the count loss for all training windows, including shifted and background windows. We selected the epoch by the mean of the validation correlations for profiles and counts. For each region we measured $\log(1 + \text{count})$ across both strands in the central 1,000 bp. On test peaks above the cutoff, MSE fell by 35% for ProCapNet, 25% for Cherimoya and 41% for e260. All nine paired fits favored the correction. Thus the loss we found in a search over training procedures for a reporter assay also improved predictions in networks that jointly predict a count and a profile.

For sequence design, we may be able to assay only a small fraction of the sequences we predict will be highly active [S1, S3, S59]. A network could underestimate the activity of every one of these sequences and improve its MSE simply by raising all its predictions by the same amount. We would still choose the same sequences to assay. We could examine this distinction in the 643 of 4,334 PRO-cap test peaks with counts above the training cutoff. The correction reduced MSE for e260 from 1.94 to 1.15 and mean underprediction from 1.26 to 0.75 log-count units. Yet within these peaks the correlation between predicted and measured log counts averaged $-0.02$ across the three corrected fits. For ProCapNet and Cherimoya it averaged $-0.05$ and $-0.07$, respectively. We had learned to predict how strong these peaks were on average and still had little ability to distinguish the strongest among them. To direct a search toward choosing sequences to assay, we could instead reward a model for how often the sequences it ranks highest are among the most active.
